# Expanded chemical communication in staphylococci through extracellular proteolytic remodeling of quorum sensing peptides

**DOI:** 10.64898/2026.12.07.771893

**Authors:** Benjamin S. Sereika-Bejder, Martin S. Bojer, Ida B. Petersen, Bruno Toledo-Silva, Theis Brock-Nannestad, Leonor B. Marques, Bengt H. Gless, Hanne Ingmer, Sarne De Vliegher, Christian A. Olsen

**Affiliations:** Center for Biopharmaceuticals and Department of Drug Design and Pharmacology, Faculty of Health and Medical Sciences, University of Copenhagen, Jagtvej 160, DK-2100, Copenhagen, Denmark; Department of Veterinary and Animal Sciences, Faculty of Health and Medical Sciences, University of Copenhagen, Stigbøjlen 4, DK-1870, Frederiksberg C, Denmark; M-team and Mastitis and Milk Quality Research Unit, Department of Internal Medicine, Reproduction and Population Medicine, Faculty of Veterinary Medicine, Ghent University, 9820 Merelbeke, Belgium; Department of Chemistry, Faculty of Science, University of Copenhagen, Universitetsparken 5, DK-2100, Copenhagen, Denmark

**Keywords:** quorum sensing, accessory gene regulator, MroQ, RiPPs, AIPs, bovine mastitis

## Abstract

Quorum sensing (QS) is a mechanism that regulates group behavior in bacteria and in staphylococci the communication molecules are cyclic autoinducing peptides (AIPs). Here, we report the discovery that bovine-associated *Staphylococcus chromogenes* isolates produce multiple peptides from a single precursor, which is an unprecedented phenomenon in staphylococcal QS. Thorough characterization, by chemo-selective AIP trapping, chemical derivatization, high-resolution mass spectrometry, and resyntheses provided identities of five AIP variants from single bacterial isolates of the type II accessory gene regulator (*agr*) and three from the *agr*-III type of *S. chromogenes*. We further show that these AIP variants affect intra- and inter-species QS signaling. Lastly, we provide evidence to suggest that *S. chromogenes* generates this diversity of AIPs through extracellular proteolytic remodeling. Our work challenges the current understanding that QS is exclusively regulated by highly specific AIP–AgrC pairs in staphylococci, which adds a new layer of regulatory complexity to their *agr* systems.

## Introduction

Non-*aureus Staphylococcus* and *Mammaliicoccus* (NASM) species are consistently isolated from bovine mammary glands^1,2^, while intramammary infections caused by *Staphylococcus aureus* remain among the main causes of bovine mastitis, an inflammatory disease of the mammary gland^3^. The economic losses associated with this disease are substantial, primarily driven by decreased production yields and milk quality in the dairy industry^4^. Development of new strategies to handle this condition is therefore highly desirable, especially given the global public health threat posed by the emergence and spread of pathogens, such as methicillin-resistant *S. aureus* (MRSA)^5,6^. In this context, multiple studies have shown that NASM species secrete autoinducing peptides (AIPs) that can inhibit *S. aureus* quorum sensing (QS), presenting a promising anti-virulence strategy to prevent staphylococcal infections^7–16^.

QS is a cell density-dependent communication system that coordinates group behaviors through the excretion and receptor-mediated sensing of small molecules^17^. In *Staphylococcus* bacteria these signaling molecules are peptides, containing a macrocyclic thiolactone (or lactone) and a linear N-terminal exotail^18^. The molecular components involved in staphylococcal QS signal biosynthesis and sensing are encoded within the accessory gene regulator (*agr*) locus, comprising four genes in the operon *agrBDCA*^19,20^. In *S. aureus*, the Gram-positive bacterial species in which *agr* QS has been most extensively studied, individual isolates belong to one of four distinct *agr* specificity groups (*agr*-I–IV), each producing a single, unique AIP that activates its corresponding transmembrane receptor histidine kinase, AgrC, to drive virulence gene expression^20–22^.

When bacteria from different specificity groups or distinct staphylococcal species occupy the same microenvironment, the unique AIP produced by one strain acts as a competitive antagonist against the AIP-sensing receptor (AgrC) of neighboring species, shutting down orthologous QS networks^8,16,23^. Reports of cross-activation are sparser, and the strict “one strain, one AIP” archetype generally dictates that the rigid receptor–ligand pairing ensures that one precursor peptide furnishes one functional AIP, which is capable of self-activation and cross-species inhibition^20,24^.

Biosynthesis of the mature AIP from the ribosomally expressed precursor peptide, AgrD, requires a highly coordinated enzymatic cascade (Fig. 1a). First, the formation of the thiolactone is catalyzed by the membrane-bound endopeptidase, AgrB, through specific cleavage of a C-terminal recognition sequence of the AgrD followed by cyclization^25^. Secondly, the N-terminal leader sequence (an amphipathic, α-helical part of AgrD important for its membrane localization) is removed by proteolysis to give the mature AIP with the correct exotail length^26–28^. Among the different specificity groups of *S. aureus*, AIPs vary between 7–9 amino acid residues in length, consisting of the peptide thiolactone (5 amino acids) and an exotail of 2–4 amino acids. For the specificity groups *agr*-I and *agr*-II, the <u>m</u>embrane protease <u>r</u>egulator <u>o</u>f *agr* <u>Q</u>S (MroQ) was recently shown to execute this latter cleavage step (Fig. 1a)^26–28^ and has also been indirectly implicated in *agr*-IV processing^29^. Further, the signal peptidase I, SpsB, has also been suggested to play a role in AIP maturation prior to the discovery of MroQ^30^; thus, significant open questions remain regarding the proteolytic mechanisms that dictate AIP biosynthesis in *S. aureus*. Although the specific cleavage site appears to be dictated by the linker/exotail sequence of AgrD (Fig. 1b)^26^, it is not currently possible to predict the length and therefore exact chemical structure of yet uncharacterized AIPs from NASM species that harbor *agr*-like loci^31–33^. We therefore previously developed an AIP trapping–enrichment protocol that exploits the intrinsic chemo-selective reactivity of cysteine with the thiolactone motif present in AIPs^34^, inspired by native chemical ligation between C-terminal thioesters and N-terminal cysteine residues developed for chemical protein synthesis^35^.

**Fig. 1.**
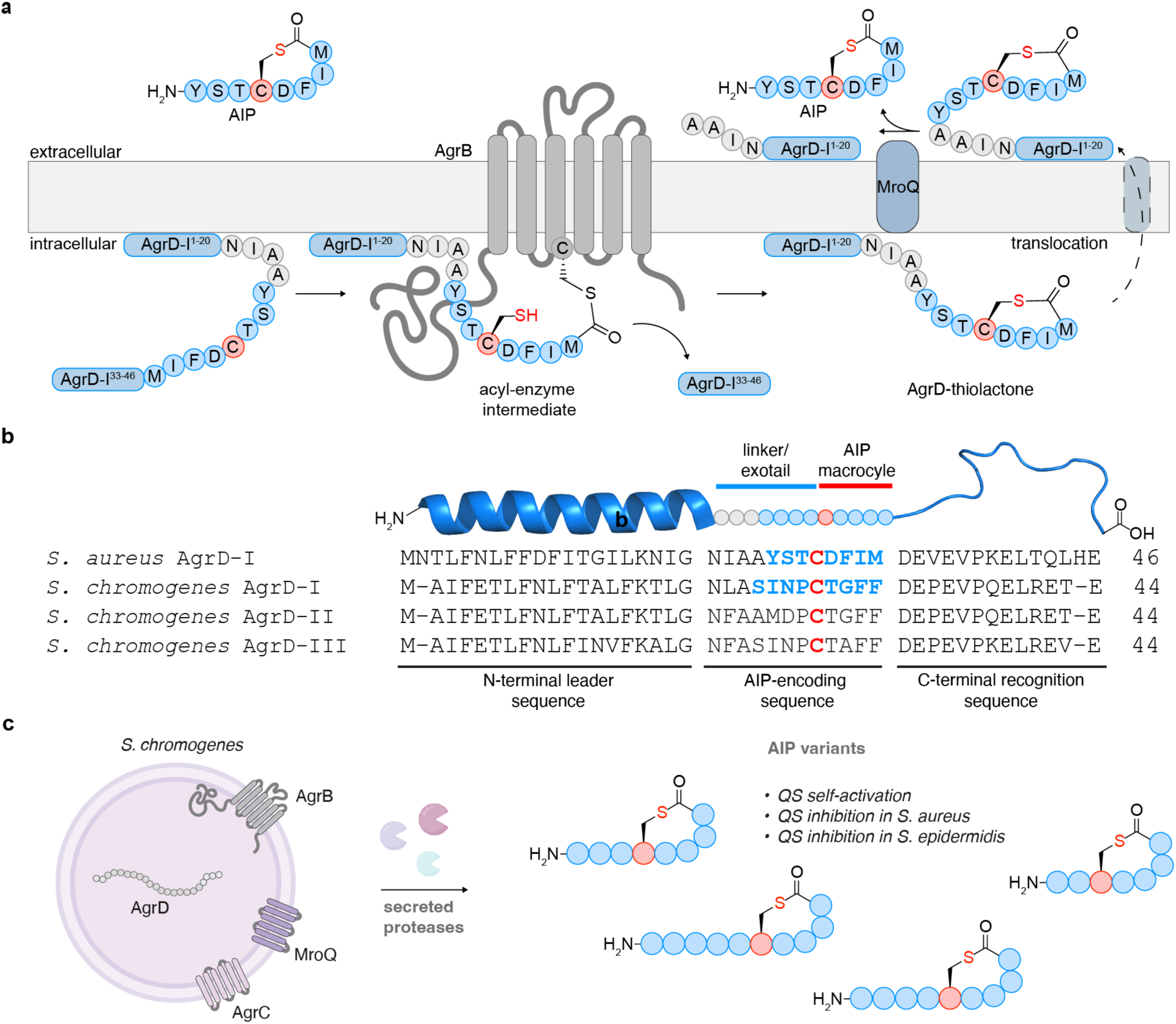
Biosynthesis of autoinducing peptides at the cell membrane and depiction of selected AgrD sequences. (**a**) Schematic showing the processing of AgrD during AIP biosynthesis in *S. aureus* (*agr*-I), involving the cysteine peptidase AgrB and the metalloprotease MroQ. (**b**) Alignment of selected AgrD sequences (*S. aureus* AgrD-I and *S. chromogenes* AgrD-I–III), displaying the different domains related to their posttranslational modification. For *S. aureus* AgrD-I and *S. chromogenes* AgrD-I, the mature AIPs (highlighted in blue with cysteine residues shown in red) have previously been identified as octamers and nonamers, respectively. Mature AIPs from *S. chromogenes* AgrD-II and III were not identified prior to our work. (**c**) Cartoon representation of the increased diversity of generated AIPs discovered in this work.

Here, we applied our AIP enrichment methodology to identify AIPs across a panel of 59 bovine-associated NASM isolates [comprising 34 *Staphylococcus chromogenes*, 11 *Staphylococcus epidermidis*, and 14 *S. simulans* strains (Supplementary Table S1)], originating from milk and teat apices of dairy cows and recently found to inhibit QS in the most prevalent *S. aureus agr* specificity group (*agr*-I)^36^. Genotyping and AIP identification established that these isolates belong to one of two *agr* specificity groups, either *agr*-II or *agr*-III of *S. chromogenes*. Further, we found that these isolates do not uniformly produce a single AIP, but instead single AgrD precursors are modified into a mixture of different AIP variants featuring variable N-terminal exotail lengths. Thus, these cow-adapted *S. chromogenes* species revealed a striking post-translational deviation from the classical “one strain, one AIP” dogma.

We show that all identified AIP variants across both *S. chromogenes agr* types are capable of cross-species QS interference and that these co-existing variants can possess distinct biological activities towards the producing strain. Within a representative *agr*-III isolate, AIPs containing longer tails function as potent self-agonists, while N-terminal truncation to the shortest product results in loss of self-signaling activity. Finally, using stable isotope-labeled AIP-precursor peptides as proxies for the AIP-thiolactone, we demonstrate that this structural diversity appears to be the result of an extracellular proteolytic background that modifies the AIP exotails (Fig. 1c). Together, our findings highlight a bacterial species in which extracellular proteolysis expands its AIP vocabulary, with potential implications for the tuning of its own QS system and for cross-species competition via QS interference.

## Results

### A single AIP-precursor gives rise to multiple AIP variants in bovine-associated *Staphylococcus chromogenes* strains

We first optimized our enrichment protocol to allow trapping of AIPs directly from bacterial supernatant by simply adjusting the pH of the supernatant, followed by addition of reducing reagent and trapping resin (Supplementary Figs. S1–S4). With this improved AIP enrichment protocol, we turned to the identification of AIPs from 59 NASM isolates, originating from milk samples and teat apices of dairy cows^36^. From *S. epidermidis*, all the AIP trapping experiments that resulted in peptide identification provided the previously identified *agr*-III AIP (“***S_ep_*AIP-III**”)^37^, and for *S. simulans*, the identified AIPs corresponded to the *agr*-I group (“***S_si_*-AIP-I**”)^34^. From the 34 *S. chromogenes* isolates, on the other hand, AIPs corresponding to the *agr* types *agr*-II and *agr*-III (Supplementary Table S2) were characterized by mass spectrometry for the first time (Fig. 2a,b). Surprisingly, most strains produced multiple peptides with different exotail lengths, with *S. chromogenes agr*-II isolates generating up to five different thiolactone-containing peptides and *S. chromogenes agr*-III isolates generating up to three different peptides (Fig. 2a,b and Supplementary Figs. S5–S39). These findings are unprecedented among previously investigated staphylococcal *agr* systems,^20,24^ which prmpted us to investigate the finding in more detail.

**Fig. 2.**
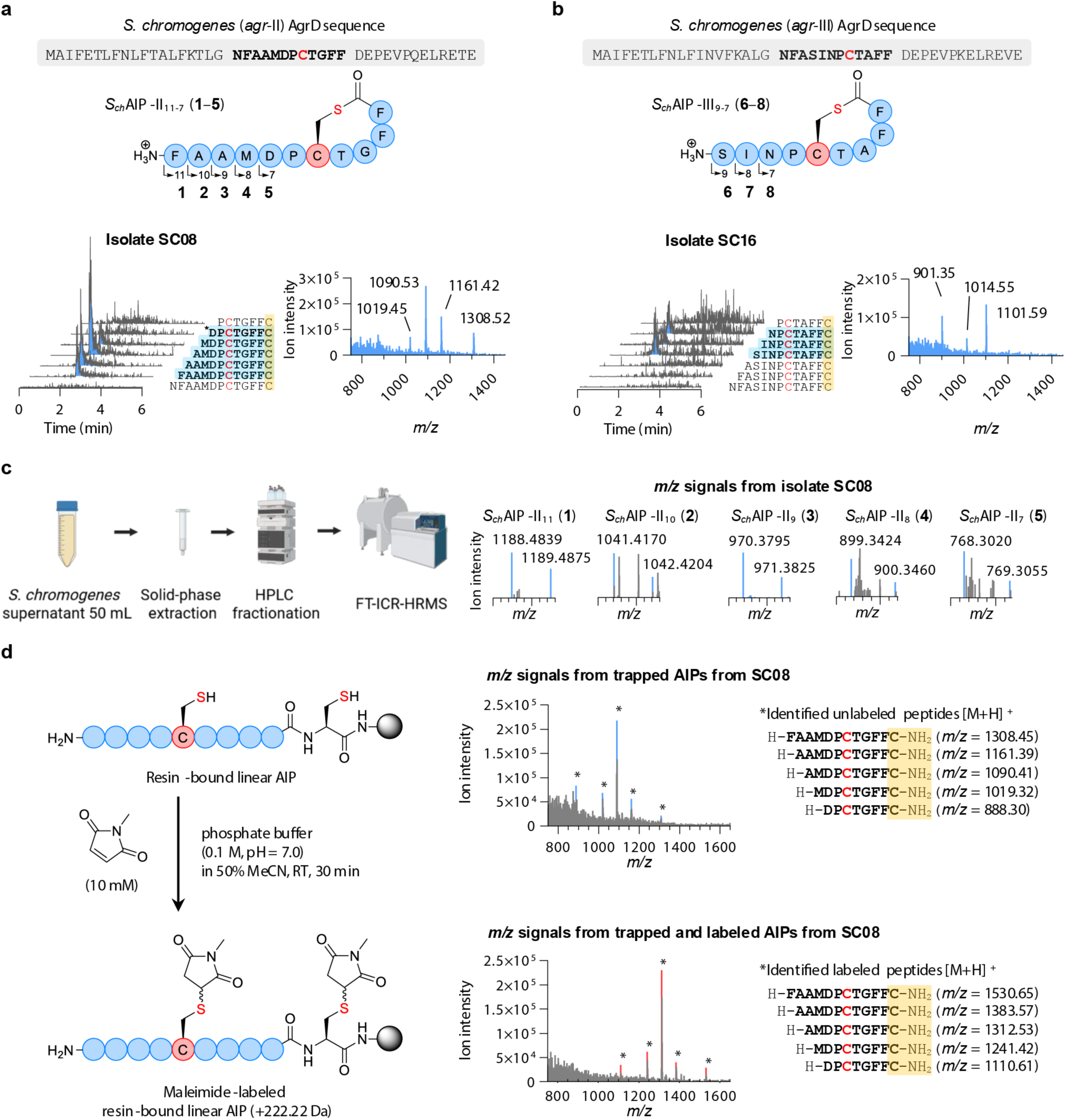
Identification of AIPs from *S. chromogenes agr-*II and *agr-*III. (**a**) AgrD sequence and cartoon representation of the identified peptides *S_ch_*AIP-II_11-7_ (**1–5**) from *S. chromogenes agr*-II isolate SC08. (**b**) AgrD sequence and cartoon representation of the identified peptides *S_ch_*AIP-III_9-7_ (**6–8**) from *S. chromogenes agr*-III isolate SC16. Each panel displays extracted ion chromatograms (EICs) of the [M+H]^+^ adducts of the seven possible peptides arising from differential cleavage of AgrD (light blue shading denotes identified sequences). A combined mass spectrum (*t*_R_ = 1.50–2.50 min) is displayed for both isolates, showing the observed *m/z* values corresponding to the linearized AIP sequences containing a C-terminal cysteine-amide residue from the trapping resin (yellow shading). See the Supplementary Figs. S5–S39 for evaluation of all individual isolates. *Identified in a different replicate of the experiment (Supplementary Fig. S39). (**c**) Schematic overview of direct detection of intact thiolactone-containing AIPs from *S. chromogenes*, using solid-phase extraction, fraction by preparatory high-performance liquid chromatography (HPLC), and Fourier-transform ion cyclotron resonance high-resolution mass spectrometry (FT-ICR-HRMS). Mass spectra displaying observed *m/z* values corresponding to [M+H]^+^ adducts and ^13^C_1_ isotopes of peptides **1**–**5** from strain SC08 are shown. (**d**) Schematic overview of chemical derivatization of trapped resin-bound AIPs using *N*-methyl maleimide. Following trapping from SC08 supernatant, the resin was split into two parts, and one part was labeled with *N*-methyl maleimide. The labeling of resin-bound AIP adducts can be observed post-cleavage by a mass shift of +222.2 Da compared to the unlabeled peptides. Combined mass spectra (*t*_R_ = 1.50–2.50 min) are shown with indication of identified peptides and the observed mass of the [M+H]^+^ adducts unlabeled and labeled.

To validate the identification of multiple AIPs from single bacterial isolates, we first resynthesized the identified peptides at larger scale and performed control trapping–identification experiments, to confirm retention times and observed masses in liquid chromatography-mass spectrometry (LC-MS) analyses, using fully characterized synthetic materials (Supplementary Figs. S40–S47). Secondly, to rule out that peptide truncation was caused by our trapping procedure, we used Fourier-transform ion cyclotron resonance MS (FT-ICR-MS) for direct high-resolution MS identification of the AIPs from supernatants (Fig. 2c). We were able to detect the peptides **1–5** and **6–8** from strains SC08 and SC16, respectively, with good signal-to-noise ratios (>37.5 for all [M+H]^+^ adducts and >13.6 for ^13^C_1_ isotopes) and high mass accuracy (mass error <2 ppm for [M+H]^+^ adducts and ^13^C_1_ isotopes) (Supplementary Figs. S48, S49, and Table S8).

Further, our trapping–enrichment method gives resin-bound and linearized peptides that can be further derivatized at their two free cysteine residues to provide additional structural validation (Fig. 2d). We thus performed labeling experiments by treating the trapped peptides with *N*-methylmaleimide, which furnishes the expected mass shifts in the LC-MS analyses upon peptide cleavage, to provide evidence that the products indeed contain two cysteine residues as predicted (Fig. 2d and Supplementary Fig. S50 for SC16). Moreover, we confirmed the genetic origin of the AIP variants by sequencing *agrD* in each isolate (Supplementary Table S3). Except for the isolate SC02, where PCR amplification and peptide identification were unsuccessful, we observed full conservation of the translated *agrD* in all isolates within each respective *agr* group (Supplementary Table S3). The lack of *S. chromogenes agr*-I among our isolates led us to investigate the reported prevalence of each *S. chromogenes agr* type in public repositories, as represented by a unique AIP-encoding sequence within AgrD (Fig. 1b). We retrieved from the National Center for Biotechnology Information’s Identical Protein Groups (IPG) resource, the number of strain-specific entries contained within each of the three IPGs representing *S. chromogenes* AgrD-I–III (representative reference sequence entries can be found in Supplementary Table S2). We found that, in fact, *agr*-II (169 entries) and *agr*-III (104 entries) are currently more highly represented than *agr*-I (45; plus nine originating from an alternative AgrD-I IPG with an amino acid substitution in the N-terminal leader sequence, but otherwise identical AIP-encoding sequence).

### AIP variants of *S. chromogenes* display distinct inter- and intra-species signaling outputs

With the firm confirmation of the presence of multiple peptides from a series of *S. chromogenes* isolates, we were curious whether these AIP variants exhibit QS interference. Previous work reported an inhibitory effect of supernatant from the isolates against an *S. aureus agr*-I reporter strain^36^. Thus, we first tested if the newly discovered truncated/elongated AIP variants could inhibit QS in a series of staphylococcal fluorescent reporter strains [*S. aureus* (*S_au_ agr*-I–IV) and *S. epidermidis* (*S_ep_ agr*-I–III)] (Fig. 3a and Supplementary Figs. S51,S52). All the peptides displayed potent inhibition of the *S. aureus agr*-I group. For the peptides from *S. chromogenes agr*-II, only undecamer (**1**) and octamer (**4**) exhibited inhibition of QS in other specificity groups at nanomolar concentration (Fig. 3a). For the peptides from *S. chromogenes agr*-III, on the other hand, **6** and **7** inhibited QS in all strains when dosed at nanomolar concentration (Fig. 3a). When tested against *S_au_ agr*-III, the peptides **1** and **2** displayed “mixed” interference, where the system was inhibited at the lower peptide concentration (50 nM) but not at the 20-fold higher dose (1 μM) (Supplementary Fig. S51). This observation could potentially be explained by a phenomenon recently described for *S. epidermidis*, where it was proposed that AgrC protein dimers, which bind one copy of a non-native agonist and one copy of the native agonist, might give rise to an inactive conformation of the receptor histidine kinase, such that the combination of two agonists becomes inhibitory at certain concentrations^38^.

**Fig. 3.**
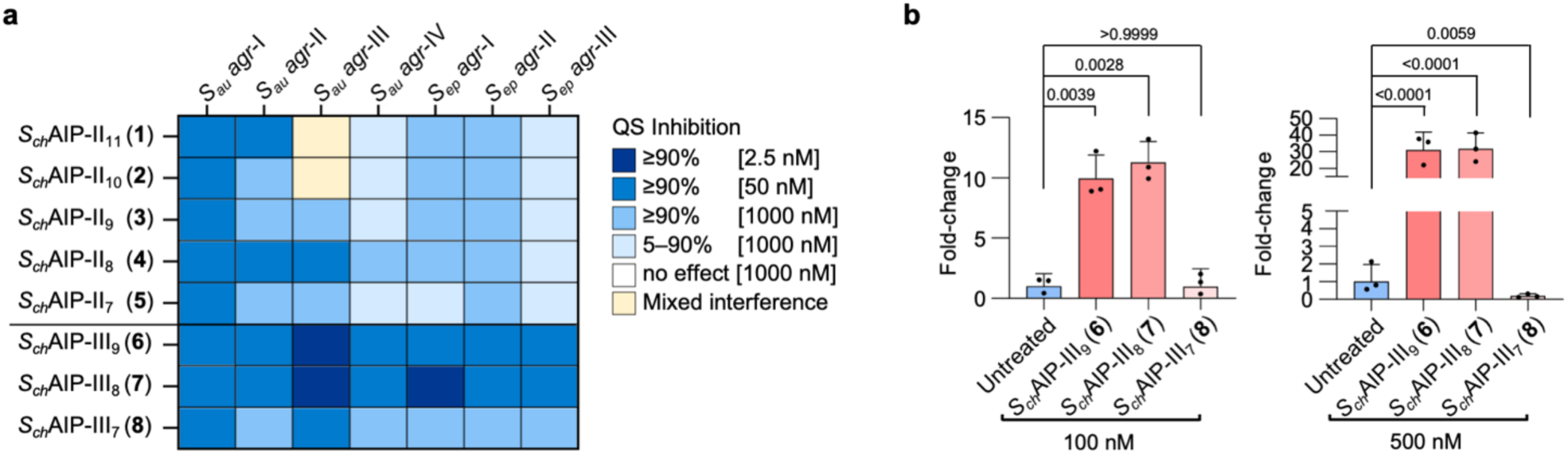
Inhibition profiles of *S. chromogenes* AIPs (1–8) and evaluation of autoinducing properties of *S. chromogenes* AIP-III_9-7_ (6–8). **(a)** Heatmap showing the potencies of the resynthesized peptides 1–8, isolated from *S. chromogenes*, against a panel of fluorescent reporter strains, representing the human skin colonizers *S. aureus* (*S_au_*) *agr*-I–IV and *S. epidermidis* (*S_ep_*) *agr*-I–III. **(b)** Relative quantification of RNAIII measured by qPCR in *S. chromogenes* strain SC16 at 3 hours after treatment (t = 0) with resynthesized peptides 6–8 (500 or 100 nM). The C_q_ values obtained by qPCR were analyzed by the 2^ΔΔCq^ method ^39^. Bar graphs display the geometric mean fold change of treatments relative to an untreated control, with error bars representing geometric standard deviation. The data represents three individual biological replicates (n = 3). ΔΔCq values were used in a one-way ANOVA with multiple comparison testing between untreated and treated samples. The multiplicity adjusted *p*-values are displayed for each comparison.

The other two peptides isolated from the collection of bovine-associated isolates, ***S_ep_*AIP-III** and ***S_si_*AIP-I**, are known AIPs that have been profiled against the same panel of fluorescent reporter strains previously^16^. The *S. epidermidis* AIP exhibited only modest inhibition across the panel while activating its parent strain. The ***S_si_*AIP-I**, on the other hand, exhibited potent inhibition against *S_au_ agr*-I–VI and *S_ep_ agr*-I–II, while activating *S_ep_ agr*-III^16^. This AIP has also been shown previously to attenuate MRSA-associated dermo necrosis *in vivo* in a murine model^13^, hinting at a potential inhibition of *S. aureus* virulence in the bovine mammary gland as well.

To investigate whether isolated peptides of different length could also have agonistic AIP activity, *i.e.,* activate its cognate AgrC receptor, we tested the effect of the three different peptides from *S. chromogenes agr*-III on QS induction in their own producing strain. We performed quantitative real-time polymerase chain reaction (qPCR) to determine the levels of *S. chromogenes* RNAIII, which is upregulated upon QS activation. The SC16 strain was grown from low cell density in the presence of either one of three AIP variants identified from this isolate. At the three-hour timepoint, the nonamer (**6**) and the octamer (**7**) both activated QS in *S. chromogenes* in a dose-dependent manner (Fig. 3b), showing that the isolate produces two different molecules that function as *bona fide* AIPs, which has not, to the best of our knowledge, been observed for any *Staphylococcus/Mammaliicoccus* species previously. The shortest peptide (**8**), on the other hand, displayed weak self-inhibition when dosed at the higher concentration (500 nM), with no effect at the lower dose (100 nM). At the eight-hour timepoint, there were no statistically significant differences (alpha level = 0) between treated and untreated cultures (Supplementary Fig. S53), indicating that untreated cultures reach autoinduction levels that cannot be distinguished from those of cultures treated with exogenous AIPs at the beginning of growth (*t*=0).

### Proteolytic remodeling of AIPs in cell-free supernatants

Although the translated *agrD* sequences were identical within each *agr* group and further sequencing revealed high conservation of the core AIP biosynthesis genes, *agrB* and *mroQ*, across the isolate collection (Supplementary Tables S3–S5), we still wanted to investigate if the *S. chromogenes* MroQ homolog could cleave the precursor peptide at multiple sites to furnish AIPs of multiple lengths. Unfortunately, our attempts to genetically manipulate the *S. chromogenes* strains failed and due to toxicity, we were also unable to clone *S. chromogenes mroQ* in *E. coli*. Instead, we cloned and expressed the *S. chromogenes agrBD* from isolate SC20 in an *S. aureus* mutant strain background that lacks *agr* (*S. aureus* 8325-4Δ*agr*). The cloned locus displays complete sequence identity to SC16, except for a single, synonymous substitution at the third position of a codon within *agrB* (see Supplementary Table S4) that preserves the glycine residue translation in both strains. From this mutant we could extract a single nonamer AIP (**6**), encoded by the *S. chromogenes agrD* (Fig. 4a).

**Fig. 4.**
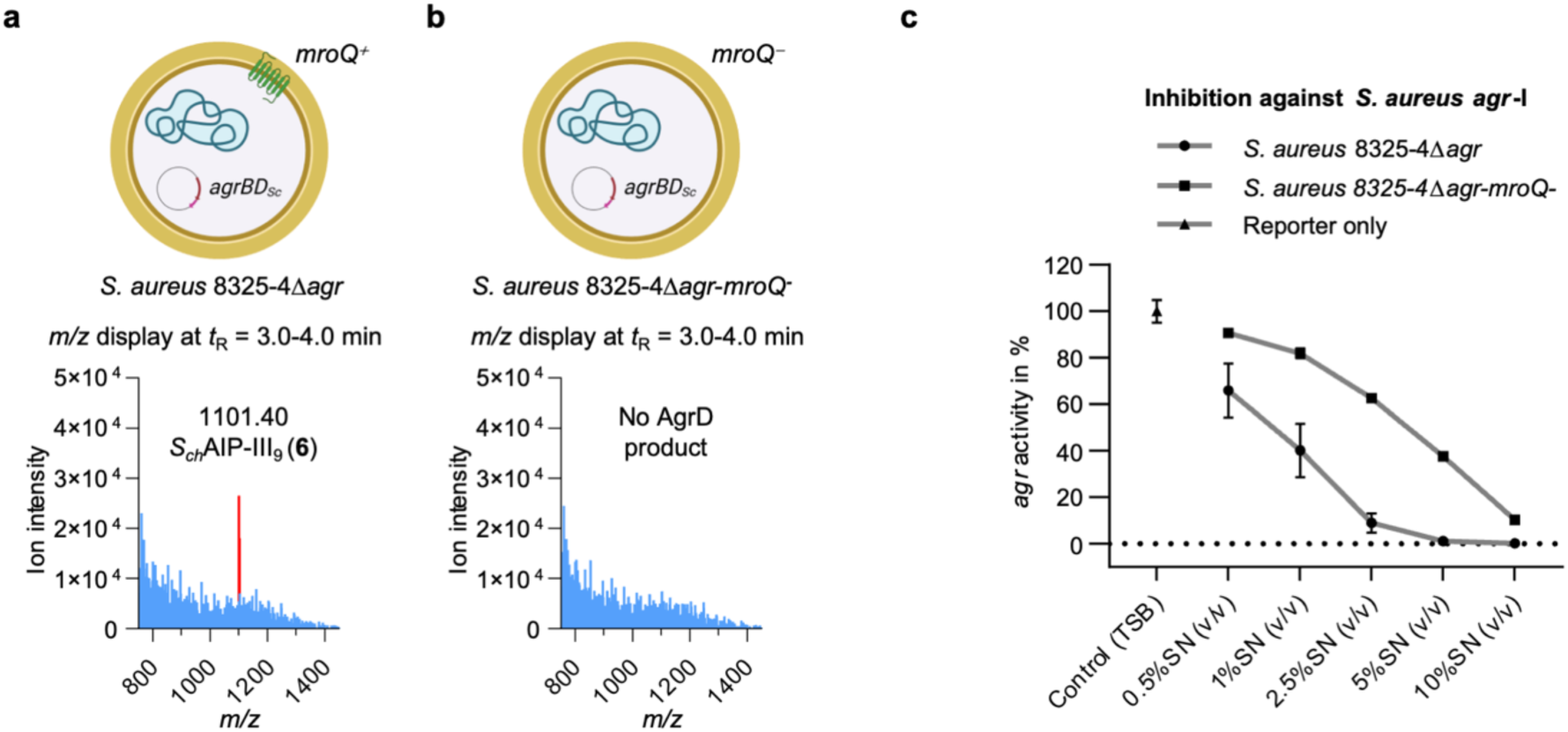
Heterologous expression of *agrBD* from *S. chromogenes agr-*III in *S. aureus.* Expression of *agrBD* from *S. chromogenes* SC20 (harboring a single synonymous substitution relative to SC16) in (**a**) *S. aureus* 8325-4Δ*agr* and (**b**) *S. aureus* 8325-4 Δ*agr*-*mroQ*^-^ and LC-MS analyses of trapped AIPs from supernatants of each mutant strain. A combined mass spectrum (*t*_R_ = 3.0–4.0 min) is displayed for each strain, highlighting in red the identification of masses corresponding to AIPs derived from the *S. chromogenes* AgrD peptide. (**c**) Effect of selected amounts of supernatant, from strains *S. aureus* 8325-4Δ*agr*/pRAB12-*agrBD*_SC20_ and *S. aureus* 8325-4 Δ*agr*-*mroQ*/pRAB12-*agrBD*_SC20_, respectively, on *agr* quorum sensing in a fluorescent reporter strain of *S. aureus agr*-I. Data points display the average fluorescence units divided by optical density at 600 nm (OD_600_) and normalized to the untreated reporter strain control, as a measure of residual *agr* activity. Performed as one biological replicate in technical triplicate. Error bars represent standard deviation. SN, supernatant.

We then constructed a transposon-inactivated *mroQ* mutant in the same background (*S. aureus* 8325-4Δ*agr-mroQ^−^*) and introduced the *agrBD*-containing plasmid, from which we were unable to isolate an AIP (Fig. 4b). However, when testing the inhibitory effects of supernatants from these two strains against the *S. aureus agr*-I reporter strain, to obtain a more sensitive read-out of the presence of AIP than provided by LC-MS, we observed dose-dependent inhibition by both supernatants (Fig. 4c). This result may indicate that the *mroQ*-inactivated mutant could still produce one or more inhibitors of *agr* in *S. aureus*. On the other hand, a clear difference in potency was observed between the two supernatants, which agrees with the identification of the nonamer (**6**) from the strain harboring an intact *mroQ* gene (Fig. 4a,b). Based on our AIP trapping data, we cannot rule out the possibility that alternative proteases cleave *S. chromogenes* AgrD in the *mroQ*-inactivated mutant, leading to production of *S_ch_*AIP-III_9_ (**6)** or other AIP variants that are simply less efficiently produced and therefore below our limit of detection. Nevertheless, these experiments show that *S. aureus* MroQ cleaves the AgrD from *S. chromogenes* and thus indicate that MroQ-like activity could also be involved in the biosynthesis of AIPs in native *S. chromogenes*.

If the cleavage specificity of *S. aureus* MroQ on *S. chromogenes* AgrD-III reflects the activity of the native *S. chromogenes* MroQ, the activity of additional proteases could cause the generation of AIPs with variable exotail lengths. It is currently not known if the AgrD thiolactone-intermediate is cleaved intracellularly or extracellularly by MroQ^20^; however, its N-terminal leader segment has been identified in supernatant from cultured *S. aureus*, suggesting that the cleavage could occur outside the cell^40^. To address the question whether extracellular processing of *S. chromogenes* AIPs occurs, we synthesized two double ^15^N isotope-labeled thiolactone peptides, corresponding to the two longest possible *agr*-II and *agr*-III AIPs [^15N^*S_ch_*AIP-II_12_ (**^15^N_2_-9**) and ^15N^*S_ch_*AIP-III_12_ (**^15^N_2_-10**)] (Fig. 5a), as a proxy for the full AgrD-thiolactone precursor produced by AgrB. Both peptides **^15^N_2_-9** and **^15^N_2_-10** can be distinguished from the natural AIPs by mass spectrometry due to the mass difference of +2 Da. Incubation of these “heavy AIPs” in cell-free supernatant from overnight cultures of strains SC08 and SC16, respectively, followed by AIP trapping and identification should therefore reveal the presence of any cleavage products (Fig. 5b,c). Incubation of ^15N^*S_ch_*AIP-II_12_ (**^15^N_2_-9**) in supernatant from the *agr*-II type isolate SC08, yielded truncation products corresponding to the previously observed natural AIPs **2**–**4** and almost complete absence of the original dodecamer peptide **^15^N_2_-9** (Fig. 5d). We then incubated **^15^N_2_-9** in supernatant from SC08 including a protease inhibitor cocktail, which caused substantially reduced proteolysis of the peptide and showed the presence of the full dodecamer precursor (**^15^N_2_-9**). As a control we also incubated the peptide **^15^N_2_-9** in pure TSB medium and observed a clear signal originating from the intact peptide. A smaller signal was detected from the heptamer (corresponding to **5**), which we ascribe to a minor degree of spontaneous decomposition since none of the other peptide lengths appeared (Fig. 5d).

**Fig. 5.**
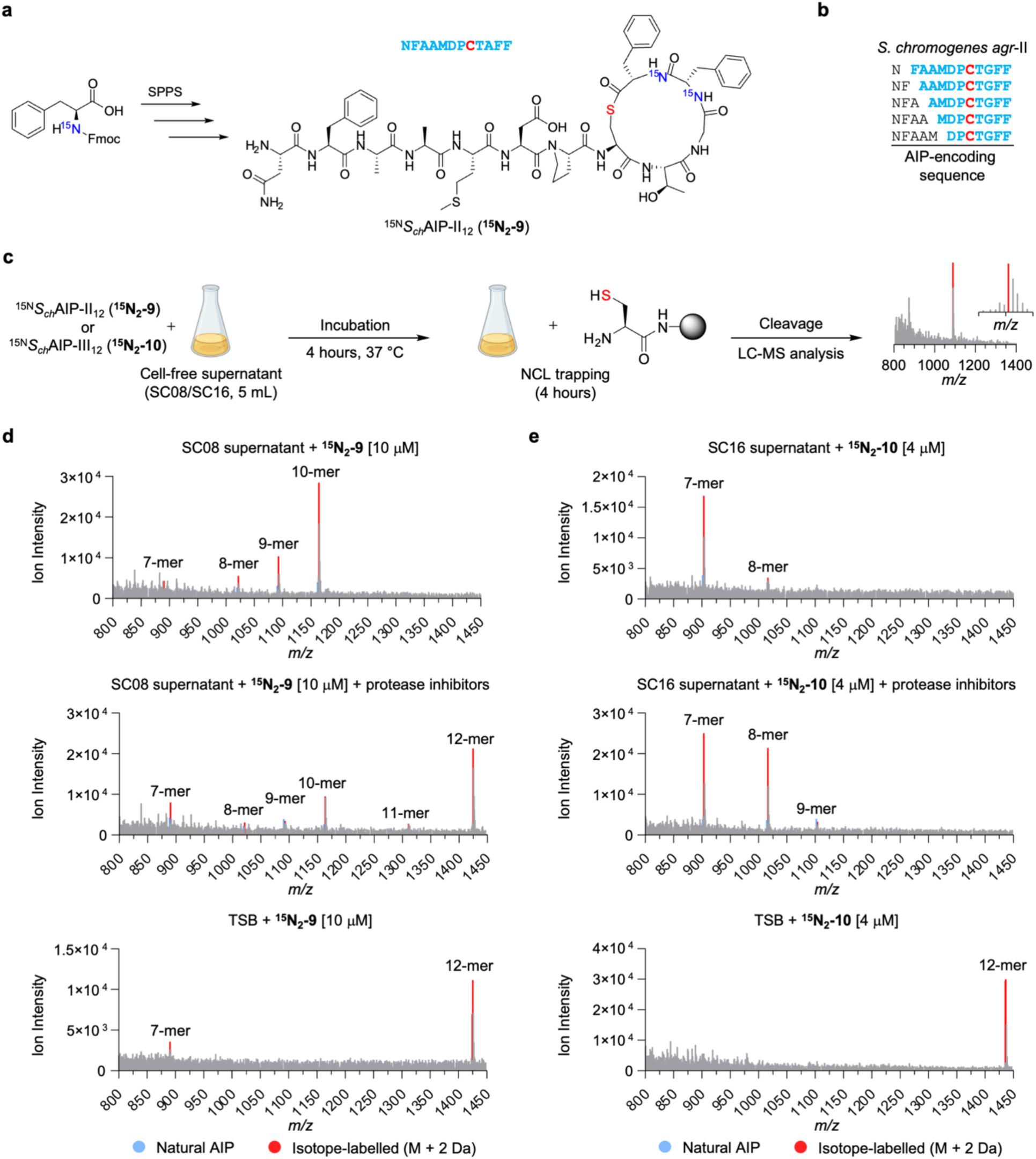
Truncation of synthetic AgrD sequence-derived ^15^N_2_-labeled peptides in *S. chromogenes* cell-free supernatant. (**a**) A ^15^N_2_-labeled phenylalanine building block was used for solid-phase peptide synthesis of heavy variants (+2 Da) of the longest possible AIPs, based on the AgrD sequences of *S. chromogenes agr*-II and III [shown example ^15N^*S_ch_*AIP-II_12_ (**^15^N_2_-9**)]. (**b**) Alignment of the AIP-encoding sequence of AgrD from *S. chromogenes agr*-II, highlighting the cleavage site and sequence of the different lengths of natural AIPs observed (**1–5**). (**c**) Schematic overview of the experiment, where isotope-labeled synthetic peptides **^15^N_2_-9** or **^15^N_2_-10**, were incubated (4 hours) at 37 °C in supernatant from overnight cultures of SC08 or SC16, respectively. After incubation, the solutions were subjected to AIP trapping for 4 hours, to evaluate potential cleavage of the heavy synthetic AIPs. (**d**) Mass spectra (*t*_R_ = 1.90–2.80 min) displaying AIP trapping results from **^15^N_2_-9** (10 μM) incubated in i) SC08 supernatant, ii) SC08 supernatant with protease inhibitor cocktail (SIGMAFAST™, Sigma-Aldrich), or iii) TSB medium. Mass spectra from 800 to 1450 Da are shown, highlighting peptides derived from the naturally occurring AIPs in blue and peptides derived from the heavy 12-mer (**9**) in red. A second replicate of the experiment can be found in Supplementary Fig. S54A. (**e**) Mass spectra (*t*_R_ = 2.00–2.90 min) displaying AIP trapping results from **^15^N_2_-10** (4 μM) incubated in i) SC16 supernatant, ii) SC16 supernatant with protease inhibitor cocktail (SIGMAFAST™, Sigma-Aldrich), or iii) TSB medium. Mass spectra from 800 to 1450 Da are shown, highlighting peptides derived from the naturally occurring AIPs in blue and peptides derived from the heavy 12-mer (**^15^N_2_-10**) in red. A second replicate of the experiment can be found in Supplementary Fig. S54B.

Evaluating the cleavage of ^15N^*S_ch_*AIP-III_12_ (**^15^N_2_-10**) in supernatant from the *agr*-III type isolate SC16, resulted in complete disappearance of **^15^N_2_-10**, revealing cleavage products corresponding to the peptides **6**–**8** and the heptamer (corresponding to **8**) being the most intense signal (Fig. 5e). The effects observed when incubating **^15^N_2_-10** together with protease inhibitor cocktail in supernatant from SC16 still showed full conversion of the dodecamer (**^15^N_2_-10**); however, a strong signal corresponding to the octamer (**7**) was clearly present in this sample, showing lower proteolytic activity than the uninhibited experiment. Incubation of **^15^N_2_-10** in TSB medium cleanly displayed a single signal from the intact peptide, with no sign of decomposition.

To investigate the genetic potential for secreted proteases, we had strains SC08 and SC16 whole-genome sequenced and performed genome assembly using a reference genome (GenBank accession no. GCA_026650245.1). We extracted all genes annotated as either protease or peptidase and retrieved the subset encoding proteins that are predicted to be secreted. We further filtered the set, excluding all proteins containing predicted transmembrane helices. The SC16 genome contained a trypsin-like serine peptidase (locus tag LGV34_RS10755), and both genomes encoded two metallopeptidases; an M4 family metallopeptidase (LGV34_RS09035) and an M30 family zinc metallopeptidase (LGV34_RS06830). Interestingly, all three genes are orthologs of protease-encoding genes that are positively regulated by *agr* in other staphylococci. LGV34_RS06830 encodes a homolog of the *Staphylococcus lugdunensis* metalloprotease lugdulysin ^41–43^ and LGV34_RS09035 encodes a homolog of the *S. aureus* metalloprotease aureolysin ^44,45^. In addition, LGV34_RS10755 is a homolog of *S. aureus* SspA/V8 protease, which is a zymogen that can be proteolytically activated by aureolysin ^44,45^.

To test whether any of these putatively secreted proteases might be *agr*-regulated in our strains, we performed bulk RNA sequencing from cultures of isolates SC08 and SC16, untreated or treated with their nonamer AIPs, *S_ch_*AIP-II_9_ (**3**) for SC08 and *S_ch_*AIP-III_9_ (**6**) for SC16, respectively. We used a 2-fold cutoff for differential gene expression analysis (adjusted *p*-value ≤0.05), comparing the treated cultures with untreated for each strain (Supplementary Tables S10,S11). We found that *agr* genes were upregulated in treated cultures of both strains, in addition to α- and β-class phenol-soluble modulins (PSMs) (Fig. 6 and Supplementary Tables S10,S11), which are directly upregulated by AgrA in *S. aureus* MW2^46^. Both putatively secreted metalloproteases identified in the whole-genome sequence analysis were among the significantly upregulated genes in treated cultures of both strains, and for SC16, they were among the top three most upregulated genes (Fig. 6 and Supplementary Tables S10,S11). Overall, these data demonstrate that an active enzymatic background is present in the supernatant of the tested *S. chromogenes* isolates that can truncate the exotail of their native AIPs. Investigating the *agr*-regulated secreted proteases, identified through whole-genome sequencing and transcriptomics, in more detail, would be highly interesting but requires substantial efforts considered beyond the scope of this manuscript.

**Fig. 6.**
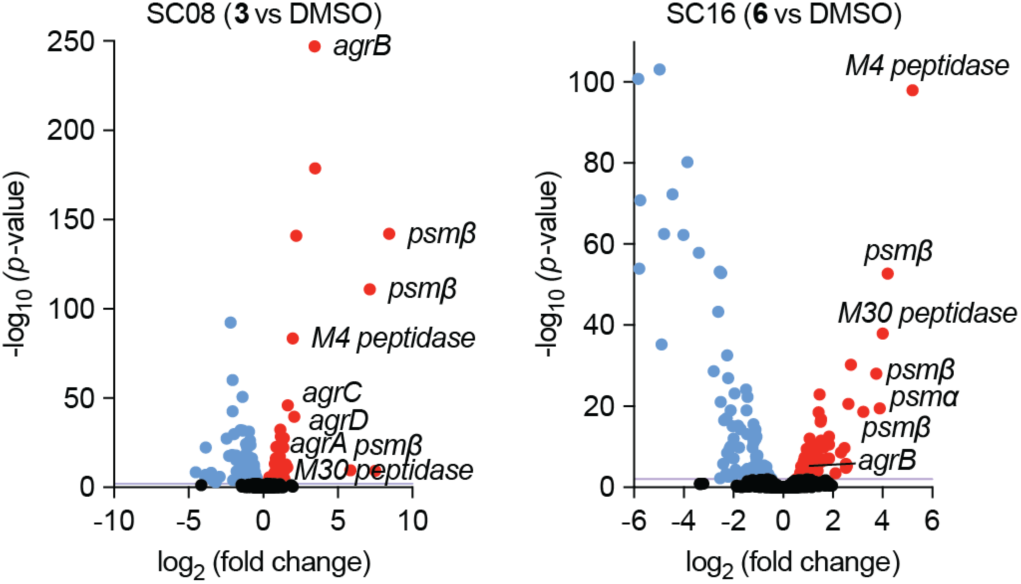
Differential gene expression analysis of chemical *agr*-induction in *S. chromogenes*. RNA sequencing was performed from cultures of *S. chromogenes* SC08 and SC16 grown to early exponential-phase (OD_600_ ∼1.0) in the presence of 500 nM of *S_ch_*AIP-II_9_ (**3**) and *S_ch_*AIP-III_9_ (**6**), respectively, or DMSO (untreated). Differential gene expression analysis was performed, comparing treated and untreated, to assess gene under positive transcriptional control by *agr*. Hits were filtered with a cut-off of 2-fold change in expression and a false discovery rate adjusted *p*-value of ≤0.05. Volcano plots are displayed, highlighting significantly up- or down-regulated genes in red or blue, respectively.

## Discussion

Although the *agr* systems in staphylococci have been studied for more than two decades, there are still missing pieces to the puzzle, including detailed insights into the crosstalk between different species as well as the full biosynthesis of the AIP signaling molecules. These peptide signals are involved in cross-species communication within various microbiota and solving their structural identity is therefore important, because it enables chemical synthesis and, in turn, their use in probing biological questions. In this work, we optimized a previously developed method for rapidly identifying AIPs and applied it to a panel of 59 staphylococcal isolates, originating from bovine milk samples or teat apices. Our AIP identification experiments, enabled by peptide enrichment and genome sequence-guided LC-MS analysis, led to the re-identification of known AIPs for the *S. epidermidis* and *S. simulans* strains in the collection and provided the first identification of AIPs from *S. chromogenes agr*-II and *agr*-III type strains. These two *agr* types of *S. chromogenes* appear to be more highly represented in online repositories compared to *agr*-I, from which the first *S. chromogenes* AIP was previously identified in our laboratory^34^.

Unexpectedly, we found that most of the *S. chromogenes* isolates produced more than one AIP with varying exotail lengths, which, to the best of our knowledge, has not been reported previously in any *Staphylococcus* species. The common understanding in the field has been that one *agr* specificity group produces a single specific AIP that activates its corresponding AgrC receptor^20,24^. The importance of a correct exotail length has been exemplified by a study on *S. aureus agr*-III^47^, where addition of a single tyrosine residue to the N-terminus of the native heptamer AIP resulted in the conversion of the autoinducer into an inhibitor^47^. We were therefore highly surprised to identify several AIP variants from single *S. chromogenes* isolates, which were confirmed by chemical synthesis of reference compounds, HRMS analyses, and chemical derivatization of native samples. We also performed experiments with isotope-labeled AIP precursor proxies, showing that extracellular proteolysis alters the exotail of *S. chromogenes* AIPs, which is a unique discovery among staphylococcal *agr* systems. Though, extracellular remodeling of secreted peptides of the RRNPPA systems in *Bacillus subtilis* bacteriophages provides another example of added complexity to the regulatory layers of bacterial cell-to-cell communication by extracellular proteolysis^48^.

We next asked the question whether the different peptides could affect quorum sensing; first, by evaluating their ability to inhibit QS in a panel of reporter strains based on *S. aureus* and *S. epidermidis*, which are both common human skin colonizers. For the *S. chromogenes agr*-II AIPs, the undecamer (**1**) inhibited two strains and the octamer (**4**) inhibited three strains at nanomolar concentration, while the remaining peptides only potently inhibited the most prevalent *S. aureus agr* type, *agr*-I, with modest inhibitory potency against other strains. For the *S. chromogenes agr*-III AIPs, on the other hand, broad inhibitory activity was recorded for both nonamer [*S_ch_*AIP-III_9_ (**6**)] and octamer [*S_ch_*AIP-III_8_ (**7**)]. Further, we show that peptides of different lengths can induce QS in the producing strain and thus behave as *bona fide* autoinducers. For the three *S. chromogenes* AIP-III peptides (**6**–**8**), qPCR experiments confirmed that both compounds **6** and **7** are autoinducing peptides, that activate the *agr* system with similar potency.

*S. chromogenes* is one of the most common NASM species isolated from the udder of dairy cows and its colonization is hypothesized to be protective against intramammary infections by major pathogens such as *S. aureus*^2,49^, potentially owing to bacteriocin production^50–52^, excretion of metabolites with anti-virulence activity^53^, and immune modulation^54^. Recent genome-wide surveillance has demonstrated that *S. chromogenes* strains can harbor plasmid-encoded biosynthetic machinery for production of the thiopeptide bacteriocin micrococcin P1, used for elimination of competing Gram-positive pathogens within the mammary microbiome^55^. Here we provide an additional example of anti-virulence activity of *S. chromogenes* in the form of multiple AIP production.

A scenario has been proposed by Wang and Muir^24^ in which multiple AIPs could potentially arise from loosening of the proteolytic specificity within the AIP biosynthesis pathway through mutations in the cleavage site within the AgrD linker/exotail. This could then lead to the production of multiple AIPs with varying exotail lengths through the action of competing proteases. Eventually if such strains were isolated from the parental population it could lead to a new co-evolved AIP–AgrC pair *i.e.* generation of a new *agr* specificity group ^24^. Whether our broadened identification of AIPs across isolates of *S. chromogenes* has provided a snapshot in such an evolutionary pathway for the first time, cannot be determined based on our current data. However, sequencing of *agrD*, *agrB*, and *mroQ* in all isolates, combined with the finding that AIP exotails could be further truncated by components in cell-free supernatant, strongly suggest that other factors must also play a role in the observed biosynthesis of multiple AIP variants in our case. Similarly, although MroQ is fully conserved among all *S. aureus agr* specificity groups, the observation that it may not be the sole protease responsible for biosynthesis of *S. aureus* AIP-III^26^, highlights that AIP biosynthesis does not always follow a single paradigm.

Another intriguing hypothesis is, that the arsenal of AIP variants could function to fine-tune *agr* activity by modulating the relative abundance of different AIP lengths. Our discovery that the shortest AIP from the *agr*-III type isolates, *S_ch_*AIP-III_7_ (**8**), functions as a non-inducer under lends support to the occurrence of negative feedback in environments where the heptamer (**8**) could accumulate. Whether such posttranslational self-tuning has potential implications for colonization within the bovine mammary gland remains an open question.

Regardless, the production of different AIP variants at different times provides opportunities for additional layers of regulation of native QS, while also providing cross-species modulators against *agr* systems from co-colonizers. We find this phenomenon to be pronounced for the investigated *S. chromogenes* isolates, but scrutiny of our *S. simulans* AIP identification data also reveal examples of isolates that appear to produce 2–3 variants of AIPs from the same AgrD precursor (Supplementary Fig. S38). Therefore, it is possible that this phenomenon may be more widespread and that the specific identities of AIPs known from different staphylococcal species are a result of standard laboratory culturing, while other environmental conditions might promote the production of AIPs with other lengths. Whether the observed behavior provides these isolates with an advantage over co-colonizing staphylococcal species remains to be investigated, but it is intriguing to envision a scenario where certain strains may have evolved host-defense-like mechanisms to overcome incoming cross-species QS interference. Notwithstanding, our unique findings open new questions for the understanding of staphylococcal quorum sensing.

## Methods

### Peptide synthesis

Peptides were prepared using a previously developed protocol^56^. Please find the experimental details and characterization data for the autoinducing peptides in the Supplementary Information.

### Materials

Bacterial strains and plasmids used are listed in Supplementary Table S1. Oligonucleotides were purchased from Eurofins. Tryptic soy agar (TSA) and tryptic soy broth (TSB) were purchased from Oxoid. Luria-Bertani broth (LB) was purchased from Becton Dickinson. Sterile black 96-well plates with flat, clear bottom (Porvair) were purchased from Mikrolab Aarhus A/S. Chloramphenicol, erythromycin, *N,N*-diisopropylethylamine, 4-nitrophenylchloroformate, anhydrotetracycline, Aminomethyl PEGA resin and maleic acid (qNMR grade) were purchased from Sigma-Aldrich. Manual solid-phase peptide synthesis was performed in polypropylene syringes equipped with fritted disks purchased from Torviq. Aminomethyl ChemMatrix resin was obtained from PCAS BioMatrix. Amino acid building blocks for solid-phase peptide synthesis (SPPS) were purchased from CombiBlocks and 2-(1*H*-benzotriazol-1-yl)-1,1,3,3-tetramethyluronoium hexafluorophosphate (HBTU) and 2-(1*H*-7-Azabenzotriazol-1-yl)-1,1,3,3-tetramethyluronoium hexafluorophosphate (HATU) were purchased from PepChem. Fmoc-(^15^NH)-Phe-OH was purchased from Cambridge Isotope Laboratories, Inc. All other chemicals were obtained in the highest available purity from Merck, CombiBlocks or IrisBiotech and used without further purification. All solvents used were of analytical grade and purchased from Fisher Scientific.

### AIP enrichment and identification by mass spectrometry

#### Bacterial culture

each strain was streaked on TSA and grown overnight (16–18 h) at 37 °C. Single colonies were used to inoculate 60 mL of TSB and was subsequently cultured overnight (20 h) under vigorous shaking (200 rpm). Liquid cultures were transferred to 50 mL centrifugal tubes, centrifuged at 8000 g for 10 min, and the supernatants were passed through a sterile filter (0.22 μm pore size) into a clean 50 mL centrifugal tube. The sterile filtered supernatants were used directly for AIP trapping.

#### Resin preparation

for each prepared supernatant sample (∼50 mL), Fmoc-Cys(*S*-*t*Bu)-Rink-PEGA resin (50 mg) was deprotected in a 2.0 mL polypropylene syringe with a fritted disk. The resin was swelled for 15 min in DMF and washed with DMF (5 × 1 min). Then, the resin was treated with piperidine in DMF (1:4, v/v, 2.0 mL) (1 × 2 min and 1 × 20 min) and washed with DMF (5 × 1 min). Next, the disulfide protecting group on cysteine was reduced with 100 mM 1,4-dithiothreitol (DTT) in DMF–H_2_O–*i*Pr_2_NEt (95:2.5:2.5, v/v/v, 1 mL) (3 × 10 min) and was subsequently washed with DMF (3 × 1 min), MeOH (3 × 1 min), and H_2_O (3 × 1 min).

#### AIP trapping

the pH of the sterile filtered supernatants was adjusted ∼7, using aqueous NaOH (1.0 M). An aqueous tris(2-carboxyethyl)phosphine hydrochloride (TCEP) solution (1 mL, 0.5 M, pH 7.0) was then added, followed by the deprotected Cys-Rink-PEGA resin. The resin-containing supernatant was incubated at 37 °C overnight and the supernatant was then removed under suction in a 10 mL polypropylene syringe equipped with a fritted disk. The resin was washed with DMF (3 × 1 min), H_2_O (3 × 1 min), and DMF (3 × 1 min) and was subsequently treated with DTT (2 mL; 100 mM) in DMF–H_2_O–*i*Pr_2_NEt) (95:2.5:2.5, v/v/v) for 30 min at 37 °C, to reduce potential disulfides formed between linear peptides trapped on-resin. After the reduction, the resin was washed with DMF (3 × 1 min), MeOH (3 × 1 min), and CH_2_Cl_2_ (3 × 1 min) and was dried under suction for 15 min. The dried resin was treated with a cleavage cocktail (2.0 mL, TFA–MilliQ water, 97:3, v/v) for 2 h at room temperature. The cleavage solution was collected, and the resin was rinsed with neat TFA (1.0 mL). The combined TFA fractions were evaporated to near dryness under a stream of N_2_, and the residue was reconstituted in MeCN–H_2_O (100 μL, 1:1, v/v) and filtered (0.22 μm).

#### LC-MS analysis

the resulting solutions were analyzed by LC-MS by applying a gradient of solvent A (0.1% HCOOH in water) and solvent B (0.1% HCOOH in MeCN), rising linearly from 0 to 100% of B over 10.0 min at a flow rate of 0.6 mL min^-1^ and with an injection volume of 40 μL. Total ion chromatograms (TIC) were analyzed by displaying extracted ion chromatograms (EIC) of *m/z* [M+H]^+^ values of the possible linear AIPs, based on the AgrD sequence with an additional C-terminal cysteine amide.

#### AIP validation by cysteine labeling

Experiments were performed as for the AIP enrichment, but immediately after the disulfide reduction step, linear trapped AIPs were treated with *N*-methyl maleimide (10 mM) in MeCN–phosphate buffer (0.1 M, pH = 7.0) (2 mL, 1:1, v/v) for 20 min at 37 °C. Then, the resin was washed with H_2_O (3 × 1 min), DMF (3 × 1 min), and CH_2_Cl_2_ (3 × 1 min) and dried for 15 min under suction, before peptide release from the resin. The sample preparation and LC-MS analyses were performed as described for AIP enrichment above.

#### AIP identification by Fourier-transform ion cyclotron mass spectrometry (FT-ICR-MS)

*S. chromogenes* isolates, SC08 and SC16, were grown in liquid culture overnight (20 h) under vigorous shaking (200 rpm). Liquid cultures were transferred to 50 mL centrifugal tubes and cells were pelleted at 12000 g for 10 min at 4 °C, and subsequently the supernatants were sterile filtered (0.22 μm) into a clean 50 mL centrifugal tube. Supernatants were mixed 1:1 (v/v) with MilliQ water containing 0.1% (v/v) formic acid and loaded onto a preconditioned solid-phase extraction cartridge (5g Supelclean^™^ LC-18, Supelco^®^). The cartridge was washed, first with MilliQ water containing 0.1% (v/v) formic acid, followed by a MeCN–MilliQ water mixture (5:95, v/v) containing 0.1% (v/v) formic acid. Elution was performed using a MeCN–MilliQ water mixture (70:30, v/v) containing 0.1% (v/v) formic acid and immediately frozen solid and lyophilized. The dry material obtained from lyophilization was fractionated by preparative HPLC (applying the same gradient as for all synthetic peptide purifications, see Supplementary Information) and selected fractions were pooled and lyophilized. A crumb of the dry material was dissolved in MeCN–MilliQ water (1:1, v/v) containing 0.1% (v/v) formic acid and used for the analysis detailed below.

High-resolution mass spectrometry analysis was performed in direct infusion mode on a Bruker solariX XR 7T ESI/MALDI-FT-ICR mass spectrometer equipped with an Apollo II ESI-source and a Para Cell analyzer, and controlled by FTMSControl software (Bruker Daltonics, Bremen, Germany). Ions were generated via electrospray ionization (ESI) in positive mode. The instrument was calibrated prior to acquisition with NaTFA cluster-ions and during acquisition using a single-point internal calibration centered at m/z 974.05806. The internal mass calibration (lock-mass) was introduced from a MALDI target plate with Tetrakis(pentafluorophenyl)porphyrin (F₂₀TPP, C_44_H_10_F_20_N_4_) producing the m/z 974.05806 ion as its intact molecular radical cation through direct photo-induced electron ejection during laser desorption ionization (LDI). Laser power was kept low as to make the m/z 974.05806 peak intermediate in signal intensity. All acquisition parameters are provided in the Supplementary Table S4. Broadband spectra were acquired over a mass range of m/z 150.5–4000.0 with a transient data size of 4M. A total of 434 and 512 transients were co-added per spectrum for the SC08 sample and SC16 sample, respectively. Mass accuracy remained within ±0.25 ppm near the calibration anchor, with a maximum mass deviation of +0.73 ppm to –1.64 ppm observed at the mass range extremes (780–1190 Da), confirming unambiguous identification for all targets and their corresponding isotropic (M+1) profiles. Data processing and peak picking were performed using Bruker Compass DataAnalysis 5.0 software.

#### *S. chromogenes* RNAIII expression assessed by quantitative real-time PCR (qPCR)

*S. chromogenes* (isolate SC16) was streaked on TSA and grown overnight at 37 °C. Subsequently, a single colony was used for preculturing in TSB at 37 °C until reaching an optical density at 600 nm (OD_600_ ∼ 0.2). The preculture was diluted to a final OD_600_ = 0.01 in 10 mL TSB cultures (in 100 mL Erlenmeyer flasks) with either 10 μL DMSO or 10 μL DMSO stock containing one of the synthetic peptides (6–8); final peptide concentration were either 100 or 500 nM and cultures were grown at 37 °C with vigorous shaking. Cells were harvested on ice in mid-exponential phase (3 h) and in stationary phase (8 h), immediately centrifuged at 4 °C and the cell pellets were stored at −80 °C. On the following day, cell pellets were thawed on ice and disrupted with glass beads (Sigma-Aldrich) on a FastPrep instrument (M.P. Biomedicals), followed by RNA extraction with the QIAGEN RNeasy kit, according to the manufacturer’s instructions. Using the TURBO-DNA-*free* kit (Invitrogen), RNA samples were DNase treated to remove potential genomic DNA contamination. Purity and concentration were estimated by NanoDrop and integrity was assessed by agarose gel electrophoresis. RNA concentrations of all samples were diluted in RNase-free water to 200 ng/μL and reverse transcribed with the High-Capacity cDNA Reverse Transcription Kit (Applied Biosystems) according to the manufacturer’s instructions. Complementary DNA (cDNA) samples were diluted 1000-fold and used with FastStart Essential DNA Green Master mix (Roche) in a LightCycler96 qPCR instrument (Roche), using the following primers: for the reference gene (*pyk*), GACTTATCAAATGCAGTCATCG and GCTAGGTGAAGTTAAGCCAC; for the target gene (RNAIII), GGCTGGAGATATCGTTAACAC and GCATTTGGGAGAATGATTACTTC. Obtained C_q_ values were analyzed by the 2^ΔΔCq^ method for relative quantification of RNAIII expression ^39^.

### Gene sequencing

*S. chromogenes* isolates SC01–34 were streaked on TSA and grown overnight. Single colonies of each isolate were resuspended in 20 μL nuclease-free water containing lysostaphin (50 μg/mL) and incubated at 37 °C for 15 min and subsequently at 99 °C for 15 min. These boil-lysates were used as templates in polymerase chain reaction (PCR) on the target genes: *agrD* (*S. chromogenes agr*-II type), using primers CACATTGACTATCTAAAAGTAC and CTATTAAAGCAGTAATAAATGC; *agrD* (*S. chromogenes agr*-III type), using primers GCTGTAATAACAGCAATAAGTGC and CGATTAGGTATGCAAGTGTTCG; *agrB* (*S. chromogenes agr*-II type), using primers GGCATAAAAACATAACAGTTACG and GATCCATAGCAGCAAAGTTAC; *agrB* (*S. chromogenes agr*-III type), using primers GGCATAAAAACATAACAGTTACG and GGATTAATAGACGCAAAGTTTCC; *mroQ*, using primers GCGAGCTTGATATTGATTGC and GCACTCGAAACACTTAAGTGC. Expected PCR products were assessed by agarose gel electrophoresis prior to clean-up using GeneJET PCR Purification Kit (Thermo Scientific). Purified PCR products were sent for commercial Sanger sequencing by Macrogen Europe. Sequencing data was analyzed using Geneious Prime software (version 2024.0.4).

### Heterologous expression of *agrBD* from *S. chromogenes*

A fragment containing *agrBD* from the *S. chromogenes* isolate SC20 was amplified by PCR using Phusion Hotstart II High-Fidelity DNA Polymerase (Thermo Scientific) from a boil lysate, using primers GATACAAGATCTATTGAATAAGGGGGAAAGCC and GATACAGAATTCAAATTATTCCACTTCTCTTAATTCTTTTG, containing restriction sites for BglII and EcoRI for incorporation into the expression vector pRAB12-*lacZ* ^57^. After purification of the fragment using GeneJET PCR Purification Kit (Thermo Scientific), the fragment and the vector were digested with FastDigest BglII/EcoRI restriction enzymes (Thermo Scientific). The vector was additionally treated with FastAP alkaline phosphatase, before ligating the digested fragment and vector using T4 DNA Ligase (Thermo Scientific). The ligated plasmid pRAB12-*agrBD*_SC20_ was cloned in *E. coli* IM08B and purified with GeneJET Plasmid Miniprep Kit (Thermo Scientific). A chromosomal transposon insertion mutation in *mroQ* was introduced to *S. aureus* 8325-4Δ*agr* by transduction (phage ϕ11) from the Nebraska Transposon Mutant Library strain NE1262 to yield the mutant *S. aureus* 8325-4Δ*agr*-*mroQ^−^*/Erm^R^. Erythromycin resistance was removed via allelic exchange by vector pTnT using temperature-mediated chromosomal integration and *secY*-mediated counter selection, resulting in the mutant *S. aureus* 8325-4Δ*agr*-*mroQ*^-58^. The plasmid pRAB12-*agrBD*_SC20_ was introduced into *S. aureus* 8325-4Δ*agr* and *S. aureus* 8325-4Δ*agr*-*mroQ*^-^ by electroporation and subsequently confirmed by colony PCR. Both mutants were grown overnight at 37 °C in TSB with chloramphenicol (10 μg/mL) and was then back-diluted in 50 mL TSB (final OD_600_ = 0.01) and grown at 37 °C to an OD_600_ ∼0.2, at which point expression from pRAB12-*agrBD*_SC20_ was induced with anhydrotetracycline (0.2 μg/mL). The cultures of both mutants were grown overnight, centrifuged for 10 min at 10000 g, and filtered (0.22 μm) before being subjected to AIP trapping as described for AIP enrichment and identification by mass spectrometry above, with modification to the LC-MS analysis. LC-MS analysis was conducted with an Agilent 6410 Triple Quadrupole LC-MS using a Zorbax RRHD Eclipse Plus C18 column (1.8 μm, 80 Å, 50 × 2.1 mm) and applying a gradient of solvent A (0.1% HCOOH in water) and solvent B (0.1% HCOOH in MeCN), rising linearly from 5 to 90% of B over 10.0 min at a flow rate of 0.75 mL min^-1^ and with an injection volume of 20 μL. Total ion chromatograms (TIC) were analyzed with Agilent MassHunter Workstation software to identify possible linear AIPs, based on the AgrD sequence with an additional C-terminal cysteine amide.

### Inhibition of quorum sensing in *S. aureus* and *S. epidermidis*

Quorum sensing reporter strains of *S. aureus* (AH1677 [*agr*-I], AH430 [*agr*-II], AH1747 [*agr*-III] and AH1872 [*agr*-IV]) and of *S. epidermidis* (AH3408 [*agr*-I], AH3623 [*agr*-II], and AH3409 [*agr*-III]), expressing yellow fluorescent protein (YFP) or superfolder green fluorescent protein (sGFP) upon *agr* activation, respectively [previously constructed in the Horswill laboratory ^37,59^] were grown overnight at 37 °C in TSB (with 10 μg/mL chloramphenicol for *S. aureus* reporters and 10 μg/mL erythromycin for *S. epidermidis* reporters). On the following day, peptide DMSO stocks (1 mM) were diluted in TSB and 15 μL was added to black, flat clear-bottomed, 96-well plates and mixed with 135 μL of overnight culture (back diluted 1:100 in TSB containing the relevant antibiotic prior). Assay plates were shaken (1000 rpm) in a humidified incubator at 37 °C for 22 hours, after which fluorescence (for YFP: excitation 500 nm and emission 541 nm; for sGFP: excitation 479 nm and emission 520 nm; automatic gain adjustment) and optical density (OD_600_) were read in a plate reader. All peptides were first tested in three individual assays with technical triplicates at 1 μM and 50 nM peptide concentration. Background fluorescence, as measured from media wells containing only TSB (150 μL), was subtracted from fluorescence measured from the peptide-containing wells and positive controls wells (containing 15 μL TSB instead of peptide dilution). Then, the fluorescence from each individual well was divided by the OD_600_ measured from the same well. Average fluorescence/OD_600_ from positive control wells, were used as 100% *agr* activity for normalization of peptide-containing wells. In the case of at least 75% inhibition at 50 nM against a given reporter strain, the respective peptide was assayed further at 2.5 nM, and at 0.125 nM in the case of at least 75% inhibition at 2.5 nM.

### Truncation of heavy isotope-labeled peptides

Supernatants from strains SC08 and SC16 were prepared as described in the AIP identification by Fourier-transform ion cyclotron mass spectrometry (FT-ICR-MS) section above. After harvesting the supernatants, these were pH-adjusted (pH 7.0–7.4) if necessary. The peptide ^15N^*S_ch_*AIP-II_12_ (**^15^N_2_-9**) was added at a final concentration of 10 μM to i) SC08 supernatant, ii) SC08 supernatant containing a protease inhibitor cocktail (SIGMAFAST™, Sigma-Aldrich) at working concentration, and iii) TSB medium. Likewise, the peptide ^15N^*S_ch_*AIP-III_12_ (**^15^N_2_-10**) was added at a final concentration of 4 μM to i) SC16 supernatant, ii) SC16 supernatant containing a protease inhibitor cocktail (SIGMAFAST, Sigma-Aldrich) at working concentration, and iii) TSB medium. Inhibitor cocktail was added to the respective samples 20 min prior to peptide addition. The mixtures were incubated for 4 hours at 37 °C with shaking and pH-adjusted (pH 7.0– 7.4) after incubation if needed. An aqueous TCEP solution (0.5 M, pH 7.0) was added to the mixtures (final concentration = 10 mM) and AIP trapping was performed with a time-reduced 4-hour incubation but otherwise as described in the AIP enrichment and identification by mass spectrometry section above.

### Whole-genome sequencing analysis

*S. chromogenes* isolates SC08 and SC16 were whole-genome sequence, using an in-house service. They performed 2×250bp paired-end sequencing on an Illumina MiSeq instrument. Libraries were prepared using Illumina DNA Prep and the MiSeq instrument was programmed to perform adapter trimming of the raw reads. Raw read files were imported into Geneious Prime (Version 2026.1.2), paired and then trimmed using BBDuk Adapter/Quality Trimming (Version 38.84). The paired reads were mapped to a reference genome (GenBank accession no. GCA_026650245.1) using the Geneious mapper algorithm with Medium Sensitivity/Fast and iterated up to 5 times. Consensus sequences were extracted for all annotations containing the terms “protease” or “peptidase”. All sequences were analyzed with the SignalP6.0 web server (https://services.healthtech.dtu.dk/services/SignalP-6.0/) ^60^ to filter putatively secreted proteins. Subsequently, the list of putatively secreted proteins was analyzed using the DeepTMHMM-1.0 web server (https://services.healthtech.dtu.dk/services/DeepTMHMM-1.0/) to identify hits that were not predicted to localize in the membrane, thus representing proteins secreted into the extracellular environment.

### RNA sequencing

Liquid culture of *S. chromogenes* strains SC08 and SC16 in early exponential-phase (OD_600_ ≈ 0.3) was diluted to OD_600_ ≈ 0.01 in TSB. *S_ch_*AIP-II_9_ (**3**) and *S_ch_*AIP-III_9_ (**6**) (1 mM stocks in DMSO) were added to SC08 or SC16, respectively, for a final AIP concentration of 500 nM. Cultures were incubated at 37 °C with linear shaking. Cultures were sampled at OD600 ≈ 1.0 and immediately placed on ice. Cells were harvested by centrifugation (4 min, 12 500 x g, 4 °C) and stored at -70 °C until RNA extraction was performed. Cell pellets were resuspended in 600 µL 2-mercaptoethanol–RLT buffer (1:100) (Qiagen). Glass beads were added and cells were lysed using a FastPrep-24 machine (MP Instruments). RNA was purified using Qiagen RNeasy kit following the manufacturer’s instructions. gDNA was removed using one treatment of RNase-free DNase (Qiagen). RNA quantity and integrity was assessed by NanoDrop One (Thermo Fisher Scientific) and 2100 Bioanalyzer (Agilent). rRNA depletion, library prep, and sequencing were carried out by Amplexa Genetics (Odense, Denmark). The data was returned as short paired-end reads, obtained using Illumina sequencing technology. Snakemake was used to process all samples. The raw reads were cleaned using fastp, with the parameters average Phred quality score ≥ 30, Phred quality score per base ≥ 20, a minimum length of 70 bp, and removal of remnant adapter sequences. Bowtie2 was used to map the trimmed reads to the reference strain *S. chromogenes* MU 970 (NCBI RefSeq assembly GCF_000696815.1), and the mapped reads were quantified using featureCounts. At least 96% of reads were mapped to the reference index, while at least 93% of reads were assigned a feature. The differential gene expression analysis was performed and visualized in R (v4.5.0) using the packages DESeq2 (v1.48.1) and ggplot2 (v4.0.2).

## Supporting information

Supplemental figures, tables, and experimental details

## Acknowledgements

This work was supported by the Independent Research Fund Denmark–Natural Sciences (Grant No. 0135-00427B; C.A.O.), CAPES (Coordenação de Aperfeiçoamento de Pessoal de Nível Superior, Brazil; doctoral fellowship to B.T.-S.), Novo Nordisk Foundation–Interdisciplinary Synergy Programme (Grant No. 0077593; H.I.), and the LEO Foundation Open Competition Grants (LF-OC-19-000039 and LF-OC-21-000901; C.A.O.). We thank Vita Sereika-Bejder for assistance with visualizing AIP biosynthesis displayed in Fig. 1.

## Author contributions

Conceptualization: B.S.S.B., B.T.-S., S.DeV., and C.A.O.; Investigation: B.S.S.B., M.S.B., I.B.P., B.T.-S., T.B.-N., and L.M.; Methodology: B.S.S.B., T.B.-N., and B.H.G.; Formal analysis: B.S.S.B.; Visualization: B.S.S.B., B.H.G., and C.A.O.; Writing–Original Draft: B.S.S.B., B.T.S., and C.A.O.; Writing‒Review & Editing: all authors.; Supervision: B.S.S.B., B.H.G., M.S.B., H.I., S.DeV., and C.A.O.; Project Administration: C.A.O.; Funding Acquisition: C.A.O.

