## Supplemental figures, tables, and experimental details for "Expanded chemical communication in staphylococci through extracellular proteolytic remodeling of quorum sensing peptides"

**Affiliations**

*E-mail: cao@sund.ku.dk or benjamin.bejder@sund.ku.dk

### Table of Contents



- Supplementary Figures ... 3
  - Identification of *agr* groups of *S. epidermidis* isolates from human nasal swabs ... 3
  - LC-MS analysis of sequence-guided identifications of autoinducing peptides (AIPs) from isolates of bovine-associated non-aureus staphylococci ... 7
  - Control trappings of synthetic AIPs ... 42
  - High-resolution mass spectrometry detection of intact *S. chromogenes* AIPs ... 50
  - Chemical derivatisation of natural AIPs ... 52
  - Bar graphs from fluorescent reporter strain assays of quorum sensing interference ... 53
  - RNAIII expression 8 hours post-treatment with exogenous *S. chromogenes* AIPs ... 55
  - Truncation of synthetic AgrD sequence-derived $^{15}N_2$-labeled peptides ... 56
- Supplementary Tables ... 57
  - Bacterial strains and plasmids ... 57
  - Gene sequence data ... 59
  - High-resolution mass spectrometry detection of intact *S. chromogenes* AIPs ... 83
  - Assessment of *agr*-regulated genes in AIP-treated *S. chromogenes* ... 85
- Supplementary Materials and Methods ... 94
  - General information ... 94
  - Peptide synthesis ... 95
    - Synthetic peptides ... 96
- Copies of UPLC traces of synthesized peptides ... 100
- Copies of NMR spectra ... 102
- References ... 112

### Supplementary Figures

#### Identification of *agr* groups of *S. epidermidis* isolates from human nasal swabs

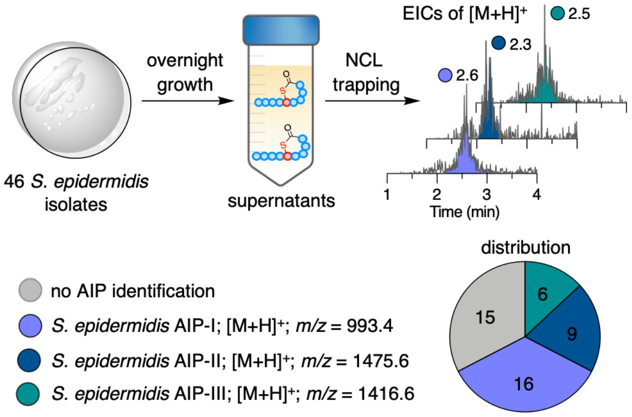


**Figure S1. Identification of AIPs from bacterial supernatants of 46 isolates of *S. epidermidis* from 10 human nasal swabs, by using an improved trapping method**. These experiments yielded an identification frequency of close to 70% (31 of 46), which aligns with our experience with the original method. The most prevalent *agr* group in the ensemble of isolates was *S. epidermidis agr*-I with 16 isolates, followed by 9 *agr*-II, and 6 *agr*-III, while none of the analyzed strains secreted AIPs corresponding to the predicted AIP of *S. epidermidis agr*-IV, which remains unidentified to the best of our knowledge (1). The three different *S. epidermidis* AIPs eluted between 2.00–3.00 min in analytical LC-MS, as shown for the extracted ion chromatograms (EICs) of *m/z* $[M+H]^+$ ($t_R$ = 2.6, 2.3, and 2.5 min). The nasal swab strains were analyzed through combined *m/z* display ($t_R$ = 2.00–3.00 min) and inspection for $[M+H]^+$ and $[M+2H]^{2+}$ corresponding to the trapped AIPs, i.e., linear AIP sequence plus a C-terminal cysteine-amide residue.

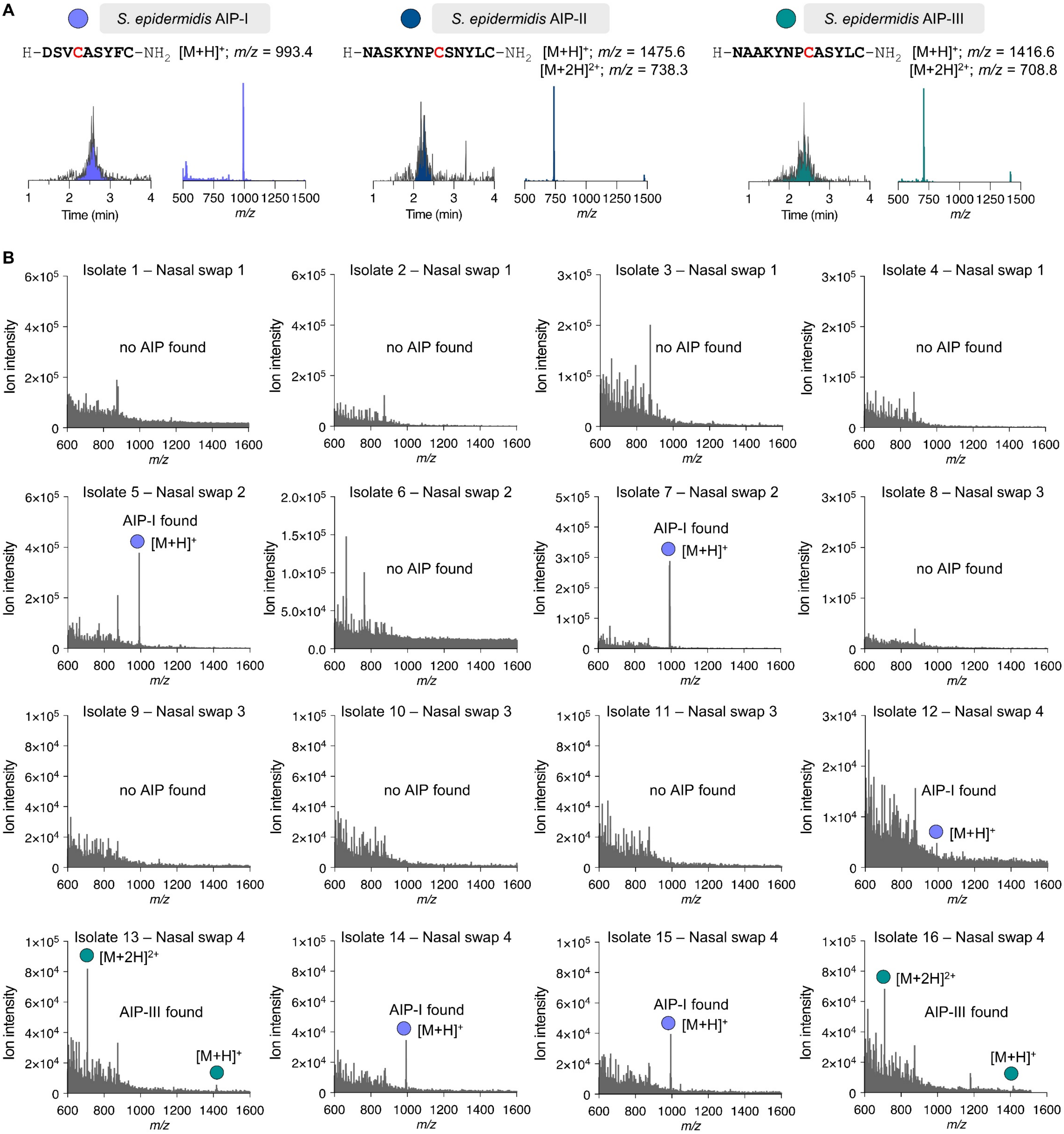



**Figure S2. Identification of AIPs from *S. epidermidis* isolates 1–16.** (**A**) AIP trapping of synthetic *S. epidermidis* AIP-I–III with LC-MS retention time ($t_r$ = 2.6 min for AIP-I; $t_r$ = 2.3 min for AIP-II; $t_r$ = 2.5 min for AIP-III) and *m/z* of display. (**B**) AIP trapping was performed on supernatants of overnight cultures from nasal swap isolates. The final trapping samples were analyzed by LC-MS through combining the *m/z* display from $t_r$ = 2.00–3.00 min.

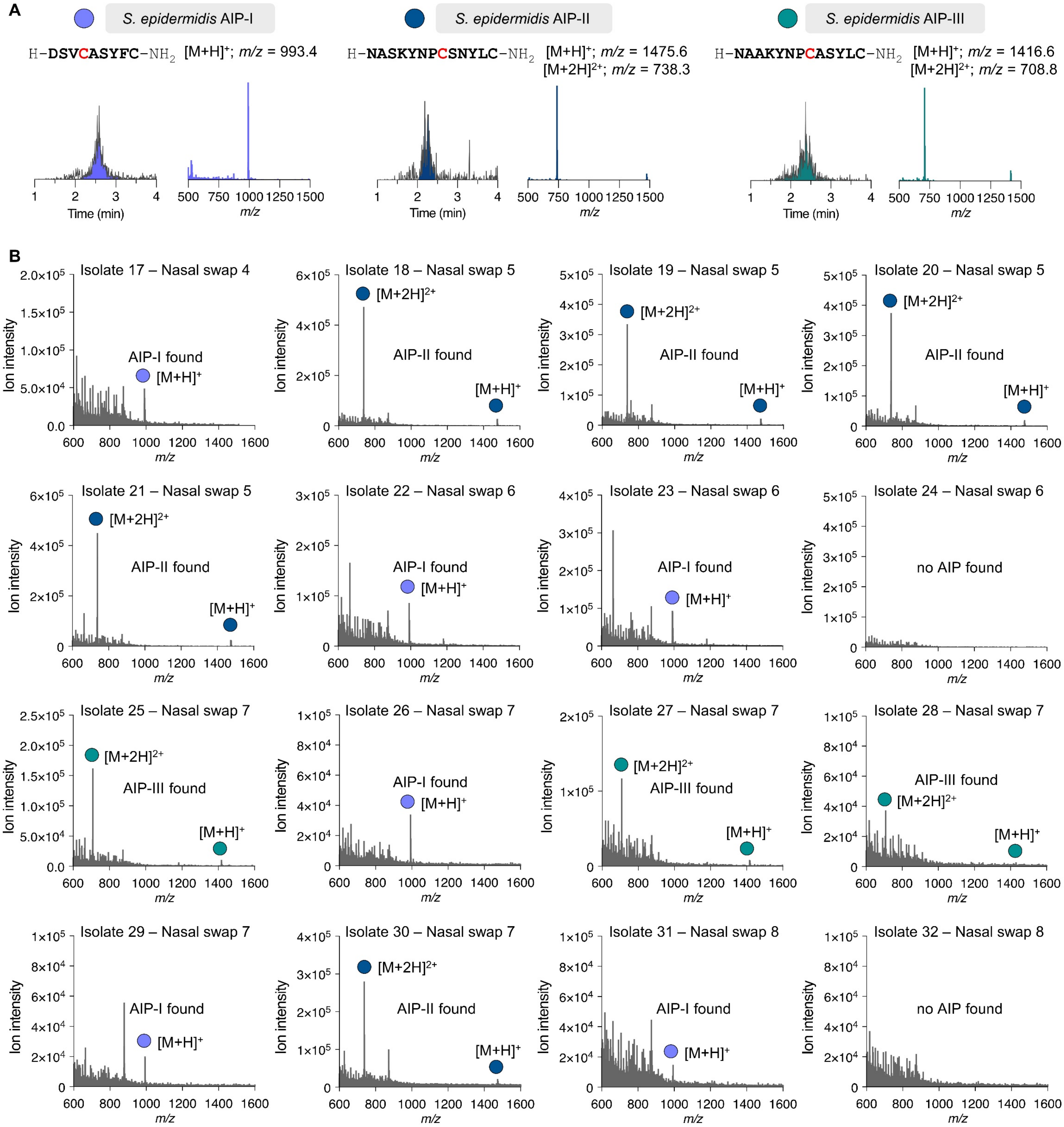



**Figure S3. Identification of AIPs from *S. epidermidis* isolates 17–32.** (**A**) AIP trapping of synthetic *S. epidermidis* AIP-I–III with LC-MS retention time ($t_r$ = 2.6 min for AIP-I; $t_r$ = 2.3 min for AIP-II; $t_r$ = 2.5 min for AIP-III) and *m/z* of display. (**B**) AIP trapping was performed on supernatants of overnight cultures from nasal swap isolates. The final trapping samples were analyzed by LC-MS through combining the *m/z* display from $t_r$ = 2.00–3.00 min.

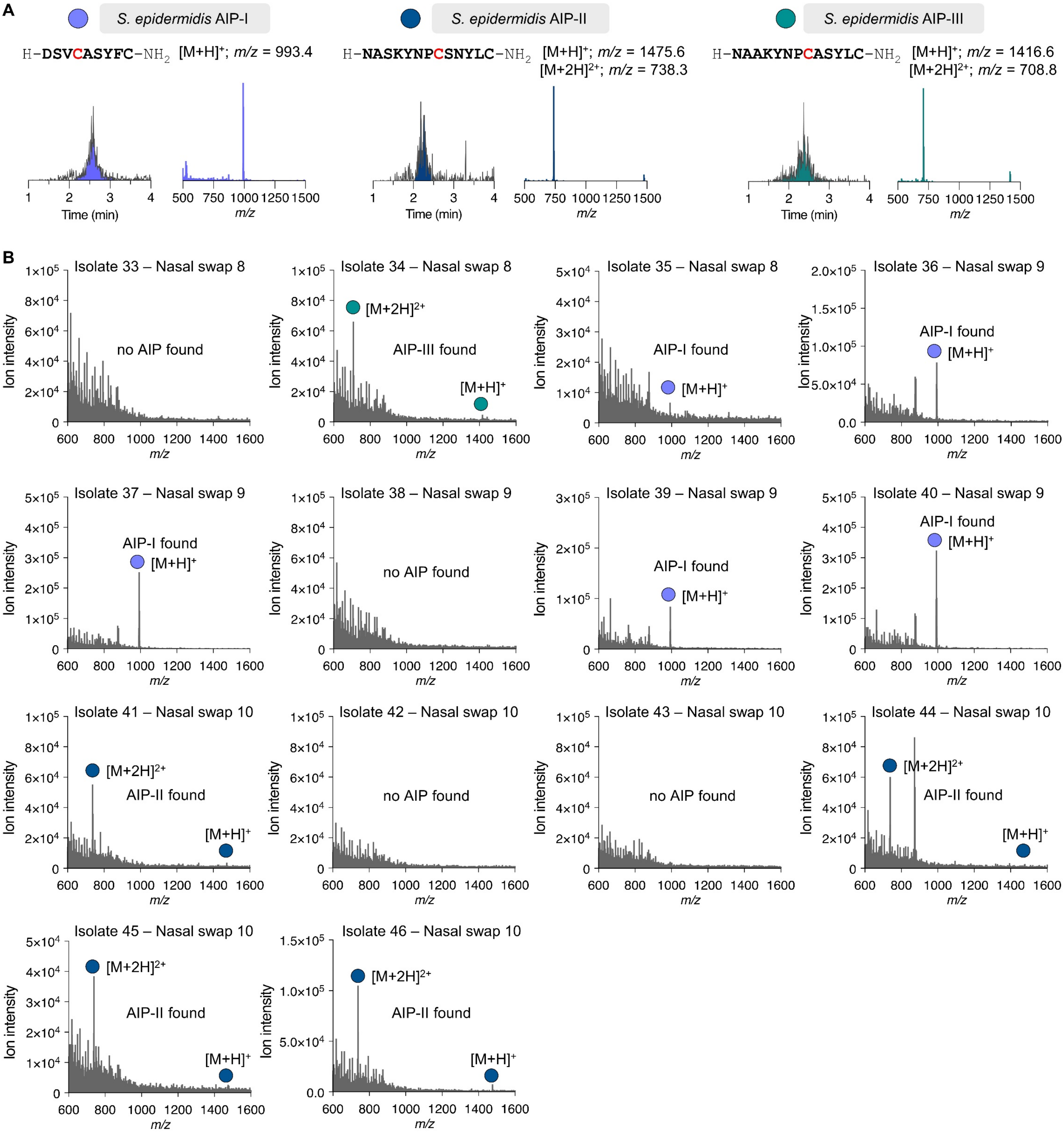


**Figure S4. Identification of AIPs from *S. epidermidis* isolates 33–46.** (**A**) AIP trapping of synthetic *S. epidermidis* AIP-I–III with LC-MS retention time ($t_r$ = 2.6 min for AIP-I; $t_r$ = 2.3 min for AIP-II; $t_r$ = 2.5 min for AIP-III) and *m/z* of display. (**B**) AIP trapping was performed on supernatants of overnight cultures from nasal swap isolates. The final trapping samples were analyzed by LC-MS through combining the *m/z* display from $t_r$ = 2.00–3.00 min.

### LC-MS analysis of sequence-guided identifications of autoinducing peptides (AIPs) from isolates of bovine-associated non-aureus staphylococci

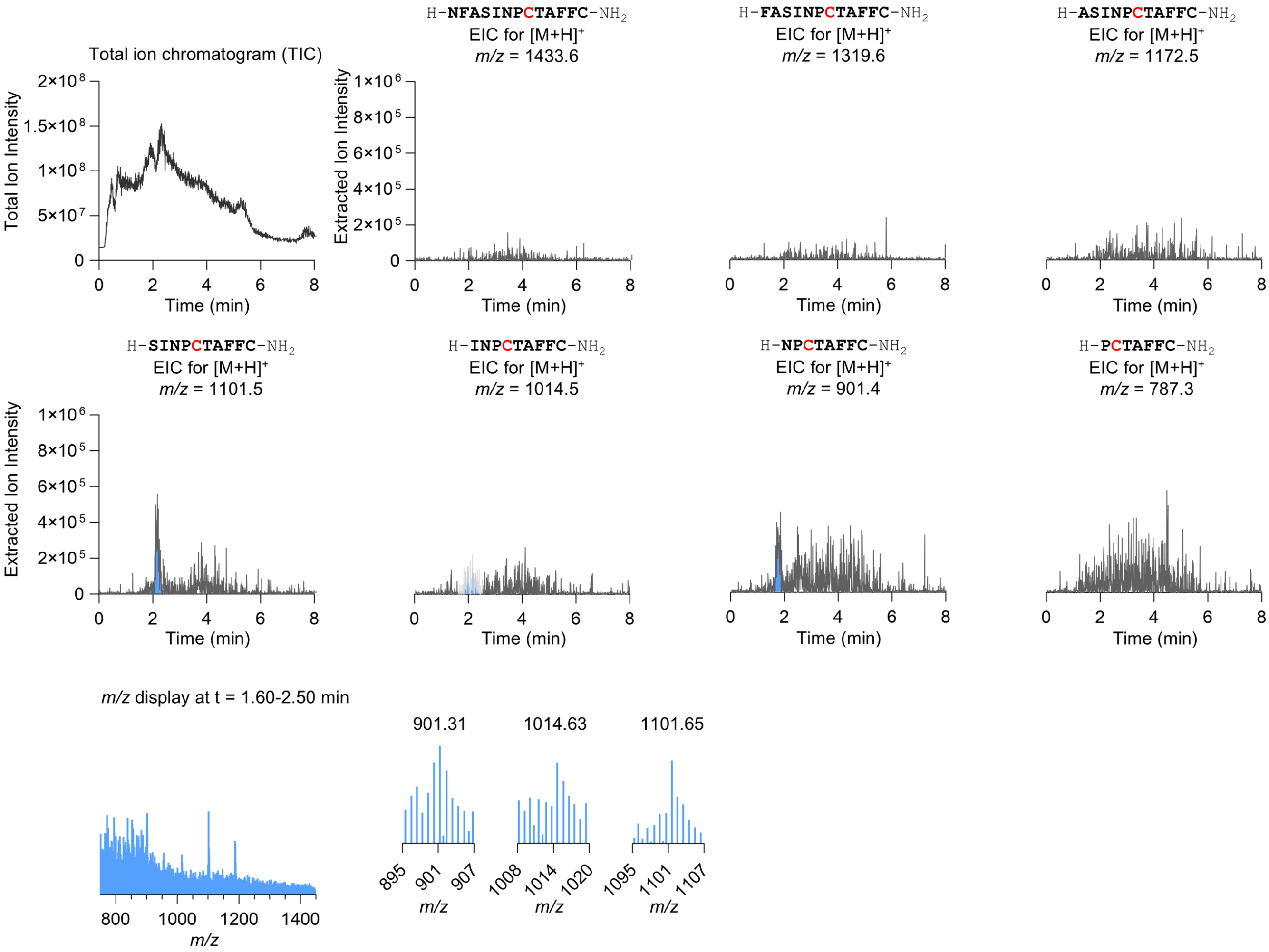


**Figure S5. AIP trapping from *S. chromogenes* isolate SC01.** Extracted ion chromatograms (EIC) of *m/z* = $[M+H]^+$ of possible linear AIP sequences including a C-terminal cysteine amide residue. Identified *m/z* values are highlighted in zoomed-in mass spectra and match $[M+H]^+$ adducts of AIPs derived from the precursor peptide AgrD of *S. chromogenes agr*-III specificity group.

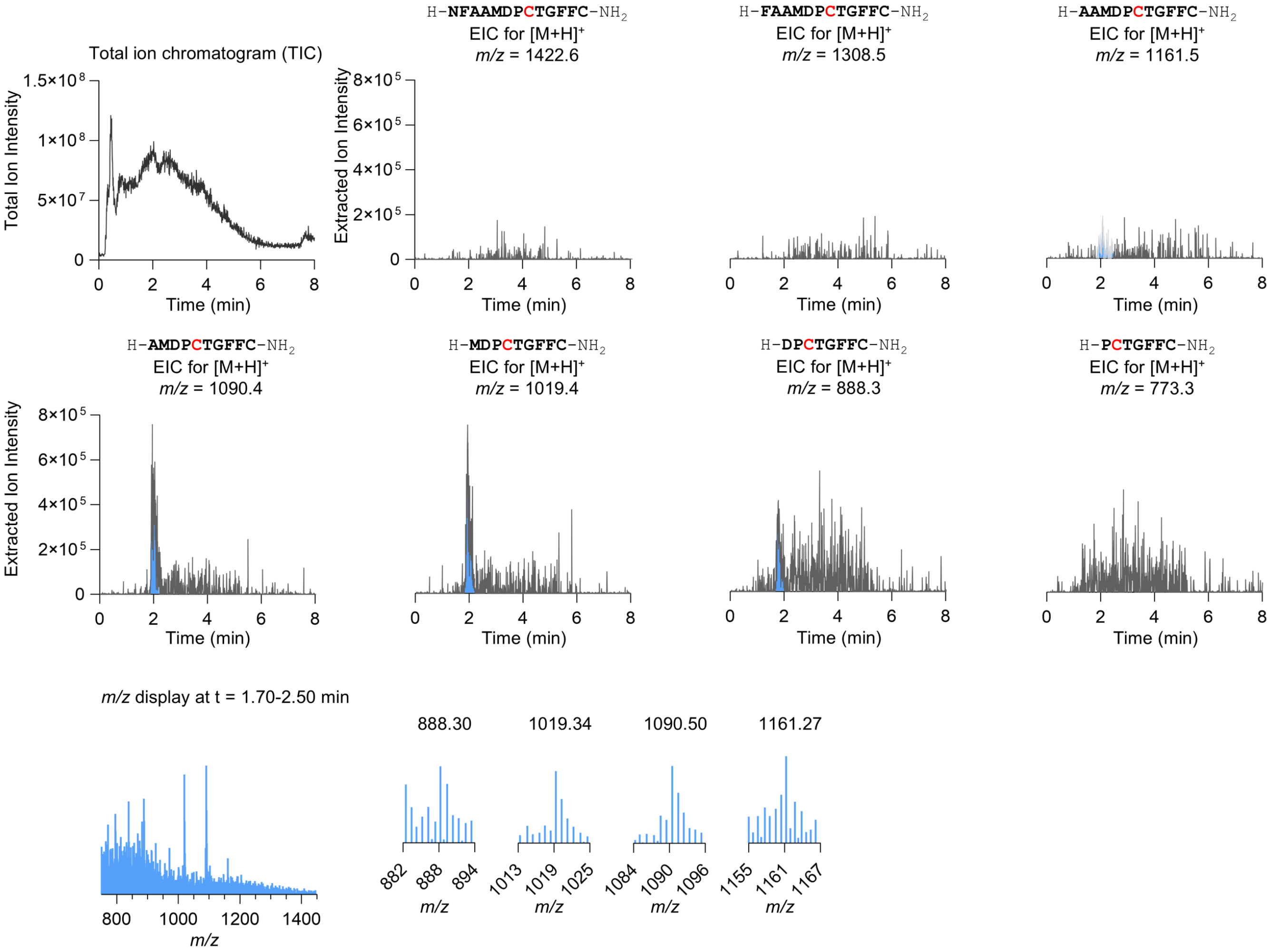


**Figure S6. AIP trapping from *S. chromogenes* isolate SC03.** Extracted ion chromatograms (EIC) of *m/z* = $[M+H]^+$ of possible linear AIP sequences including a C-terminal cysteine amide residue. Identified *m/z* values are highlighted in zoomed-in mass spectra and match $[M+H]^+$ adducts of AIPs derived from the precursor peptide AgrD of *S. chromogenes agr*-II specificity group.

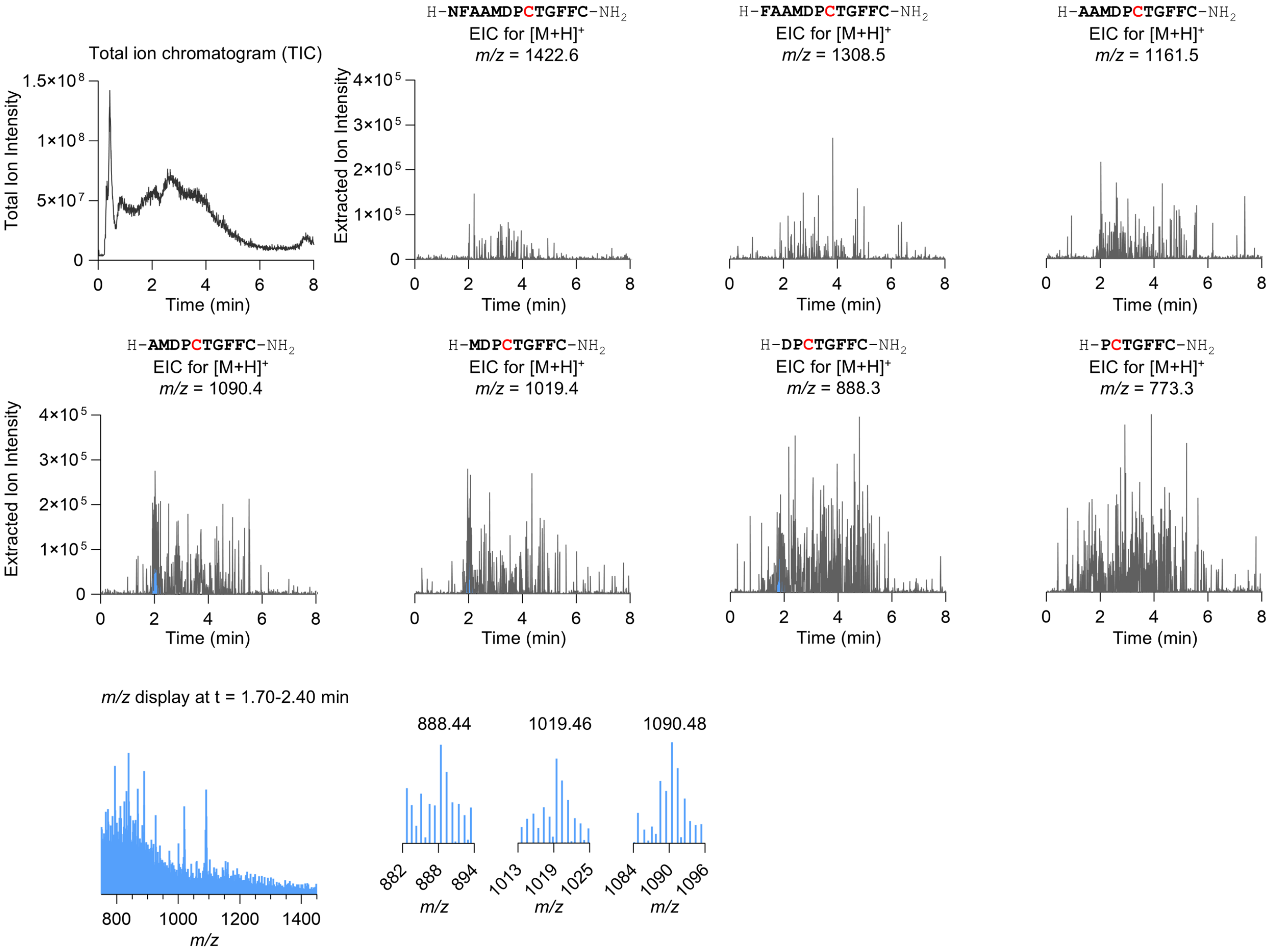


**Figure S7. AIP trapping from *S. chromogenes* isolate SC04.** Extracted ion chromatograms (EIC) of $m/z = [M+H]^+$ of possible linear AIP sequences including a C-terminal cysteine amide residue. Identified *m/z* values are highlighted in zoomed-in mass spectra and match $[M+H]^+$ adducts of AIPs derived from the precursor peptide AgrD of *S. chromogenes agr*-II specificity group.

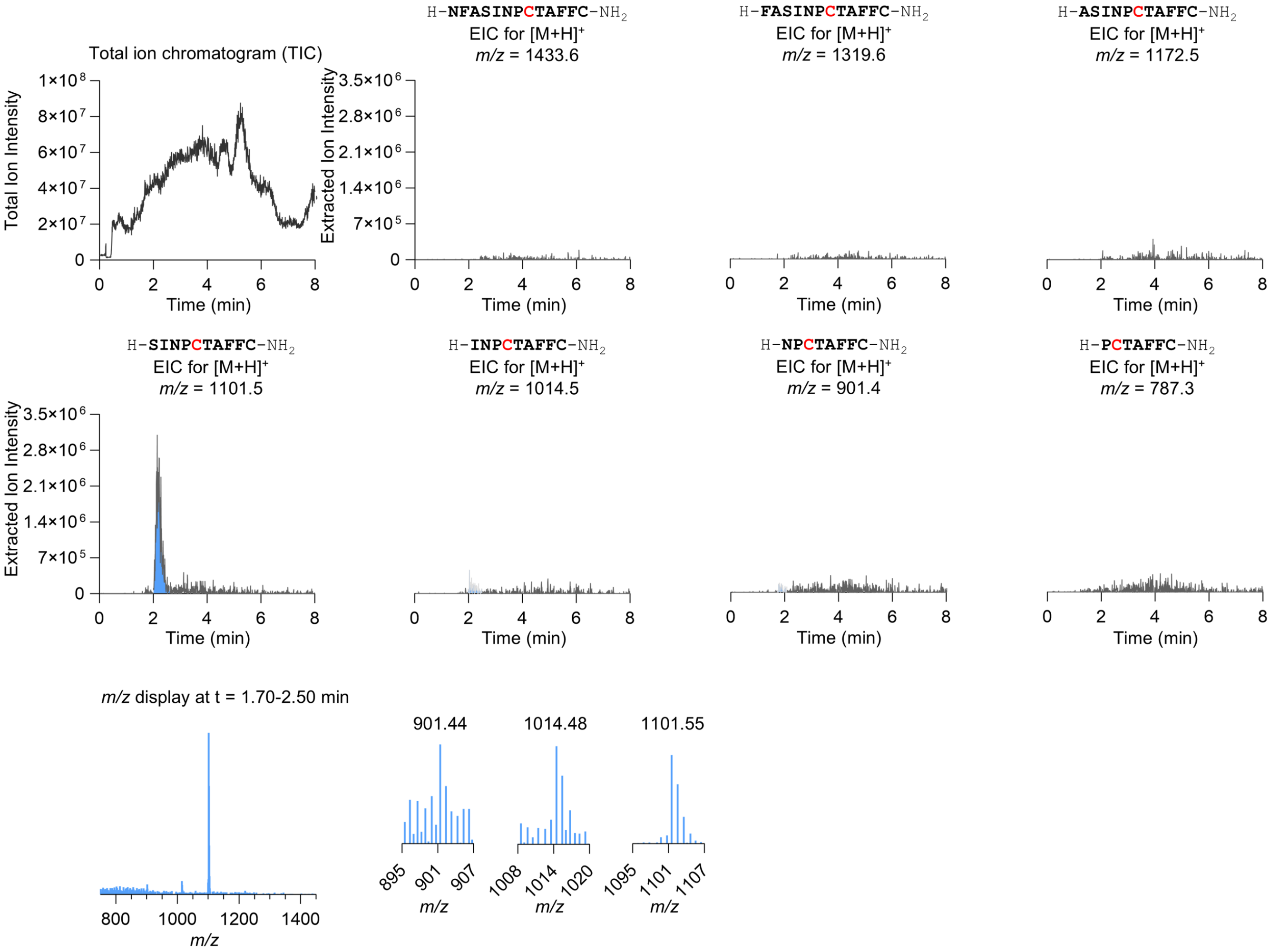


**Figure S8. AIP trapping from *S. chromogenes* isolate SC05.** Extracted ion chromatograms (EIC) of $m/z = [M+H]^+$ of possible linear AIP sequences including a C-terminal cysteine amide residue. Identified *m/z* values are highlighted in zoomed-in mass spectra and match $[M+H]^+$ adducts of AIPs derived from the precursor peptide AgrD of *S. chromogenes agr*-III specificity group.

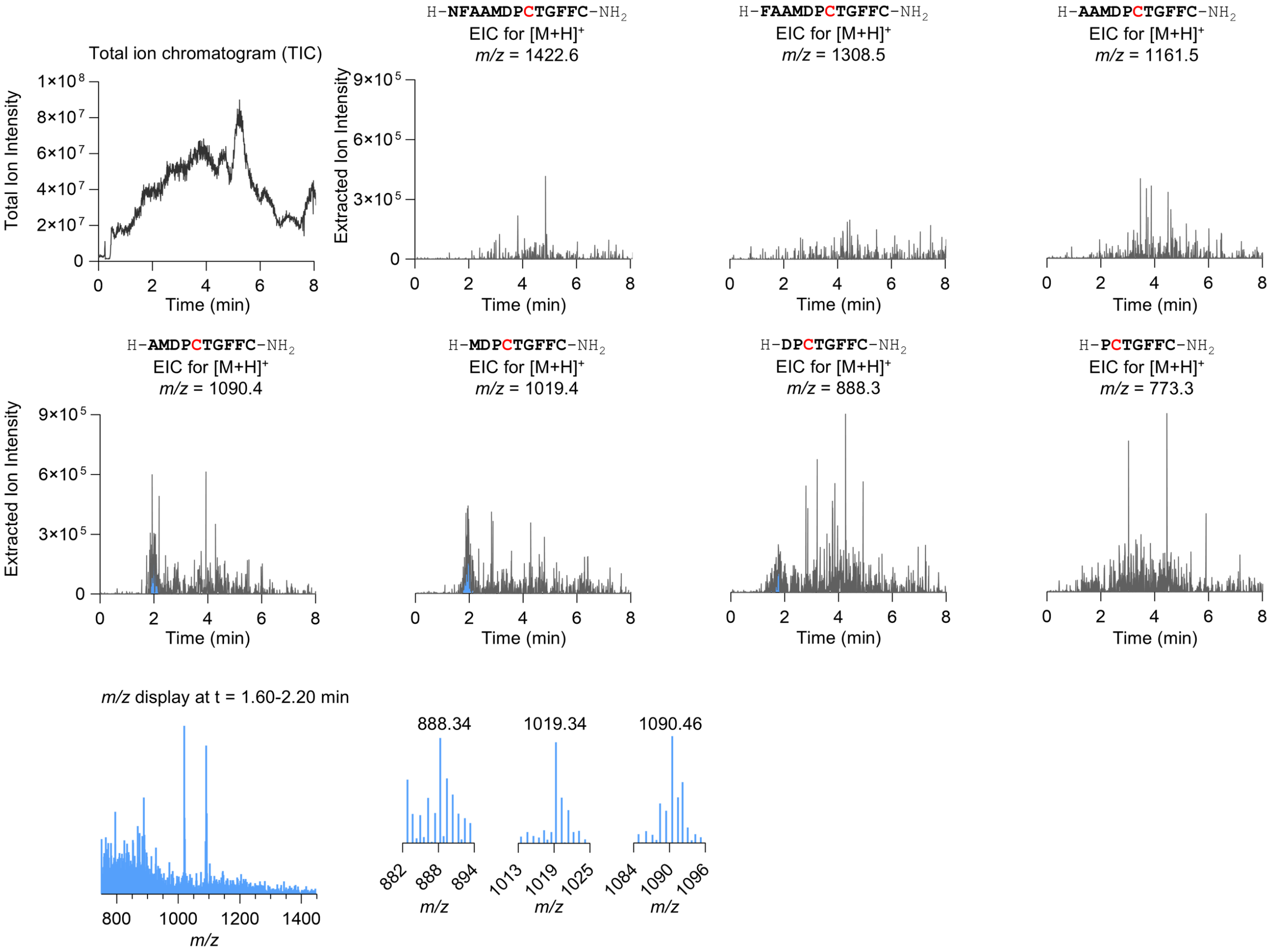


**Figure S9. AIP trapping from *S. chromogenes* isolate SC06.** Extracted ion chromatograms (EIC) of *m/z* = $[M+H]^+$ of possible linear AIP sequences including a C-terminal cysteine amide residue. Identified *m/z* values are highlighted in zoomed-in mass spectra and match $[M+H]^+$ adducts of AIPs derived from the precursor peptide AgrD of *S. chromogenes agr*-II specificity group.

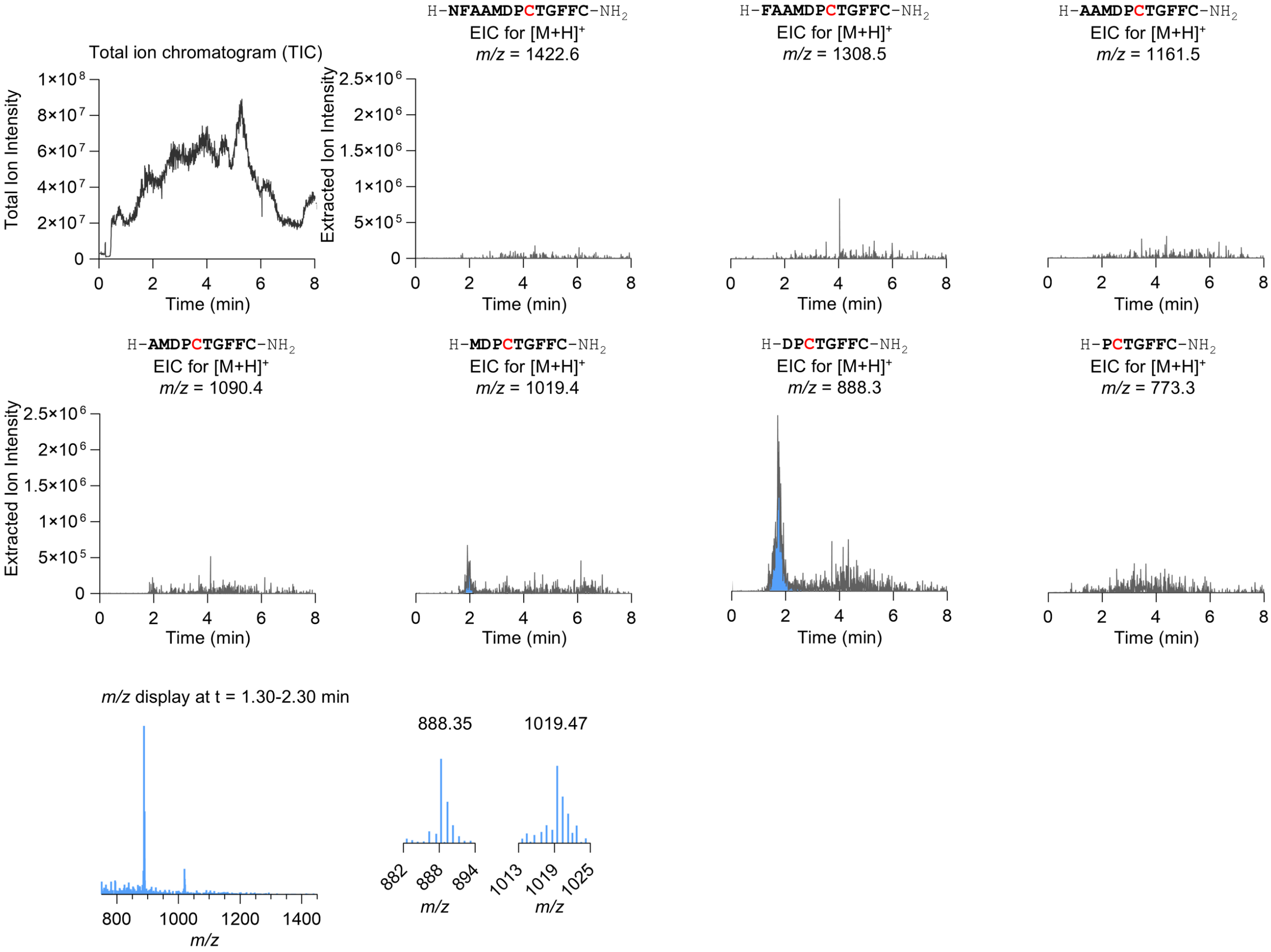



**Figure S10. AIP trapping from *S. chromogenes* isolate SC07.** Extracted ion chromatograms (EIC) of *m/z* = $[M+H]^+$ of possible linear AIP sequences including a C-terminal cysteine amide residue. Identified *m/z* values are highlighted in zoomed-in mass spectra and match $[M+H]^+$ adducts of AIPs derived from the precursor peptide AgrD of *S. chromogenes agr*-II specificity group.

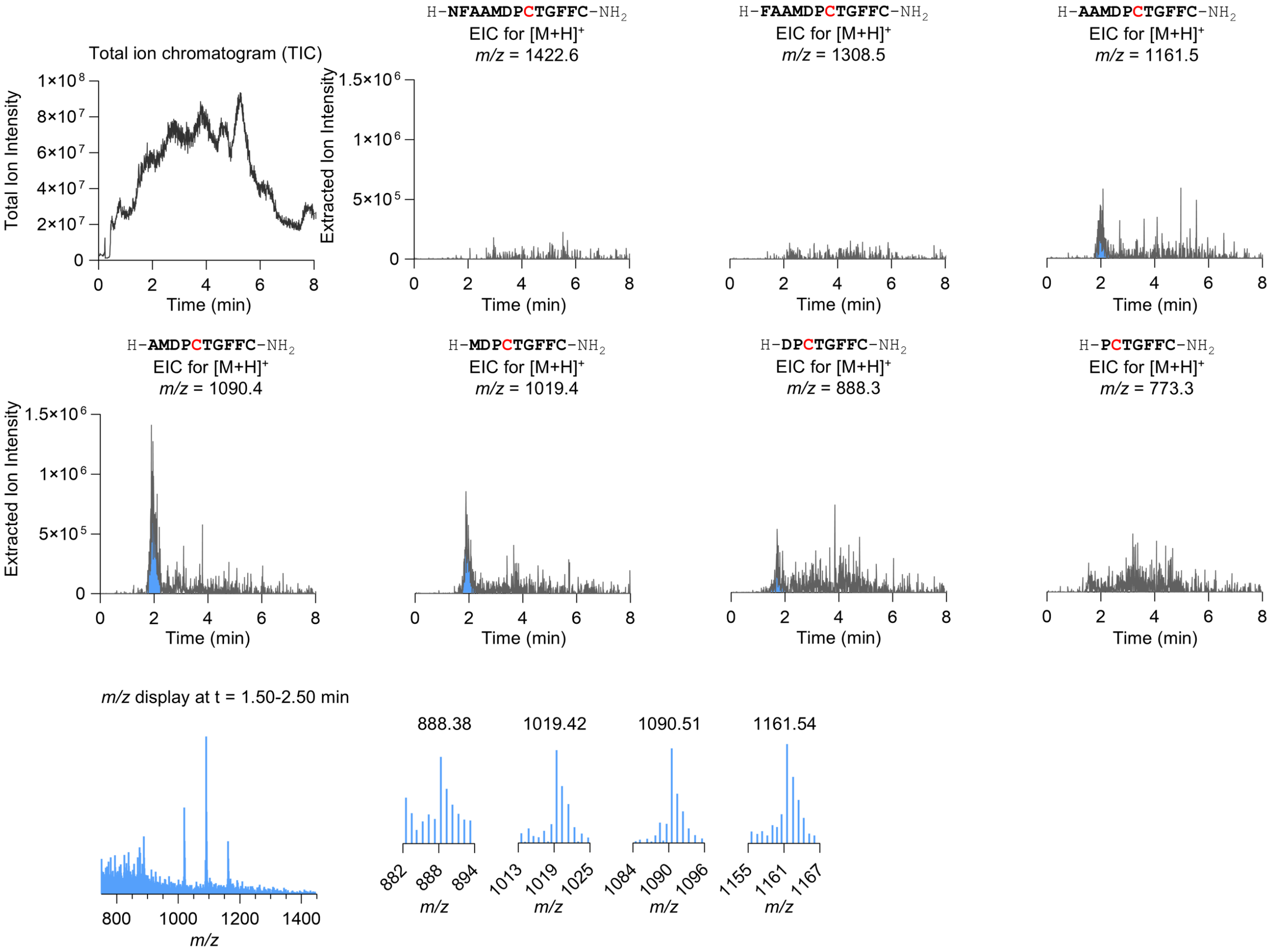


**Figure S11. AIP trapping from *S. chromogenes* isolate SC08.** Extracted ion chromatograms (EIC) of $m/z = [M+H]^+$ of possible linear AIP sequences including a C-terminal cysteine amide residue. Identified *m/z* values are highlighted in zoomed-in mass spectra and match $[M+H]^+$ adducts of AIPs derived from the precursor peptide AgrD of *S. chromogenes agr*-II specificity group.

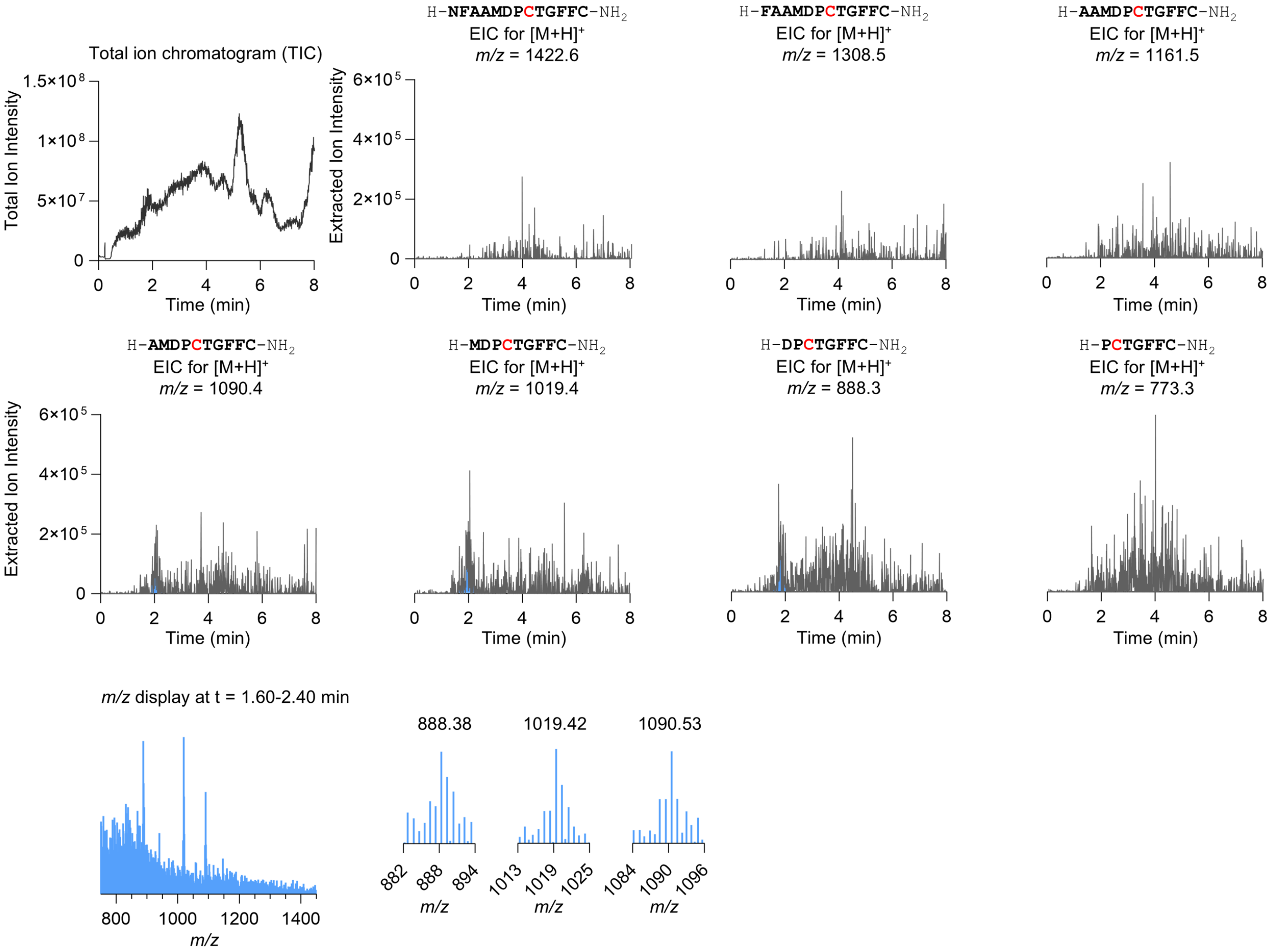


**Figure S12. AIP trapping from *S. chromogenes* isolate SC09.** Extracted ion chromatograms (EIC) of $m/z = [M+H]^+$ of possible linear AIP sequences including a C-terminal cysteine amide residue. Identified *m/z* values are highlighted in zoomed-in mass spectra and match $[M+H]^+$ adducts of AIPs derived from the precursor peptide AgrD of *S. chromogenes agr*-II specificity group.

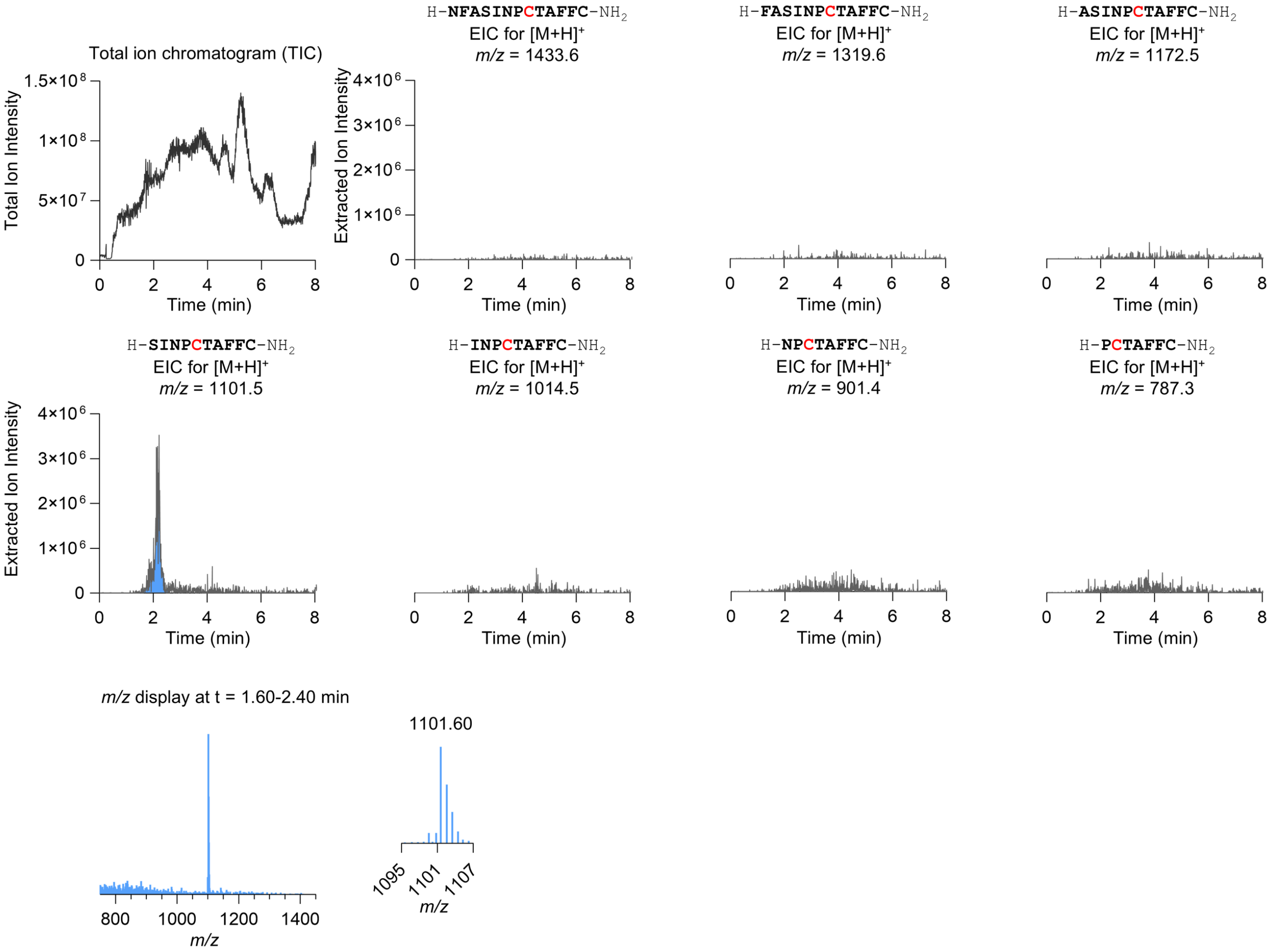



**Figure S13. AIP trapping from *S. chromogenes* isolate SC10.** Extracted ion chromatograms (EIC) of $m/z = [M+H]^+$ of possible linear AIP sequences including a C-terminal cysteine amide residue. Identified *m/z* values are highlighted in zoomed-in mass spectra and match $[M+H]^+$ adducts of AIPs derived from the precursor peptide AgrD of *S. chromogenes agr*-III specificity group.

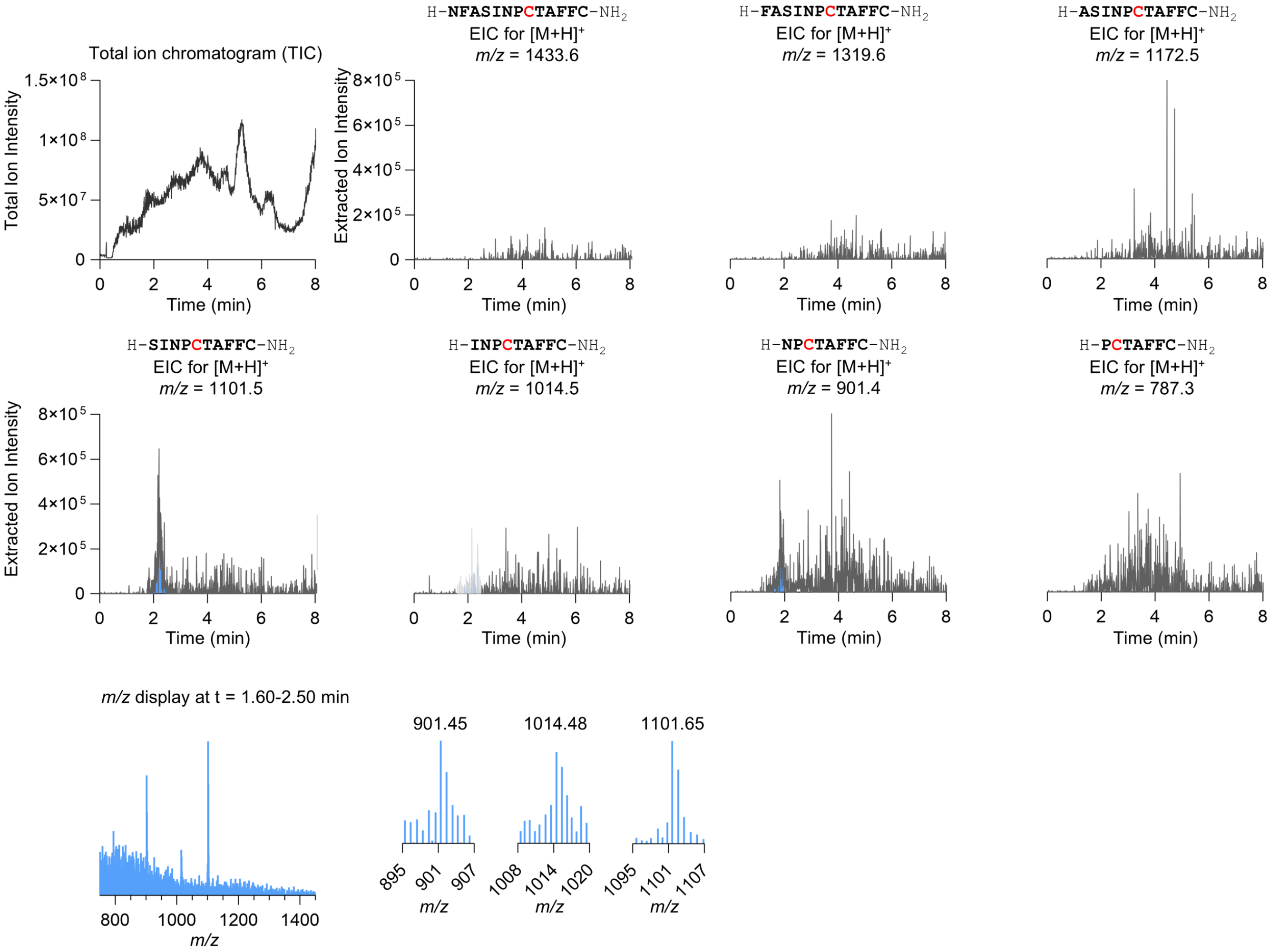


**Figure S14. AIP trapping from *S. chromogenes* isolate SC11.** Extracted ion chromatograms (EIC) of $m/z = [M+H]^+$ of possible linear AIP sequences including a C-terminal cysteine amide residue. Identified *m/z* values are highlighted in zoomed-in mass spectra and match $[M+H]^+$ adducts of AIPs derived from the precursor peptide AgrD of *S. chromogenes agr*-III specificity group.

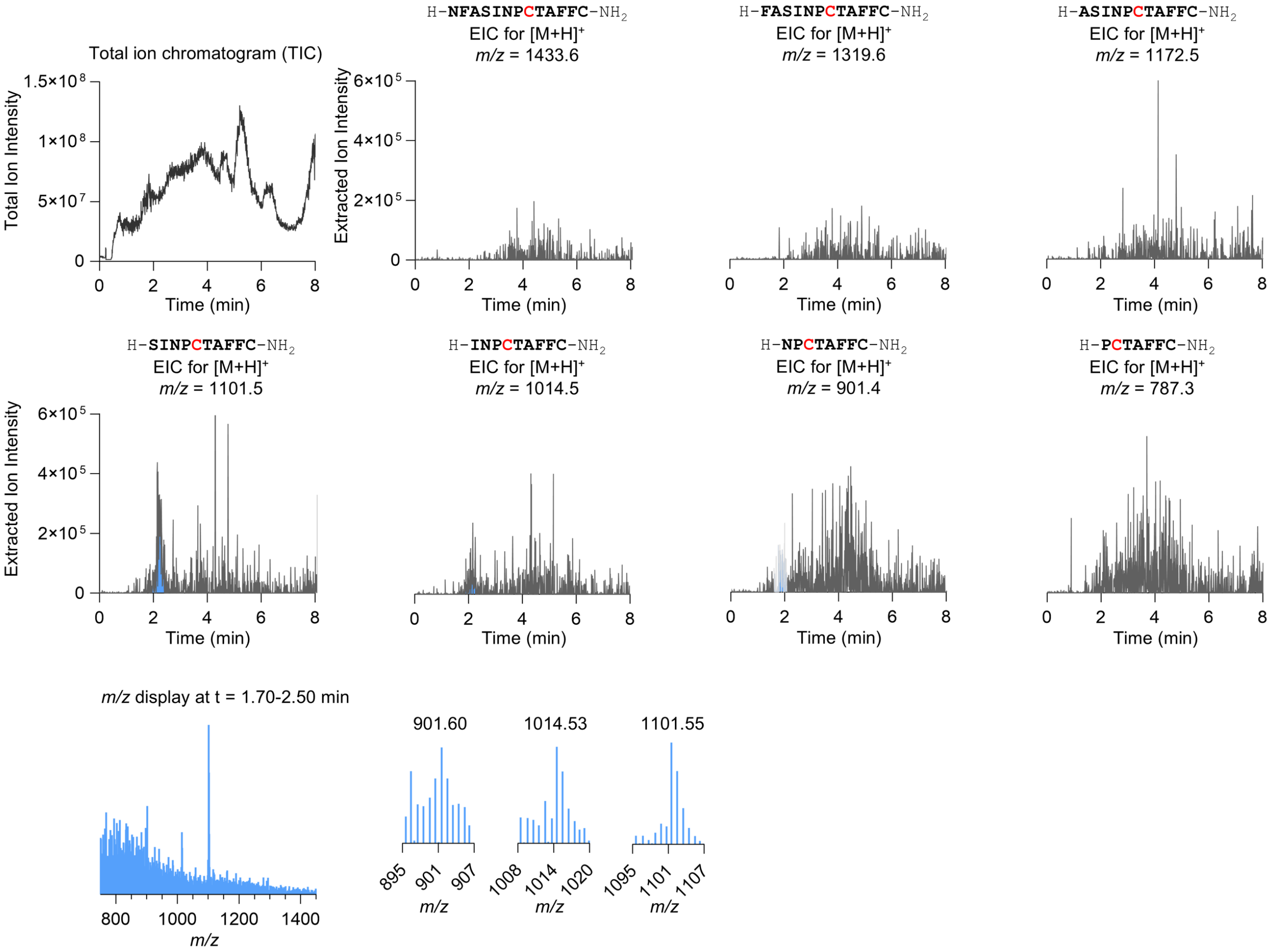


**Figure S15. AIP trapping from *S. chromogenes* isolate SC12.** Extracted ion chromatograms (EIC) of *m/z* = $[M+H]^+$ of possible linear AIP sequences including a C-terminal cysteine amide residue. Identified *m/z* values are highlighted in zoomed-in mass spectra and match $[M+H]^+$ adducts of AIPs derived from the precursor peptide AgrD of *S. chromogenes agr*-III specificity group.

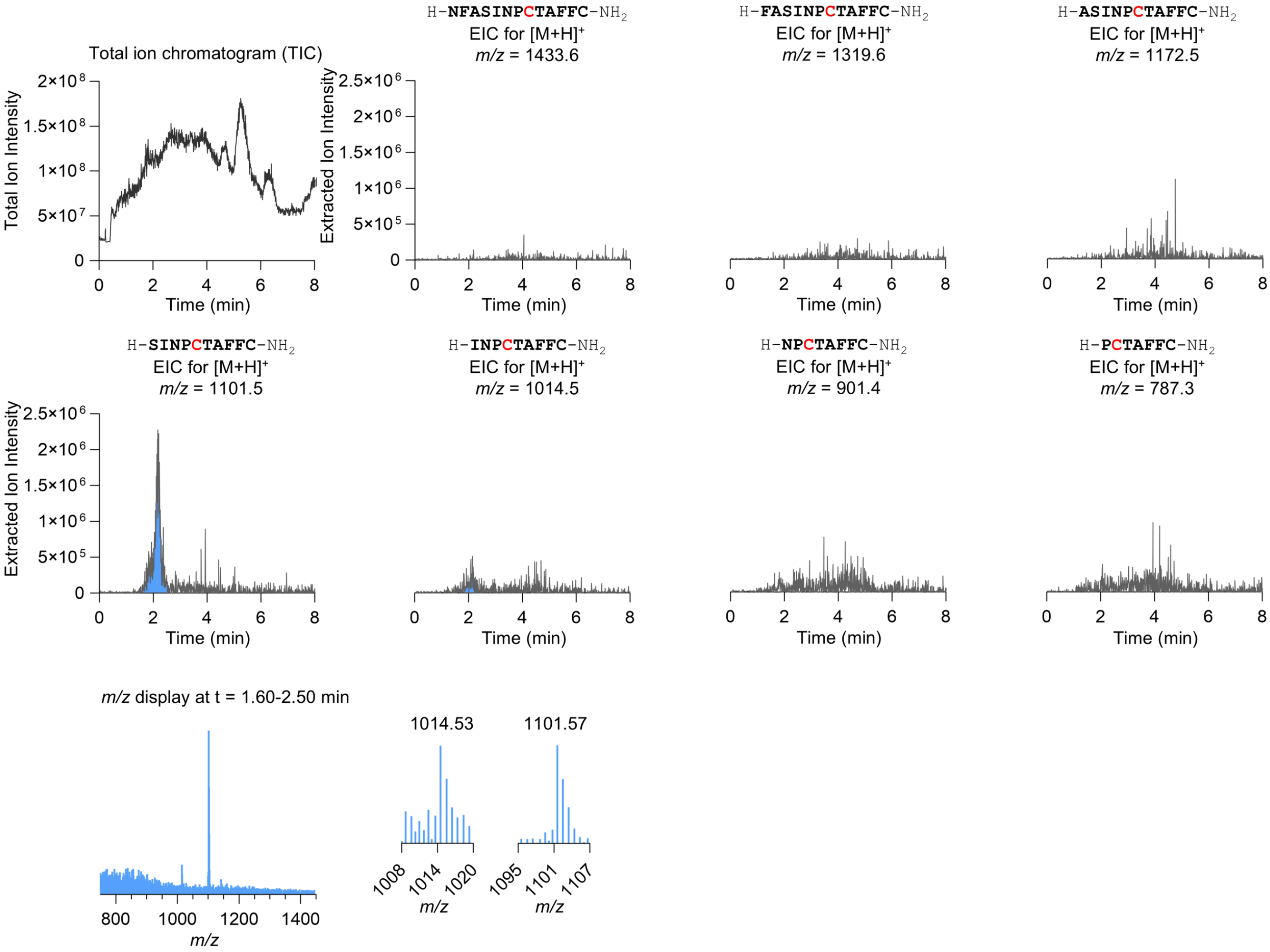



**Figure S16. AIP trapping from *S. chromogenes* isolate SC13.** Extracted ion chromatograms (EIC) of $m/z = [M+H]^+$ of possible linear AIP sequences including a C-terminal cysteine amide residue. Identified *m/z* values are highlighted in zoomed-in mass spectra and match $[M+H]^+$ adducts of AIPs derived from the precursor peptide AgrD of *S. chromogenes agr*-III specificity group.

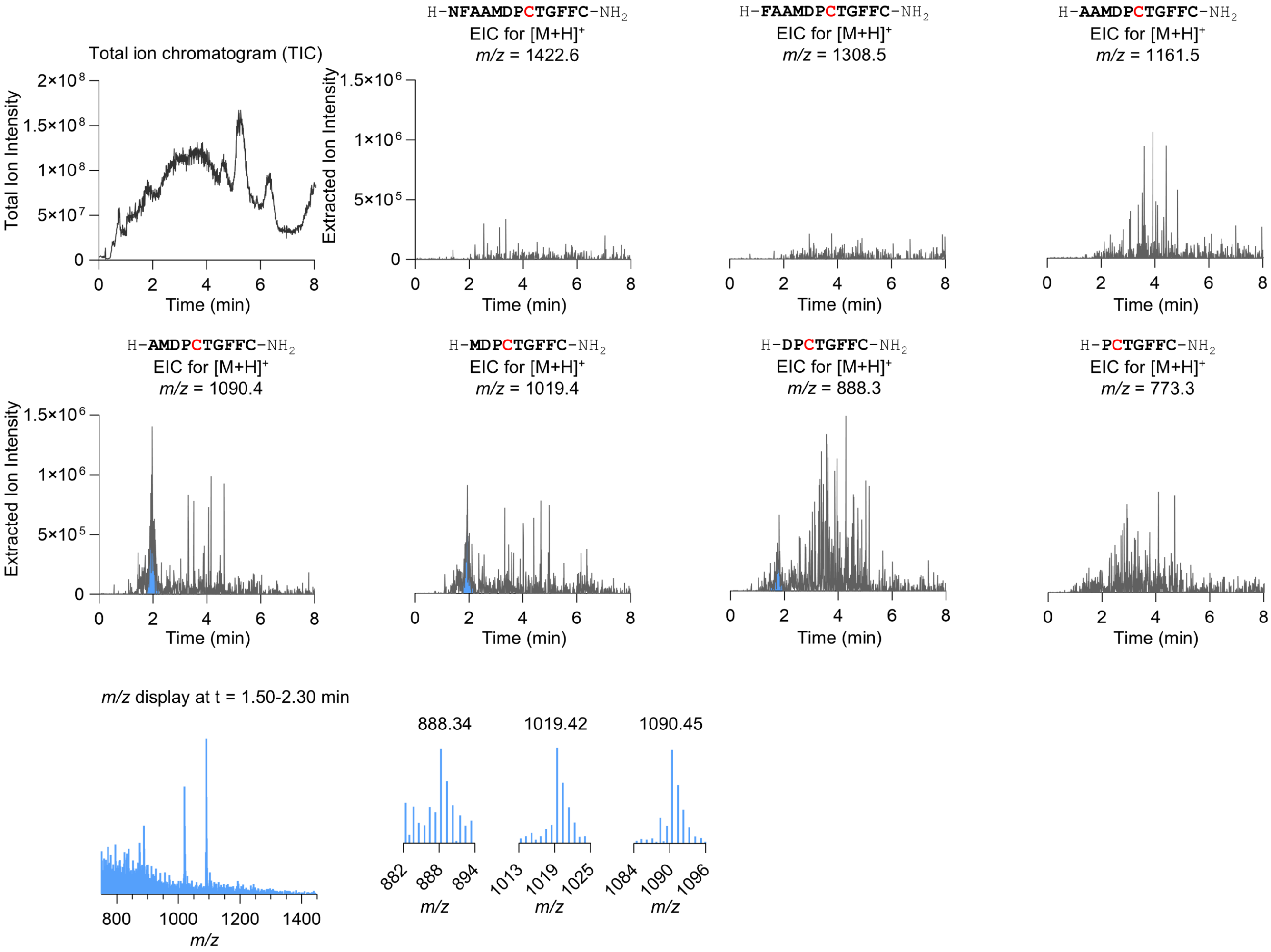


**Figure S17. AIP trapping from *S. chromogenes* isolate SC14.** Extracted ion chromatograms (EIC) of $m/z = [M+H]^+$ of possible linear AIP sequences including a C-terminal cysteine amide residue. Identified *m/z* values are highlighted in zoomed-in mass spectra and match $[M+H]^+$ adducts of AIPs derived from the precursor peptide AgrD of *S. chromogenes agr*-II specificity group.

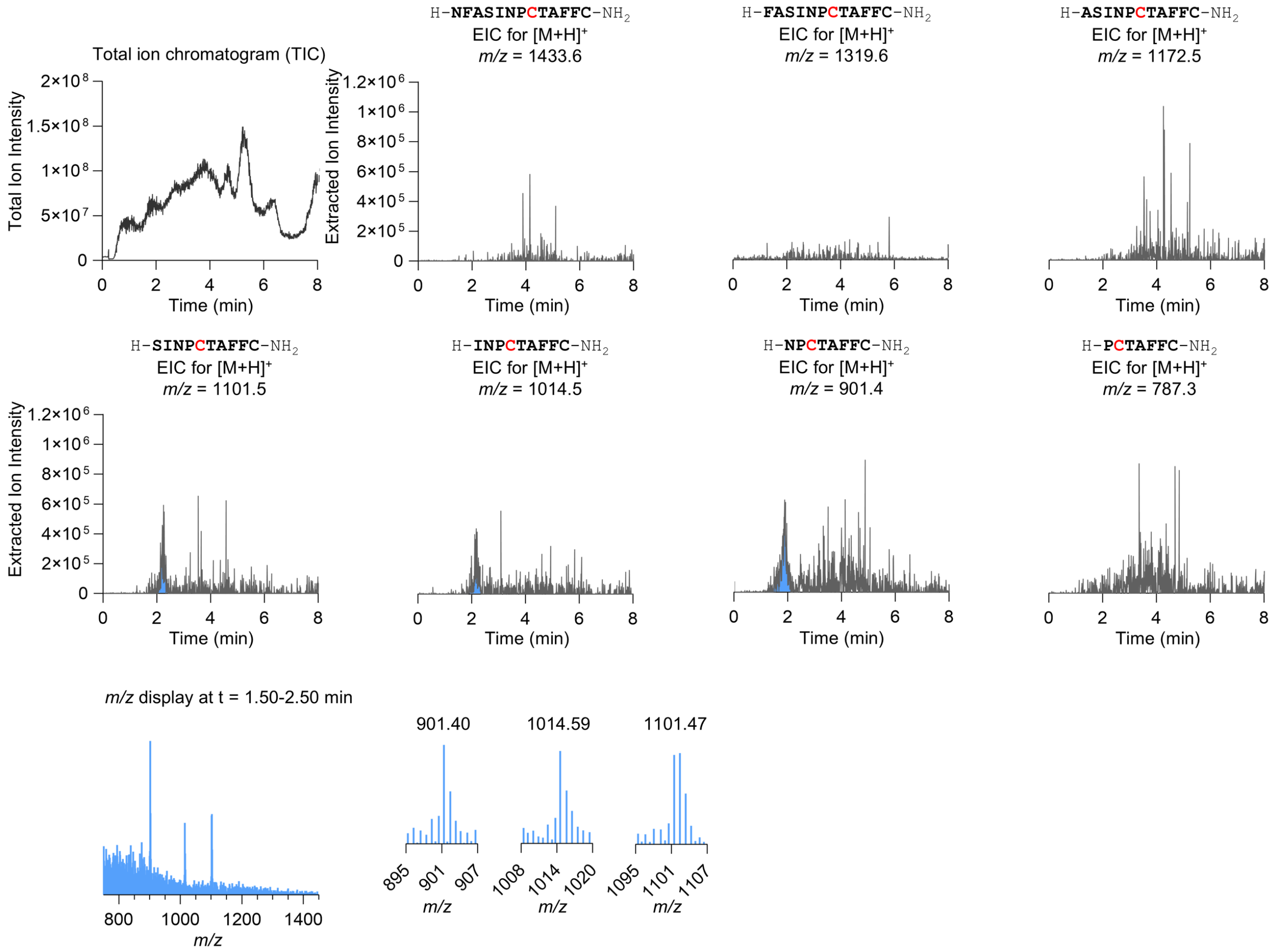



**Figure S18. AIP trapping from *S. chromogenes* isolate SC15.** Extracted ion chromatograms (EIC) of *m/z* = $[M+H]^+$ of possible linear AIP sequences including a C-terminal cysteine amide residue. Identified *m/z* values are highlighted in zoomed-in mass spectra and match $[M+H]^+$ adducts of AIPs derived from the precursor peptide AgrD of *S. chromogenes agr*-III specificity group.

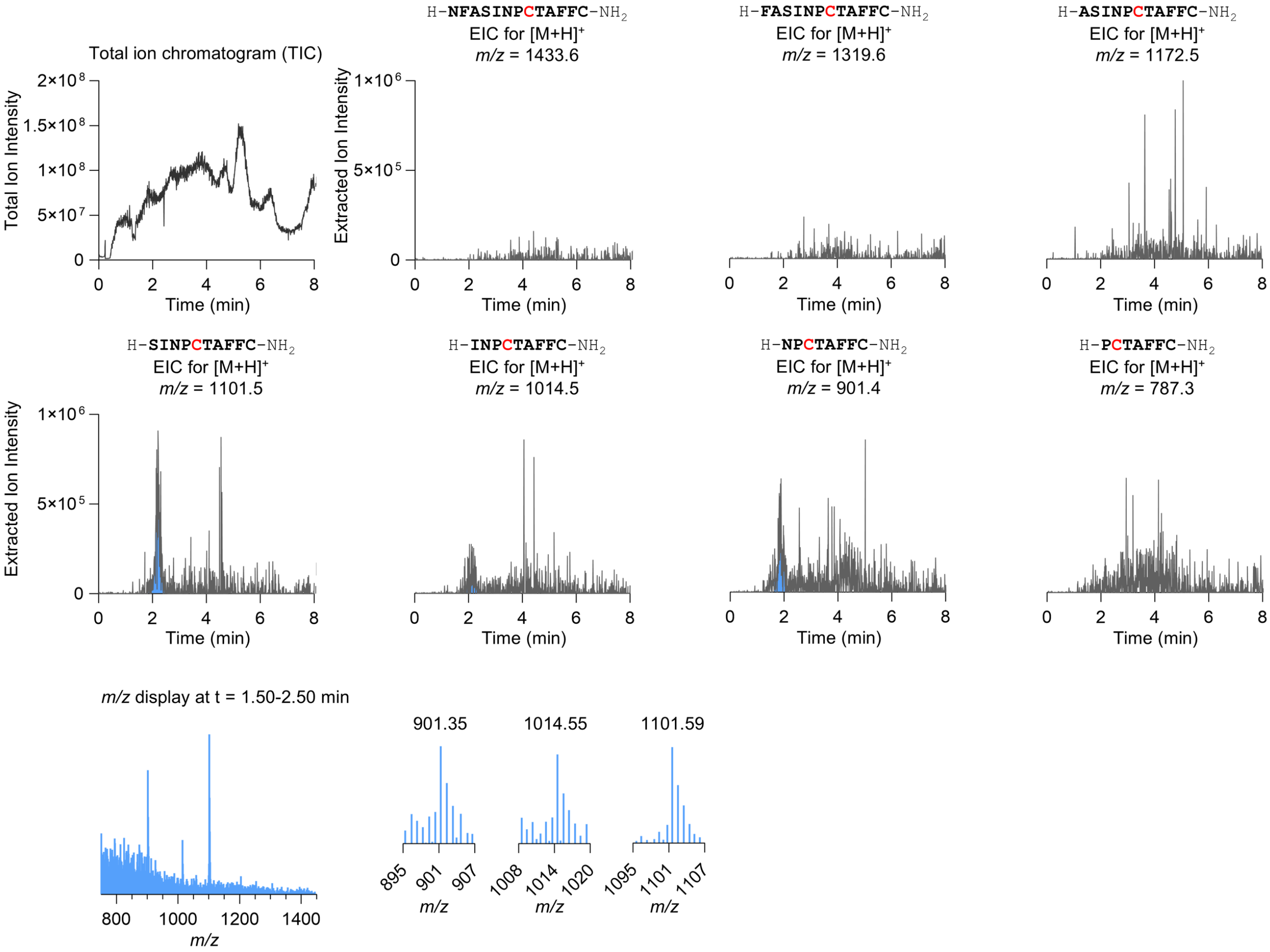



**Figure S19. AIP trapping from *S. chromogenes* isolate SC16.** Extracted ion chromatograms (EIC) of *m/z* = $[M+H]^+$ of possible linear AIP sequences including a C-terminal cysteine amide residue. Identified *m/z* values are highlighted in zoomed-in mass spectra and match $[M+H]^+$ adducts of AIPs derived from the precursor peptide AgrD of *S. chromogenes agr*-III specificity group.

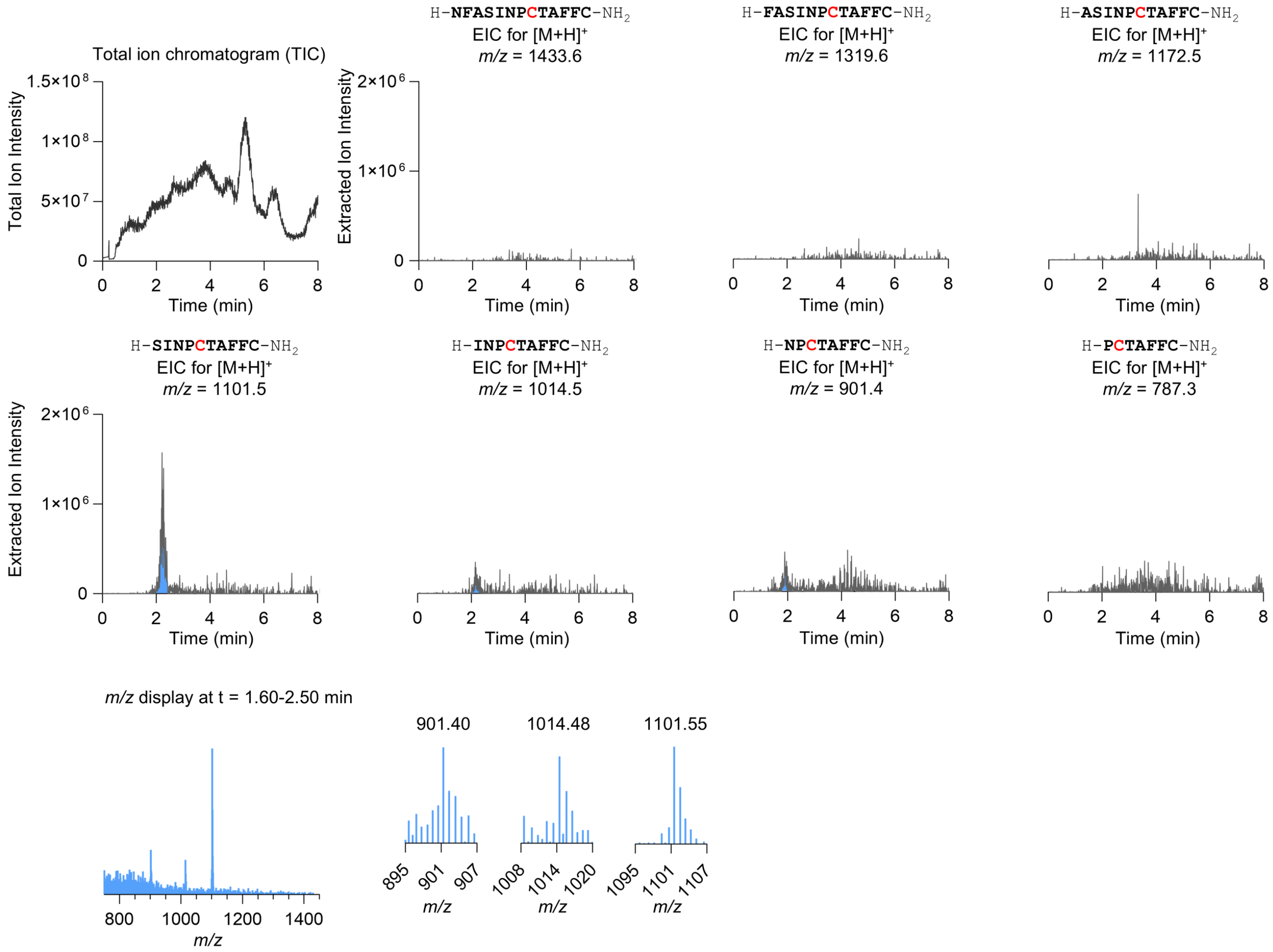



**Figure S20. AIP trapping from *S. chromogenes* isolate SC17.** Extracted ion chromatograms (EIC) of *m/z* = $[M+H]^+$ of possible linear AIP sequences including a C-terminal cysteine amide residue. Identified *m/z* values are highlighted in zoomed-in mass spectra and match $[M+H]^+$ adducts of AIPs derived from the precursor peptide AgrD of *S. chromogenes agr*-III specificity group.

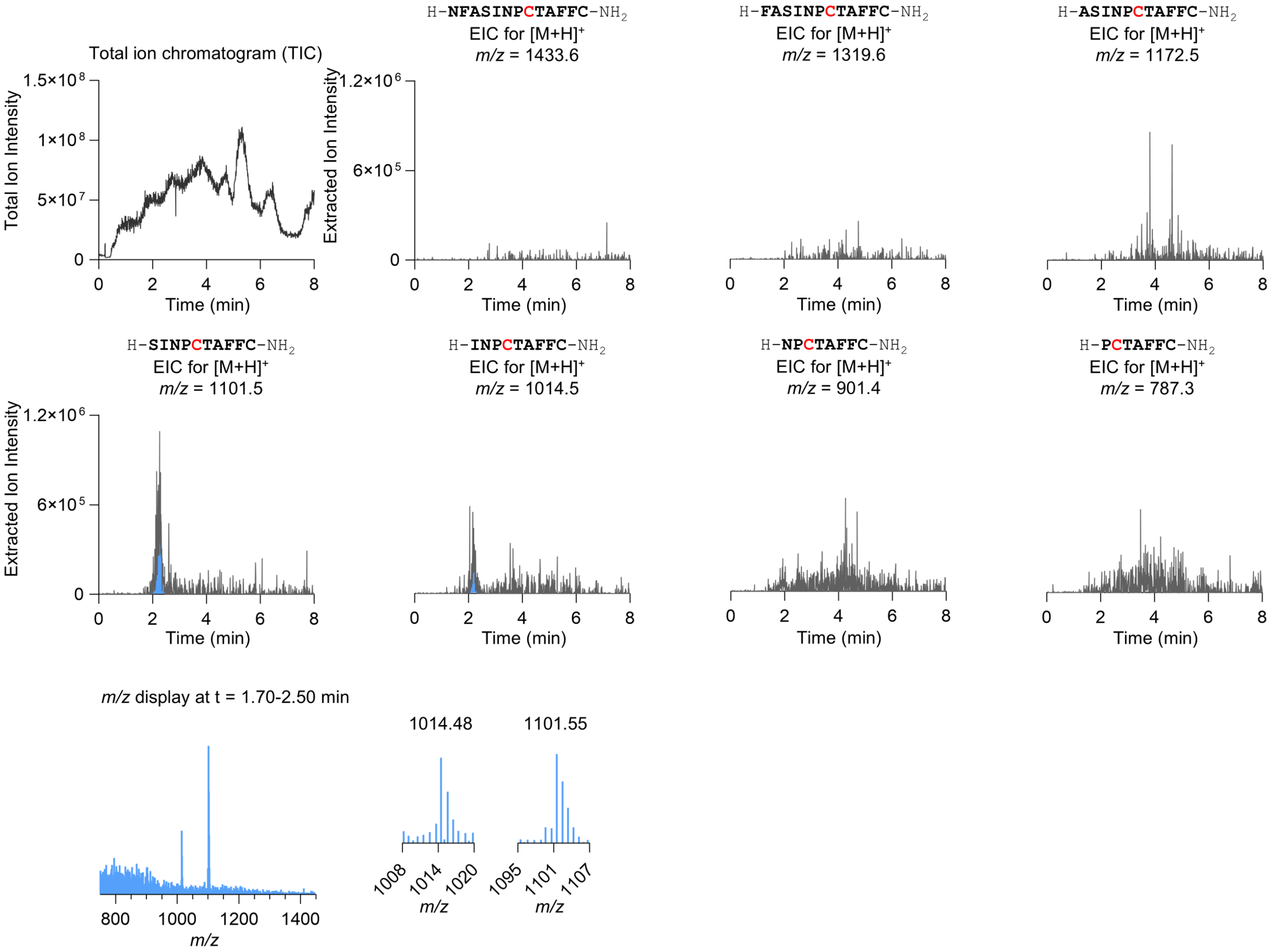


**Figure S21. AIP trapping from *S. chromogenes* isolate SC18.** Extracted ion chromatograms (EIC) of *m/z* = $[M+H]^+$ of possible linear AIP sequences including a C-terminal cysteine amide residue. Identified *m/z* values are highlighted in zoomed-in mass spectra and match $[M+H]^+$ adducts of AIPs derived from the precursor peptide AgrD of *S. chromogenes agr*-III specificity group.

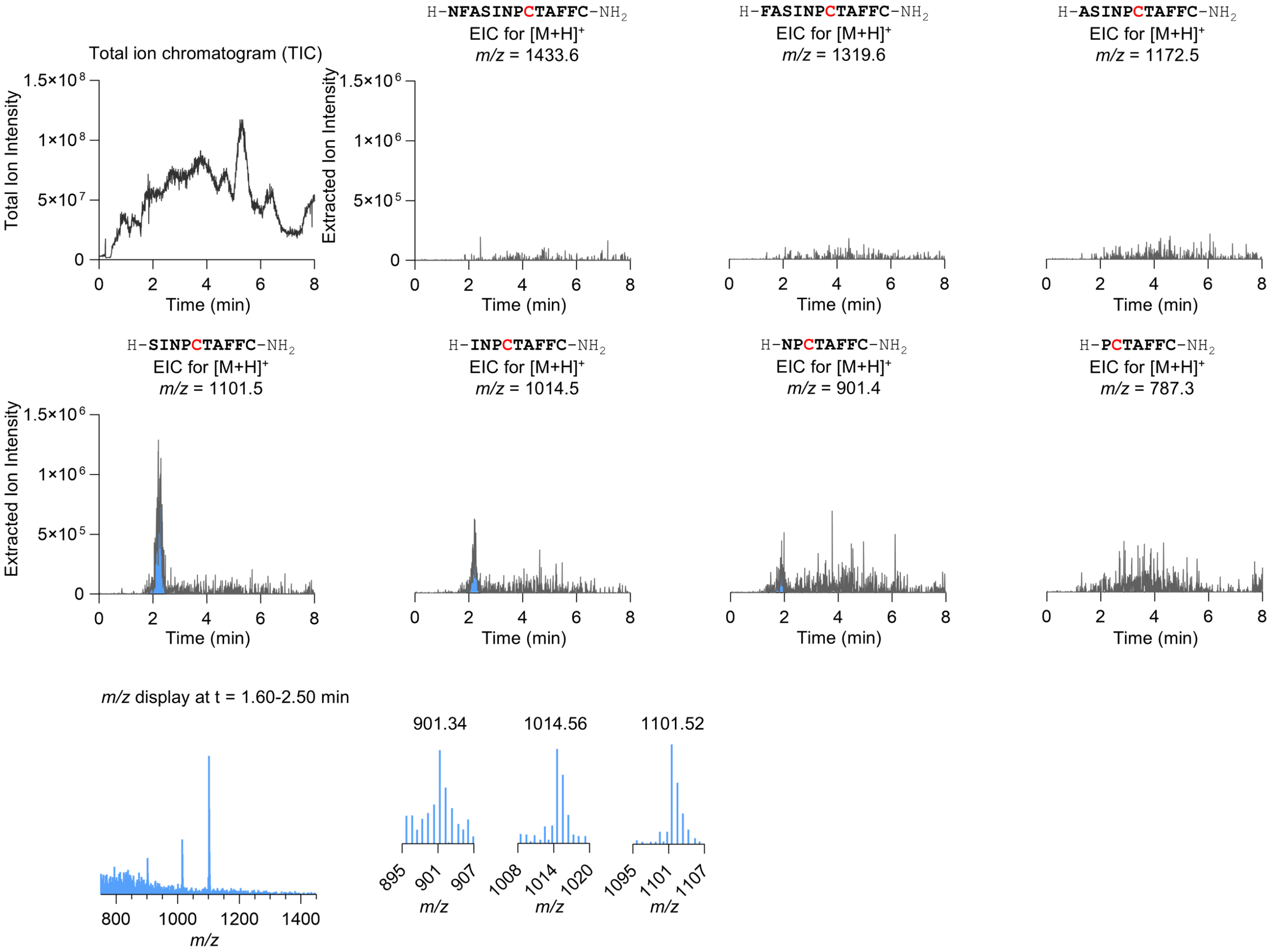


**Figure S22. AIP trapping from *S. chromogenes* isolate SC19.** Extracted ion chromatograms (EIC) of *m/z* = $[M+H]^+$ of possible linear AIP sequences including a C-terminal cysteine amide residue. Identified *m/z* values are highlighted in zoomed-in mass spectra and match $[M+H]^+$ adducts of AIPs derived from the precursor peptide AgrD of *S. chromogenes agr*-III specificity group.

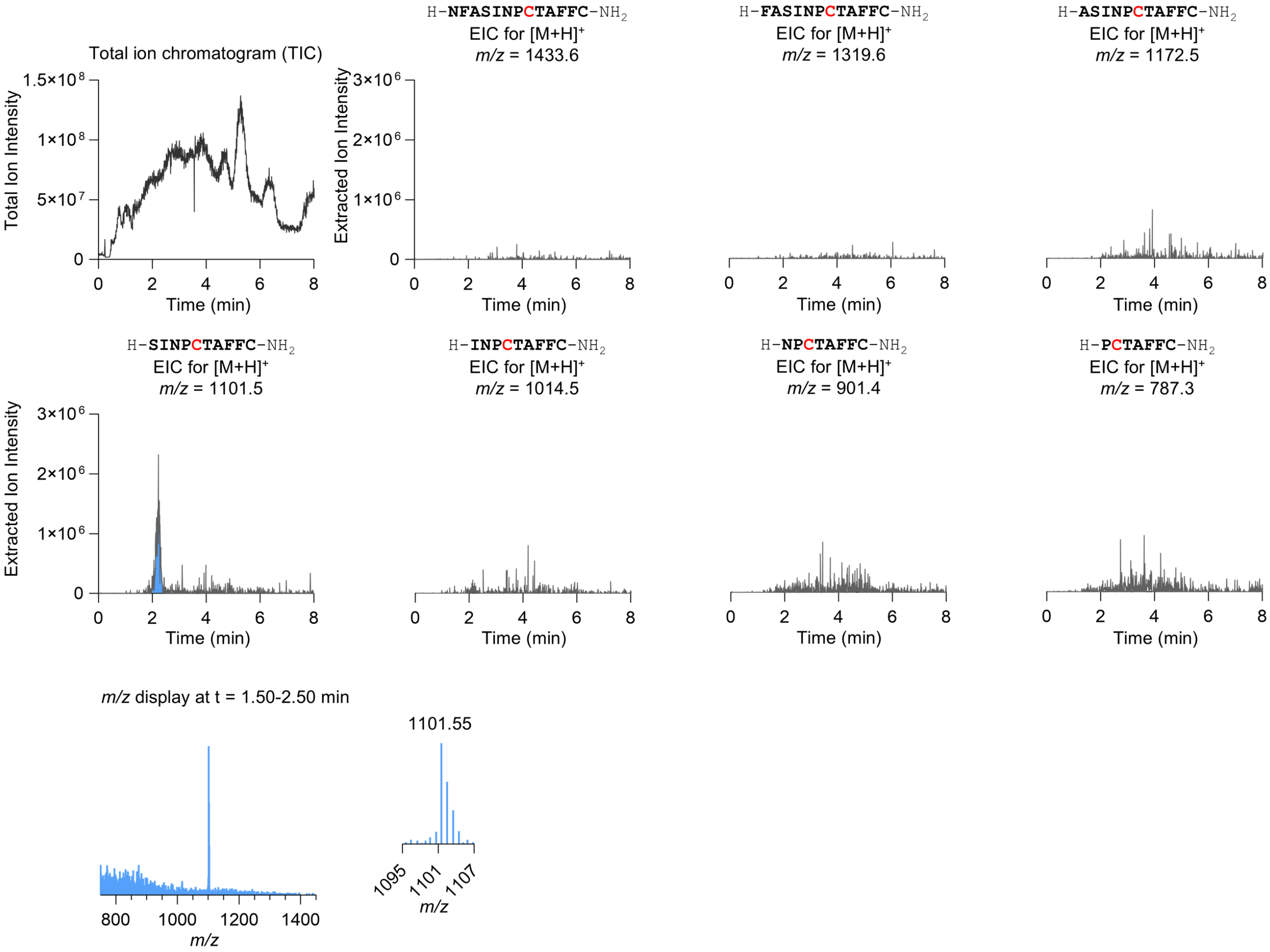


**Figure S23. AIP trapping from *S. chromogenes* isolate SC20.** Extracted ion chromatograms (EIC) of $m/z = [M+H]^+$ of possible linear AIP sequences including a C-terminal cysteine amide residue. Identified *m/z* values are highlighted in zoomed-in mass spectra and match $[M+H]^+$ adducts of AIPs derived from the precursor peptide AgrD of *S. chromogenes agr*-III specificity group.

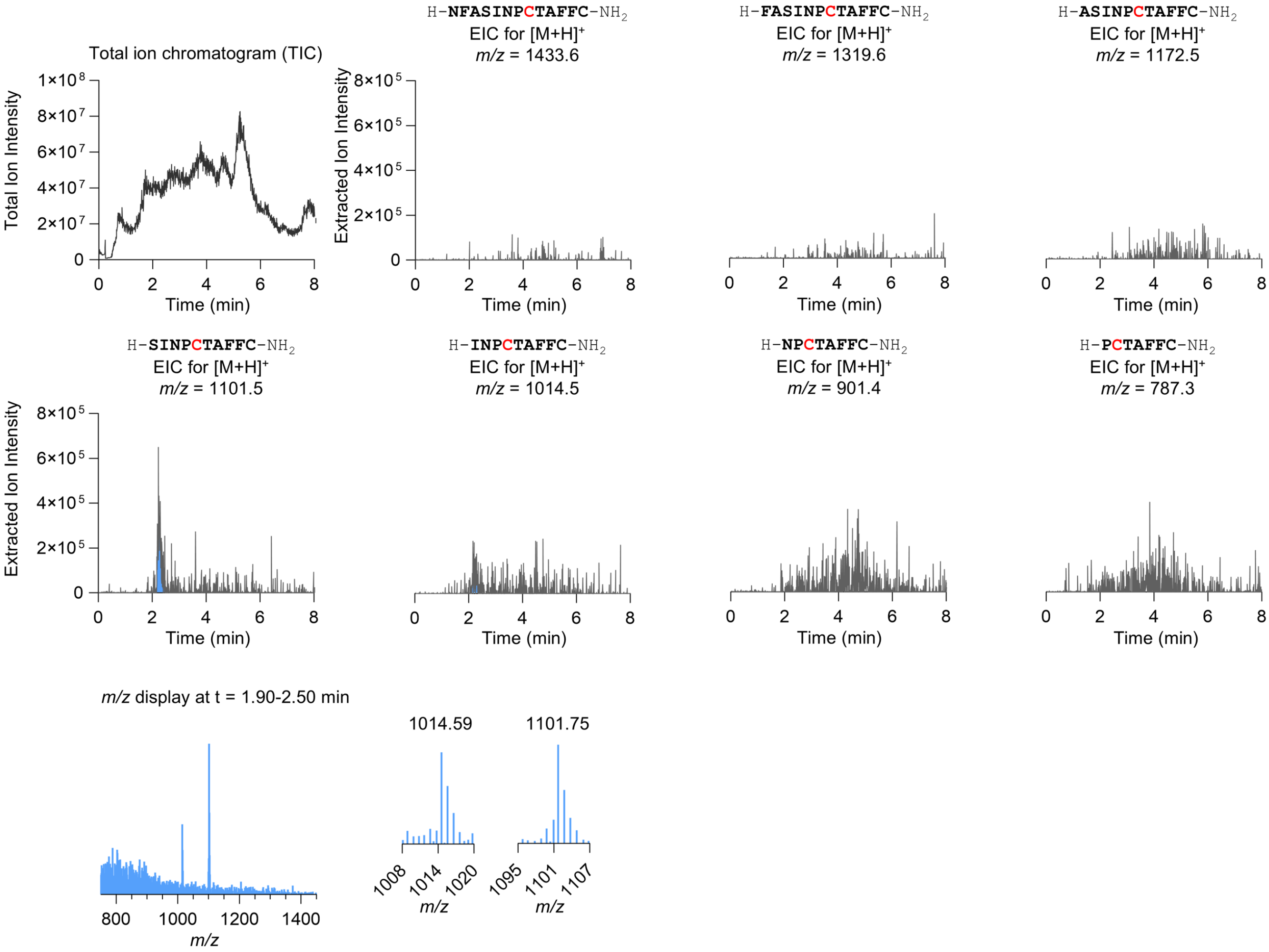



**Figure S24. AIP trapping from *S. chromogenes* isolate SC21.** Extracted ion chromatograms (EIC) of *m/z* = $[M+H]^+$ of possible linear AIP sequences including a C-terminal cysteine amide residue. Identified *m/z* values are highlighted in zoomed-in mass spectra and match $[M+H]^+$ adducts of AIPs derived from the precursor peptide AgrD of *S. chromogenes agr*-III specificity group.

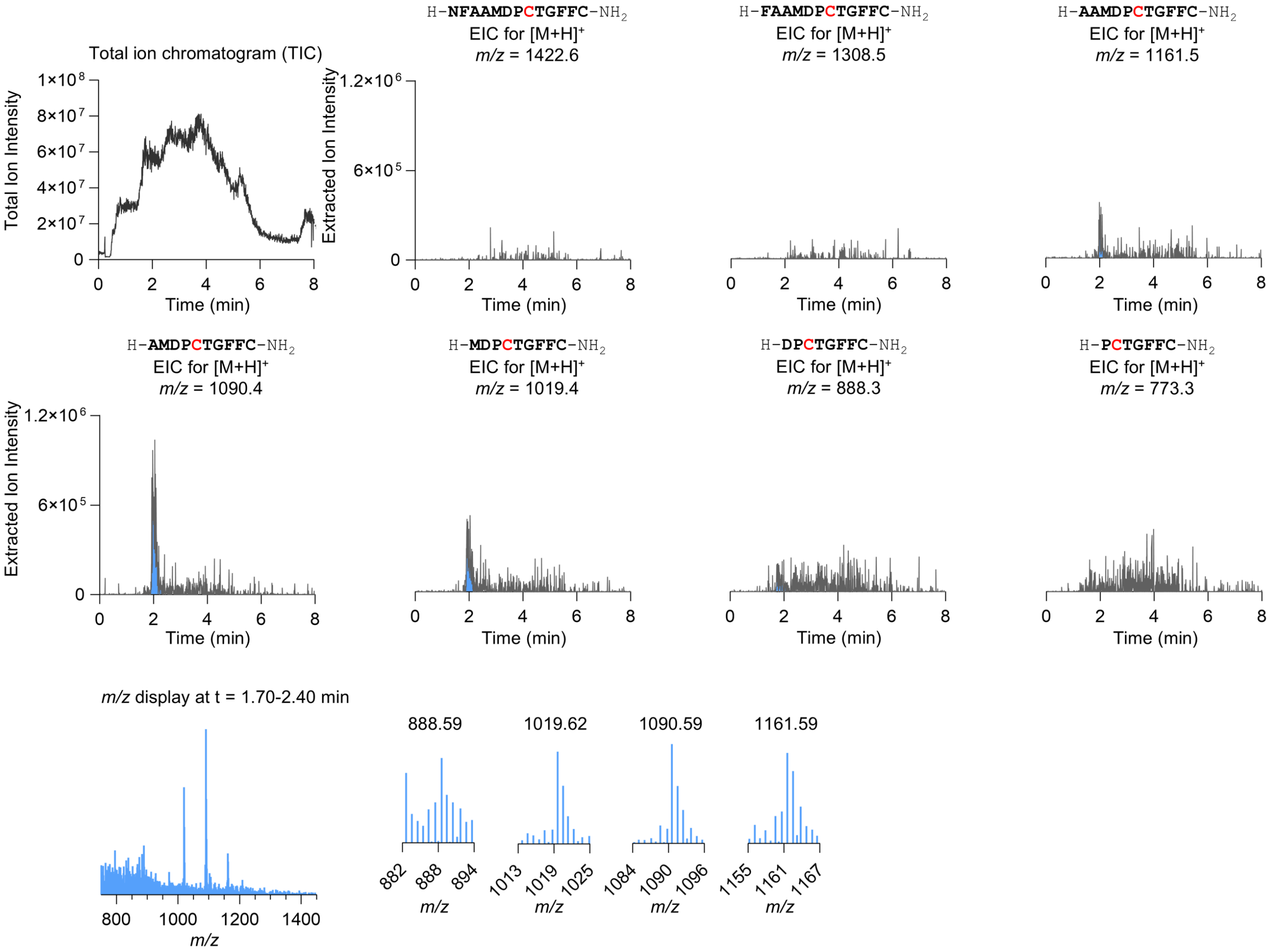



**Figure S25. AIP trapping from *S. chromogenes* isolate SC22.** Extracted ion chromatograms (EIC) of $m/z = [M+H]^+$ of possible linear AIP sequences including a C-terminal cysteine amide residue. Identified *m/z* values are highlighted in zoomed-in mass spectra and match $[M+H]^+$ adducts of AIPs derived from the precursor peptide AgrD of *S. chromogenes agr*-II specificity group.

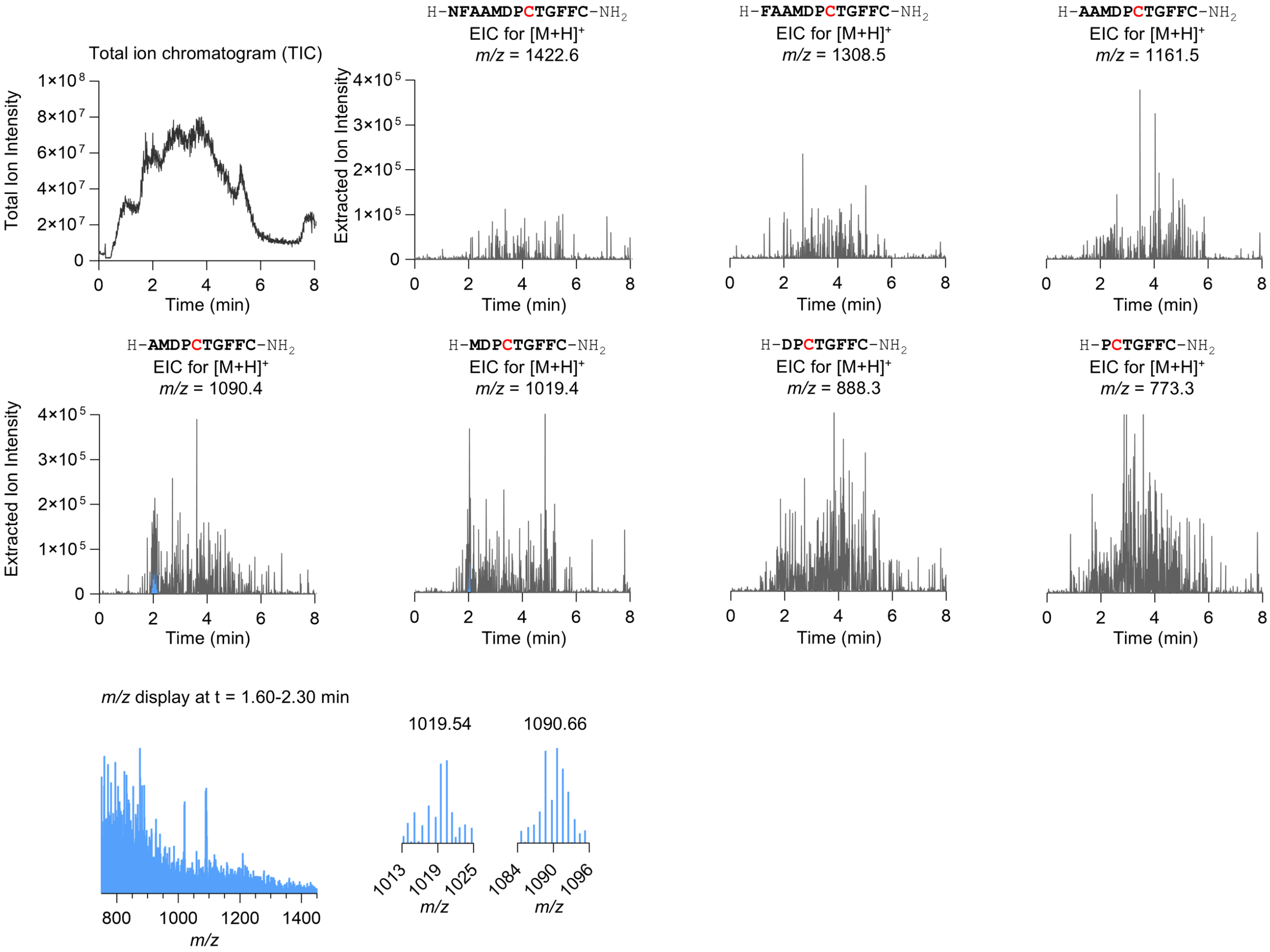


**Figure S26. AIP trapping from *S. chromogenes* isolate SC23.** Extracted ion chromatograms (EIC) of *m/z* = $[M+H]^+$ of possible linear AIP sequences including a C-terminal cysteine amide residue. Identified *m/z* values are highlighted in zoomed-in mass spectra and match $[M+H]^+$ adducts of AIPs derived from the precursor peptide AgrD of *S. chromogenes agr*-II specificity group.

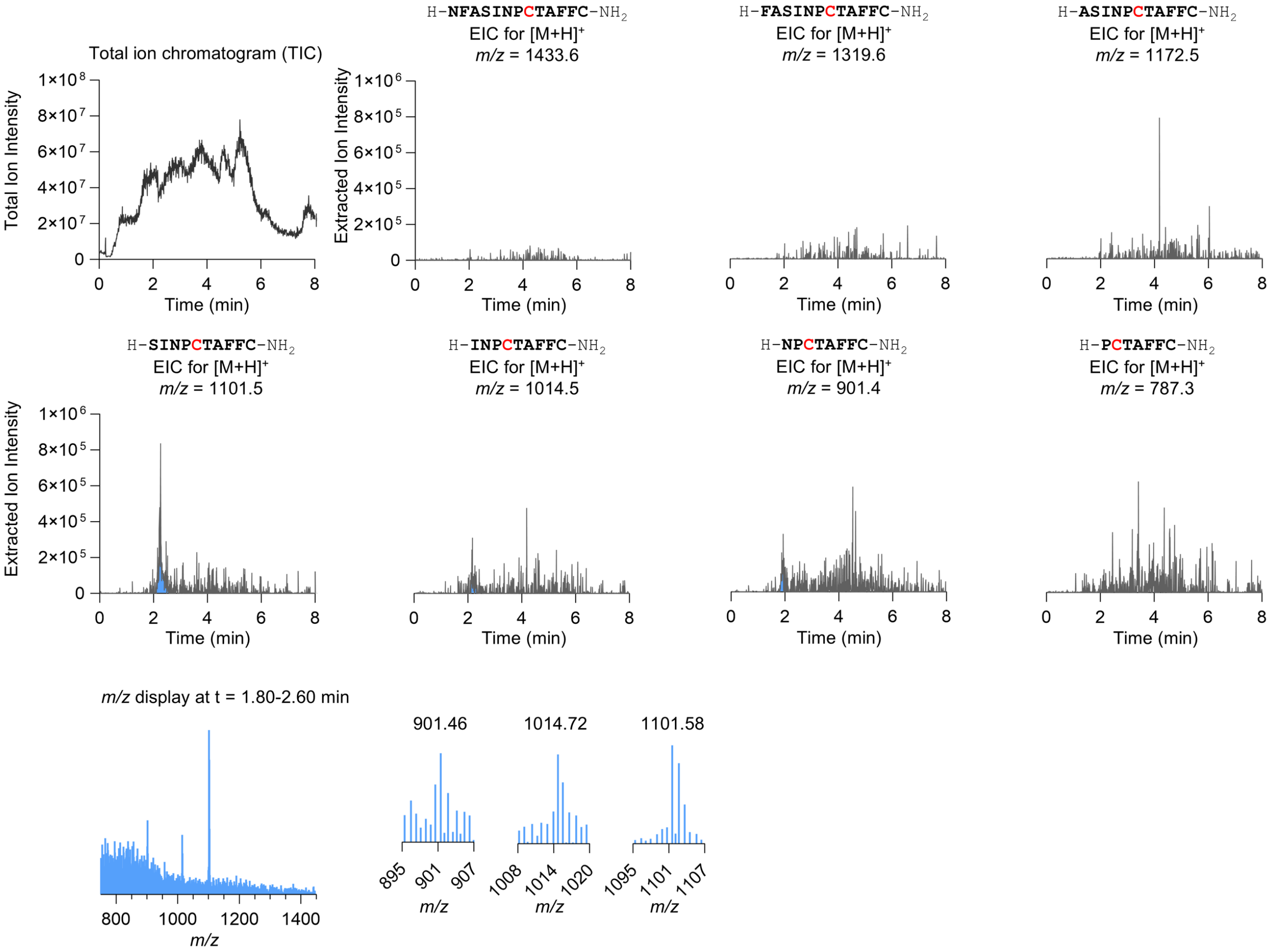



**Figure S27. AIP trapping from *S. chromogenes* isolate SC24.** Extracted ion chromatograms (EIC) of *m/z* = $[M+H]^+$ of possible linear AIP sequences including a C-terminal cysteine amide residue. Identified *m/z* values are highlighted in zoomed-in mass spectra and match $[M+H]^+$ adducts of AIPs derived from the precursor peptide AgrD of *S. chromogenes agr*-III specificity group.

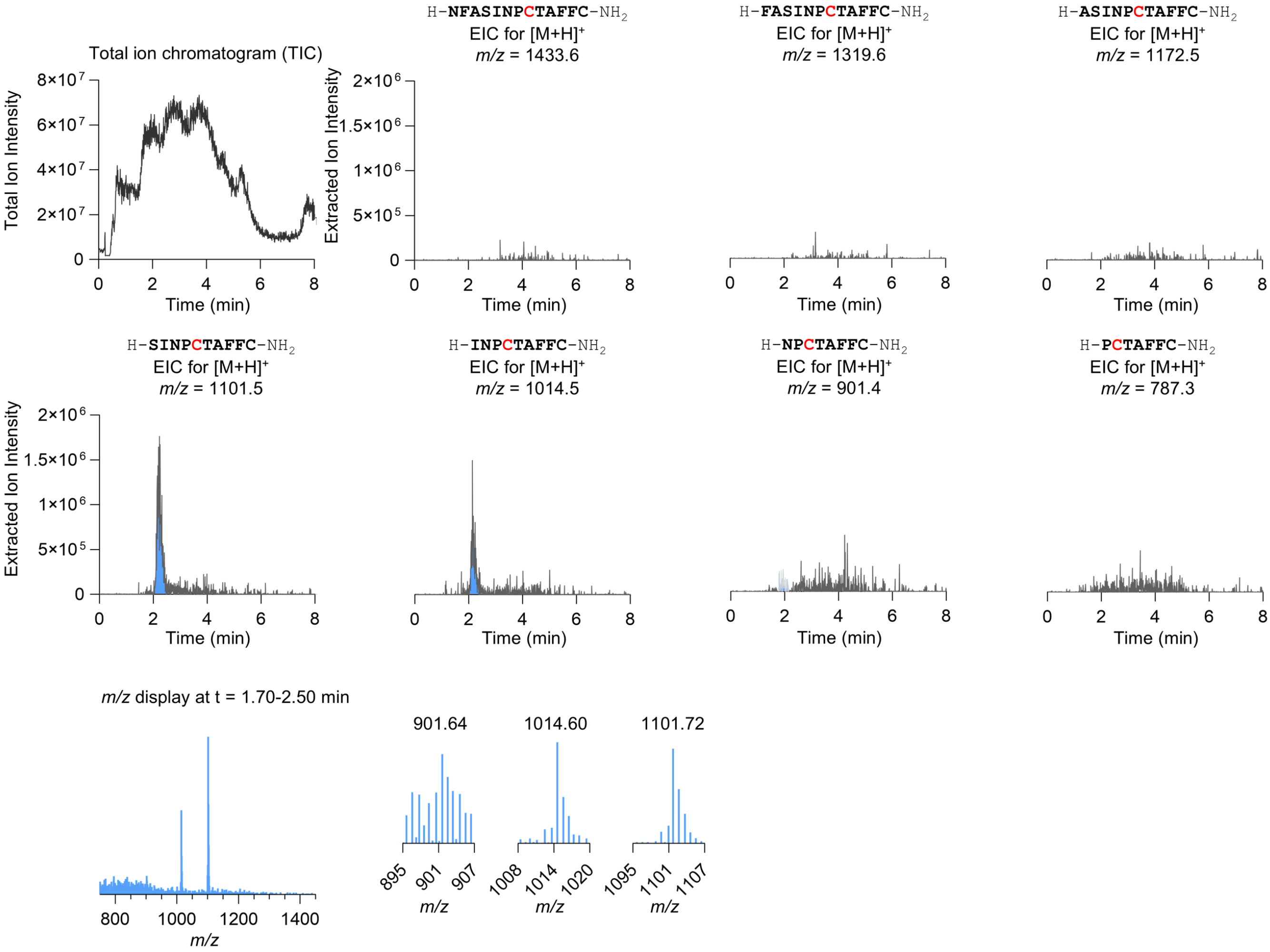



**Figure S28. AIP trapping from *S. chromogenes* isolate SC25.** Extracted ion chromatograms (EIC) of *m/z* = $[M+H]^+$ of possible linear AIP sequences including a C-terminal cysteine amide residue. Identified *m/z* values are highlighted in zoomed-in mass spectra and match $[M+H]^+$ adducts of AIPs derived from the precursor peptide AgrD of *S. chromogenes agr*-III specificity group.

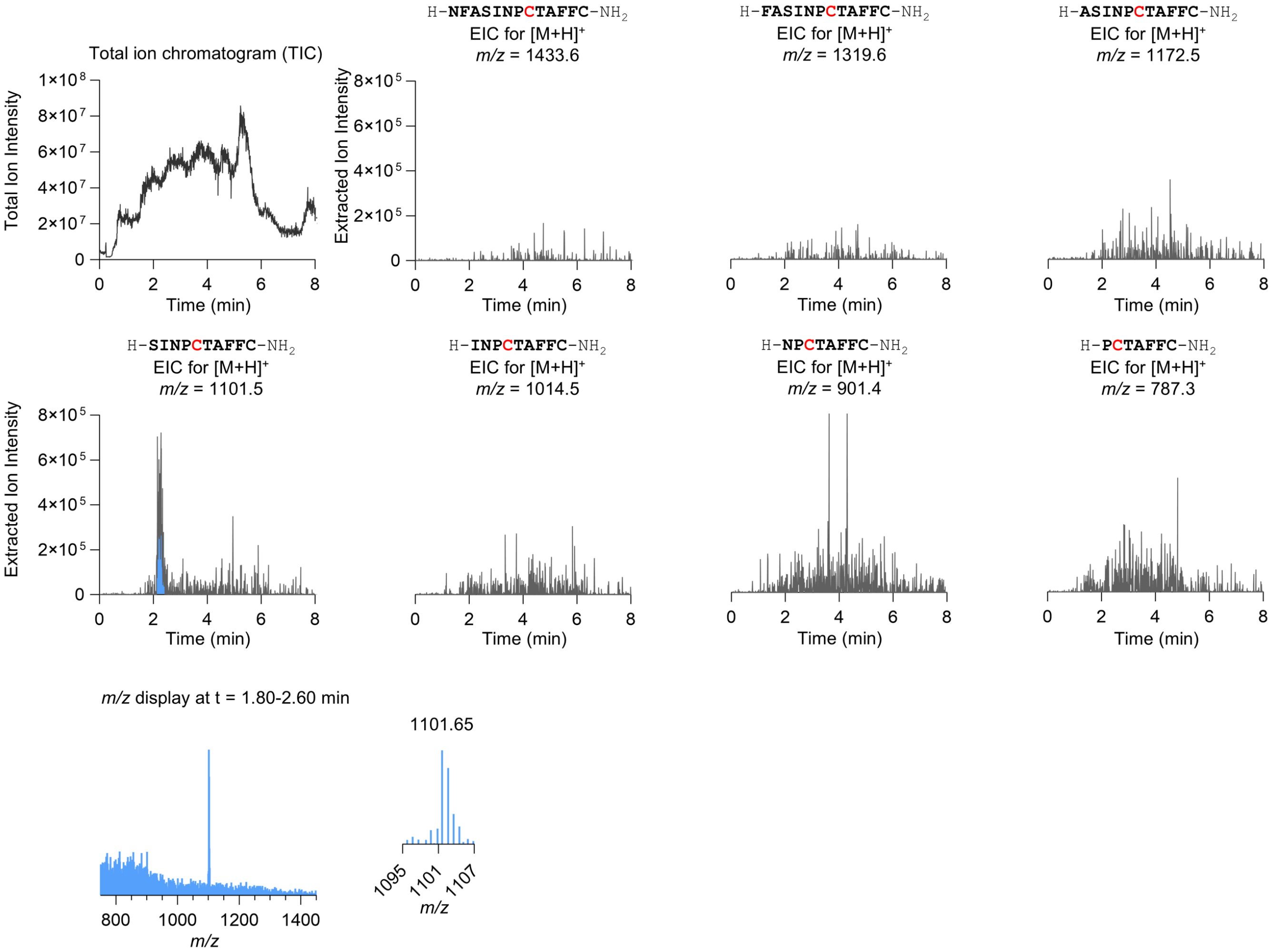


**Figure S29. AIP trapping from *S. chromogenes* isolate SC26.** Extracted ion chromatograms (EIC) of *m/z* = $[M+H]^+$ of possible linear AIP sequences including a C-terminal cysteine amide residue. Identified *m/z* values are highlighted in zoomed-in mass spectra and match $[M+H]^+$ adducts of AIPs derived from the precursor peptide AgrD of *S. chromogenes agr*-III specificity group.

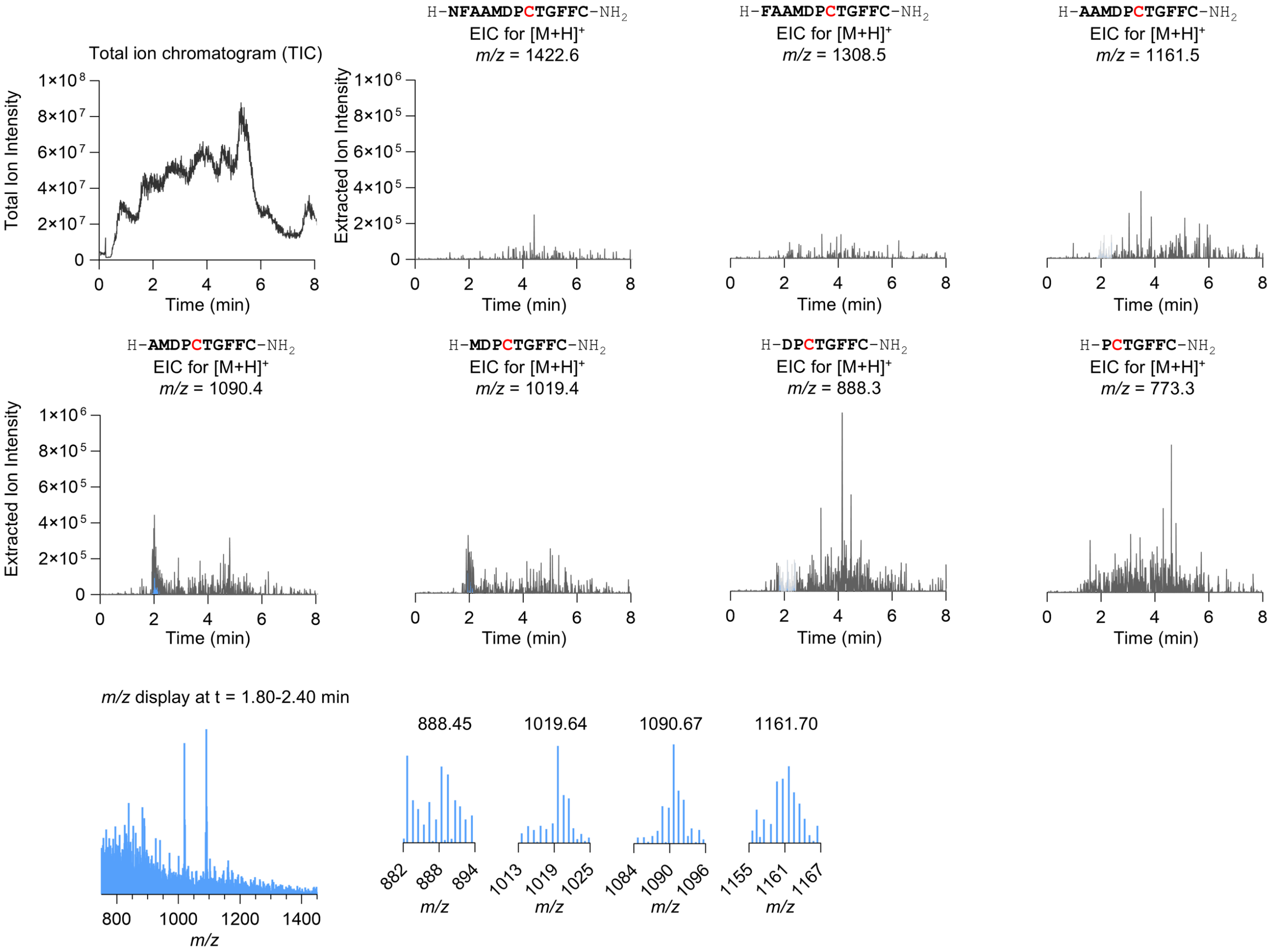



**Figure S30. AIP trapping from *S. chromogenes* isolate SC27.** Extracted ion chromatograms (EIC) of $m/z = [M+H]^+$ of possible linear AIP sequences including a C-terminal cysteine amide residue. Identified *m/z* values are highlighted in zoomed-in mass spectra and match $[M+H]^+$ adducts of AIPs derived from the precursor peptide AgrD of *S. chromogenes agr*-II specificity group.

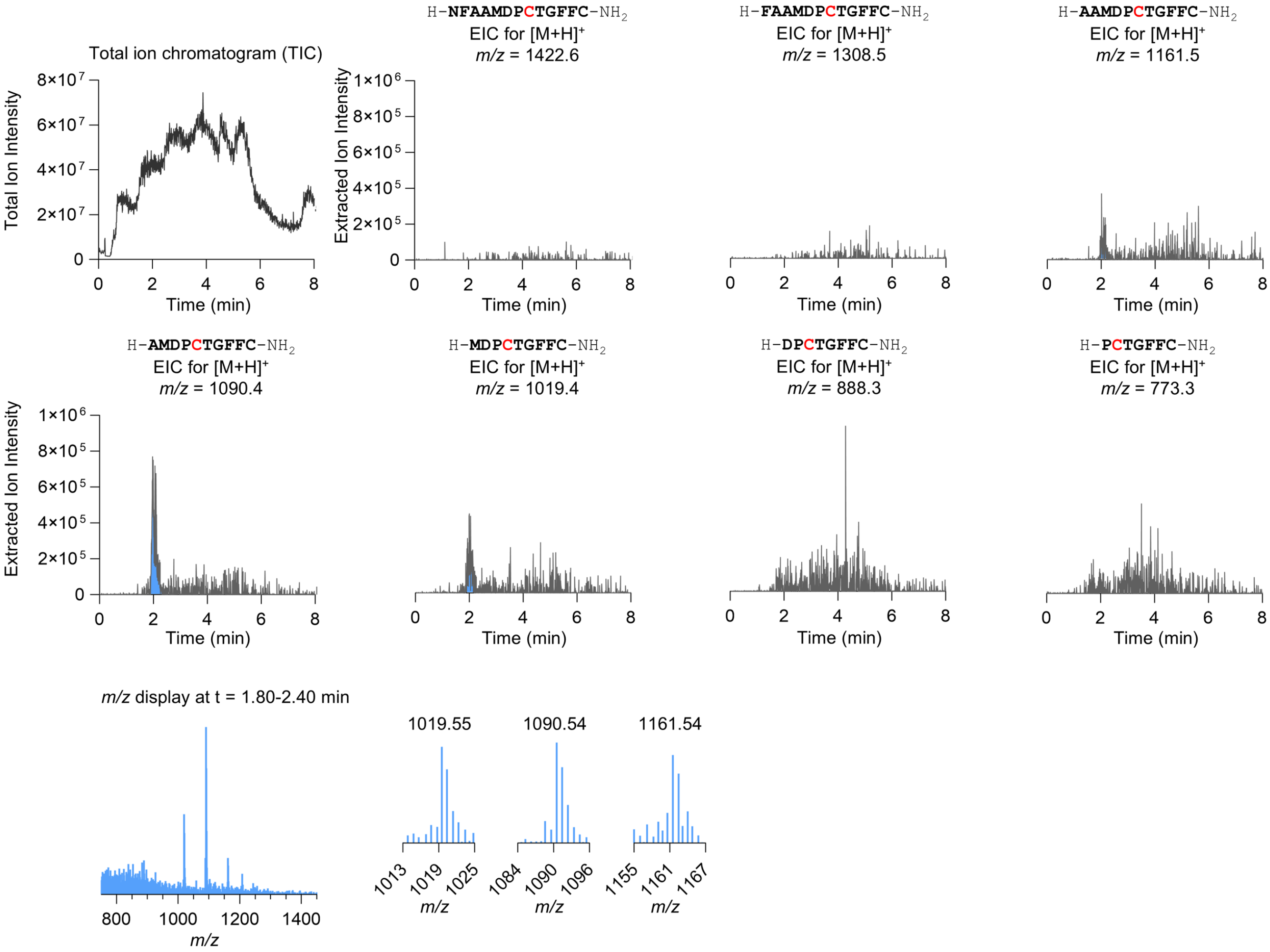



**Figure S31. AIP trapping from *S. chromogenes* isolate SC28.** Extracted ion chromatograms (EIC) of *m/z* = $[M+H]^+$ of possible linear AIP sequences including a C-terminal cysteine amide residue. Identified *m/z* values are highlighted in zoomed-in mass spectra and match $[M+H]^+$ adducts of AIPs derived from the precursor peptide AgrD of *S. chromogenes agr*-II specificity group.

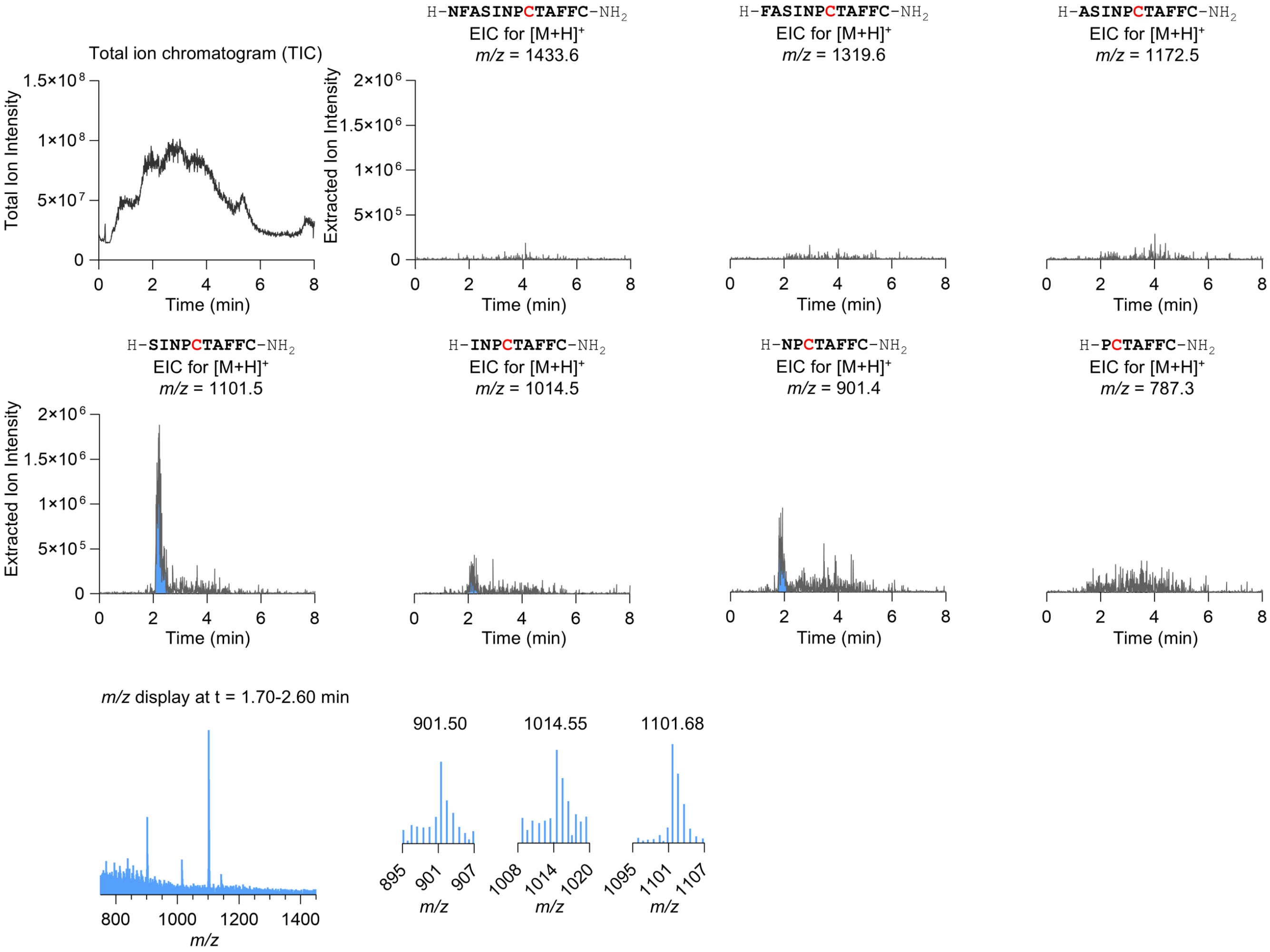


**Figure S32. AIP trapping from *S. chromogenes* isolate SC29.** Extracted ion chromatograms (EIC) of *m/z* = $[M+H]^+$ of possible linear AIP sequences including a C-terminal cysteine amide residue. Identified *m/z* values are highlighted in zoomed-in mass spectra and match $[M+H]^+$ adducts of AIPs derived from the precursor peptide AgrD of *S. chromogenes agr*-III specificity group.

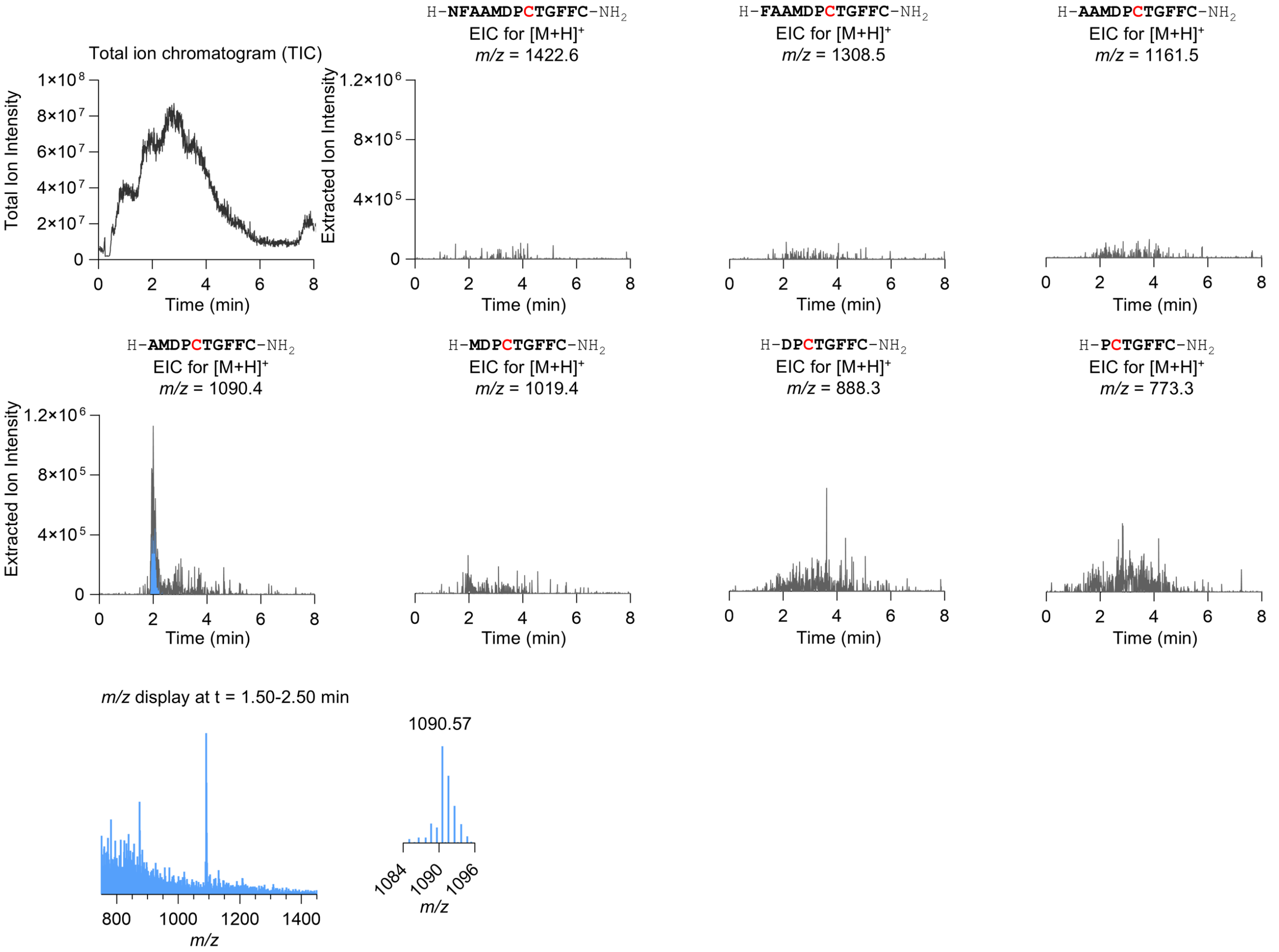


**Figure S33. AIP trapping from *S. chromogenes* isolate SC30.** Extracted ion chromatograms (EIC) of *m/z* = $[M+H]^+$ of possible linear AIP sequences including a C-terminal cysteine amide residue. Identified *m/z* values are highlighted in zoomed-in mass spectra and match $[M+H]^+$ adducts of AIPs derived from the precursor peptide AgrD of *S. chromogenes agr*-II specificity group.

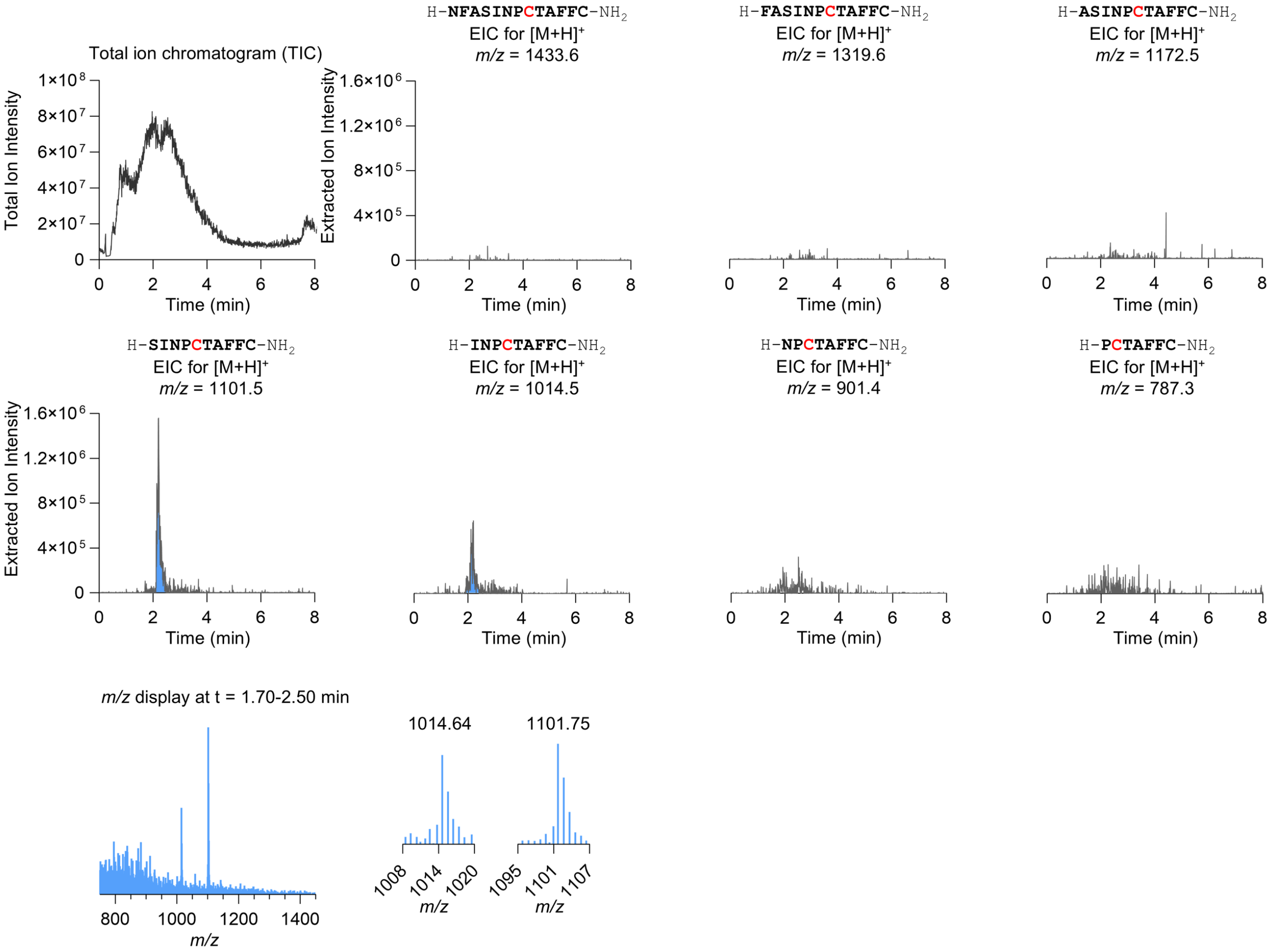



**Figure S34. AIP trapping from *S. chromogenes* isolate SC31.** Extracted ion chromatograms (EIC) of *m/z* = $[M+H]^+$ of possible linear AIP sequences including a C-terminal cysteine amide residue. Identified *m/z* values are highlighted in zoomed-in mass spectra and match $[M+H]^+$ adducts of AIPs derived from the precursor peptide AgrD of *S. chromogenes agr*-III specificity group.

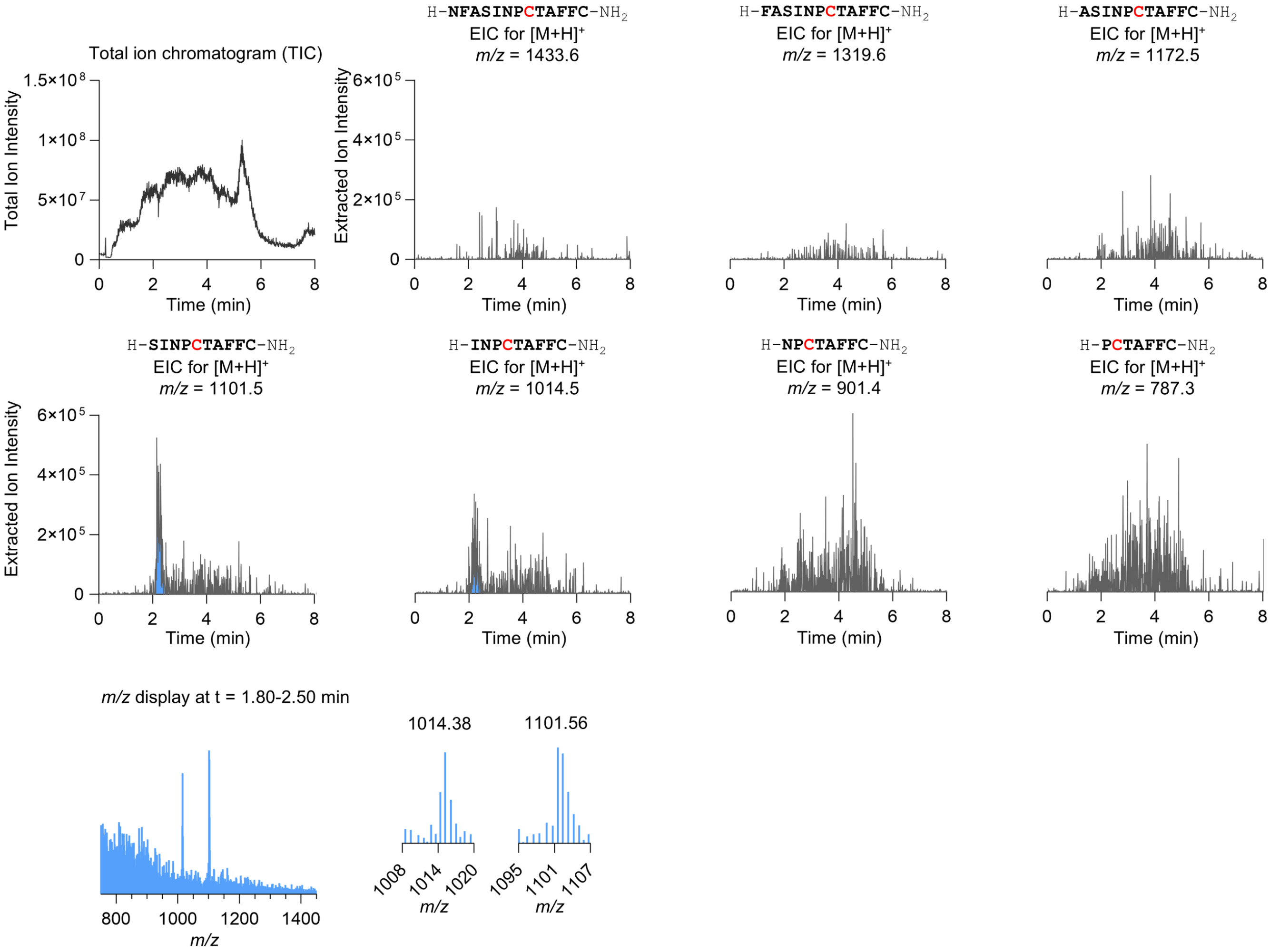


**Figure S35. AIP trapping from *S. chromogenes* isolate SC32.** Extracted ion chromatograms (EIC) of *m/z* = $[M+H]^+$ of possible linear AIP sequences including a C-terminal cysteine amide residue. Identified *m/z* values are highlighted in zoomed-in mass spectra and match $[M+H]^+$ adducts of AIPs derived from the precursor peptide AgrD of *S. chromogenes agr*-III specificity group.

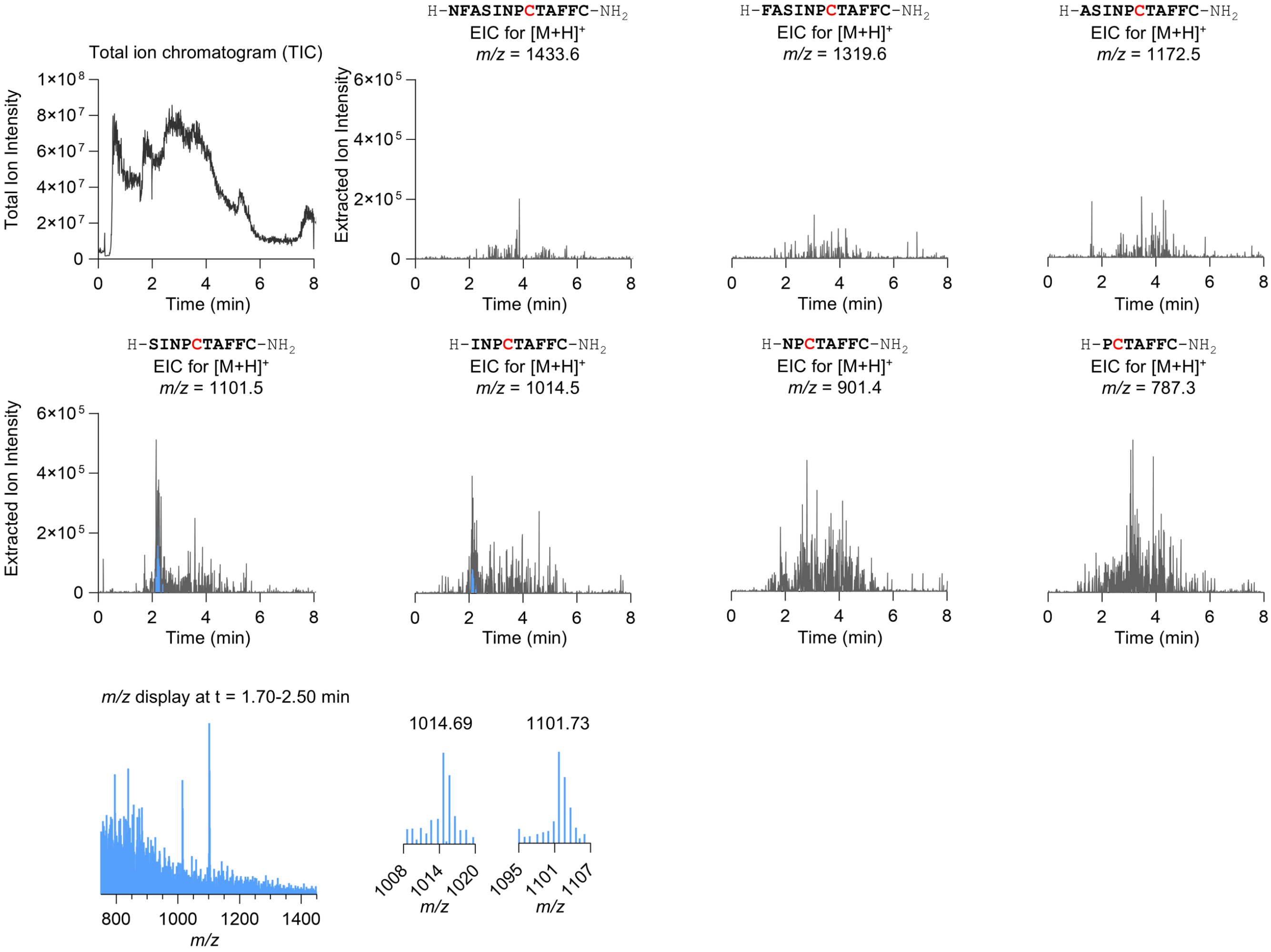


**Figure S36. AIP trapping from *S. chromogenes* isolate SC33.** Extracted ion chromatograms (EIC) of *m/z* = $[M+H]^+$ of possible linear AIP sequences including a C-terminal cysteine amide residue. Identified *m/z* values are highlighted in zoomed-in mass spectra and match $[M+H]^+$ adducts of AIPs derived from the precursor peptide AgrD of *S. chromogenes agr*-III specificity group.

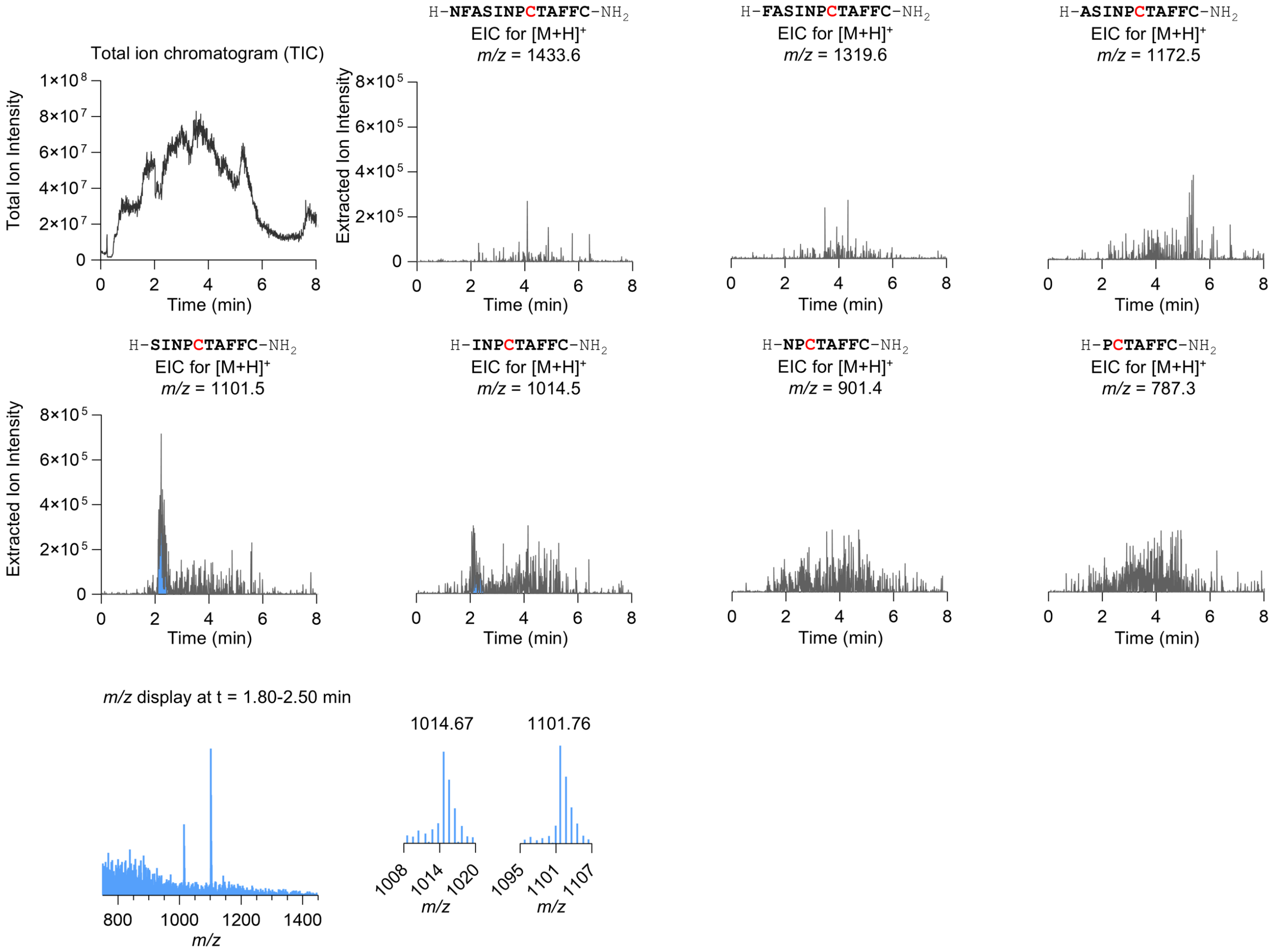



**Figure S37. AIP trapping from *S. chromogenes* isolate SC34.** Extracted ion chromatograms (EIC) of *m/z* = $[M+H]^+$ of possible linear AIP sequences including a C-terminal cysteine amide residue. Identified *m/z* values are highlighted in zoomed-in mass spectra and match $[M+H]^+$ adducts of AIPs derived from the precursor peptide AgrD of *S. chromogenes agr*-III specificity group.

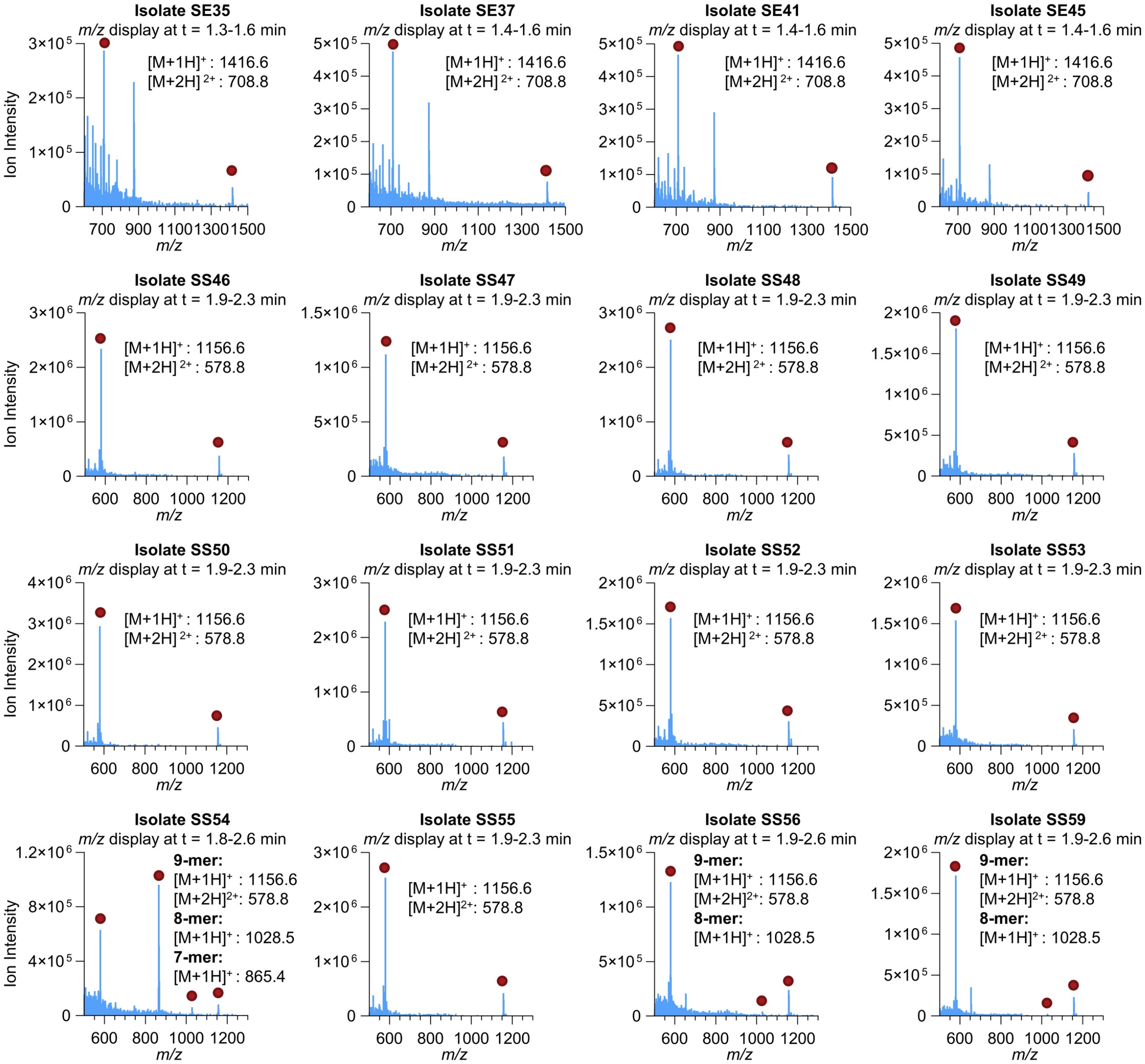


**Figure S38. AIP trapping from *S. epidermidis* (SE) and *S. simulans* (SS) isolates.** Mass spectra displaying the identified *m/z* values of $[M+H]^+$ and $[M+2H]^{2+}$ adducts corresponding to linear AIP sequences derived from AIPs of SE *agr*-III and SS *agr*-I, including a C-terminal cysteine amide residue derived from the trapping resin.

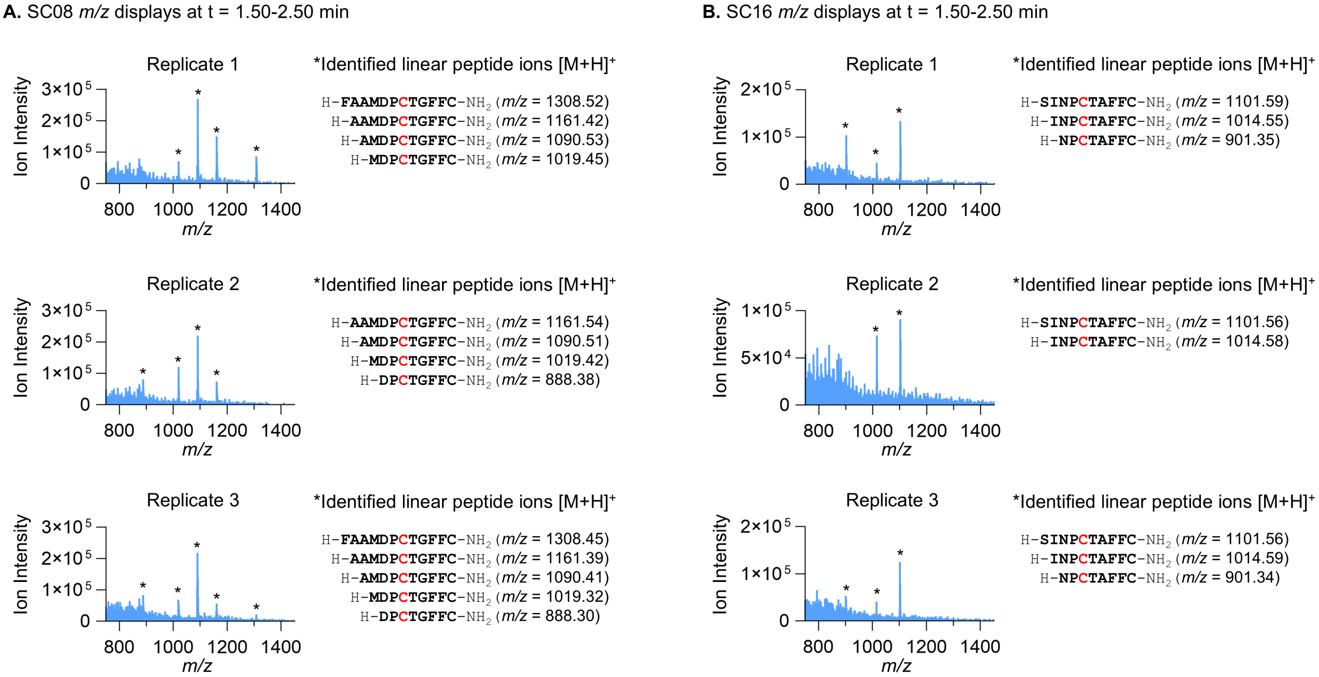


**Figure S39. AIP trapping replicates from selected *S. chromogenes* isolates.** Mass spectra displaying the identified *m/z* values of $[M+H]^+$ adducts corresponding to linear AIP sequences from isolates (**A**) SC08 and (**B**) SC16, including a C-terminal cysteine amide residue derived from the trapping resin.

### Control trappings of synthetic AIPs

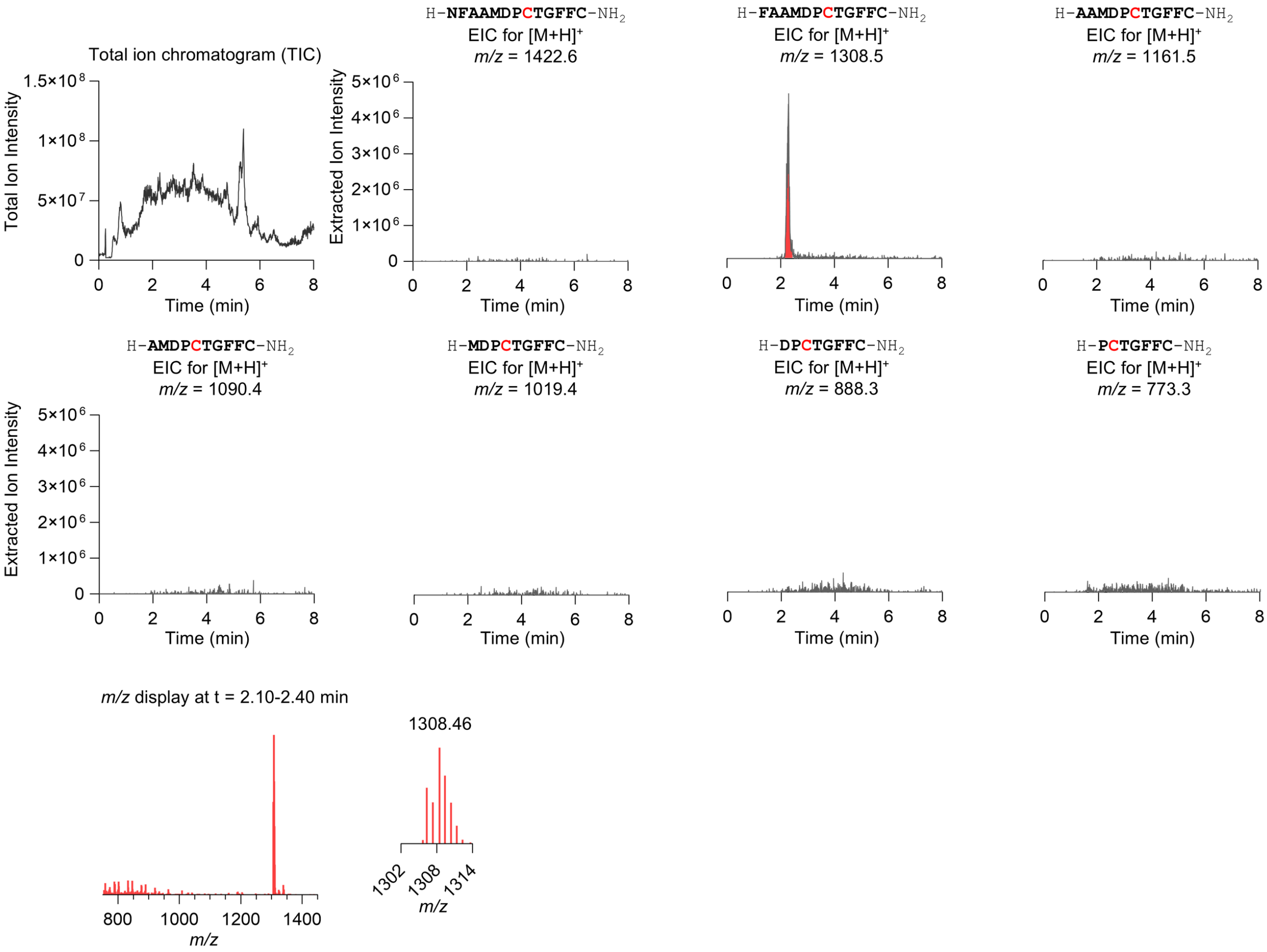


**Figure S40. AIP trapping of synthetic *S. chromogenes* AIP-$II_{11}$ (1).** Extracted ion chromatograms (EIC) of *m/z* = $[M+H]^+$ corresponding to the 12 possible linear AIP sequences according to the amino acid sequence of *S. chromogenes* AgrD-II, including a C-terminal cysteine amide residue derived from the trapping resin. Identified *m/z* value match synthetic $S_{ch}$AIP-$II_{11}$ (**1**) that was incubated in TSB with trapping resin.

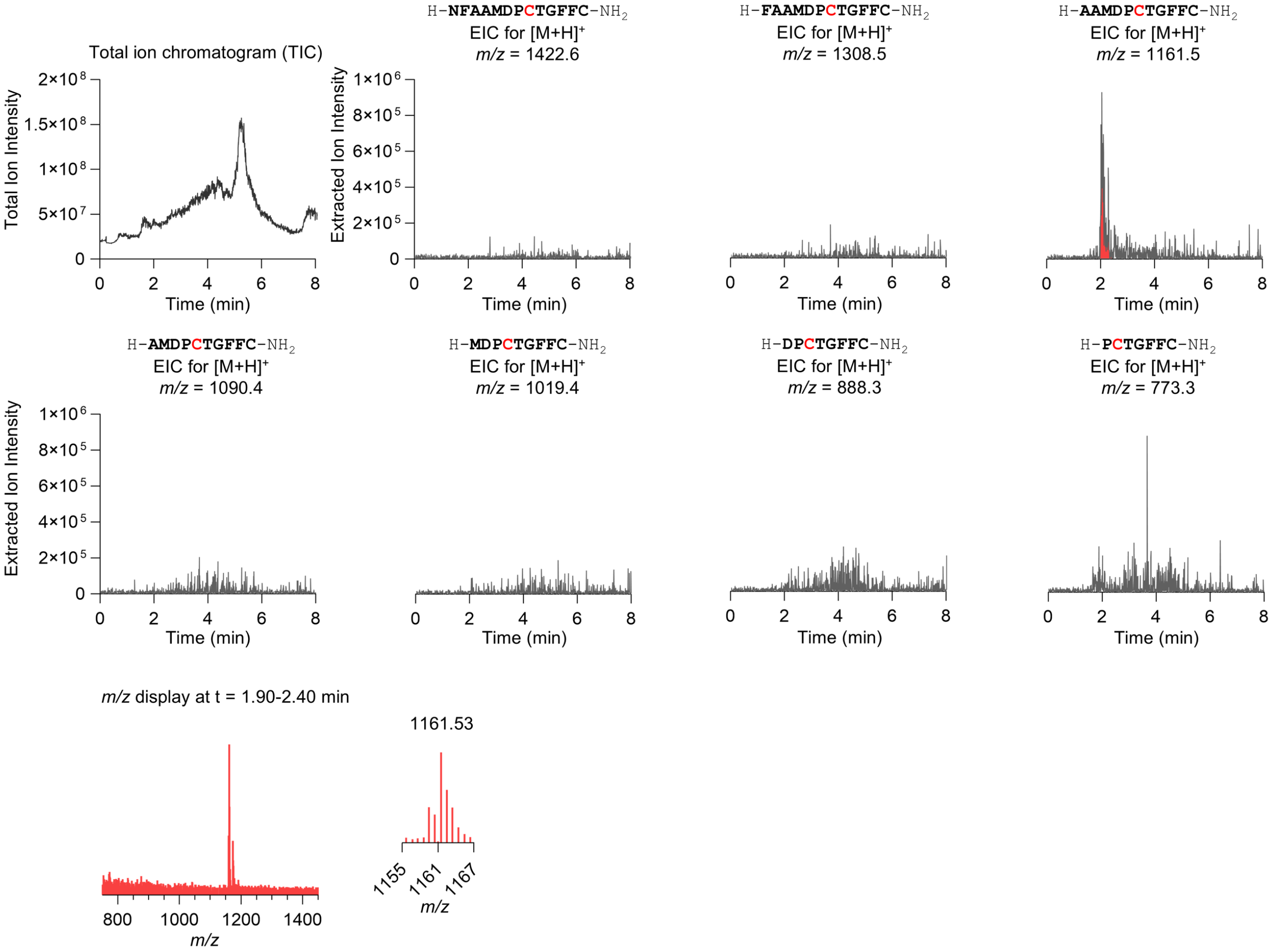



**Figure S41. AIP trapping of synthetic *S. chromogenes* AIP-$II_{10}$ (2).** Extracted ion chromatograms (EIC) of *m/z* = $[M+H]^+$ corresponding to the 12 possible linear AIP sequences according to the amino acid sequence of *S. chromogenes* AgrD-II, including a C-terminal cysteine amide residue derived from the trapping resin. Identified *m/z* value match synthetic $S_{ch}$AIP-$II_{10}$ (**2**) that was incubated in TSB with trapping resin.

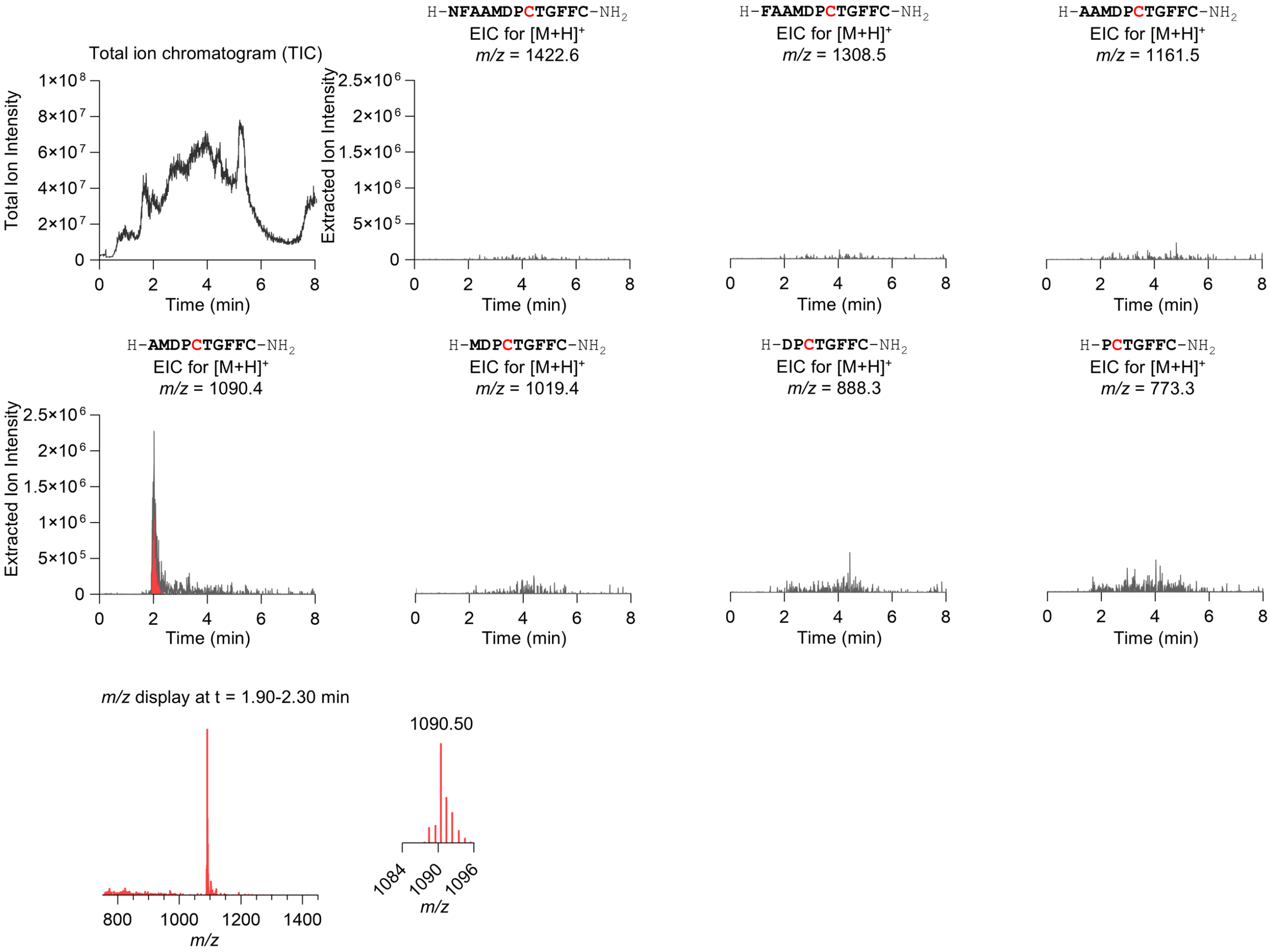


**Figure S42. AIP trapping of synthetic *S. chromogenes* AIP-$II_9$ (3).** Extracted ion chromatograms (EIC) of *m/z* = $[M+H]^+$ corresponding to the 12 possible linear AIP sequences according to the amino acid sequence of *S. chromogenes* AgrD-II, including a C-terminal cysteine amide residue derived from the trapping resin. Identified *m/z* value match synthetic $S_{ch}$AIP-$II_9$ (**3**) that was incubated in TSB with trapping resin.

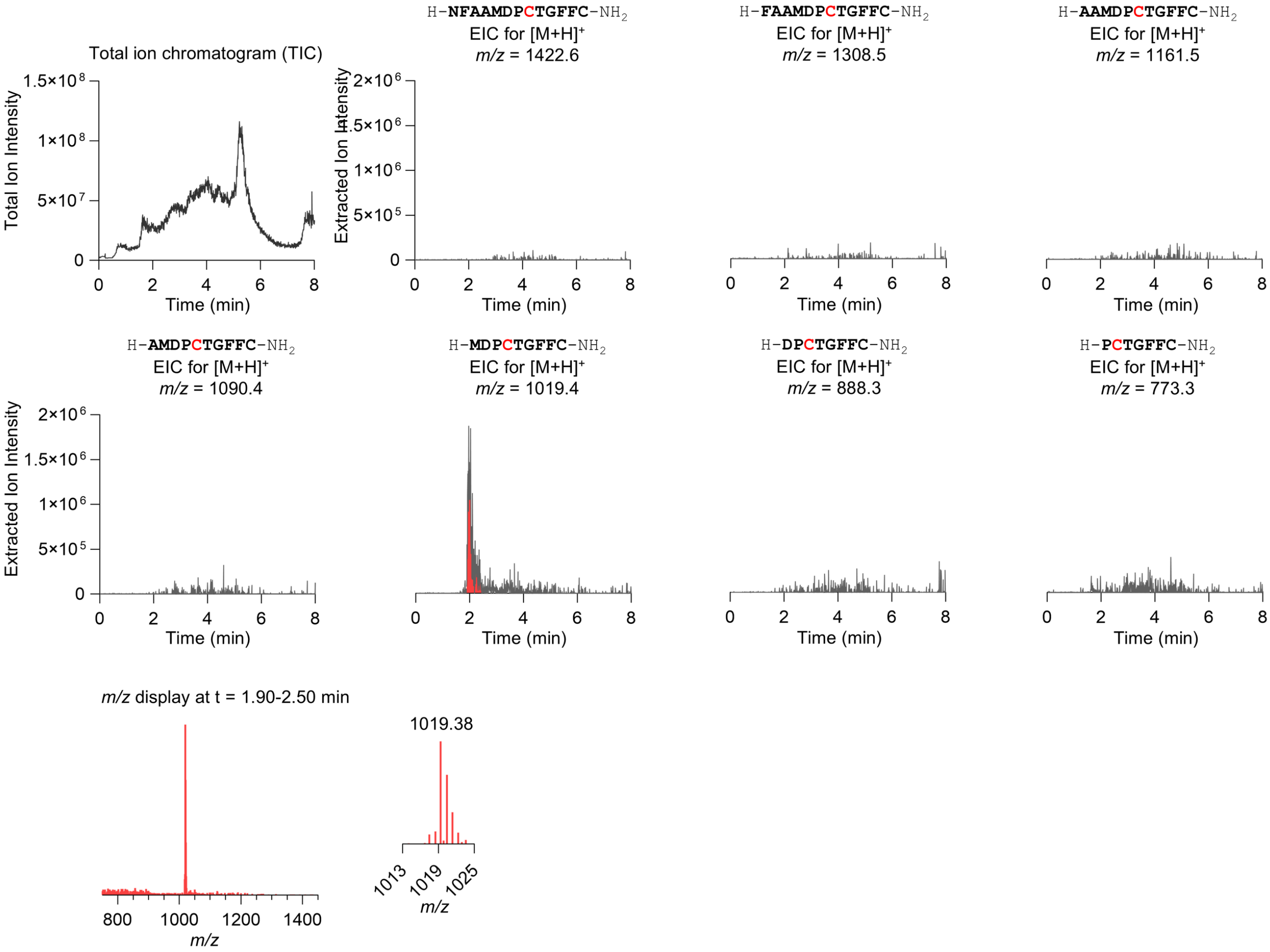


**Figure S43. AIP trapping of synthetic *S. chromogenes* AIP-$II_8$ (4).** Extracted ion chromatograms (EIC) of *m/z* = $[M+H]^+$ corresponding to the 12 possible linear AIP sequences according to the amino acid sequence of *S. chromogenes* AgrD-II, including a C-terminal cysteine amide residue derived from the trapping resin. Identified *m/z* value match synthetic $S_{ch}$AIP-$II_8$ (**4**) that was incubated in TSB with trapping resin.

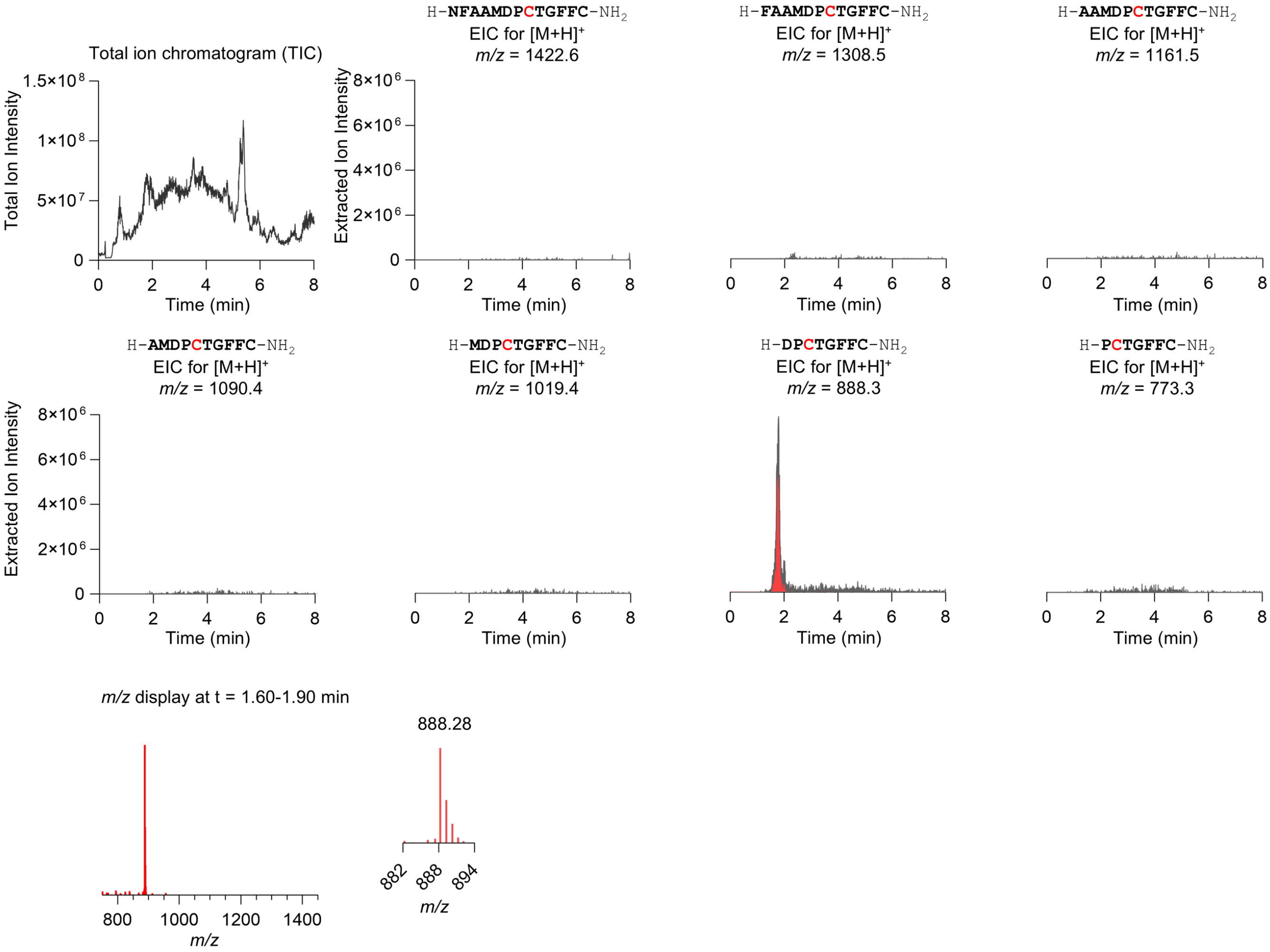



**Figure S44. AIP trapping of synthetic *S. chromogenes* AIP-$II_7$ (5).** Extracted ion chromatograms (EIC) of *m/z* = $[M+H]^+$ corresponding to the 12 possible linear AIP sequences according to the amino acid sequence of *S. chromogenes* AgrD-II, including a C-terminal cysteine amide residue derived from the trapping resin. Identified *m/z* value match synthetic $S_{ch}$AIP-$II_7$ (**5**) that was incubated in TSB with trapping resin.

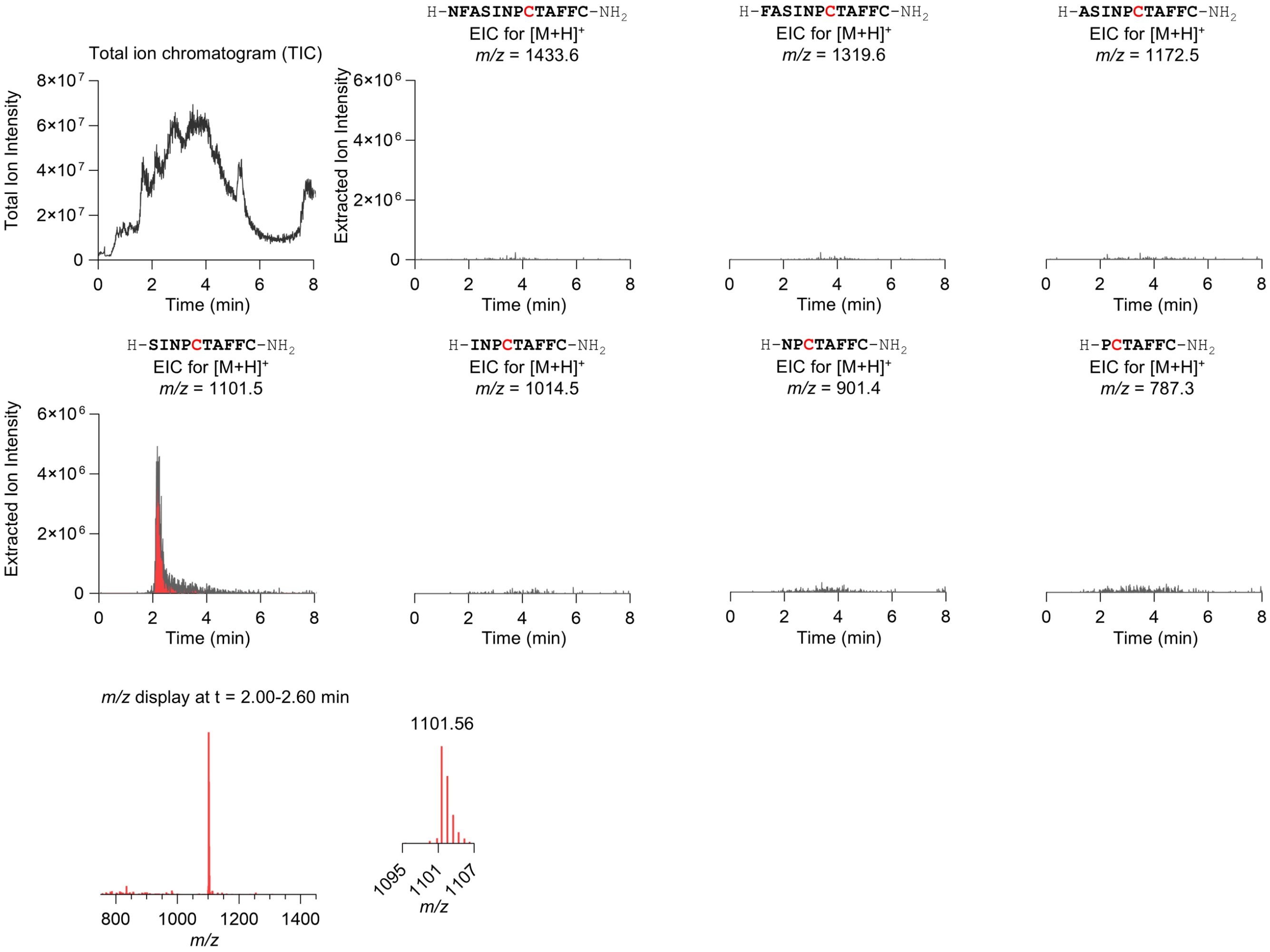



**Figure S45. AIP trapping of synthetic *S. chromogenes* AIP-$III_9$ (6).** Extracted ion chromatograms (EIC) of *m/z* = $[M+H]^+$ corresponding to the 12 possible linear AIP sequences according to the amino acid sequence of *S. chromogenes* AgrD-III, including a C-terminal cysteine amide residue derived from the trapping resin. Identified *m/z* value match synthetic $S_{ch}$AIP-$III_9$ (**6**) that was incubated in TSB with trapping resin.

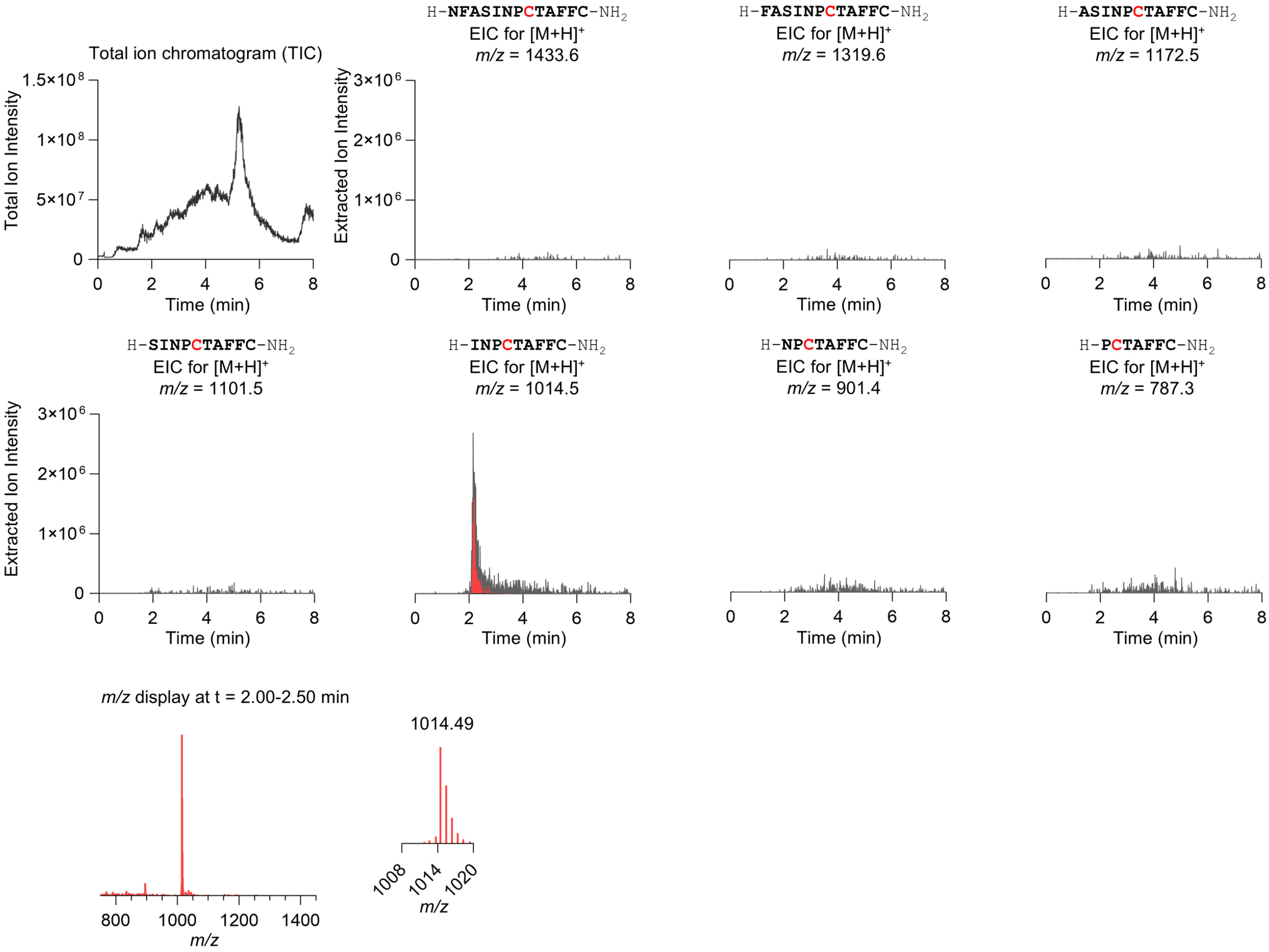


**Figure S46. AIP trapping of synthetic *S. chromogenes* AIP-$III_8$ (7).** Extracted ion chromatograms (EIC) of *m/z* = $[M+H]^+$ corresponding to the 12 possible linear AIP sequences according to the amino acid sequence of *S. chromogenes* AgrD-III, including a C-terminal cysteine amide residue derived from the trapping resin. Identified *m/z* value match synthetic $S_{ch}$AIP-$III_8$ (**7**) that was incubated in TSB with trapping resin.

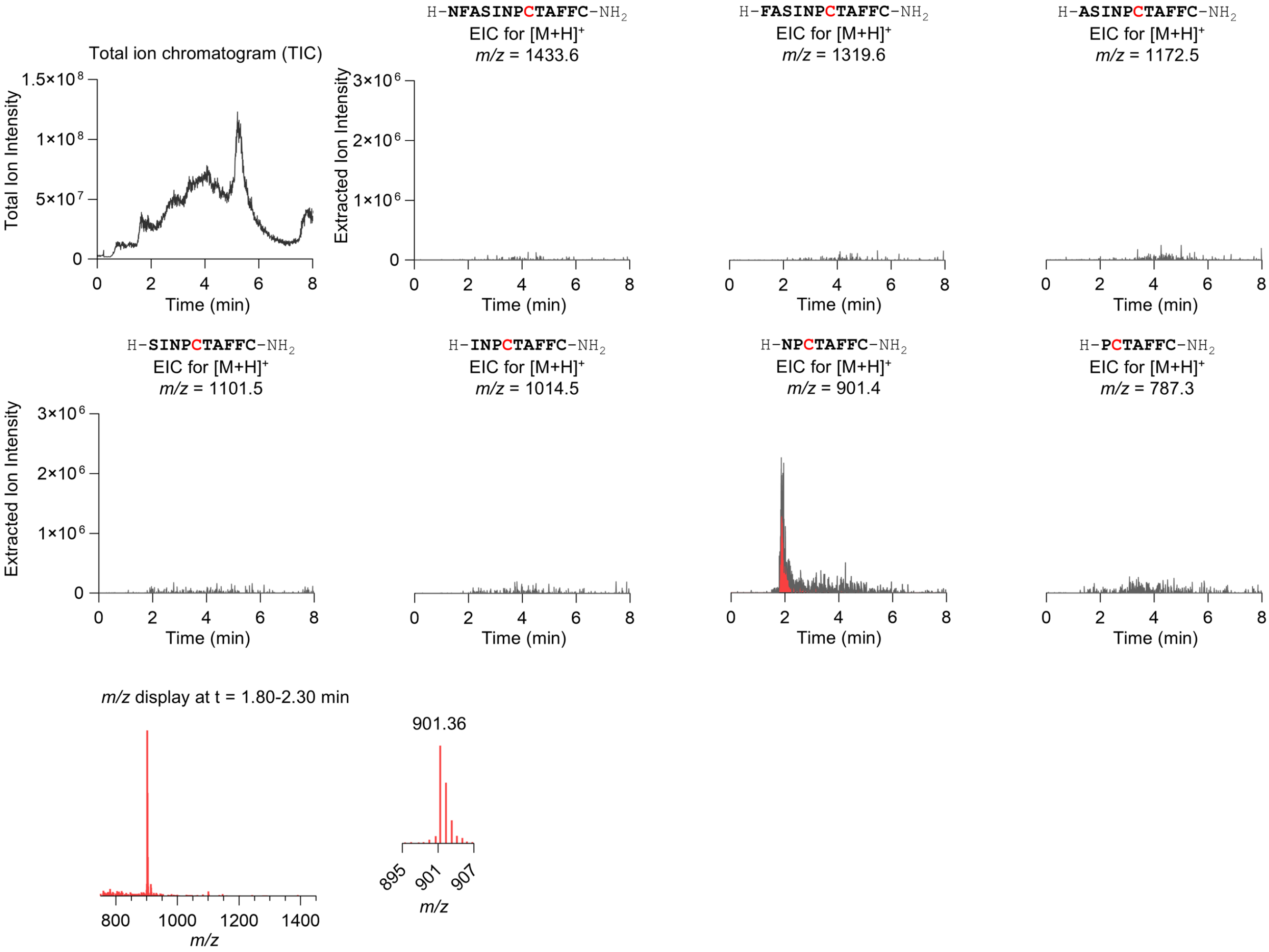



**Figure S47. AIP trapping of synthetic *S. chromogenes* AIP-$III_7$ (8).** Extracted ion chromatograms (EIC) of *m/z* = $[M+H]^+$ corresponding to the 12 possible linear AIP sequences according to the amino acid sequence of *S. chromogenes* AgrD-III, including a C-terminal cysteine amide residue derived from the trapping resin. Identified *m/z* value match synthetic $S_{ch}$AIP-$III_7$ (**8**) that was incubated in TSB with trapping resin.

### High-resolution mass spectrometry detection of intact *S. chromogenes* AIPs

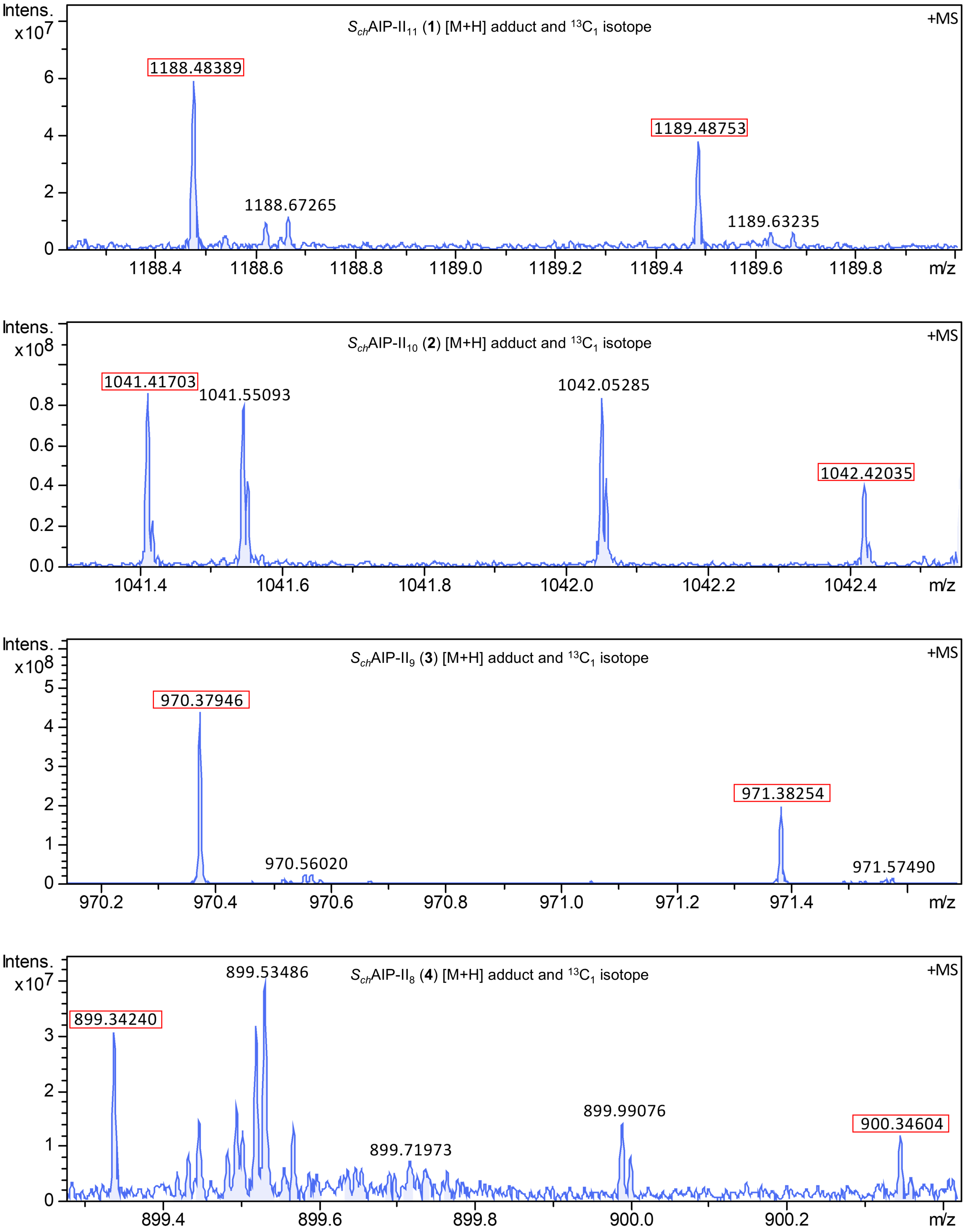


**Figure S48. FT-ICR-MS analysis from samples of supernatant from *S. chromogenes* isolate SC08.** Mass spectra displaying the presence of peaks with observed *m/z* values corresponding to the $[M+H]^+$ adducts and $^{13}C_1$ isotopes of the intact thiolactone-containing AIPs $S_{ch}$AIP-II$_{11\text{-}8}$ (**1–4**) highlighted in red boxes.

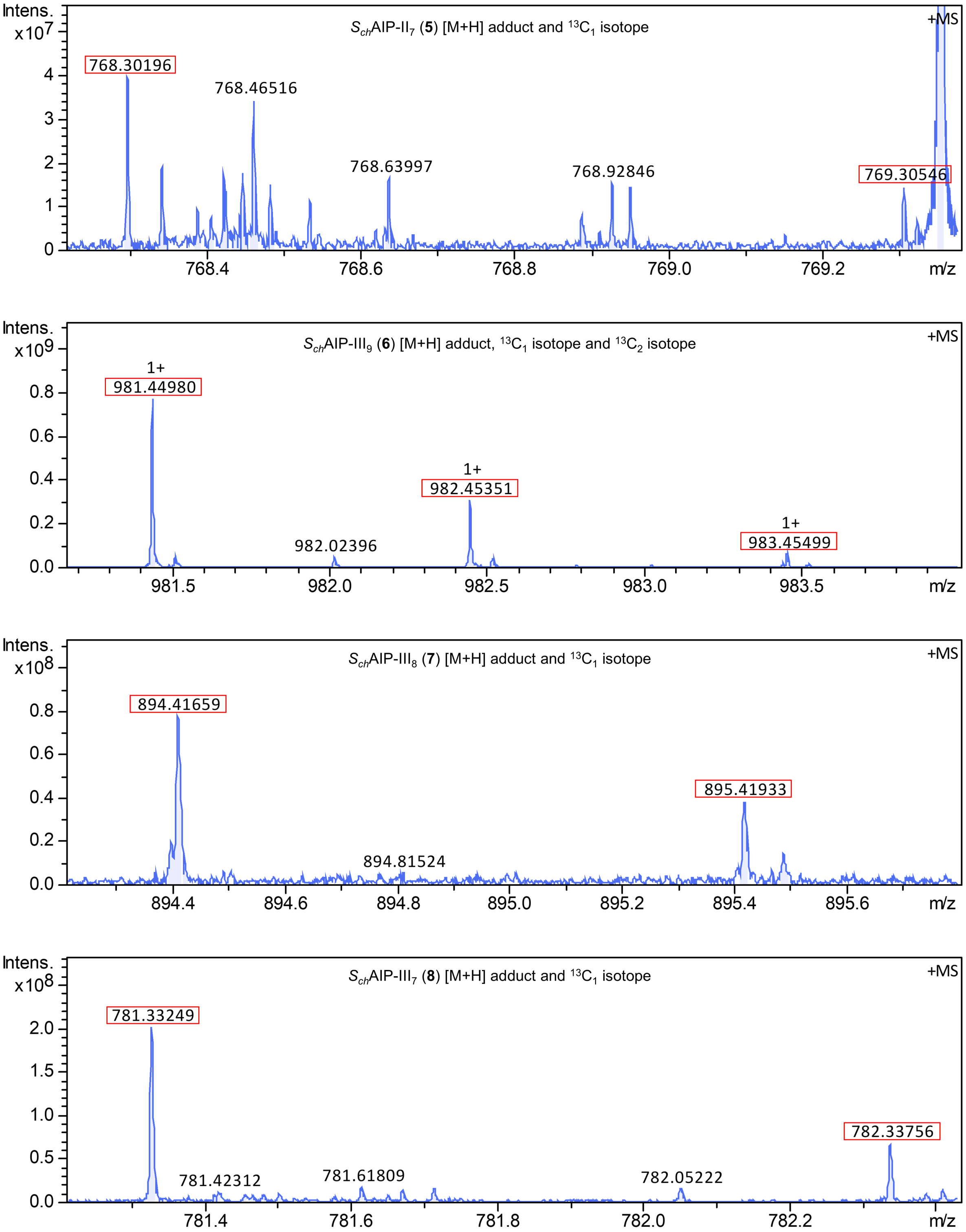


**Figure S49. FT-ICR-MS analysis from samples of supernatant from *S. chromogenes* isolates SC08 and SC16.** Mass spectra displaying the presence of peaks with observed *m/z* values corresponding to the $[M+H]^+$ adducts and $^{13}C_1$ isotopes (and $^{13}C_2$ for $S_{ch}$AIP-III$_9$ (**6**)) of the intact thiolactone-containing AIPs $S_{ch}$AIP-II$_7$ (**5**) and $S_{ch}$AIP-III$_{9\text{-}7}$ (**6–8**) highlighted in red boxes.

### Chemical derivatisation of natural AIPs

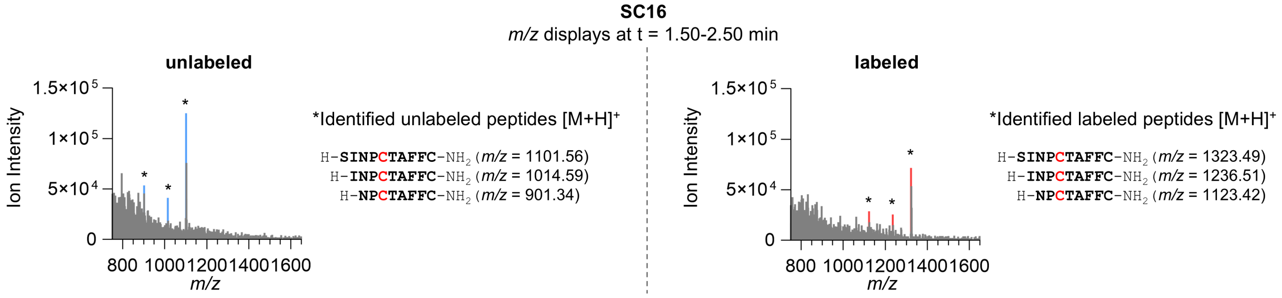



**Figure S50. Chemical derivatization of natural AIPs from *agr*-III type isolate SC16.** Authenticity of naturally occurring AIPs with varying exotail lengths, was verified through derivatization with *N*-methyl maleimide. Labeling of resin-bound AIPs containing two free thiols can be observed by a mass shift of +222.2 Da compared to the unlabeled mass of the respective linear AIP, plus C-terminal cysteine amide residue derived from the trapping resin. Mass spectra are shown with indication of identified peptides unlabeled and labeled.

### Bar graphs from fluorescent reporter strain assays of quorum sensing interference

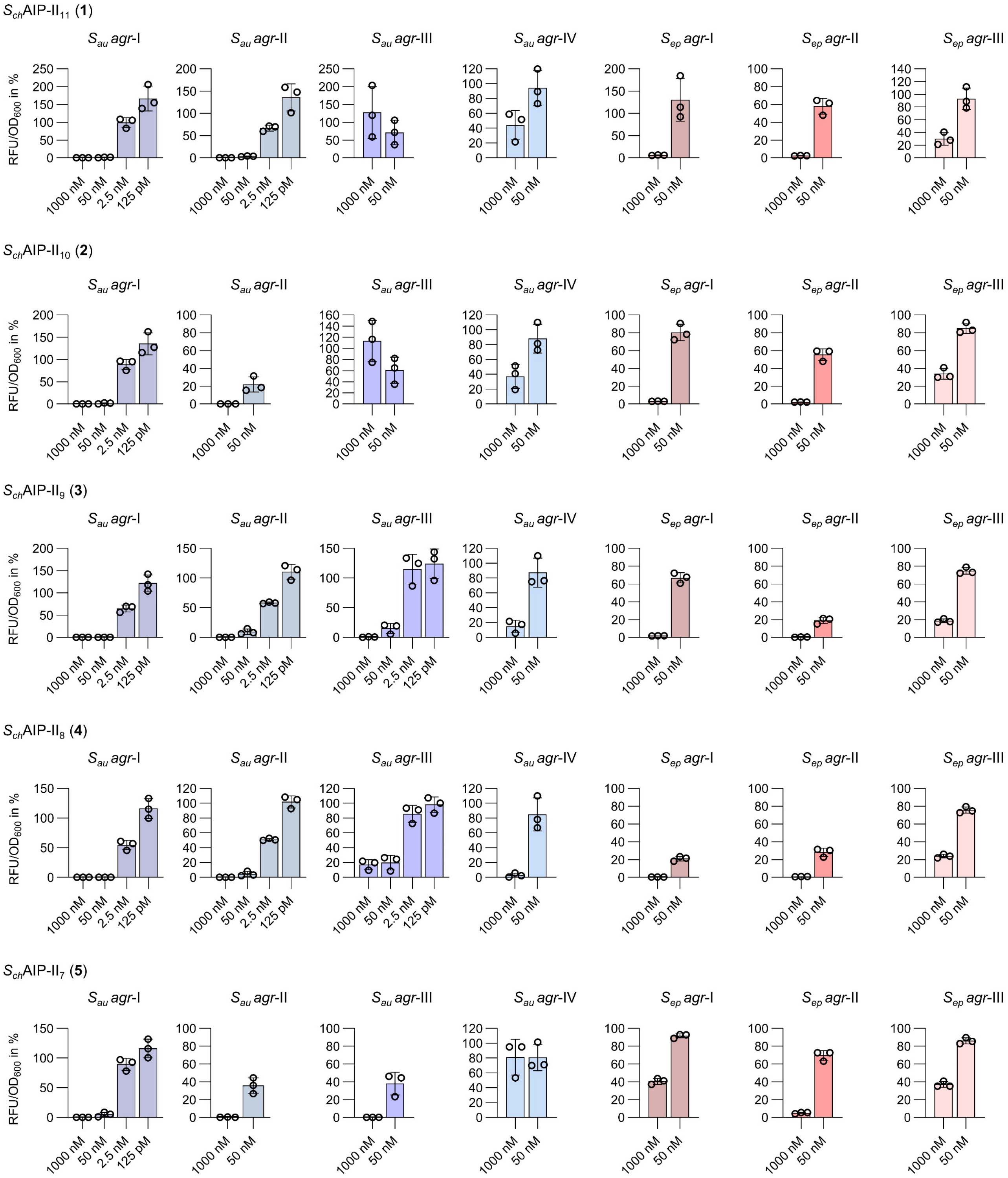



**Figure S51.** Effect of selected concentrations of *S. chromogenes agr*-III type AIPs (**1–5**) on *agr* quorum sensing in fluorescent reporter strains of *S. aures agr*-I ($S_{au}$ *agr*-I), *S. aures agr*-II ($S_{au}$ *agr*-II), *S. aures agr*-III ($S_{au}$ *agr*-III), *S. aures agr*-IV ($S_{au}$ *agr*-IV), *S. epidermidis agr*-I ($S_{ep}$ *agr*-I), *S. epidermidis agr*-II ($S_{ep}$ *agr*-II), and *S. epidermidis agr*-III ($S_{ep}$ *agr*-III). Bar graphs display the normalized average relative fluorescence units (RFU) divided by optical density at 600 nm ($OD_{600}$), as a measure of residual *agr* activity. Each dot is an individual biological assay replicate (n=3) performed in technical triplicate. Error bars represent standard deviation.

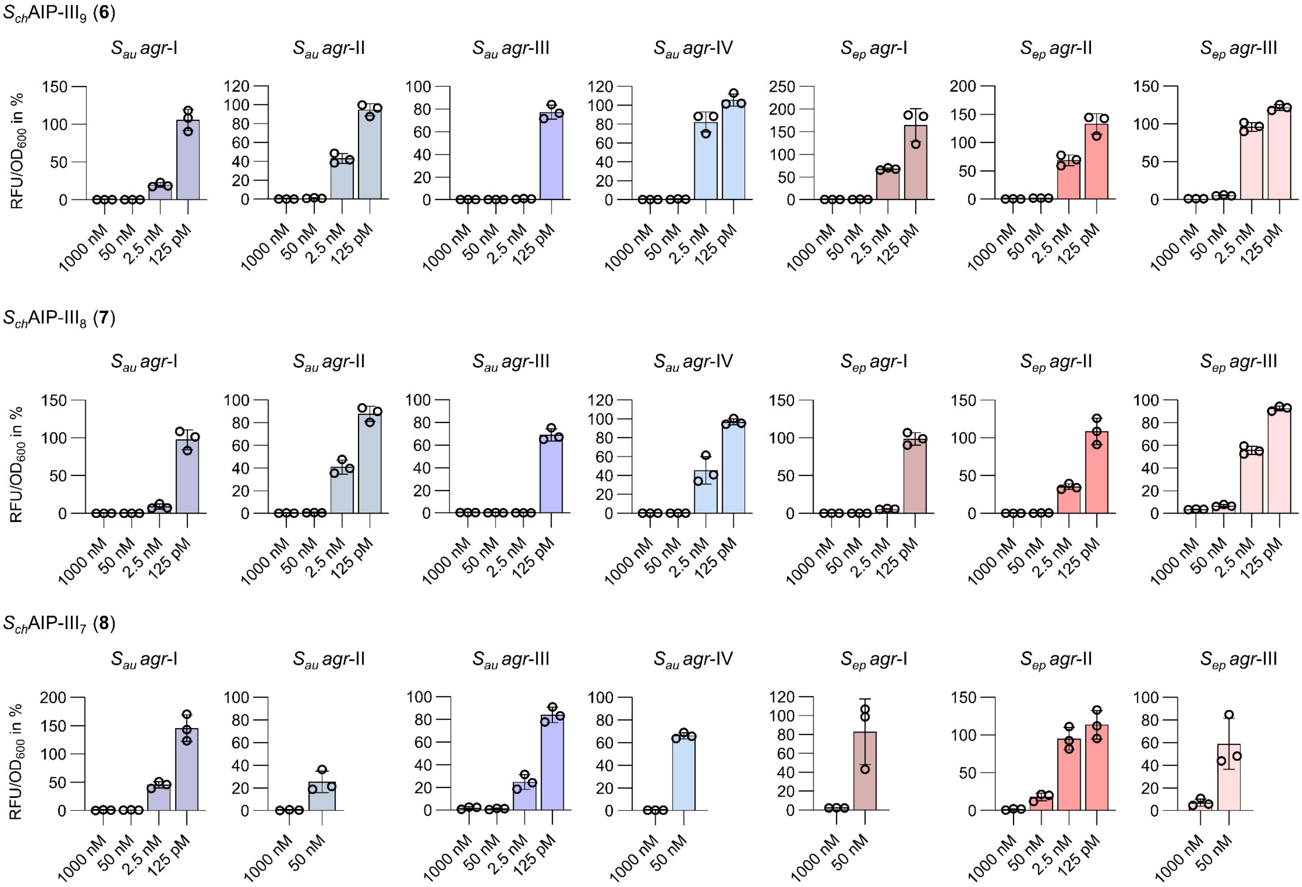


**Figure S52.** Effect of selected concentrations of *S. chromogenes agr*-III type AIPs (**5–8**) on *agr* quorum sensing in fluorescent reporter strains of *S. aures agr*-I ($S_{au}$ *agr*-I), *S. aures agr*-II ($S_{au}$ *agr*-II), *S. aures agr*-III ($S_{au}$ *agr*-III), *S. aures agr*-IV ($S_{au}$ *agr*-IV), *S. epidermidis agr*-I ($S_{ep}$ *agr*-I), *S. epidermidis agr*-II ($S_{ep}$ *agr*-II), and *S. epidermidis agr*-III ($S_{ep}$ *agr*-III). Bar graphs display the normalized average relative fluorescence units (RFU) divided by optical density at 600 nm ($OD_{600}$), as a measure of residual *agr* activity. Each dot is an individual biological assay replicate (n=3) performed in technical triplicate. Error bars represent standard deviation.

### RNAIII expression 8 hours post-treatment with exogenous *S. chromogenes* AIPs

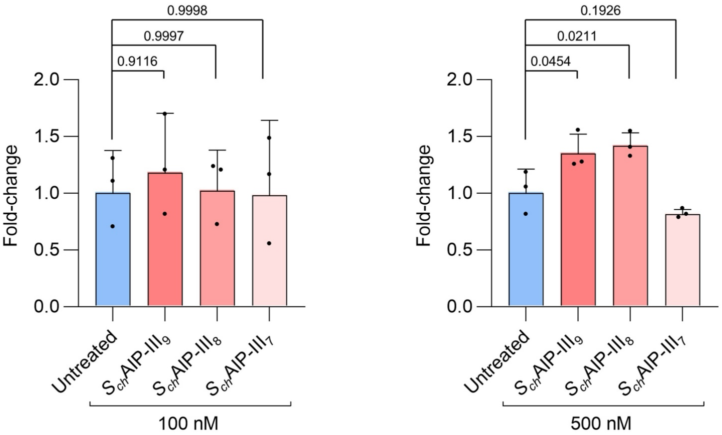



**Figure S53.** Relative quantification of RNAIII measured by quantitative real-time polymerase chain reaction (qPCR) in *S. chromogenes* isolate SC16 at 8 hours after treatment ($t = 0$) with resynthesized peptides **6–8** (500 or 100 nM). The $C_q$ values obtained by qPCR were analyzed by the $2^{\Delta\Delta Cq}$ method (2). Bar graphs display the geometric mean fold-change of treatments relative to the untreated control, with error bars representing geometric standard deviation. The data represents three individual biological replicates ($n = 3$). $\Delta\Delta Cq$ values were used in a one-way ANOVA with multiple comparison testing between untreated and treated samples. The multiplicity adjusted $p$-values are displayed for each comparison.

### Truncation of synthetic AgrD sequence-derived $^{15}N_2$-labeled peptides

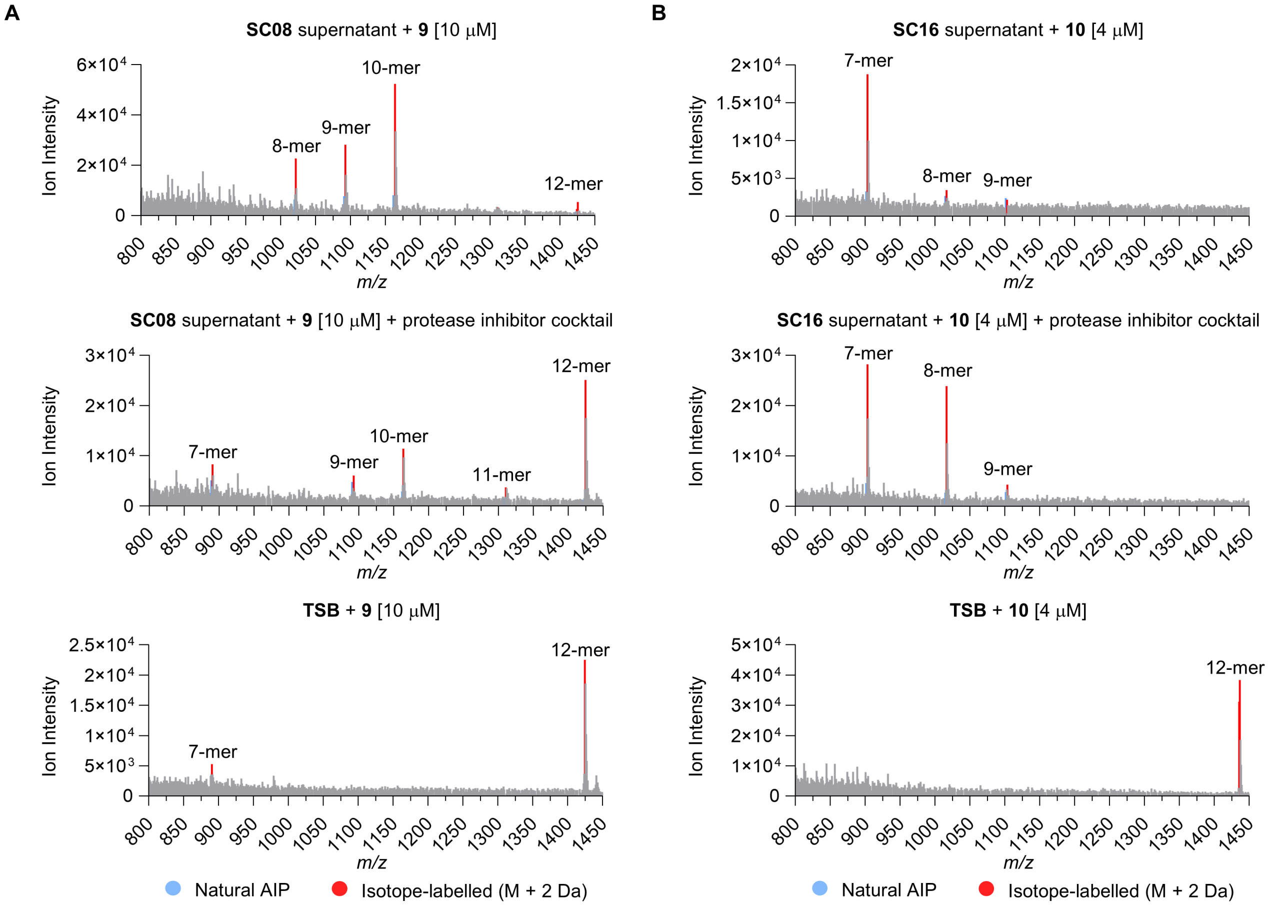



**Figure S54 Second replicate of truncation experiment with synthetic AgrD-derived $^{15}N_2$-labeled peptides incubated in *S. chromogenes* supernatant.** (**A**) AIP trapping results from **$^{15}N_2$-9** (10 μM) incubated in i) SC08 supernatant, ii) SC08 supernatant and protease inhibitor cocktail (SIGMAFAST™, Sigma-Aldrich), or iii) TSB. Mass spectra from 800 to 1450 Da are shown, highlighting the presence of naturally occurring AIPs in blue and peptides derived from the heavy 12-mer (**$^{15}N_2$-9**) in red. (**B**) AIP trapping results from **$^{15}N_2$-10** (4 μM) incubated in i) SC16 supernatant, ii) SC16 supernatant and protease inhibitor cocktail (SIGMAFAST™, Sigma-Aldrich), or iii) TSB. Mass spectra from 800 to 1450 Da are shown, highlighting the presence of naturally occurring AIPs in blue and peptides derived from the heavy 12-mer (**$^{15}N_2$-10**) in red.

### Supplementary Tables

#### Bacterial strains and plasmids

**Table S1. Bacterial strains and plasmids**

| **Bacterial strains** | | |
| --- | --- | --- |
| Name | Characteristics | Source/Reference |
| *E. coli* IM08B | Lab strain used for cloning | (3) |
| *S. aureus* 8325-4Δ*agr* | *agr*-deficient lab strain | (4) |
| *S. aureus* 8325-4Δ*agr-mroQ*$^-$/Erm$^R$ | Transposon insertion in *mroQ* of *S. aureus* 8325-4Δ*agr* transduced from NE1262(5); Erm$^R$ | This work |
| *S. aureus* 8325-4Δ*agr-mroQ*$^-$ | Erm-sensitive derivative of *S. aureus* 8325-4Δ*agr-mroQ*$^-$/Erm$^R$ | This work |
| AH1677 | *S. aureus* LAC/pDB59 (*agr*-I P3::YFP-reporter strain) | (6) |
| AH430 | *S. aureus* 502A/pDB59 (*agr*-II P3::YFP-reporter strain) | (6) |
| AH1747 | *S. aureus* MW2/pDB59 (*agr*-III P3::YFP-reporter strain) | (6) |
| AH1872 | *S. aureus* MNEV/pDB59 (*agr*-IV P3::YFP-reporter strain) | (6) |
| AH3408 | *S. epidermidis* ATCC1228/pCM40 (*agr*-I P3::sGFP-reporter strain) | (7) |
| AH3623 | *S. epidermidis* 1457 *ica*::DHFR/pCM40 (*agr*-II P3::sGFP-reporter strain) | (7) |
| AH3409 | *S. epidermidis* Fey 8247/pCM40 (*agr*-III P3::sGFP-reporter strain) | (7) |
| SC01 | Bovine isolate of *S. chromogenes* | (8) |
| SC02 | Bovine isolate of *S. chromogenes* | (8) |
| SC03 | Bovine isolate of *S. chromogenes* | (8) |
| SC04 | Bovine isolate of *S. chromogenes* | (8) |
| SC05 | Bovine isolate of *S. chromogenes* | (8) |
| SC06 | Bovine isolate of *S. chromogenes* | (8) |
| SC07 | Bovine isolate of *S. chromogenes* | (8) |
| SC08 | Bovine isolate of *S. chromogenes* | (8) |
| SC09 | Bovine isolate of *S. chromogenes* | (8) |
| SC10 | Bovine isolate of *S. chromogenes* | (8) |
| SC11 | Bovine isolate of *S. chromogenes* | (8) |
| SC12 | Bovine isolate of *S. chromogenes* | (8) |
| SC13 | Bovine isolate of *S. chromogenes* | (8) |
| SC14 | Bovine isolate of *S. chromogenes* | (8) |
| SC15 | Bovine isolate of *S. chromogenes* | (8) |
| SC16 | Bovine isolate of *S. chromogenes* | (8) |
| SC17 | Bovine isolate of *S. chromogenes* | (8) |
| SC18 | Bovine isolate of *S. chromogenes* | (8) |
| SC19 | Bovine isolate of *S. chromogenes* | (8) |
| SC20 | Bovine isolate of *S. chromogenes* | (8) |
| SC21 | Bovine isolate of *S. chromogenes* | (8) |
| SC22 | Bovine isolate of *S. chromogenes* | (8) |
| SC23 | Bovine isolate of *S. chromogenes* | (8) |
| SC24 | Bovine isolate of *S. chromogenes* | (8) |
| SC25 | Bovine isolate of *S. chromogenes* | (8) |
| SC26 | Bovine isolate of *S. chromogenes* | (8) |
| SC27 | Bovine isolate of *S. chromogenes* | (8) |
| SC28 | Bovine isolate of *S. chromogenes* | (8) |
| SC29 | Bovine isolate of *S. chromogenes* | (8) |
| SC30 | Bovine isolate of *S. chromogenes* | (8) |

| | | |
|---|---|---|
| SC31 | Bovine isolate of *S. chromogenes* | (8) |
| SC32 | Bovine isolate of *S. chromogenes* | (8) |
| SC33 | Bovine isolate of *S. chromogenes* | (8) |
| SC34 | Bovine isolate of *S. chromogenes* | (8) |
| SE35 | Bovine isolate of *S. epidermidis* | (8) |
| SE36 | Bovine isolate of *S. epidermidis* | (8) |
| SE37 | Bovine isolate of *S. epidermidis* | (8) |
| SE38 | Bovine isolate of *S. epidermidis* | (8) |
| SE39 | Bovine isolate of *S. epidermidis* | (8) |
| SE40 | Bovine isolate of *S. epidermidis* | (8) |
| SE41 | Bovine isolate of *S. epidermidis* | (8) |
| SE42 | Bovine isolate of *S. epidermidis* | (8) |
| SE43 | Bovine isolate of *S. epidermidis* | (8) |
| SE44 | Bovine isolate of *S. epidermidis* | (8) |
| SE45 | Bovine isolate of *S. epidermidis* | (8) |
| SS46 | Bovine isolate of *S. simulans* | (8) |
| SS47 | Bovine isolate of *S. simulans* | (8) |
| SS48 | Bovine isolate of *S. simulans* | (8) |
| SS49 | Bovine isolate of *S. simulans* | (8) |
| SS50 | Bovine isolate of *S. simulans* | (8) |
| SS51 | Bovine isolate of *S. simulans* | (8) |
| SS52 | Bovine isolate of *S. simulans* | (8) |
| SS53 | Bovine isolate of *S. simulans* | (8) |
| SS54 | Bovine isolate of *S. simulans* | (8) |
| SS55 | Bovine isolate of *S. simulans* | (8) |
| SS56 | Bovine isolate of *S. simulans* | (8) |
| SS57 | Bovine isolate of *S. simulans* | (8) |
| SS58 | Bovine isolate of *S. simulans* | (8) |
| SS59 | Bovine isolate of *S. simulans* | (8) |
| **Plasmids** | | |
| Name | Characteristics | Source/References |
| pRAB12-*lacZ* | Expression vector; $Cm^R$ | (9) |
| pRAB12-$agrBD_{SC20}$ | *agrBD* cloned behind anhydrotetracycline-inducible promoter of pRAB12-*lacZ*; $Cm^R$ | This work |
| pTnT | Vector for elimination of $Erm^R$ from transposon insertion | (10) |

### Gene sequence data

**Table S2. List of AgrD sequences retrieved from NCBI.**

| Species | *agr* | Accession no. | AgrD sequence |
|---|---|---|---|
| *S. chromogenes* | *agr*-I | WP_107381457.1 | MAIFETLFNLFTTLFKTLGNLASINPCTGFFDEPEVPQELRETE |
| | *agr*-II | WP_069191685.1 | MAIFETLFNLFTALFKTLGNFAAMDPCTGFFDEPEVPQELRETE |
| | *agr*-III | WP_103159704.1 | MAIFETLFNLFINVFKALGNFASINPCTAFFDEPEVPKELREVE |
| *S. epidermidis* | *agr*-I | WP_001830021.1 | MENIFNLFIKFFTTILEFIGTVAGDSVCASYFDEPEVPEELTKLYE |
| | *agr*-II | WP_002447513.1 | MNLLGGLLLKIFSNFMAVIGNASKYNPCSNYLDEPQVPEELTKLDE |
| | *agr*-III | WP_002490348.1 | MNLLGGLFLKIFSNFMAVIGNAAKYNPCASYLDEPQVPEELTKLDE |
| | *agr*-IV | WP_002487333.1 | MNLLGGLLLKIFSNFMAVIGNASKYNPCVMYLDEPQVPEELTKLDE |
| *S. simulans* | *agr*-I | WP_023015908.1 | MDLLNGIFKLFAFIFEKIGNLAKYNPCLGFLDEPTVPKELLEEDK |
| | *agr*-II | WP_107540291.1 | MDLLNGIFKLFAFIFEKIGNLAKYYPCWGYFDETEVPKELLEEDN |
| | *agr*-III | WP_002481721.1 | MDLLNGIFKLFAFIFEKIGNLAKYNPCWGYFDETEVPRELLEEDN |
| | *agr*-IV | AAL65848.1 | MELLNGIFKLFAFIFEKIGNLAKYYPCFGYFDESEVPQELLDEDK |

#### Table S3. *S. chromogenes agrD* Sanger sequencing

| Isolate ID | *agr*-specificity group | Nucleotide sequence | Translated nucleotide sequence |
| --- | --- | --- | --- |
| SC01 | *agrD*-III | ATGGCTATTTTCGAAACACTT<br>TTCAACTTATTTATTAATGTT<br>TTTAAAGCACTTGGAAACTTT<br>GCGTCTATTAATCCTTGTACC<br>GCTTTCTTCGATGAACCAGAG<br>GTGCCAAAAGAATTAAGAGAA<br>GTGGAATAA | MAIFETLFNLFINVFKALGNFASINPCTAFFDEPEVPKELREVE |
| SC02 | NA | NA | NA |
| SC03 | *agrD*-II | ATGGCTATTTTCGAAACACTT<br>TTTAATTTATTCACTGCACTT<br>TTCAAAACTTTAGGTAACTTT<br>GCTGCTATGGATCCATGTACT<br>GGATTTTTTGATGAACCTGAA<br>GTTCCTCAAGAGTTAAGAGAA<br>ACAGAATAA | MAIFETLFNLFTALFKTLGNFAAMDPCTGFFDEPEVPQELRETE |
| SC04 | *agrD*-II | ATGGCTATTTTCGAAACACTT<br>TTTAATTTATTCACTGCACTT<br>TTCAAAACTTTAGGTAACTTT<br>GCTGCTATGGATCCATGTACT<br>GGATTTTTTGATGAACCTGAA<br>GTTCCTCAAGAGTTAAGAGAA<br>ACAGAATAA | MAIFETLFNLFTALFKTLGNFAAMDPCTGFFDEPEVPQELRETE |
| SC05 | *agrD*-III | ATGGCTATTTTCGAAACACTT<br>TTCAACTTATTTATTAATGTT<br>TTTAAAGCACTTGGAAACTTT<br>GCGTCTATTAATCCTTGTACC<br>GCTTTCTTCGATGAACCAGAG<br>GTGCCAAAAGAATTAAGAGAA<br>GTGGAATAA | MAIFETLFNLFINVFKALGNFASINPCTAFFDEPEVPKELREVE |
| SC06 | *agrD*-II | ATGGCTATTTTCGAAACACTT<br>TTTAATTTATTCACTGCACTT<br>TTCAAAACTTTAGGTAACTTT<br>GCTGCTATGGATCCATGTACT<br>GGATTTTTTGATGAACCTGAA<br>GTTCCTCAAGAGTTAAGAGAA<br>ACAGAATAA | MAIFETLFNLFTALFKTLGNFAAMDPCTGFFDEPEVPQELRETE |
| SC07 | *agrD*-II | ATGGCTATTTTCGAAACACTT<br>TTTAATTTATTCACTGCACTT<br>TTCAAAACTTTAGGTAACTTT<br>GCTGCTATGGATCCATGTACT<br>GGATTTTTTGATGAACCTGAA<br>GTTCCTCAAGAGTTAAGAGAA<br>ACAGAATAA | MAIFETLFNLFTALFKTLGNFAAMDPCTGFFDEPEVPQELRETE |
| SC08 | *agrD*-II | ATGGCTATTTTCGAAACACTT<br>TTTAATTTATTCACTGCACTT<br>TTCAAAACTTTAGGTAACTTT<br>GCTGCTATGGATCCATGTACT<br>GGATTTTTTGATGAACCTGAA<br>GTTCCTCAAGAGTTAAGAGAA<br>ACAGAATAA | MAIFETLFNLFTALFKTLGNFAAMDPCTGFFDEPEVPQELRETE |
| SC09 | *agrD*-II | ATGGCTATTTTCGAAACACTT<br>TTTAATTTATTCACTGCACTT<br>TTCAAAACTTTAGGTAACTTT<br>GCTGCTATGGATCCATGTACT<br>GGATTTTTTGATGAACCTGAA<br>GTTCCTCAAGAGTTAAGAGAA<br>ACAGAATAA | MAIFETLFNLFTALFKTLGNFAAMDPCTGFFDEPEVPQELRETE |

| | | | |
|---|---|---|---|
| SC10 | *agrD*-III | ATGGCTATTTTCGAAACACTT<br>TTCAACTTATTTATTAATGTT<br>TTTAAAGCACTTGGAAACTTT<br>GCGTCTATTAATCCTTGTACC<br>GCTTTCTTCGATGAACCAGAG<br>GTGCCAAAAGAATTAAGAGAA<br>GTGGAATAA | MAIFETLFNLFINVFKALGNFASINPCTAFFDEPEVPKELREVE |
| SC11 | *agrD*-III | ATGGCTATTTTCGAAACACTT<br>TTCAACTTATTTATTAATGTT<br>TTTAAAGCACTTGGAAACTTT<br>GCGTCTATTAATCCTTGTACC<br>GCTTTCTTCGATGAACCAGAG<br>GTGCCAAAAGAATTAAGAGAA<br>GTGGAATAA | MAIFETLFNLFINVFKALGNFASINPCTAFFDEPEVPKELREVE |
| SC12 | *agrD*-III | ATGGCTATTTTCGAAACACTT<br>TTCAACTTATTTATTAATGTT<br>TTTAAAGCACTTGGAAACTTT<br>GCGTCTATTAATCCTTGTACC<br>GCTTTCTTCGATGAACCAGAG<br>GTGCCAAAAGAATTAAGAGAA<br>GTGGAATAA | MAIFETLFNLFINVFKALGNFASINPCTAFFDEPEVPKELREVE |
| SC13 | *agrD*-III | ATGGCTATTTTCGAAACACTT<br>TTCAACTTATTTATTAATGTT<br>TTTAAAGCACTTGGAAACTTT<br>GCGTCTATTAATCCTTGTACC<br>GCTTTCTTCGATGAACCAGAG<br>GTGCCAAAAGAATTAAGAGAA<br>GTGGAATAA | MAIFETLFNLFINVFKALGNFASINPCTAFFDEPEVPKELREVE |
| SC14 | *agrD*-II | ATGGCTATTTTCGAAACACTT<br>TTTAATTTATTCACTGCACTT<br>TTCAAAACTTTAGGTAACTTT<br>GCTGCTATGGATCCATGTACT<br>GGATTTTTTGATGAACCTGAA<br>GTTCCTCAAGAGTTAAGAGAA<br>ACAGAATAA | MAIFETLFNLFTALFKTLGNFAAMDPCTGFFDEPEVPQELRETE |
| SC15 | *agrD*-III | ATGGCTATTTTCGAAACACTT<br>TTCAACTTATTTATTAATGTT<br>TTTAAAGCACTTGGAAACTTT<br>GCGTCTATTAATCCTTGTACC<br>GCTTTCTTCGATGAACCAGAG<br>GTGCCAAAAGAATTAAGAGAA<br>GTGGAATAA | MAIFETLFNLFINVFKALGNFASINPCTAFFDEPEVPKELREVE |
| SC16 | *agrD*-III | ATGGCTATTTTCGAAACACTT<br>TTCAACTTATTTATTAATGTT<br>TTTAAAGCACTTGGAAACTTT<br>GCGTCTATTAATCCTTGTACC<br>GCTTTCTTCGATGAACCAGAG<br>GTGCCAAAAGAATTAAGAGAA<br>GTGGAATAA | MAIFETLFNLFINVFKALGNFASINPCTAFFDEPEVPKELREVE |
| SC17 | *agrD*-III | ATGGCTATTTTCGAAACACTT<br>TTCAACTTATTTATTAATGTT<br>TTTAAAGCACTTGGAAACTTT<br>GCGTCTATTAATCCTTGTACC<br>GCTTTCTTCGATGAACCAGAG<br>GTGCCAAAAGAATTAAGAGAA<br>GTGGAATAA | MAIFETLFNLFINVFKALGNFASINPCTAFFDEPEVPKELREVE |
| SC18 | *agrD*-III | ATGGCTATTTTCGAAACACTT<br>TTCAACTTATTTATTAATGTT<br>TTTAAAGCACTTGGAAACTTT<br>GCGTCTATTAATCCTTGTACC<br>GCTTTCTTCGATGAACCAGAG | MAIFETLFNLFINVFKALGNFASINPCTAFFDEPEVPKELREVE |

| | | | |
|---|---|---|---|
| | | GTGCCAAAAGAATTAAGAGAA<br>GTGGAATAA | |
| SC19 | *agrD*-III | ATGGCTATTTTCGAAACACTT<br>TTCAACTTATTTATTAATGTT<br>TTTAAAGCACTTGGAAACTTT<br>GCGTCTATTAATCCTTGTACC<br>GCTTTCTTCGATGAACCAGAG<br>GTGCCAAAAGAATTAAGAGAA<br>GTGGAATAA | MAIFETLFNLFINVFKALGNFASINPCTAFFDEPEVPKELREVE |
| SC20 | *agrD*-III | ATGGCTATTTTCGAAACACTT<br>TTCAACTTATTTATTAATGTT<br>TTTAAAGCACTTGGAAACTTT<br>GCGTCTATTAATCCTTGTACC<br>GCTTTCTTCGATGAACCAGAG<br>GTGCCAAAAGAATTAAGAGAA<br>GTGGAATAA | MAIFETLFNLFINVFKALGNFASINPCTAFFDEPEVPKELREVE |
| SC21 | *agrD*-III | ATGGCTATTTTCGAAACACTT<br>TTCAACTTATTTATTAATGTT<br>TTTAAAGCACTTGGAAACTTT<br>GCGTCTATTAATCCTTGTACC<br>GCTTTCTTCGATGAACCAGAG<br>GTGCCAAAAGAATTAAGAGAA<br>GTGGAATAA | MAIFETLFNLFINVFKALGNFASINPCTAFFDEPEVPKELREVE |
| SC22 | *agrD*-II | ATGGCTATTTTCGAAACACTT<br>TTTAATTTATTCACTGCACTT<br>TTCAAAACTTTAGGTAACTTT<br>GCTGCTATGGATCCATGTACT<br>GGATTTTTTGATGAACCTGAA<br>GTTCCTCAAGAGTTAAGAGAA<br>ACAGAATAA | MAIFETLFNLFTALFKTLGNFAAMDPCTGFFDEPEVPQELRETE |
| SC23 | *agrD*-II | ATGGCTATTTTCGAAACACTT<br>TTTAATTTATTCACTGCACTT<br>TTCAAAACTTTAGGTAACTTT<br>GCTGCTATGGATCCATGTACT<br>GGATTTTTTGATGAACCTGAA<br>GTTCCTCAAGAGTTAAGAGAA<br>ACAGAATAA | MAIFETLFNLFTALFKTLGNFAAMDPCTGFFDEPEVPQELRETE |
| SC24 | *agrD*-III | ATGGCTATTTTCGAAACACTT<br>TTCAACTTATTTATTAATGTT<br>TTTAAAGCACTTGGAAACTTT<br>GCGTCTATTAATCCTTGTACC<br>GCTTTCTTCGATGAACCAGAG<br>GTGCCAAAAGAATTAAGAGAA<br>GTGGAATAA | MAIFETLFNLFINVFKALGNFASINPCTAFFDEPEVPKELREVE |
| SC25 | *agrD*-III | ATGGCTATTTTCGAAACACTT<br>TTCAACTTATTTATTAATGTT<br>TTTAAAGCACTTGGAAACTTT<br>GCGTCTATTAATCCTTGTACC<br>GCTTTCTTCGATGAACCAGAG<br>GTGCCAAAAGAATTAAGAGAA<br>GTGGAATAA | MAIFETLFNLFINVFKALGNFASINPCTAFFDEPEVPKELREVE |
| SC26 | *agrD*-III | ATGGCTATTTTCGAAACACTT<br>TTCAACTTATTTATTAATGTT<br>TTTAAAGCACTTGGAAACTTT<br>GCGTCTATTAATCCTTGTACC<br>GCTTTCTTCGATGAACCAGAG<br>GTGCCAAAAGAATTAAGAGAA<br>GTGGAATAA | MAIFETLFNLFINVFKALGNFASINPCTAFFDEPEVPKELREVE |
| SC27 | *agrD*-II | ATGGCTATTTTCGAAACACTT<br>TTTAATTTATTCACTGCACTT<br>TTCAAAACTTTAGGTAACTTT | MAIFETLFNLFTALFKTLGNFAAMDPCTGFFDEPEVPQELRETE |

| | | | |
|---|---|---|---|
| | | GCTGCTATGGATCCATGTACT<br>GGATTTTTTGATGAACCTGAA<br>GTTCCTCAAGAGTTAAGAGAA<br>ACAGAATAA | |
| SC28 | *agrD*-II | ATGGCTATTTTCGAAACACTT<br>TTTAATTTATTCACTGCACTT<br>TTCAAAACTTTAGGTAACTTT<br>GCTGCTATGGATCCATGTACT<br>GGATTTTTTGATGAACCTGAA<br>GTTCCTCAAGAGTTAAGAGAA<br>ACAGAATAA | MAIFETLFNLFTALFKTLGNFAAMDPCTGFFDEPEVPQELRETE |
| SC29 | *agrD*-III | ATGGCTATTTTCGAAACACTT<br>TTCAACTTATTTATTAATGTT<br>TTTAAAGCACTTGGAAACTTT<br>GCGTCTATTAATCCTTGTACC<br>GCTTTCTTCGATGAACCAGAG<br>GTGCCAAAAGAATTAAGAGAA<br>GTGGAATAA | MAIFETLFNLFINVFKALGNFASINPCTAFFDEPEVPKELREVE |
| SC30 | *agrD*-II | ATGGCTATTTTCGAAACACTT<br>TTTAATTTATTCACTGCACTT<br>TTCAAAACTTTAGGTAACTTT<br>GCTGCTATGGATCCATGTACT<br>GGATTTTTTGATGAACCTGAA<br>GTTCCTCAAGAATTAAGAGAA<br>ACAGAATAA | MAIFETLFNLFTALFKTLGNFAAMDPCTGFFDEPEVPQELRETE |
| SC31 | *agrD*-III | ATGGCTATTTTCGAAACACTT<br>TTCAACTTATTTATTAATGTT<br>TTTAAAGCACTTGGAAACTTT<br>GCGTCTATTAATCCTTGTACC<br>GCTTTCTTCGATGAACCAGAG<br>GTGCCAAAAGAATTAAGAGAA<br>GTGGAATAA | MAIFETLFNLFINVFKALGNFASINPCTAFFDEPEVPKELREVE |
| SC32 | *agrD*-III | ATGGCTATTTTCGAAACACTT<br>TTCAACTTATTTATTAATGTT<br>TTTAAAGCACTTGGAAACTTT<br>GCGTCTATTAATCCTTGTACC<br>GCTTTCTTCGATGAACCAGAG<br>GTGCCAAAAGAATTAAGAGAA<br>GTGGAATAA | MAIFETLFNLFINVFKALGNFASINPCTAFFDEPEVPKELREVE |
| SC33 | *agrD*-III | ATGGCTATTTTCGAAACACTT<br>TTCAACTTATTTATTAATGTT<br>TTTAAAGCACTTGGAAACTTT<br>GCGTCTATTAATCCTTGTACC<br>GCTTTCTTCGATGAACCAGAG<br>GTGCCAAAAGAATTAAGAGAA<br>GTGGAATAA | MAIFETLFNLFINVFKALGNFASINPCTAFFDEPEVPKELREVE |
| SC34 | *agrD*-III | ATGGCTATTTTCGAAACACTT<br>TTCAACTTATTTATTAATGTT<br>TTTAAAGCACTTGGAAACTTT<br>GCGTCTATTAATCCTTGTACC<br>GCTTTCTTCGATGAACCAGAG<br>GTGCCAAAAGAATTAAGAGAA<br>GTGGAATAA | MAIFETLFNLFINVFKALGNFASINPCTAFFDEPEVPKELREVE |

**Table S4. *S. chromogenes agrB* Sanger sequencing**

| Isolate ID | *agr*-specificity group | Nucleotide sequence | Translated nucleotide sequence |
| --- | --- | --- | --- |
| SC01 | *agrB*-III | ATGAGATTTGTTGATACAGCCATCGAAAACTTAGCATTAAAACTTCAAAA<br>GAGACAAAATCTAGATCACATTGACTATCTAAAAGTACGATTAGGTATGC<br>AAGTGTTCGTCACAAATCTCTTTAAAGGTATCGTCATCTACGGATTGGCA<br>ATCCTTCTCCATATATTCTTATACACACTCACAGTTCACATCTCTTATTT<br>TCTTTTAAGACGTTTTTCACATGGCGCTCATGCGAAAAATTCACTATTAT<br>GCCATGTTCAAAATATTATTTTCTTTATATTAGTACCATGGCTAATAGTT<br>AAATATGACATACCATTCTCGTTTATGTTATTCTTAACTATATTAGGATG<br>GATATTTGTTTTTTGCTATGCTCCGGCTGCAACACGTAAACAACCAATTA<br>AACACTCTCGTAAACGAGCCCTTAAAATAAAGTCTTTAAGTTTGATGACG<br>CTTTATTTTATATTGTTTTTATTCGTTCCAGAGCCGTTTAACCATTTAAT<br>CGCATATGGAGCATTTTTACAATCAGCAACACTATTACCTGTATTTTTTC<br>CTAAGGAGGAGTAA | MRFVDTAIENLALKLQ<br>KRQNLDHIDYLKVRLG<br>MQVFVTNLFKGIVIYG<br>LAILLHIFLYTLTVHI<br>SYFLLRRFSHGAHAKN<br>SLLCHVQNIIFFILVP<br>WLIVKYDIPFSFMLFL<br>TILGWIFVFCYAPAAT<br>RKQPIKHSRKRALKIK<br>SLSLMTLYFILFLFVP<br>EPFNHLIAYGAFLQSA<br>TLLPVFFPKEE |
| SC02 | NA | NA | NA |
| SC03 | *agrB*-II | ATGAGATTTGTTGATACAGCCATCGAAAACTTAGCATTAAAACTTCAAAA<br>GAGACAAAATCTAGATCACATTGACTATCTAAAAGTACGATTAGGTATGC<br>AAGTGTTCGTCACGAATCTCTTTAAAGGTATCGTCACCTATGGATTGGCA<br>ATCCTTCTCCATATATTCTTATACACACTCACAGTTCATATCACTTATTT<br>TCTTTTAAGACGTTTTTCACATGGGGCTCATGCGAAAAATTCACTATTAT<br>GCCATGTTCAAAATATTATTTTCTTTATATTAGTACCATGGCTAATAGTT<br>AAATATGACATACCATTCTGGTTTATGTTATTCTTAACTATATTAGGATG<br>GATATTTGTTTTTTACTATGCTCCTGCTGCAACACGTAAACAACCGATTA<br>AACACTCTCGTAAACGAGCCCTTAAAATAAAGTCTTTAAGTTTGATGACG<br>CTTTATTTTATATTGTTTTTATTCGTTCCAGAGCCGTTTAACCATTTAAT<br>CGCATTTGGAGCATTTTTACAATCAGCAACACTATTACCTGTATTTTTTC<br>CTAAGGAGGAGTAA | MRFVDTAIENLALKLQ<br>KRQNLDHIDYLKVRLG<br>MQVFVTNLFKGIVTYG<br>LAILLHIFLYTLTVHI<br>TYFLLRRFSHGAHAKN<br>SLLCHVQNIIFFILVP<br>WLIVKYDIPFWFMLFL<br>TILGWIFVFYYAPAAT<br>RKQPIKHSRKRALKIK<br>SLSLMTLYFILFLFVP<br>EPFNHLIAFGAFLQSA<br>TLLPVFFPKEE |
| SC04 | *agrB*-II | ATGAGATTTGTTGATACAGCCATCGAAAACTTAGCATTAAAACTTCAAAA<br>GAGACAAAATCTAGATCACATTGACTATCTAAAAGTACGATTAGGTATGC<br>AAGTGTTCGTCACGAATCTCTTTAAAGGTATCGTCACCTATGGATTGGCA<br>ATCCTTCTCCATATATTCTTATACACACTCACAGTTCATATCACTTATTT<br>TCTTTTAAGACGTTTTTCACATGGGGCTCATGCGAAAAATTCACTATTAT<br>GCCATGTTCAAAATATTATTTTCTTTATATTAGTACCATGGCTAATAGTT<br>AAATATGACATACCATTCTGGTTTATGTTATTCTTAACTATATTAGGATG<br>GATATTTGTTTTTTACTATGCTCCTGCTGCAACACGTAAACAACCGATTA<br>AACACTCTCGTAAACGAGCCCTTAAAATAAAGTCTTTAAGTTTGATGACG<br>CTTTATTTTATATTGTTTTTATTCGTTCCAGAGCCGTTTAACCATTTAAT<br>CGCATTTGGAGCATTTTTACAATCAGCAACACTATTACCTGTATTTTTTC<br>CTAAGGAGGAGTAA | MRFVDTAIENLALKLQ<br>KRQNLDHIDYLKVRLG<br>MQVFVTNLFKGIVTYG<br>LAILLHIFLYTLTVHI<br>TYFLLRRFSHGAHAKN<br>SLLCHVQNIIFFILVP<br>WLIVKYDIPFWFMLFL<br>TILGWIFVFYYAPAAT<br>RKQPIKHSRKRALKIK<br>SLSLMTLYFILFLFVP<br>EPFNHLIAFGAFLQSA<br>TLLPVFFPKEE |
| SC05 | *agrB*-III | ATGAGATTTGTTGATACAGCCATCGAAAACTTAGCATTAAAACTTCAAAA<br>GAGACAAAATCTAGATCACATTGACTATCTAAAAGTACGATTAGGTATGC<br>AAGTGTTCGTCACAAATCTCTTTAAAGGTATCGTCATCTACGGATTGGCA<br>ATCCTTCTCCATATATTCTTATACACACTCACAGTTCACATCTCTTATTT<br>TCTTTTAAGACGTTTTTCACATGGCGCTCATGCGAAAAATTCACTATTAT<br>GCCATGTTCAAAATATTATTTTCTTTATATTAGTACCATGGCTAATAGTT<br>AAATATGACATACCATTCTCGTTTATGTTATTCTTAACTATATTAGGATG<br>GATATTTGTTTTTTGCTATGCTCCGGCTGCAACACGTAAACAACCAATTA<br>AACACTCTCGTAAACGAGCCCTTAAAATAAAGTCTTTAAGTTTGATGACG<br>CTTTATTTTATATTGTTTTTATTCGTTCCAGAGCCGTTTAACCATTTAAT<br>CGCATATGGAGCATTTTTACAATCAGCAACACTATTACCTGTATTTTTTC<br>CTAAGGAGGAGTAA | MRFVDTAIENLALKLQ<br>KRQNLDHIDYLKVRLG<br>MQVFVTNLFKGIVIYG<br>LAILLHIFLYTLTVHI<br>SYFLLRRFSHGAHAKN<br>SLLCHVQNIIFFILVP<br>WLIVKYDIPFSFMLFL<br>TILGWIFVFCYAPAAT<br>RKQPIKHSRKRALKIK<br>SLSLMTLYFILFLFVP<br>EPFNHLIAYGAFLQSA<br>TLLPVFFPKEE |
| SC06 | *agrB*-II | ATGAGATTTGTTGATACAGCCATCGAAAACTTAGCATTAAAACTTCAAAA<br>GAGACAAAATCTAGATCACATTGACTATCTAAAAGTACGATTAGGTATGC<br>AAGTGTTCGTCACGAATCTCTTTAAAGGTATCGTCACCTATGGATTGGCA<br>ATCCTTCTCCATATATTCTTATACACACTCACAGTTCATATCACTTATTT<br>TCTTTTAAGACGTTTTTCACATGGGGCTCATGCGAAAAATTCACTATTAT<br>GCCATGTTCAAAATATTATTTTCTTTATATTAGTACCATGGCTAATAGTT<br>AAATATGACATACCATTCTGGTTTATGTTATTCTTAACTATATTAGGATG<br>GATATTTGTTTTTTACTATGCTCCTGCTGCAACACGTAAACAACCGATTA | MRFVDTAIENLALKLQ<br>KRQNLDHIDYLKVRLG<br>MQVFVTNLFKGIVTYG<br>LAILLHIFLYTLTVHI<br>TYFLLRRFSHGAHAKN<br>SLLCHVQNIIFFILVP<br>WLIVKYDIPFWFMLFL<br>TILGWIFVFYYAPAAT |

| | | | |
|---|---|---|---|
| | | AACACTCTCGTAAACGAGCCCTTAAAATAAAGTCTTTAAGTTTGATGACG<br>CTTTATTTTATATTGTTTTTATTCGTTCCAGAGCCGTTTAACCATTTAAT<br>CGCATTTGGAGCATTTTTACAATCAGCAACACTATTACCTGTATTTTTTC<br>CTAAGGAGGAGTAA | RKQPIKHSRKRALKIK<br>SLSLMTLYFILFLFVP<br>EPFNHLIAFGAFLQSA<br>TLLPVFFPKEE |
| SC07 | *agrB*-II | ATGAGATTTGTTGATACAGCCATCGAAAACTTAGCATTAAAACTTCAAAA<br>GAGACAAAATCTAGATCACATTGACTATCTAAAAGTACGATTAGGTATGC<br>AAGTGTTCGTCACGAATCTCTTTAAAGGTATCGTCACCTATGGATTGGCA<br>ATCCTTCTCCATATATTCTTATACACACTCACAGTTCATATCACTTATTT<br>TCTTTTAAGACGTTTTTCACATGGGGCTCATGCGAAAAATTCACTATTAT<br>GCCATGTTCAAAATATTATTTTCTTTATATTAGTACCATGGCTAATAGTT<br>AAATATGACATACCATTCTGGTTTATGTTATTCTTAACTATATTAGGATG<br>GATATTTGTTTTTTACTATGCTCCTGCTGCAACACGTAAACAACCGATTA<br>AACACTCTCGTAAACGAGCCCTTAAAATAAAGTCTTTAAGTTTGATGACG<br>CTTTATTTTATATTGTTTTTATTCGTTCCAGAGCCGTTTAACCATTTAAT<br>CGCATTTGGAGCATTTTTACAATCAGCAACACTATTACCTGTATTTTTTC<br>CTAAGGAGGAGTAA | MRFVDTAIENLALKLQ<br>KRQNLDHIDYLKVRLG<br>MQVFVTNLFKGIVTYG<br>LAILLHIFLYTLTVHI<br>TYFLLRRFSHGAHAKN<br>SLLCHVQNIIFFILVP<br>WLIVKYDIPFWFMLFL<br>TILGWIFVFYYAPAAT<br>RKQPIKHSRKRALKIK<br>SLSLMTLYFILFLFVP<br>EPFNHLIAFGAFLQSA<br>TLLPVFFPKEE |
| SC08 | *agrB*-II | ATGAGATTTGTTGATACAGCCATCGAAAACTTAGCATTAAAACTTCAAAA<br>GAGACAAAATCTAGATCACATTGACTATCTAAAAGTACGATTAGGTATGC<br>AAGTGTTCGTCACGAATCTCTTTAAAGGTATCGTCACCTATGGATTGGCA<br>ATCCTTCTCCATATATTCTTATACACACTCACAGTTCATATCACTTATTT<br>TCTTTTAAGACGTTTTTCACATGGGGCTCATGCGAAAAATTCACTATTAT<br>GCCATGTTCAAAATATTATTTTCTTTATATTAGTACCATGGCTAATAGTT<br>AAATATGACATACCATTCTGGTTTATGTTATTCTTAACTATATTAGGATG<br>GATATTTGTTTTTTACTATGCTCCTGCTGCAACACGTAAACAACCGATTA<br>AACACTCTCGTAAACGAGCCCTTAAAATAAAGTCTTTAAGTTTGATGACG<br>CTTTATTTTATATTGTTTTTATTCGTTCCAGAGCCGTTTAACCATTTAAT<br>CGCATTTGGAGCATTTTTACAATCAGCAACACTATTACCTGTATTTTTTC<br>CTAAGGAGGAGTAA | MRFVDTAIENLALKLQ<br>KRQNLDHIDYLKVRLG<br>MQVFVTNLFKGIVTYG<br>LAILLHIFLYTLTVHI<br>TYFLLRRFSHGAHAKN<br>SLLCHVQNIIFFILVP<br>WLIVKYDIPFWFMLFL<br>TILGWIFVFYYAPAAT<br>RKQPIKHSRKRALKIK<br>SLSLMTLYFILFLFVP<br>EPFNHLIAFGAFLQSA<br>TLLPVFFPKEE |
| SC09 | *agrB*-II | ATGAGATTTGTTGATACAGCCATCGAAAACTTAGCATTAAAACTTCAAAA<br>GAGACAAAATCTAGATCACATTGACTATCTAAAAGTACGATTAGGTATGC<br>AAGTGTTCGTCACGAATCTCTTTAAAGGTATCGTCACCTATGGATTGGCA<br>ATCCTTCTCCATATATTCTTATACACACTCACAGTTCATATCACTTATTT<br>TCTTTTAAGACGTTTTTCACATGGGGCTCATGCGAAAAATTCACTATTAT<br>GCCATGTTCAAAATATTATTTTCTTTATATTAGTACCATGGCTAATAGTT<br>AAATATGACATACCATTCTGGTTTATGTTATTCTTAACTATATTAGGATG<br>GATATTTGTTTTTTACTATGCTCCTGCTGCAACACGTAAACAACCGATTA<br>AACACTCTCGTAAACGAGCCCTTAAAATAAAGTCTTTAAGTTTGATGACG<br>CTTTATTTTATATTGTTTTTATTCGTTCCAGAGCCGTTTAACCATTTAAT<br>CGCATTTGGAGCATTTTTACAATCAGCAACACTATTACCTGTATTTTTTC<br>CTAAGGAGGAGTAA | MRFVDTAIENLALKLQ<br>KRQNLDHIDYLKVRLG<br>MQVFVTNLFKGIVTYG<br>LAILLHIFLYTLTVHI<br>TYFLLRRFSHGAHAKN<br>SLLCHVQNIIFFILVP<br>WLIVKYDIPFWFMLFL<br>TILGWIFVFYYAPAAT<br>RKQPIKHSRKRALKIK<br>SLSLMTLYFILFLFVP<br>EPFNHLIAFGAFLQSA<br>TLLPVFFPKEE |
| SC10 | *agrB*-III | ATGAGATTTGTTGATACAGCCATCGAAAACTTAGCATTAAAACTTCAAAA<br>GAGACAAAATCTAGATCACATTGACTATCTAAAAGTACGATTAGGTATGC<br>AAGTGTTCGTCACAAATCTCTTTAAAGGTATCGTCATCTACGGATTGGCA<br>ATCCTTCTCCATATATTCTTATACACACTCACAGTTCACATCTCTTATTT<br>TCTTTTAAGACGTTTTTCACATGGCGCTCATGCGAAAAATTCACTATTAT<br>GCCATGTTCAAAATATTATTTTCTTTATATTAGTACCATGGCTAATAGTT<br>AAATATGACATACCATTCTCGTTTATGTTATTCTTAACTATATTAGGATG<br>GATATTTGTTTTTTGCTATGCTCCGGCTGCAACACGTAAACAACCAATTA<br>AACACTCTCGTAAACGAGCCCTTAAAATAAAGTCTTTAAGTTTGATGACG<br>CTTTATTTTATATTGTTTTTATTCGTTCCAGAGCCGTTTAACCATTTAAT<br>CGCATATGGAGCATTTTTACAATCAGCAACACTATTACCTGTATTTTTTC<br>CTAAGGAGGAGTAA | MRFVDTAIENLALKLQ<br>KRQNLDHIDYLKVRLG<br>MQVFVTNLFKGIVIYG<br>LAILLHIFLYTLTVHI<br>SYFLLRRFSHGAHAKN<br>SLLCHVQNIIFFILVP<br>WLIVKYDIPFSFMLFL<br>TILGWIFVFCYAPAAT<br>RKQPIKHSRKRALKIK<br>SLSLMTLYFILFLFVP<br>EPFNHLIAYGAFLQSA<br>TLLPVFFPKEE |
| SC11 | *agrB*-III | ATGAGATTTGTTGATACAGCCATCGAAAACTTAGCATTAAAACTTCAAAA<br>GAGACAAAATCTAGATCACATTGACTATCTAAAAGTACGATTAGGTATGC<br>AAGTGTTCGTCACAAATCTCTTTAAAGGTATCGTCATCTACGGATTGGCA<br>ATCCTTCTCCATATATTCTTATACACACTCACAGTTCACATCTCTTATTT<br>TCTTTTAAGACGTTTTTCACATGGCGCTCATGCGAAAAATTCACTATTAT<br>GCCATGTTCAAAATATTATTTTCTTTATATTAGTACCATGGCTAATAGTT<br>AAATATGACATACCATTCTCGTTTATGTTATTCTTAACTATATTAGGATG<br>GATATTTGTTTTTTGCTATGCTCCGGCTGCAACACGTAAACAACCAATTA<br>AACACTCTCGTAAACGAGCCCTTAAAATAAAGTCTTTAAGTTTGATGACG | MRFVDTAIENLALKLQ<br>KRQNLDHIDYLKVRLG<br>MQVFVTNLFKGIVIYG<br>LAILLHIFLYTLTVHI<br>SYFLLRRFSHGAHAKN<br>SLLCHVQNIIFFILVP<br>WLIVKYDIPFSFMLFL<br>TILGWIFVFCYAPAAT<br>RKQPIKHSRKRALKIK |

| | | | |
|---|---|---|---|
| | | CTTTATTTTATATTGTTTTTATTCGTTCCAGAGCCGTTTAACCATTTAAT<br>CGCATATGGAGCATTTTTACAATCAGCAACACTATTACCTGTATTTTTTC<br>CTAAGGAGGAGTAA | SLSLMTLYFILFLFVP<br>EPFNHLIAYGAFLQSA<br>TLLPVFFPKEE |
| SC12 | *agrB*-III | ATGAGATTTGTTGATACAGCCATCGAAAACTTAGCATTAAAACTTCAAAA<br>GAGACAAAATCTAGATCACATTGACTATCTAAAAGTACGATTAGGTATGC<br>AAGTGTTCGTCACAAATCTCTTTAAAGGTATCGTCATCTACGGATTGGCA<br>ATCCTTCTCCATATATTCTTATACACACTCACAGTTCACATCTCTTATTT<br>TCTTTTAAGACGTTTTTCACATGGCGCTCATGCGAAAAATTCACTATTAT<br>GCCATGTTCAAAATATTATTTTCTTTATATTAGTACCATGGCTAATAGTT<br>AAATATGACATACCATTCTCGTTTATGTTATTCTTAACTATATTAGGATG<br>GATATTTGTTTTTTGCTATGCTCCGGCTGCAACACGTAAACAACCAATTA<br>AACACTCTCGTAAACGAGCCCTTAAAATAAAGTCTTTAAGTTTGATGACG<br>CTTTATTTTATATTGTTTTTATTCGTTCCAGAGCCGTTTAACCATTTAAT<br>CGCATATGGAGCATTTTTACAATCAGCAACACTATTACCTGTATTTTTTC<br>CTAAGGAGGAGTAA | MRFVDTAIENLALKLQ<br>KRQNLDHIDYLKVRLG<br>MQVFVTNLFKGIVIYG<br>LAILLHIFLYTLTVHI<br>SYFLLRRFSHGAHAKN<br>SLLCHVQNIIFFILVP<br>WLIVKYDIPFSFMLFL<br>TILGWIFVFCYAPAAT<br>RKQPIKHSRKRALKIK<br>SLSLMTLYFILFLFVP<br>EPFNHLIAYGAFLQSA<br>TLLPVFFPKEE |
| SC13 | *agrB*-III | ATGAGATTTGTTGATACAGCCATCGAAAACTTAGCATTAAAACTTCAAAA<br>GAGACAAAATCTAGATCACATTGACTATCTAAAAGTACGATTAGGTATGC<br>AAGTGTTCGTCACAAATCTCTTTAAAGGTATCGTCATCTACGGATTGGCA<br>ATCCTTCTCCATATATTCTTATACACACTCACAGTTCACATCTCTTATTT<br>TCTTTTAAGACGTTTTTCACATGGCGCTCATGCGAAAAATTCACTATTAT<br>GCCATGTTCAAAATATTATTTTCTTTATATTAGTACCATGGCTAATAGTT<br>AAATATGACATACCATTCTCGTTTATGTTATTCTTAACTATATTAGGATG<br>GATATTTGTTTTTTGCTATGCTCCGGCTGCAACACGTAAACAACCAATTA<br>AACACTCTCGTAAACGAGCCCTTAAAATAAAGTCTTTAAGTTTGATGACG<br>CTTTATTTTATATTGTTTTTATTCGTTCCAGAGCCGTTTAACCATTTAAT<br>CGCATATGGAGCATTTTTACAATCAGCAACACTATTACCTGTATTTTTTC<br>CTAAGGAGGAGTAA | MRFVDTAIENLALKLQ<br>KRQNLDHIDYLKVRLG<br>MQVFVTNLFKGIVIYG<br>LAILLHIFLYTLTVHI<br>SYFLLRRFSHGAHAKN<br>SLLCHVQNIIFFILVP<br>WLIVKYDIPFSFMLFL<br>TILGWIFVFCYAPAAT<br>RKQPIKHSRKRALKIK<br>SLSLMTLYFILFLFVP<br>EPFNHLIAYGAFLQSA<br>TLLPVFFPKEE |
| SC14 | *agrB*-II | ATGAGATTTGTTGATACAGCCATCGAAAACTTAGCATTAAAACTTCAAAA<br>GAGACAAAATCTAGATCACATTGACTATCTAAAAGTACGATTAGGTATGC<br>AAGTGTTCGTCACGAATCTCTTTAAAGGTATCGTCACCTATGGATTGGCA<br>ATCCTTCTCCATATATTCTTATACACACTCACAGTTCATATCACTTATTT<br>TCTTTTAAGACGTTTTTCACATGGGGCTCATGCGAAAAATTCACTATTAT<br>GCCATGTTCAAAATATTATTTTCTTTATATTAGTACCATGGCTAATAGTT<br>AAATATGACATACCATTCTGGTTTATGTTATTCTTAATTATACTAGGATG<br>GATATTTGTTTTTTACTATGCTCCTGCTGCAACACGTAAACAACCGATTA<br>AACACTCTCGTAAACGAGCCCTTAAAATAAAGTCTTTAAGTTTGATGACG<br>CTTTATTTTATATTGTTTTTATTCGTTCCAGAGCCGTTTAACCATTTAAT<br>CGCATTTGGAGCATTTTTACAATCATCAACACTATTACCTGTATTTTTTC<br>CTAAGGAGGAGTAA | MRFVDTAIENLALKLQ<br>KRQNLDHIDYLKVRLG<br>MQVFVTNLFKGIVTYG<br>LAILLHIFLYTLTVHI<br>TYFLLRRFSHGAHAKN<br>SLLCHVQNIIFFILVP<br>WLIVKYDIPFWFMLFL<br>IILGWIFVFYYAPAAT<br>RKQPIKHSRKRALKIK<br>SLSLMTLYFILFLFVP<br>EPFNHLIAFGAFLQSS<br>TLLPVFFPKEE |
| SC15 | *agrB*-III | ATGAGATTTGTTGATACAGCCATCGAAAACTTAGCATTAAAACTTCAAAA<br>GAGACAAAATCTAGATCACATTGACTATCTAAAAGTACGATTAGGTATGC<br>AAGTGTTCGTCACAAATCTCTTTAAAGGTATCGTCATCTACGGATTGGCA<br>ATCCTTCTCCATATATTCTTATACACACTCACAGTTCACATCTCTTATTT<br>TCTTTTAAGACGTTTTTCACATGGCGCTCATGCGAAAAATTCACTATTAT<br>GCCATGTTCAAAATATTATTTTCTTTATATTAGTACCATGGCTAATAGTT<br>AAATATGACATACCATTCTCGTTTATGTTATTCTTAACTATATTAGGATG<br>GATATTTGTTTTTTGCTATGCTCCGGCTGCAACACGTAAACAACCAATTA<br>AACACTCTCGTAAACGAGCCCTTAAAATAAAGTCTTTAAGTTTGATGACG<br>CTTTATTTTATATTGTTTTTATTCGTTCCAGAGCCGTTTAACCATTTAAT<br>CGCATATGGAGCATTTTTACAATCAGCAACACTATTACCTGTATTTTTTC<br>CTAAGGAGGAGTAA | MRFVDTAIENLALKLQ<br>KRQNLDHIDYLKVRLG<br>MQVFVTNLFKGIVIYG<br>LAILLHIFLYTLTVHI<br>SYFLLRRFSHGAHAKN<br>SLLCHVQNIIFFILVP<br>WLIVKYDIPFSFMLFL<br>TILGWIFVFCYAPAAT<br>RKQPIKHSRKRALKIK<br>SLSLMTLYFILFLFVP<br>EPFNHLIAYGAFLQSA<br>TLLPVFFPKEE |
| SC16 | *agrB*-III | ATGAGATTTGTTGATACAGCCATCGAAAACTTAGCATTAAAACTTCAAAA<br>GAGACAAAATCTAGATCACATTGACTATCTAAAAGTACGATTAGGAATGC<br>AAGTGTTCGTCACAAATCTCTTTAAAGGTATCGTCATCTACGGATTGGCA<br>ATCCTTCTCCATATATTCTTATACACACTCACAGTTCACATCTCTTATTT<br>TCTTTTAAGACGTTTTTCACATGGCGCTCATGCGAAAAATTCACTATTAT<br>GCCATGTTCAAAATATTATTTTCTTTATATTAGTACCATGGCTAATAGTT<br>AAATATGACATACCATTCTCGTTTATGTTATTCTTAACTATATTAGGATG<br>GATATTTGTTTTTTGCTATGCTCCGGCTGCAACACGTAAACAACCAATTA<br>AACACTCTCGTAAACGAGCCCTTAAAATAAAGTCTTTAAGTTTGATGACG<br>CTTTATTTTATATTGTTTTTATTCGTTCCAGAGCCGTTTAACCATTTAAT | MRFVDTAIENLALKLQ<br>KRQNLDHIDYLKVRLG<br>MQVFVTNLFKGIVIYG<br>LAILLHIFLYTLTVHI<br>SYFLLRRFSHGAHAKN<br>SLLCHVQNIIFFILVP<br>WLIVKYDIPFSFMLFL<br>TILGWIFVFCYAPAAT<br>RKQPIKHSRKRALKIK<br>SLSLMTLYFILFLFVP |

| | | | |
|---|---|---|---|
| | | CGCATATGGAGCATTTTTACAATCAGCAACACTATTACCTGTATTTTTTC<br>CTAAGGAGGAGTAA | EPFNHLIAYGAFLQSA<br>TLLPVFFPKEE |
| SC17 | *agrB*-III | ATGAGATTTGTTGATACAGCCATCGAAAACTTAGCATTAAAACTTCAAAA<br>GAGACAAAATCTAGATCACATTGACTATCTAAAAGTACGATTAGGTATGC<br>AAGTGTTCGTCACAAATCTCTTTAAAGGTATCGTCATCTACGGATTGGCA<br>ATCCTTCTCCATATATTCTTATACACACTCACAGTTCACATCTCTTATTT<br>TCTTTTAAGACGTTTTTCACATGGCGCTCATGCGAAAAATTCACTATTAT<br>GCCATGTTCAAAATATTATTTTCTTTATATTAGTACCATGGCTAATAGTT<br>AAATATGACATACCATTCTCGTTTATGTTATTCTTAACTATATTAGGATG<br>GATATTTGTTTTTTGCTATGCTCCGGCTGCAACACGTAAACAACCAATTA<br>AACACTCTCGTAAACGAGCCCTTAAAATAAAGTCTTTAAGTTTGATGACG<br>CTTTATTTTATATTGTTTTTATTCGTTCCAGAGCCGTTTAACCATTTAAT<br>CGCATATGGAGCATTTTTACAATCAGCAACACTATTACCTGTATTTTTTC<br>CTAAGGAGGAGTAA | MRFVDTAIENLALKLQ<br>KRQNLDHIDYLKVRLG<br>MQVFVTNLFKGIVIYG<br>LAILLHIFLYTLTVHI<br>SYFLLRRFSHGAHAKN<br>SLLCHVQNIIFFILVP<br>WLIVKYDIPFSFMLFL<br>TILGWIFVFCYAPAAT<br>RKQPIKHSRKRALKIK<br>SLSLMTLYFILFLFVP<br>EPFNHLIAYGAFLQSA<br>TLLPVFFPKEE |
| SC18 | *agrB*-III | ATGAGATTTGTTGATACAGCCATCGAAAACTTAGCATTAAAACTTCAAAA<br>GAGACAAAATCTAGATCACATTGACTATCTAAAAGTACGATTAGGTATGC<br>AAGTGTTCGTCACAAATCTCTTTAAAGGTATCGTCATCTACGGATTGGCA<br>ATCCTTCTCCATATATTCTTATACACACTCACAGTTCACATCTCTTATTT<br>TCTTTTAAGACGTTTTTCACATGGCGCTCATGCGAAAAATTCACTATTAT<br>GCCATGTTCAAAATATTATTTTCTTTATATTAGTACCATGGCTAATAGTT<br>AAATATGACATACCATTCTCGTTTATGTTATTCTTAACTATATTAGGATG<br>GATATTTGTTTTTTGCTATGCTCCGGCTGCAACACGTAAACAACCAATTA<br>AACACTCTCGTAAACGAGCCCTTAAAATAAAGTCTTTAAGTTTGATGACG<br>CTTTATTTTATATTGTTTTTATTCGTTCCAGAGCCGTTTAACCATTTAAT<br>CGCATATGGAGCATTTTTACAATCAGCAACACTATTACCTGTATTTTTTC<br>CTAAGGAGGAGTAA | MRFVDTAIENLALKLQ<br>KRQNLDHIDYLKVRLG<br>MQVFVTNLFKGIVIYG<br>LAILLHIFLYTLTVHI<br>SYFLLRRFSHGAHAKN<br>SLLCHVQNIIFFILVP<br>WLIVKYDIPFSFMLFL<br>TILGWIFVFCYAPAAT<br>RKQPIKHSRKRALKIK<br>SLSLMTLYFILFLFVP<br>EPFNHLIAYGAFLQSA<br>TLLPVFFPKEE |
| SC19 | *agrB*-III | ATGAGATTTGTTGATACAGCCATCGAAAACTTAGCATTAAAACTTCAAAA<br>GAGACAAAATCTAGATCACATTGACTATCTAAAAGTACGATTAGGTATGC<br>AAGTGTTCGTCACAAATCTCTTTAAAGGTATCGTCATCTACGGATTGGCA<br>ATCCTTCTCCATATATTCTTATACACACTCACAGTTCACATCTCTTATTT<br>TCTTTTAAGACGTTTTTCACATGGCGCTCATGCGAAAAATTCACTATTAT<br>GCCATGTTCAAAATATTATTTTCTTTATATTAGTACCATGGCTAATAGTT<br>AAATATGACATACCATTCTCGTTTATGTTATTCTTAACTATATTAGGATG<br>GATATTTGTTTTTTGCTATGCTCCGGCTGCAACACGTAAACAACCAATTA<br>AACACTCTCGTAAACGAGCCCTTAAAATAAAGTCTTTAAGTTTGATGACG<br>CTTTATTTTATATTGTTTTTATTCGTTCCAGAGCCGTTTAACCATTTAAT<br>CGCATATGGAGCATTTTTACAATCAGCAACACTATTACCTGTATTTTTTC<br>CTAAGGAGGAGTAA | MRFVDTAIENLALKLQ<br>KRQNLDHIDYLKVRLG<br>MQVFVTNLFKGIVIYG<br>LAILLHIFLYTLTVHI<br>SYFLLRRFSHGAHAKN<br>SLLCHVQNIIFFILVP<br>WLIVKYDIPFSFMLFL<br>TILGWIFVFCYAPAAT<br>RKQPIKHSRKRALKIK<br>SLSLMTLYFILFLFVP<br>EPFNHLIAYGAFLQSA<br>TLLPVFFPKEE |
| SC20 | *agrB*-III | ATGAGATTTGTTGATACAGCCATCGAAAACTTAGCATTAAAACTTCAAAA<br>GAGACAAAATCTAGATCACATTGACTATCTAAAAGTACGATTAGGTATGC<br>AAGTGTTCGTCACAAATCTCTTTAAAGGTATCGTCATCTACGGATTGGCA<br>ATCCTTCTCCATATATTCTTATACACACTCACAGTTCACATCTCTTATTT<br>TCTTTTAAGACGTTTTTCACATGGCGCTCATGCGAAAAATTCACTATTAT<br>GCCATGTTCAAAATATTATTTTCTTTATATTAGTACCATGGCTAATAGTT<br>AAATATGACATACCATTCTCGTTTATGTTATTCTTAACTATATTAGGATG<br>GATATTTGTTTTTTGCTATGCTCCGGCTGCAACACGTAAACAACCAATTA<br>AACACTCTCGTAAACGAGCCCTTAAAATAAAGTCTTTAAGTTTGATGACG<br>CTTTATTTTATATTGTTTTTATTCGTTCCAGAGCCGTTTAACCATTTAAT<br>CGCATATGGAGCATTTTTACAATCAGCAACACTATTACCTGTATTTTTTC<br>CTAAGGAGGAGTAA | MRFVDTAIENLALKLQ<br>KRQNLDHIDYLKVRLG<br>MQVFVTNLFKGIVIYG<br>LAILLHIFLYTLTVHI<br>SYFLLRRFSHGAHAKN<br>SLLCHVQNIIFFILVP<br>WLIVKYDIPFSFMLFL<br>TILGWIFVFCYAPAAT<br>RKQPIKHSRKRALKIK<br>SLSLMTLYFILFLFVP<br>EPFNHLIAYGAFLQSA<br>TLLPVFFPKEE |
| SC21 | *agrB*-III | ATGAGATTTGTTGATACAGCCATCGAAAACTTAGCATTAAAACTTCAAAA<br>GAGACAAAATCTAGATCACATTGACTATCTAAAAGTACGATTAGGTATGC<br>AAGTGTTCGTCACAAATCTCTTTAAAGGTATCGTCATCTACGGATTGGCA<br>ATCCTTCTCCATATATTCTTATACACACTCACAGTTCACATCTCTTATTT<br>TCTTTTAAGACGTTTTTCACATGGCGCTCATGCGAAAAATTCACTATTAT<br>GCCATGTTCAAAATATTATTTTCTTTATATTAGTACCATGGCTAATAGTT<br>AAATATGACATACCATTCTCGTTTATGTTATTCTTAACTATATTAGGATG<br>GATATTTGTTTTTTGCTATGCTCCGGCTGCAACACGTAAACAACCAATTA<br>AACACTCTCGTAAACGAGCCCTTAAAATAAAGTCTTTAAGTTTGATGACG<br>CTTTATTTTATATTGTTTTTATTCGTTCCAGAGCCGTTTAACCATTTAAT | MRFVDTAIENLALKLQ<br>KRQNLDHIDYLKVRLG<br>MQVFVTNLFKGIVIYG<br>LAILLHIFLYTLTVHI<br>SYFLLRRFSHGAHAKN<br>SLLCHVQNIIFFILVP<br>WLIVKYDIPFSFMLFL<br>TILGWIFVFCYAPAAT<br>RKQPIKHSRKRALKIK<br>SLSLMTLYFILFLFVP |

| | | | |
|---|---|---|---|
| | | CGCATATGGAGCATTTTTACAATCAGCAACACTATTACCTGTATTTTTTC<br>CTAAGGAGGAGTAA | EPFNHLIAYGAFLQSA<br>TLLPVFFPKEE |
| SC22 | *agrB*-II | ATGAGATTTGTTGATACAGCCATCGAAAACTTAGCATTAAAACTTCAAAA<br>GAGACAAAATCTAGATCACATTGACTATCTAAAAGTACGATTAGGTATGC<br>AAGTGTTCGTCACGAATCTCTTTAAAGGTATCGTCACCTATGGATTGGCA<br>ATCCTTCTCCATATATTCTTATACACACTCACAGTTCATATCACTTATTT<br>TCTTTTAAGACGTTTTTCACATGGGGCTCATGCGAAAAATTCACTATTAT<br>GCCATGTTCAAAATATTATTTTCTTTATATTAGTACCATGGCTAATAGTT<br>AAATATGACATACCATTCTGGTTTATGTTATTCTTAACTATATTAGGATG<br>GATATTTGTTTTTTACTATGCTCCTGCTGCAACACGTAAACAACCGATTA<br>AACACTCTCGTAAACGAGCCCTTAAAATAAAGTCTTTAAGTTTGATGACG<br>CTTTATTTTATATTGTTTTTATTCGTTCCAGAGCCGTTTAACCATTTAAT<br>CGCATTTGGAGCATTTTTACAATCAGCAACACTATTACCTGTATTTTTTC<br>CTAAGGAGGAGTAA | MRFVDTAIENLALKLQ<br>KRQNLDHIDYLKVRLG<br>MQVFVTNLFKGIVTYG<br>LAILLHIFLYTLTVHI<br>TYFLLRRFSHGAHAKN<br>SLLCHVQNIIFFILVP<br>WLIVKYDIPFWFMLFL<br>TILGWIFVFYYAPAAT<br>RKQPIKHSRKRALKIK<br>SLSLMTLYFILFLFVP<br>EPFNHLIAFGAFLQSA<br>TLLPVFFPKEE |
| SC23 | *agrB*-II | ATGAGATTTGTTGATACAGCCATCGAAAACTTAGCATTAAAACTTCAAAA<br>GAGACAAAATCTAGATCACATTGACTATCTAAAAGTACGATTAGGTATGC<br>AAGTGTTCGTCACGAATCTCTTTAAAGGTATCGTCACCTATGGATTGGCA<br>ATCCTTCTCCATATATTCTTATACACACTCACAGTTCATATCACTTATTT<br>TCTTTTAAGACGTTTTTCACATGGGGCTCATGCGAAAAATTCACTATTAT<br>GCCATGTTCAAAATATTATTTTCTTTATATTAGTACCATGGCTAATAGTT<br>AAATATGACATACCATTCTGGTTTATGTTATTCTTAATTATACTAGGATG<br>GATATTTGTTTTTTACTATGCTCCTGCTGCAACACGTAAACAACCGATTA<br>AACACTCTCGTAAACGAGCCCTTAAAATAAAGTCTTTAAGTTTGATGACG<br>CTTTATTTTATATTGTTTTTATTCGTTCCAGAGCCGTTTAACCATTTAAT<br>CGCATTTGGAGCATTTTTACAATCATCAACACTATTACCTGTATTTTTTC<br>CTAAGGAGGAGTAA | MRFVDTAIENLALKLQ<br>KRQNLDHIDYLKVRLG<br>MQVFVTNLFKGIVTYG<br>LAILLHIFLYTLTVHI<br>TYFLLRRFSHGAHAKN<br>SLLCHVQNIIFFILVP<br>WLIVKYDIPFWFMLFL<br>IILGWIFVFYYAPAAT<br>RKQPIKHSRKRALKIK<br>SLSLMTLYFILFLFVP<br>EPFNHLIAFGAFLQSS<br>TLLPVFFPKEE |
| SC24 | *agrB*-III | ATGAGATTTGTTGATACAGCCATCGAAAACTTAGCATTAAAACTTCAAAA<br>GAGACAAAATCTAGATCACATTGACTATCTAAAAGTACGATTAGGTATGC<br>AAGTGTTCGTCACAAATCTCTTTAAAGGTATCGTCATCTACGGATTGGCA<br>ATCCTTCTCCATATATTCTTATACACACTCACAGTTCACATCTCTTATTT<br>TCTTTTAAGACGTTTTTCACATGGCGCTCATGCGAAAAATTCACTATTAT<br>GCCATGTTCAAAATATTATTTTCTTTATATTAGTACCATGGCTAATAGTT<br>AAATATGACATACCATTCTCGTTTATGTTATTCTTAACTATATTAGGATG<br>GATATTTGTTTTTTGCTATGCTCCGGCTGCAACACGTAAACAACCAATTA<br>AACACTCTCGTAAACGAGCCCTTAAAATAAAGTCTTTAAGTTTGATGACG<br>CTTTATTTTATATTGTTTTTATTCGTTCCAGAGCCGTTTAACCATTTAAT<br>CGCATATGGAGCATTTTTACAATCAGCAACACTATTACCTGTATTTTTTC<br>CTAAGGAGGAGTAA | MRFVDTAIENLALKLQ<br>KRQNLDHIDYLKVRLG<br>MQVFVTNLFKGIVIYG<br>LAILLHIFLYTLTVHI<br>SYFLLRRFSHGAHAKN<br>SLLCHVQNIIFFILVP<br>WLIVKYDIPFSFMLFL<br>TILGWIFVFCYAPAAT<br>RKQPIKHSRKRALKIK<br>SLSLMTLYFILFLFVP<br>EPFNHLIAYGAFLQSA<br>TLLPVFFPKEE |
| SC25 | *agrB*-III<br><br>(Partial sequence;<br>lacking 17<br>C-terminal<br>amino acids) | ATGAGATTTGTTGATACAGCCATCGAAAACTTAGCATTAAAACTTCAAAA<br>GAGACAAAATCTAGATCACATTGACTATCTAAAAGTACGATTAGGTATGC<br>AAGTGTTCGTCACAAATCTCTTTAAAGGTATCGTCATCTACGGATTGGCA<br>ATCCTTCTCCATATATTCTTATACACACTCACAGTTCACATCTCTTATTT<br>TCTTTTAAGACGTTTTTCACATGGCGCTCATGCGAAAAATTCACTATTAT<br>GCCATGTTCAAAATATTATTTTCTTTATATTAGTACCATGGCTAATAGTT<br>AAATATGACATACCATTCTCGTTTATGTTATTCTTAACTATATTAGGATG<br>GATATTTGTTTTTTGCTATGCTCCGGCTGCAACACGTAAACAACCAATTA<br>AACACTCTCGTAAACGAGCCCTTAAAATAAAGTCTTTAAGTTTGATGACG<br>CTTTATTTTATATTGTTTTTATTCGTTCCAGAGCCGTTTAACCATTTAAT<br>CGCATATGGA | MRFVDTAIENLALKLQ<br>KRQNLDHIDYLKVRLG<br>MQVFVTNLFKGIVIYG<br>LAILLHIFLYTLTVHI<br>SYFLLRRFSHGAHAKN<br>SLLCHVQNIIFFILVP<br>WLIVKYDIPFSFMLFL<br>TILGWIFVFCYAPAAT<br>RKQPIKHSRKRALKIK<br>SLSLMTLYFILFLFVP<br>EPFNHLIAYG |
| SC26 | *agrB*-III | ATGAGATTTGTTGATACAGCCATCGAAAACTTAGCATTAAAACTTCAAAA<br>GAGACAAAATCTAGATCACATTGACTATCTAAAAGTACGATTAGGTATGC<br>AAGTGTTCGTCACAAATCTCTTTAAAGGTATCGTCATCTACGGATTGGCA<br>ATCCTTCTCCATATATTCTTATACACACTCACAGTTCACATCTCTTATTT<br>TCTTTTAAGACGTTTTTCACATGGCGCTCATGCGAAAAATTCACTATTAT<br>GCCATGTTCAAAATATTATTTTCTTTATATTAGTACCATGGCTAATAGTT<br>AAATATGACATACCATTCTCGTTTATGTTATTCTTAACTATATTAGGATG<br>GATATTTGTTTTTTGCTATGCTCCGGCTGCAACACGTAAACAACCAATTA<br>AACACTCTCGTAAACGAGCCCTTAAAATAAAGTCTTTAAGTTTGATGACG<br>CTTTATTTTATATTGTTTTTATTCGTTCCAGAGCCGTTTAACCATTTAAT<br>CGCATATGGAGCATTTTTACAATCAGCAACACTATTACCTGTATTTTTTC<br>CTAAGGAGGAGTAA | MRFVDTAIENLALKLQ<br>KRQNLDHIDYLKVRLG<br>MQVFVTNLFKGIVIYG<br>LAILLHIFLYTLTVHI<br>SYFLLRRFSHGAHAKN<br>SLLCHVQNIIFFILVP<br>WLIVKYDIPFSFMLFL<br>TILGWIFVFCYAPAAT<br>RKQPIKHSRKRALKIK<br>SLSLMTLYFILFLFVP<br>EPFNHLIAYGAFLQSA<br>TLLPVFFPKEE |

| | | | |
|---|---|---|---|
| SC27 | *agrB*-II | ATGAGATTTGTTGATACAGCCATCGAAAACTTAGCATTAAAACTTCAAAA<br>GAGAGAAAATCTAGATCACATTGACTATCTAAAAGTACGATTAGGTATGC<br>AAGTGTTCGTCACGAATCTCTTTAAAGGTATCGTCACCTATGGATTGGCA<br>ATCCTTCTCCATATATTCTTATACACACTCACAGTTCATATCACTTATTT<br>TCTTTTAAGACGTTTTTCACATGGGGCTCATGCGAAAAATTCACTATTAT<br>GCCATGTTCAAAATATTATTTTCTTTATATTAGTACCATGGCTAATAGTT<br>AAATATGACATACCATTCTGGTTTATGTTATTCTTAACTATATTAGGATG<br>GATATTTGTTTTTTACTATGCTCCTGCTGCAACACGTAAACAACCGATTA<br>AACACTCTCGTAAACGAGCCCTTAAAATAAAGTCTTTAAGTTTGATGACG<br>CTTTATTTTATATTGTTTTTATTCGTTCCAGAGCCGTTTAACCATTTAAT<br>CGCATTTGGAGCATTTTTACAATCAGCAACACTATTACCTGTATTTTTTC<br>CTAAGGAGGAGTAA | MRFVDTAIENLALKLQ<br>KRENLDHIDYLKVRLG<br>MQVFVTNLFKGIVTYG<br>LAILLHIFLYTLTVHI<br>TYFLLRRFSHGAHAKN<br>SLLCHVQNIIFFILVP<br>WLIVKYDIPFWFMLFL<br>TILGWIFVFYYAPAAT<br>RKQPIKHSRKRALKIK<br>SLSLMTLYFILFLFVP<br>EPFNHLIAFGAFLQSA<br>TLLPVFFPKEE |
| SC28 | *agrB*-II | ATGAGATTTGTTGATACAGCCATCGAAAACTTAGCATTAAAACTTCAAAA<br>GAGACAAAATCTAGATCACATTGACTATCTAAAAGTACGATTAGGTATGC<br>AAGTGTTCGTCACGAATCTCTTTAAAGGTATCGTCACCTATGGATTGGCA<br>ATCCTTCTCCATATATTCTTATACACACTCACAGTTCATATCACTTATTT<br>TCTTTTAAGACGTTTTTCACATGGGGCTCATGCGAAAAATTCACTATTAT<br>GCCATGTTCAAAATATTATTTTCTTTATATTAGTACCATGGCTAATAGTT<br>AAATATGACATACCATTCTGGTTTATGTTATTCTTAACTATATTAGGATG<br>GATATTTGTTTTTTACTATGCTCCTGCTGCAACACGTAAACAACCGATTA<br>AACACTCTCGTAAACGAGCCCTTAAAATAAAGTCTTTAAGTTTGATGACG<br>CTTTATTTTATATTGTTTTTATTCGTTCCAGAGCCGTTTAACCATTTAAT<br>CGCATTTGGAGCATTTTTACAATCAGCAACACTATTACCTGTATTTTTTC<br>CTAAGGAGGAGTAA | MRFVDTAIENLALKLQ<br>KRQNLDHIDYLKVRLG<br>MQVFVTNLFKGIVTYG<br>LAILLHIFLYTLTVHI<br>TYFLLRRFSHGAHAKN<br>SLLCHVQNIIFFILVP<br>WLIVKYDIPFWFMLFL<br>TILGWIFVFYYAPAAT<br>RKQPIKHSRKRALKIK<br>SLSLMTLYFILFLFVP<br>EPFNHLIAFGAFLQSA<br>TLLPVFFPKEE |
| SC29 | *agrB*-III | ATGAGATTTGTTGATACAGCCATCGAAAACTTAGCATTAAAACTTCAAAA<br>GAGACAAAATCTAGATCACATTGACTATCTAAAAGTACGATTAGGTATGC<br>AAGTGTTCGTCACAAATCTCTTTAAAGGTATCGTCATCTACGGATTGGCA<br>ATCCTTCTCCATATATTCTTATACACACTCACAGTTCACATCTCTTATTT<br>TCTTTTAAGACGTTTTTCACATGGCGCTCATGCGAAAAATTCACTATTAT<br>GCCATGTTCAAAATATTATTTTCTTTATATTAGTACCATGGCTAATAGTT<br>AAATATGACATACCATTCTCGTTTATGTTATTCTTAACTATATTAGGATG<br>GATATTTGTTTTTTGCTATGCTCCGGCTGCAACACGTAAACAACCAATTA<br>AACACTCTCGTAAACGAGCCCTTAAAATAAAGTCTTTAAGTTTGATGACG<br>CTTTATTTTATATTGTTTTTATTCGTTCCAGAGCCGTTTAACCATTTAAT<br>CGCATATGGAGCATTTTTACAATCAGCAACACTATTACCTGTATTTTTTC<br>CTAAGGAGGAGTAA | MRFVDTAIENLALKLQ<br>KRQNLDHIDYLKVRLG<br>MQVFVTNLFKGIVIYG<br>LAILLHIFLYTLTVHI<br>SYFLLRRFSHGAHAKN<br>SLLCHVQNIIFFILVP<br>WLIVKYDIPFSFMLFL<br>TILGWIFVFCYAPAAT<br>RKQPIKHSRKRALKIK<br>SLSLMTLYFILFLFVP<br>EPFNHLIAYGAFLQSA<br>TLLPVFFPKEE |
| SC30 | *agrB*-II | ATGAGATTTGTTGATACAGCCATCGAAAACTTAGCATTAAAACTTCAAAA<br>GAGACAAAATCTAGATCACATTGAGTATCTAAAAGTACGATTAGGTATGC<br>AAGTGTTCGTTACGAATCTCTTTAAAGGTATCGTCACCTATGGATTGGCA<br>ATCCTTCTCCATATATTCTTATACACACTCACAGTTCATATCACTTATTT<br>TCTTTTAAGACGCTTTTCACATGGGGCTCATGCGAAAAATTCACTATTAT<br>GCCATGTTCAAAATATTATTTTCTTTATATTAGTACCATGGCTAATAGTT<br>AAATATGACATACCATTCTGGTTTATGTTATTCTTAACTATGTTAGGATG<br>GATATTTGTTTTTTACTATGCTCCGGCTGCAACACGTAAACAACCGATTA<br>AACACTCTCGTAAACGAGCCCTTAAAATATCGTCTTTAAGTTTGATGACG<br>CTTTATTCTATATTGTTTTTATTCGTTCCAGAGCCGTTTAACCATTTAAT<br>CGCATATGGAGCATTTTTACAATCAGCAACACTATTACCTGTATTTTTTC<br>CTAAGGAGGAGTAA | MRFVDTAIENLALKLQ<br>KRQNLDHIEYLKVRLG<br>MQVFVTNLFKGIVTYG<br>LAILLHIFLYTLTVHI<br>TYFLLRRFSHGAHAKN<br>SLLCHVQNIIFFILVP<br>WLIVKYDIPFWFMLFL<br>TMLGWIFVFYYAPAAT<br>RKQPIKHSRKRALKIS<br>SLSLMTLYSILFLFVP<br>EPFNHLIAYGAFLQSA<br>TLLPVFFPKEE |
| SC31 | *agrB*-III | ATGAGATTTGTTGATACAGCCATCGAAAACTTAGCATTAAAACTTCAAAA<br>GAGACAAAATCTAGATCACATTGACTATCTAAAAGTACGATTAGGTATGC<br>AAGTGTTCGTCACAAATCTCTTTAAAGGTATCGTCATCTACGGATTGGCA<br>ATCCTTCTCCATATATTCTTATACACACTCACAGTTCACATCTCTTATTT<br>TCTTTTAAGACGTTTTTCACATGGCGCTCATGCGAAAAATTCACTATTAT<br>GCCATGTTCAAAATATTATTTTCTTTATATTAGTACCATGGCTAATAGTT<br>AAATATGACATACCATTCTCGTTTATGTTATTCTTAACTATATTAGGATG<br>GATATTTGTTTTTTGCTATGCTCCGGCTGCAACACGTAAACAACCAATTA<br>AACACTCTCGTAAACGAGCCCTTAAAATAAAGTCTTTAAGTTTGATGACG<br>CTTTATTTTATATTGTTTTTATTCGTTCCAGAGCCGTTTAACCATTTAAT<br>CGCATATGGAGCATTTTTACAATCAGCAACACTATTACCTGTATTTTTTC<br>CTAAGGAGGAGTAA | MRFVDTAIENLALKLQ<br>KRQNLDHIDYLKVRLG<br>MQVFVTNLFKGIVIYG<br>LAILLHIFLYTLTVHI<br>SYFLLRRFSHGAHAKN<br>SLLCHVQNIIFFILVP<br>WLIVKYDIPFSFMLFL<br>TILGWIFVFCYAPAAT<br>RKQPIKHSRKRALKIK<br>SLSLMTLYFILFLFVP<br>EPFNHLIAYGAFLQSA<br>TLLPVFFPKEE |

| | | | |
|---|---|---|---|
| SC32 | *agrB*-III | ATGAGATTTGTTGATACAGCCATCGAAAACTTAGCATTAAAACTTCAAAA<br>GAGACAAAATCTAGATCACATTGACTATCTAAAAGTACGATTAGGTATGC<br>AAGTGTTCGTCACAAATCTCTTTAAAGGTATCGTCATCTACGGATTGGCA<br>ATCCTTCTCCATATATTCTTATACACACTCACAGTTCACATCTCTTATTT<br>TCTTTTAAGACGTTTTTCACATGGCGCTCATGCGAAAAATTCACTATTAT<br>GCCATGTTCAAAATATTATTTTCTTTATATTAGTACCATGGCTAATAGTT<br>AAATATGACATACCATTCTCGTTTATGTTATTCTTAACTATATTAGGATG<br>GATATTTGTTTTTTGCTATGCTCCCGCTGCAACACGTAAACAACCAATTA<br>AACACTCTCGTAAACGAGCCCTTAAAATAAAGTCTTTAAGTTTGATGACG<br>CTTTATTTTATATTGTTTTTATTCGTTCCAGAGCCGTTTAACCATTTAAT<br>CGCATATGGAGCATTTTTACAATCAGCAACACTATTACCTGTATTTTTTC<br>CTAAGGAGGAGTAA | MRFVDTAIENLALKLQ<br>KRQNLDHIDYLKVRLG<br>MQVFVTNLFKGIVIYG<br>LAILLHIFLYTLTVHI<br>SYFLLRRFSHGAHAKN<br>SLLCHVQNIIFFILVP<br>WLIVKYDIPFSFMLFL<br>TILGWIFVFCYAPAAT<br>RKQPIKHSRKRALKIK<br>SLSLMTLYFILFLFVP<br>EPFNHLIAYGAFLQSA<br>TLLPVFFPKEE |
| SC33 | *agrB*-III | ATGAGATTTGTTGATACAGCCATCGAAAACTTAGCATTAAAACTTCAAAA<br>GAGACAAAATCTAGATCACATTGACTATCTAAAAGTACGATTAGGTATGC<br>AAGTGTTCGTCACAAATCTCTTTAAAGGTATCGTCATCTACGGATTGGCA<br>ATCCTTCTCCATATATTCTTATACACACTCACAGTTCACATCTCTTATTT<br>TCTTTTAAGACGTTTTTCACATGGCGCTCATGCGAAAAATTCACTATTAT<br>GCCATGTTCAAAATATTATTTTCTTTATATTAGTACCATGGCTAATAGTT<br>AAATATGACATACCATTCTCGTTTATGTTATTCTTAACTATATTAGGATG<br>GATATTTGTTTTTTGCTATGCTCCGGCTGCAACACGTAAACAACCAATTA<br>AACACTCTCGTAAACGAGCCCTTAAAATAAAGTCTTTAAGTTTGATGACG<br>CTTTATTTTATATTGTTTTTATTCGTTCCAGAGCCGTTTAACCATTTAAT<br>CGCATATGGAGCATTTTTACAATCAGCAACACTATTACCTGTATTTTTTC<br>CTAAGGAGGAGTAA | MRFVDTAIENLALKLQ<br>KRQNLDHIDYLKVRLG<br>MQVFVTNLFKGIVIYG<br>LAILLHIFLYTLTVHI<br>SYFLLRRFSHGAHAKN<br>SLLCHVQNIIFFILVP<br>WLIVKYDIPFSFMLFL<br>TILGWIFVFCYAPAAT<br>RKQPIKHSRKRALKIK<br>SLSLMTLYFILFLFVP<br>EPFNHLIAYGAFLQSA<br>TLLPVFFPKEE |
| SC34 | *agrB*-III | ATGAGATTTGTTGATACAGCCATCGAAAACTTAGCATTAAAACTTCAAAA<br>GAGACAAAATCTAGATCACATTGACTATCTAAAAGTACGATTAGGTATGC<br>AAGTGTTCGTCACGAATCTCTTTAAAGGTATCGTCATCTACGGATTGGCA<br>ATCCTTCTCCATATATTCTTATACACACTCACAGTTCACATCTCTTATTT<br>TCTTTTAAGACGTTTTTCACATGGCGCTCATGCGACAAATTCACTATTAT<br>GTCATGTTCAAAATATTATTTTCTTTATATTAGTACCATGGCTAATAGTT<br>AAATATGACATACCATTCTGGTTTATGTTATCCTTAACTATAATAGGATG<br>GATATTTGTTTTTTACTATGCTCCGGCTGCAACACGTAAACAACCAATTA<br>AACACTCTCGTAAACGAGCCCTTAAAATAAAGTCTTTAAGTTTGATGACG<br>CTTTATTTTATATTGTTTTTATTCGTTCCAGAGCCGTTTAACCATTTAAT<br>CGCATATGGAGCATTTTTACAATCAGCAACACTATTACCTGTATTTTTTC<br>CTAAGGAGGAGTAA | MRFVDTAIENLALKLQ<br>KRQNLDHIDYLKVRLG<br>MQVFVTNLFKGIVIYG<br>LAILLHIFLYTLTVHI<br>SYFLLRRFSHGAHATN<br>SLLCHVQNIIFFILVP<br>WLIVKYDIPFWFMLSL<br>TIIGWIFVFYYAPAAT<br>RKQPIKHSRKRALKIK<br>SLSLMTLYFILFLFVP<br>EPFNHLIAYGAFLQSA<br>TLLPVFFPKEE |

#### Table S5. *S. chromogenes mroQ* Sanger sequencing

| Isolate ID | Sequence type | Sequence |
| --- | --- | --- |
| SC01 | Nucleotide sequence | ATGAATCGAATTCTCGTTTCTGTTCTAACAATCGTTTTATATTTACTTGCTCAATTTGCACCTGCTAT<br>CCTCAATCAATTGGGCTTAATTTCTCATCATCAAAATCAGTTAGAACTTATGAAACAACTTATACATA<br>TTCAATTAATTGGTTTTATTATTGCCGCAATACTTATCTTAATCATGCAAATCCGGGTTAAAAACCCT<br>TTACAATTTGAGCTTCCACCTAAAGAACCTAAACGCTATATTGTTCCTTGGATTCTTGCAGGTCTTGC<br>CATTGTCTTAATCGCTCAGATTATAGTGAATGTGATTAGCGTCTTCTTATTAGGTAGCAATCCCGCAA<br>GCGAAAATACAATGCGCTTAATGAAGATTGCGAAACAAATGCCGATCTTTATTTTACTCATTGCTATA<br>ATTGGCCCGCTACTTGAAGAATTTGTTTTTAGAAAAGTGTTATTTGGTGAATTATATCAGTTGCTAAA<br>AGGGTCTAAATCATTACGTTTTATCATAGCGAGTATCATCAGTTCAGCTATTTTTGCGATCGCACATA<br>TGGATTTTTCTCATTTTTTAGCTTACTTTATTATGGGAATTATTTTCTCTAGTTTTTATTTTTATACA<br>AAGCGTTTAAGTATTTCAATTGGGATTCATATGGCTCAAAATGGGCTCGTCGCATTGGTGCAGTTCAT<br>GATACCTGAAAAAGTAGTTGAGGAATCTTTAAAAAATGCACAATTGATTCACTATTTCCTTATCTTCT<br>TTTAA |
| | Translated nucleotide sequence | MNRILVSVLTIVLYLLAQFAPAILNQLGLISHHQNQLELMKQLIHIQLIGFIIAAILILIMQIRVKNP<br>LQFELPPKEPKRYIVPWILAGLAIVLIAQIIVNVISVFLLGSNPASENTMRLMKIAKQMPIFILLIAI<br>IGPLLEEFVFRKVLFGELYQLLKGSKSLRFIIASIISSAIFAIAHMDFSHFLAYFIMGIIFSSFYFYT<br>KRLSISIGIHMAQNGLVALVQFMIPEKVVEESLKNAQLIHYFLIFF |
| SC02 | Nucleotide sequence | NA |
| | Translated nucleotide sequence | NA |
| SC03 | Nucleotide sequence | ATGAATCGAATTCTCGTTTCTGTTCTAACAATCGTTTTATATTTACTTGCTCAATTTGCACCTGCTAT<br>CCTTAATCAATTGGGCTTAATTTCTCATCATCAAAATCAGTTAGAACTTATGAAACAACTTATACATA<br>TTCAATTAATTGGTTTTATTATTGCCGCAATACTTATCTTAATCATGCAAATCCGGGTTAAAAACCCT<br>TTACAATTTGAGCTTCCACCTAAAGAACCTAAACGCTATATTGTTCCTTGGATTCTTGCAGGTCTTGC<br>CATTGTCTTAATCGCTCAGATTATAGTGAATGTGATTAGCGTCTTCTTATTAGGTAGCAATCCCGCAA<br>GCGAAAATACAATGCGCTTAATGAAGATTGCGAAACAAATGCCGATCTTTATTTTACTCATTGCTATA<br>ATTGGCCCGCTACTTGAAGAATTTGTTTTTAGAAAAGTGTTATTTGGTGAATTATATCAGTTGCTAAA<br>AGGGTCTAAATCATTACGTTTTATCATAGCGAGTATCATCAGTTCAGCTATTTTTGCGATCGCACATA<br>TGGATTTTTCTCATTTTTTAGCTTACTTTATTATGGGAATTATTTTCTCTAGTTTTTATTTTTATACA<br>AAGCGTTTAAGTATTTCAATTGGGATTCATATGGCTCAAAATGGGCTCGTCGCATTGGTGCAGTTCAT<br>GATACCTGAAAAAGTAGTTGAGGAATCTTTAAAAAATGCACAATTGATTCACTATTTCCTTATCTTCT<br>TTTAA |
| | Translated nucleotide sequence | MNRILVSVLTIVLYLLAQFAPAILNQLGLISHHQNQLELMKQLIHIQLIGFIIAAILILIMQIRVKNP<br>LQFELPPKEPKRYIVPWILAGLAIVLIAQIIVNVISVFLLGSNPASENTMRLMKIAKQMPIFILLIAI<br>IGPLLEEFVFRKVLFGELYQLLKGSKSLRFIIASIISSAIFAIAHMDFSHFLAYFIMGIIFSSFYFYT<br>KRLSISIGIHMAQNGLVALVQFMIPEKVVEESLKNAQLIHYFLIFF |
| SC04 | Nucleotide sequence | ATGAATCGAATTCTCGTTTCTGTTCTAACAATCGTTTTATATTTACTTGCTCAATTTGCACCTGCTAT<br>CCTTAATCAATTGGGCTTAATTTCTCATCATCAAAATCAGTTAGAACTTATGAAACAACTTATACATA<br>TTCAATTAATTGGTTTTATTATTGCCGCAATACTTATCTTAATCATGCAAATCCGGGTTAAAAACCCT<br>TTACAATTTGAGCTTCCACCTAAAGAACCTAAACGCTATATTGTTCCTTGGATTCTTGCAGGTCTTGC<br>CATTGTCTTAATCGCTCAGATTATAGTGAATGTGATTAGCGTCTTCTTATTAGGTAGCAATCCCGCAA<br>GCGAAAATACAATGCGCTTAATGAAGATTGCGAAACAAATGCCGATCTTTATTTTACTCATTGCTATA<br>ATTGGCCCGCTACTTGAAGAATTTGTTTTTAGAAAAGTGTTATTTGGTGAATTATATCAGTTGCTAAA<br>AGGGTCTAAATCATTACGTTTTATCATAGCGAGTATCATCAGTTCAGCTATTTTTGCGATCGCACATA<br>TGGATTTTTCTCATTTTTTAGCTTACTTTATTATGGGAATTATTTTCTCTAGTTTTTATTTTTATACA<br>AAGCGTTTAAGTATTTCAATTGGGATTCATATGGCTCAAAATGGGCTCGTCGCATTGGTGCAGTTCAT<br>GATACCTGAAAAAGTAGTTGAGGAATCTTTAAAAAATGCACAATTGATTCACTATTTCCTTATCTTCT<br>TTTAA |
| | Translated nucleotide sequence | MNRILVSVLTIVLYLLAQFAPAILNQLGLISHHQNQLELMKQLIHIQLIGFIIAAILILIMQIRVKNP<br>LQFELPPKEPKRYIVPWILAGLAIVLIAQIIVNVISVFLLGSNPASENTMRLMKIAKQMPIFILLIAI<br>IGPLLEEFVFRKVLFGELYQLLKGSKSLRFIIASIISSAIFAIAHMDFSHFLAYFIMGIIFSSFYFYT<br>KRLSISIGIHMAQNGLVALVQFMIPEKVVEESLKNAQLIHYFLIFF |
| SC05 | Nucleotide sequence | ATGAATCGAATTCTCGTTTCTGTTCTAACAATCGTTTTATATTTACTTGCTCAATTTGCACCTGCTAT<br>CCTCAATCAATTGGGCTTAATTTCTCATCATCAAAATCAGTTAGAACTTATGAAACAACTTATACATA<br>TTCAATTAATTGGTTTTATTATTGCCGCAATACTTATCTTAATCATGCAAATCCGGGTTAAAAACCCT<br>TTACAATTTGAGCTTCCACCTAAAGAACCTAAACGCTATATTGTTCCTTGGATTCTTGCAGGTCTTGC<br>CATTGTCTTAATCGCTCAGATTATAGTGAATGTGATTAGCGTCTTCTTATTAGGTAGCAATCCCGCAA<br>GCGAAAATACAATGCGCTTAATGAAGATTGCGAAACAAATGCCGATCTTTATTTTACTCATTGCTATA |

| | | |
|---|---|---|
| SC05 | | ATTGGCCCGCTACTTGAAGAATTTGTTTTTAGAAAAGTGTTATTTGGTGAATTATATCAGTTGCTAAA<br>AGGGTCTAAATCATTACGTTTTATCATAGCGAGTATCATCAGTTCAGCTATTTTTGCGATCGCACATA<br>TGGATTTTTCTCATTTTTTAGCTTACTTTATTATGGGAATTATTTTCTCTAGTTTTTATTTTTATACA<br>AAGCGTTTAAGTATTTCAATTGGGATTCATATGGCTCAAAATGGGCTCGTCGCATTGGTGCAGTTCAT<br>GATACCTGAAAAAGTAGTTGAGGAATCTTTAAAAAATGCACAATTGATTCACTATTTCCTTATCTTCT<br>TTTAA |
| | Translated nucleotide sequence | MNRILVSVLTIVLYLLAQFAPAILNQLGLISHHQNQLELMKQLIHIQLIGFIIAAILILIMQIRVKNP<br>LQFELPPKEPKRYIVPWILAGLAIVLIAQIIVNVISVFLLGSNPASENTMRLMKIAKQMPIFILLIAI<br>IGPLLEEFVFRKVLFGELYQLLKGSKSLRFIIASIISSAIFAIAHMDFSHFLAYFIMGIIFSSFYFYT<br>KRLSISIGIHMAQNGLVALVQFMIPEKVVEESLKNAQLIHYFLIFF |
| SC06 | Nucleotide sequence | ATGAATCGAATTCTCGTTTCTGTTCTAACAATCGTTTTATATTTACTTGCTCAATTTGCACCTGCTAT<br>CCTTAATCAATTGGGCTTAATTTCTCATCATCAAAATCAGTTAGAACTTATGAAACAACTTATACATA<br>TTCAATTAATTGGTTTTATTATTGCCGCAATACTTATCTTAATCATGCAAATCCGGGTTAAAAACCCT<br>TTACAATTTGAGCTTCCACCTAAAGAACCTAAACGCTATATTGTTCCTTGGATTCTTGCAGGTCTTGC<br>CATTGTCTTAATCGCTCAGATTATAGTGAATGTGATTAGCGTCTTCTTATTAGGTAGCAATCCCGCAA<br>GCGAAAATACAATGCGCTTAATGAAGATTGCGAAACAAATGCCGATCTTTATTTTACTCATTGCTATA<br>ATTGGCCCGCTACTTGAAGAATTTGTTTTTAGAAAAGTGTTATTTGGTGAATTATATCAGTTGCTAAA<br>AGGGTCTAAATCATTACGTTTTATCATAGCGAGTATCATCAGTTCAGCTATTTTTGCGATCGCACATA<br>TGGATTTTTCTCATTTTTTAGCTTACTTTATTATGGGAATTATTTTCTCTAGTTTTTATTTTTATACA<br>AAGCGTTTAAGTATTTCAATTGGGATTCATATGGCTCAAAATGGGCTCGTCGCATTGGTGCAGTTCAT<br>GATACCTGAAAAAGTAGTTGAGGAATCTTTAAAAAATGCACAATTGATTCACTATTTCCTTATCTTCT<br>TTTAA |
| | Translated nucleotide sequence | MNRILVSVLTIVLYLLAQFAPAILNQLGLISHHQNQLELMKQLIHIQLIGFIIAAILILIMQIRVKNP<br>LQFELPPKEPKRYIVPWILAGLAIVLIAQIIVNVISVFLLGSNPASENTMRLMKIAKQMPIFILLIAI<br>IGPLLEEFVFRKVLFGELYQLLKGSKSLRFIIASIISSAIFAIAHMDFSHFLAYFIMGIIFSSFYFYT<br>KRLSISIGIHMAQNGLVALVQFMIPEKVVEESLKNAQLIHYFLIFF |
| SC07 | Nucleotide sequence | ATGAATCGAATTCTCGTTTCTGTTCTAACAGCCGTTTTATATTTACTTGCTCAATTTGCACCTGCTAT<br>CCTTAATCAATTGGGCTTAATTTCTCATCATCAAAATCAGTTAGAACTTATGAAACAACTTATACATA<br>TTCAATTAATTGGTTTTATTATTGCCGCAATACTTATCTTAATCATGCAAATCCGGGTTAAAAACCCT<br>TTACAATTTGAGCTTCCACCTAAAGAACCTAAACGCTATATTGTTCCTTGGATTCTTGCAGGTCTTGC<br>CATTGTCTTAATCGCTCAGATTATAGTGAATGTGATTAGCGTCTTCTTATTAGGTAGCAATCCCGCAA<br>GCGAAAATACAATGCGCTTAATGAAGATTGCGAAACAAATGCCGATCTTTATTTTACTCATTGCTATA<br>ATTGGCCCGCTACTTGAAGAATTTGTTTTTAGAAAAGTGTTATTTGGTGAATTATATCAGTTGCTAAA<br>AGGGTCTAAATCATTACGTTTTATCATAGCGAGTATCATCAGTTCAGCTATTTTTGCGATCGCACATA<br>TGGATTTTTCTCATTTTTTAGCTTACTTTATTATGGGAATTATTTTCTCTAGTTTTTATTTTTATACA<br>AAGCGTTTAAGTATTTCAATTGGGATTCATATGGCTCAAAATGGGCTCGTCGCATTGGTGCAGTTCAT<br>GATACCTGAAAAAGTAGTTGAGGAATCTTTAAAAAATGCACAATTGATTCACTATTTCCTTATCTTCT<br>TTTAA |
| | Translated nucleotide sequence | MNRILVSVLTAVLYLLAQFAPAILNQLGLISHHQNQLELMKQLIHIQLIGFIIAAILILIMQIRVKNP<br>LQFELPPKEPKRYIVPWILAGLAIVLIAQIIVNVISVFLLGSNPASENTMRLMKIAKQMPIFILLIAI<br>IGPLLEEFVFRKVLFGELYQLLKGSKSLRFIIASIISSAIFAIAHMDFSHFLAYFIMGIIFSSFYFYT<br>KRLSISIGIHMAQNGLVALVQFMIPEKVVEESLKNAQLIHYFLIFF |
| SC08 | Nucleotide sequence | ATGAATCGAATTCTCGTTTCTGTTCTAACAATCGTTTTATATTTACTTGCTCAATTTGCACCTGCTAT<br>CCTTAATCAATTGGGCTTAATTTCTCATCATCAAAATCAGTTAGAACTTATGAAACAACTTATACATA<br>TTCAATTAATTGGTTTTATTATTGCCGCAATACTTATCTTAATCATGCAAATCCGGGTTAAAAACCCT<br>TTACAATTTGAGCTTCCACCTAAAGAACCTAAACGCTATATTGTTCCTTGGATTCTTGCAGGTCTTGC<br>CATTGTCTTAATCGCTCAGATTATAGTGAATGTGATTAGCGTCTTCTTATTAGGTAGCAATCCCGCAA<br>GCGAAAATACAATGCGCTTAATGAAGATTGCGAAACAAATGCCGATCTTTATTTTACTCATTGCTATA<br>ATTGGCCCGCTACTTGAAGAATTTGTTTTTAGAAAAGTGTTATTTGGTGAATTATATCAGTTGCTAAA<br>AGGGTCTAAATCATTACGTTTTATCATAGCGAGTATCATCAGTTCAGCTATTTTTGCGATCGCACATA<br>TGGATTTTTCTCATTTTTTAGCTTACTTTATTATGGGAATTATTTTCTCTAGTTTTTATTTTTATACA<br>AAGCGTTTAAGTATTTCAATTGGGATTCATATGGCTCAAAATGGGCTCGTCGCATTGGTGCAGTTCAT<br>GATACCTGAAAAAGTAGTTGAGGAATCTTTAAAAAATGCACAATTGATTCACTATTTCCTTATCTTCT<br>TTTAA |
| | Translated nucleotide sequence | MNRILVSVLTIVLYLLAQFAPAILNQLGLISHHQNQLELMKQLIHIQLIGFIIAAILILIMQIRVKNP<br>LQFELPPKEPKRYIVPWILAGLAIVLIAQIIVNVISVFLLGSNPASENTMRLMKIAKQMPIFILLIAI<br>IGPLLEEFVFRKVLFGELYQLLKGSKSLRFIIASIISSAIFAIAHMDFSHFLAYFIMGIIFSSFYFYT<br>KRLSISIGIHMAQNGLVALVQFMIPEKVVEESLKNAQLIHYFLIFF |
| SC09 | Nucleotide sequence | ATGAATCGAATTCTCGTTTCTGTTCTAACAATCGTTTTATATTTACTTGCTCAATTTGCACCTGCTAT<br>CCTTAATCAATTGGGCTTAATTTCTCATCATCAAAATCAGTTAGAACTTATGAAACAACTTATACATA<br>TTCAATTAATTGGTTTTATTATTGCCGCAATACTTATCTTAATCATGCAAATCCGGGTTAAAAACCCT |

| | | |
|---|---|---|
| SC09 | | TTACAATTTGAGCTTCCACCTAAAGAACCTAAACGCTATATTGTTCCTTGGATTCTTGCAGGTCTTGC<br>CATTGTCTTAATCGCTCAGATTATAGTGAATGTGATTAGCGTCTTCTTATTAGGTAGCAATCCCGCAA<br>GCGAAAATACAATGCGCTTAATGAAGATTGCGAAACAAATGCCGATCTTTATTTTACTCATTGCTATA<br>ATTGGCCCGCTACTTGAAGAATTTGTTTTTAGAAAAGTGTTATTTGGTGAATTATATCAGTTGCTAAA<br>AGGGTCTAAATCATTACGTTTTATCATAGCGAGTATCATCAGTTCAGCTATTTTTGCGATCGCACATA<br>TGGATTTTTCTCATTTTTTAGCTTACTTTATTATGGGAATTATTTTCTCTAGTTTTTATTTTTATACA<br>AAGCGTTTAAGTATTTCAATTGGGATTCATATGGCTCAAAATGGGCTCGTCGCATTGGTGCAGTTCAT<br>GATACCTGAAAAAGTAGTTGAGGAATCTTTAAAAAATGCACAATTGATTCACTATTTCCTTATCTTCT<br>TTTAA |
| | Translated nucleotide sequence | MNRILVSVLTIVLYLLAQFAPAILNQLGLISHHQNQLELMKQLIHIQLIGFIIAAILILIMQIRVKNP<br>LQFELPPKEPKRYIVPWILAGLAIVLIAQIIVNVISVFLLGSNPASENTMRLMKIAKQMPIFILLIAI<br>IGPLLEEFVFRKVLFGELYQLLKGSKSLRFIIASIISSAIFAIAHMDFSHFLAYFIMGIIFSSFYFYT<br>KRLSISIGIHMAQNGLVALVQFMIPEKVVEESLKNAQLIHYFLIFF |
| SC10 | Nucleotide sequence | ATGAATCGAATTCTCGTTTCTGTTCTAACAATCGTTTTATATTTACTTGCTCAATTTGCACCTGCTAT<br>CCTCAATCAATTGGGCTTAATTTCTCATCATCAAAATCAGTTAGAACTTATGAAACAACTTATACATA<br>TTCAATTAATTGGTTTTATTATTGCCGCAATACTTATCTTAATCATGCAAATCCGGGTTAAAAACCCT<br>TTACAATTTGAGCTTCCACCTAAAGAACCTAAACGCTATATTGTTCCTTGGATTCTTGCAGGTCTTGC<br>CATTGTCTTAATCGCTCAGATTATAGTGAATGTGATTAGCGTCTTCTTATTAGGTAGCAATCCCGCAA<br>GCGAAAATACAATGCGCTTAATGAAGATTGCGAAACAAATGCCGATCTTTATTTTACTCATTGCTATA<br>ATTGGCCCGCTACTTGAAGAATTTGTTTTTAGAAAAGTGTTATTTGGTGAATTATATCAGTTGCTAAA<br>AGGGTCTAAATCATTACGTTTTATCATAGCGAGTATCATCAGTTCAGCTATTTTTGCGATCGCACATA<br>TGGATTTTTCTCATTTTTTAGCTTACTTTATTATGGGAATTATTTTCTCTAGTTTTTATTTTTATACA<br>AAGCGTTTAAGTATTTCAATTGGGATTCATATGGCTCAAAATGGGCTCGTCGCATTGGTGCAGTTCAT<br>GATACCTGAAAAAGTAGTTGAGGAATCTTTAAAAAATGCACAATTGATTCACTATTTCCTTATCTTCT<br>TTTAA |
| | Translated nucleotide sequence | MNRILVSVLTIVLYLLAQFAPAILNQLGLISHHQNQLELMKQLIHIQLIGFIIAAILILIMQIRVKNP<br>LQFELPPKEPKRYIVPWILAGLAIVLIAQIIVNVISVFLLGSNPASENTMRLMKIAKQMPIFILLIAI<br>IGPLLEEFVFRKVLFGELYQLLKGSKSLRFIIASIISSAIFAIAHMDFSHFLAYFIMGIIFSSFYFYT<br>KRLSISIGIHMAQNGLVALVQFMIPEKVVEESLKNAQLIHYFLIFF |
| SC11 | Nucleotide sequence | ATGAATCGAATTCTCGTTTCTGTTCTAACAATCGTTTTATATTTACTTGCTCAATTTGCACCTGCTAT<br>CCTCAATCAATTGGGCTTAATTTCTCATCATCAAAATCAGTTAGAACTTATGAAACAACTTATACATA<br>TTCAATTAATTGGTTTTATTATTGCCGCAATACTTATCTTAATCATGCAAATCCGGGTTAAAAACCCT<br>TTACAATTTGAGCTTCCACCTAAAGAACCTAAACGCTATATTGTTCCTTGGATTCTTGCAGGTCTTGC<br>CATTGTCTTAATCGCTCAGATTATAGTGAATGTGATTAGCGTCTTCTTATTAGGTAGCAATCCCGCAA<br>GCGAAAATACAATGCGCTTAATGAAGATTGCGAAACAAATGCCGATCTTTATTTTACTCATTGCTATA<br>ATTGGCCCGCTACTTGAAGAATTTGTTTTTAGAAAAGTGTTATTTGGTGAATTATATCAGTTGCTAAA<br>AGGGTCTAAATCATTACGTTTTATCATAGCGAGTATCATCAGTTCAGCTATTTTTGCGATCGCACATA<br>TGGATTTTTCTCATTTTTTAGCTTACTTTATTATGGGAATTATTTTCTCTAGTTTTTATTTTTATACA<br>AAGCGTTTAAGTATTTCAATTGGGATTCATATGGCTCAAAATGGGCTCGTCGCATTGGTGCAGTTCAT<br>GATACCTGAAAAAGTAGTTGAGGAATCTTTAAAAAATGCACAATTGATTCACTATTTCCTTATCTTCT<br>TTTAA |
| | Translated nucleotide sequence | MNRILVSVLTIVLYLLAQFAPAILNQLGLISHHQNQLELMKQLIHIQLIGFIIAAILILIMQIRVKNP<br>LQFELPPKEPKRYIVPWILAGLAIVLIAQIIVNVISVFLLGSNPASENTMRLMKIAKQMPIFILLIAI<br>IGPLLEEFVFRKVLFGELYQLLKGSKSLRFIIASIISSAIFAIAHMDFSHFLAYFIMGIIFSSFYFYT<br>KRLSISIGIHMAQNGLVALVQFMIPEKVVEESLKNAQLIHYFLIFF |
| SC12 | Nucleotide sequence | ATGAATCGAATTCTCGTTTCTGTTCTAACAATCGTTTTATATTTACTTGCTCAATTTGCACCTGCTAT<br>CCTCAATCAATTGGGCTTAATTTCTCATCATCAAAATCAGTTAGAACTTATGAAACAACTTATACATA<br>TTCAATTAATTGGTTTTATTATTGCCGCAATACTTATCTTAATCATGCAAATCCGGGTTAAAAACCCT<br>TTACAATTTGAGCTTCCACCTAAAGAACCTAAACGCTATATTGTTCCTTGGATTCTTGCAGGTCTTGC<br>CATTGTCTTAATCGCTCAGATTATAGTGAATGTGATTAGCGTCTTCTTATTAGGTAGCAATCCCGCAA<br>GCGAAAATACAATGCGCTTAATGAAGATTGCGAAACAAATGCCGATCTTTATTTTACTCATTGCTATA<br>ATTGGCCCGCTACTTGAAGAATTTGTTTTTAGAAAAGTGTTATTTGGTGAATTATATCAGTTGCTAAA<br>AGGGTCTAAATCATTACGTTTTATCATAGCGAGTATCATCAGTTCAGCTATTTTTGCGATCGCACATA<br>TGGATTTTTCTCATTTTTTAGCTTACTTTATTATGGGAATTATTTTCTCTAGTTTTTATTTTTATACA<br>AAGCGTTTAAGTATTTCAATTGGGATTCATATGGCTCAAAATGGGCTCGTCGCATTGGTGCAGTTCAT<br>GATACCTGAAAAAGTAGTTGAGGAATCTTTAAAAAATGCACAATTGATTCACTATTTCCTTATCTTCT<br>TTTAA |
| | Translated nucleotide sequence | MNRILVSVLTIVLYLLAQFAPAILNQLGLISHHQNQLELMKQLIHIQLIGFIIAAILILIMQIRVKNP<br>LQFELPPKEPKRYIVPWILAGLAIVLIAQIIVNVISVFLLGSNPASENTMRLMKIAKQMPIFILLIAI<br>IGPLLEEFVFRKVLFGELYQLLKGSKSLRFIIASIISSAIFAIAHMDFSHFLAYFIMGIIFSSFYFYT<br>KRLSISIGIHMAQNGLVALVQFMIPEKVVEESLKNAQLIHYFLIFF |

| | | |
|---|---|---|
| SC13 | Nucleotide sequence | ATGAATCGAATTCTCGTTTCTGTTCTAACAATCGTTTTATATTTACTTGCTCAATTTGCACCTGCTAT<br>CCTCAATCAATTGGGCTTAATTTCTCATCATCAAAATCAGTTAGAACTTATGAAACAACTTATACATA<br>TTCAATTAATTGGTTTTATTATTGCCGCAATACTTATCTTAATCATGCAAATCCGGGTTAAAAACCCT<br>TTACAATTTGAGCTTCCACCTAAAGAACCTAAACGCTATATTGTTCCTTGGATTCTTGCAGGTCTTGC<br>CATTGTCTTAATCGCTCAGATTATAGTGAATGTGATTAGCGTCTTCTTATTAGGTAGCAATCCCGCAA<br>GCGAAAATACAATGCGCTTAATGAAGATTGCGAAACAAATGCCGATCTTTATTTTACTCATTGCTATA<br>ATTGGCCCGCTACTTGAAGAATTTGTTTTTAGAAAAGTGTTATTTGGTGAATTATATCAGTTGCTAAA<br>AGGGTCTAAATCATTACGTTTTATCATAGCGAGTATCATCAGTTCAGCTATTTTTGCGATCGCACATA<br>TGGATTTTTCTCATTTTTTAGCTTACTTTATTATGGGAATTATTTTCTCTAGTTTTTATTTTTATACA<br>AAGCGTTTAAGTATTTCAATTGGGATTCATATGGCTCAAAATGGGCTCGTCGCATTGGTGCAGTTCAT<br>GATACCTGAAAAAGTAGTTGAGGAATCTTTAAAAAATGCACAATTGATTCACTATTTCCTTATCTTCT<br>TTTAA |
| | Translated nucleotide sequence | MNRILVSVLTIVLYLLAQFAPAILNQLGLISHHQNQLELMKQLIHIQLIGFIIAAILILIMQIRVKNP<br>LQFELPPKEPKRYIVPWILAGLAIVLIAQIIVNVISVFLLGSNPASENTMRLMKIAKQMPIFILLIAI<br>IGPLLEEFVFRKVLFGELYQLLKGSKSLRFIIASIISSAIFAIAHMDFSHFLAYFIMGIIFSSFYFYT<br>KRLSISIGIHMAQNGLVALVQFMIPEKVVEESLKNAQLIHYFLIFF |
| SC14 | Nucleotide sequence | ATGAATCGAATTCTCGTTTCTGTTCTAACAATCGTTTTATATTTACTTGCTCAATTTGCACCTGCTAT<br>CCTCAATCAATTGGGCTTAATTTCTCATCATCAAAATCAGTTAGAACTTATGAAACAACTTATACATA<br>TTCAATTAATTGGTTTTATTATTGCCGCAATACTTATCTTAATCATGCAAATCCGGGTTAAAAACCCT<br>TTACAATTTGAGCTTCCACCTAAAGAACCTAAACGCTATATTGTTCCTTGGATTCTTGCAGGTCTTGC<br>CATTGTCTTAATCGCTCAAATTATAGTGAATGTGATTAGCGTCTTCTTATTAGGTAGCAATCCCGCAA<br>GCGAAAATACAATGCGCTTAATGAAGATTGCGAAACAAATGCCGATCTTTATTTTACTCATTGCAATT<br>ATCGGCCCGCTACTTGAAGAATTTGTTTTTAGAAAAGTGTTATTTGGTGAATTATATCAGTTGCTAAA<br>AGGGTCTAAAACATTACGTTTTATCATAGCAAGTATCATCAGTTCAGCTATTTTTGCGATCGCACATA<br>TGGATTTTTCTCATTTTTTAGCTTACTTTATTATGGGAATTATTTTCTCTAGTTTTTATTTTTATACA<br>AAGCGTTTAAGTATTTCAATTGGGATTCATATGGCTCAAAATGGGCTCGTCGCATTGGTGCAGTTCAT<br>GATACCTGAAAAAGTAGTTGAGGAATCTTTAAAAAATGCACAATTGATTCACTATTTCCTTATCTTCT<br>TTTAA |
| | Translated nucleotide sequence | MNRILVSVLTIVLYLLAQFAPAILNQLGLISHHQNQLELMKQLIHIQLIGFIIAAILILIMQIRVKNP<br>LQFELPPKEPKRYIVPWILAGLAIVLIAQIIVNVISVFLLGSNPASENTMRLMKIAKQMPIFILLIAI<br>IGPLLEEFVFRKVLFGELYQLLKGSKTLRFIIASIISSAIFAIAHMDFSHFLAYFIMGIIFSSFYFYT<br>KRLSISIGIHMAQNGLVALVQFMIPEKVVEESLKNAQLIHYFLIFF |
| SC15 | Nucleotide sequence | ATGAATCGAATTCTCGTTTCTGTTCTAACAATCGTTTTATATTTACTTGCTCAATTTGCACCTGCTAT<br>CCTCAATCAATTGGGCTTAATTTCTCATCATCAAAATCAGTTAGAACTTATGAAACAACTTATACATA<br>TTCAATTAATTGGTTTTATTATTGCCGCAATACTTATCTTAATCATGCAAATCCGGGTTAAAAACCCT<br>TTACAATTTGAGCTTCCACCTAAAGAACCTAAACGCTATATTGTTCCTTGGATTCTTGCAGGTCTTGC<br>CATTGTCTTAATCGCTCAGATTATAGTGAATGTGATTAGCGTCTTCTTATTAGGTAGCAATCCCGCAA<br>GCGAAAATACAATGCGCTTAATGAAGATTGCGAAACAAATGCCGATCTTTATTTTACTCATTGCTATA<br>ATTGGCCCGCTACTTGAAGAATTTGTTTTTAGAAAAGTGTTATTTGGTGAATTATATCAGTTGCTAAA<br>AGGGTCTAAATCATTACGTTTTATCATAGCGAGTATCATCAGTTCAGCTATTTTTGCGATCGCACATA<br>TGGATTTTTCTCATTTTTTAGCTTACTTTATTATGGGAATTATTTTCTCTAGTTTTTATTTTTATACA<br>AAGCGTTTAAGTATTTCAATTGGGATTCATATGGCTCAAAATGGGCTCGTCGCATTGGTGCAGTTCAT<br>GATACCTGAAAAAGTAGTTGAGGAATCTTTAAAAAATGCACAATTGATTCACTATTTCCTTATCTTCT<br>TTTAA |
| | Translated nucleotide sequence | MNRILVSVLTIVLYLLAQFAPAILNQLGLISHHQNQLELMKQLIHIQLIGFIIAAILILIMQIRVKNP<br>LQFELPPKEPKRYIVPWILAGLAIVLIAQIIVNVISVFLLGSNPASENTMRLMKIAKQMPIFILLIAI<br>IGPLLEEFVFRKVLFGELYQLLKGSKSLRFIIASIISSAIFAIAHMDFSHFLAYFIMGIIFSSFYFYT<br>KRLSISIGIHMAQNGLVALVQFMIPEKVVEESLKNAQLIHYFLIFF |
| SC16 | Nucleotide sequence | ATGAATCGAATTCTCGTTTCTGTTCTAACAATCGTTTTATATTTACTTGCTCAATTTGCACCTGCTAT<br>CCTCAATCAATTGGGCTTAATTTCTCATCATCAAAATCAGTTAGAACTTATGAAACAACTTATACATA<br>TTCAATTAATTGGTTTTATTATTGCCGCAATACTTATCTTAATCATGCAAATCCGGGTTAAAAACCCT<br>TTACAATTTGAGCTTCCACCTAAAGAACCTAAACGCTATATTGTTCCTTGGATTCTTGCAGGTCTTGT<br>CATTGTCTTAATCGCTCAGATTATAGTGAATGTGATTAGCGTCTTCTTATTAGGTAGCAATCCCGCAA<br>GCGAAAATACAATGCGCTTAATGAAGATTGCGAAACAAATGCCGATCTTTATTTTACTCATTGCTATA<br>ATTGGCCCGCTACTTGAAGAATTTGTTTTTAGAAAAGTGTTATTTGGTGAATTATATCAGTTGCTAAA<br>AGGGTCTAAATCATTACGTTTTATCATAGCGAGTATCATCAGTTCAGCTATTTTTGCGATCGCACATA<br>TGGATTTTTCTCATTTTTTAGCTTACTTTATTATGGGAATTATTTTCTCTAGTTTTTATTTTTATACA<br>AAGCGTTTAAGTATTTCAATTGGGATTCATATGGCTCAAAATGGGCTCGTCGCATTGGTGCAGTTCAT<br>GATACCTGAAAAAGTAGTTGAGGAATCTTTAAAAAATGCACAATTGATTCACTATTTCCTTATCTTCT<br>TTTAA |

| | | |
|---|---|---|
| SC16 | Translated nucleotide sequence | MNRILVSVLTIVLYLLAQFAPAILNQLGLISHHQNQLELMKQLIHIQLIGFIIAAILILIMQIRVKNP<br>LQFELPPKEPKRYIVPWILAGLVIVLIAQIIVNVISVFLLGSNPASENTMRLMKIAKQMPIFILLIAI<br>IGPLLEEFVFRKVLFGELYQLLKGSKSLRFIIASIISSAIFAIAHMDFSHFLAYFIMGIIFSSFYFYT<br>KRLSISIGIHMAQNGLVALVQFMIPEKVVEESLKNAQLIHYFLIFF |
| SC17 | Nucleotide sequence | ATGAATCGAATTCTCGTTTCTGTTCTAACAATCGTTTTATATTTACTTGCTCAATTTGCACCTGCTAT<br>CCTCAATCAATTGGGCTTAATTTCTCATCATCAAAATCAGTTAGAACTTATGAAACAACTTATACATA<br>TTCAATTAATTGGTTTTATTATTGCCGCAATACTTATCTTAATCATGCAAATCCGGGTTAAAAACCCT<br>TTACAATTTGAGCTTCCACCTAAAGAACCTAAACGCTATATTGTTCCTTGGATTCTTGCAGGTCTTGC<br>CATTGTCTTAATCGCTCAGATTATAGTGAATGTGATTAGCGTCTTCTTATTAGGTAGCAATCCCGCAA<br>GCGAAAATACAATGCGCTTAATGAAGATTGCGAAACAAATGCCGATCTTTATTTTACTCATTGCTATA<br>ATTGGCCCGCTACTTGAAGAATTTGTTTTTAGAAAAGTGTTATTTGGTGAATTATATCAGTTGCTAAA<br>AGGGTCTAAATCATTACGTTTTATCATAGCGAGTATCATCAGTTCAGCTATTTTTGCGATCGCACATA<br>TGGATTTTTCTCATTTTTTAGCTTACTTTATTATGGGAATTATTTTCTCTAGTTTTTATTTTTATACA<br>AAGCGTTTAAGTATTTCAATTGGGATTCATATGGCTCAAAATGGGCTCGTCGCATTGGTGCAGTTCAT<br>GATACCTGAAAAAGTAGTTGAGGAATCTTTAAAAAATGCACAATTGATTCACTATTTCCTTATCTTCT<br>TTTAA |
| | Translated nucleotide sequence | MNRILVSVLTIVLYLLAQFAPAILNQLGLISHHQNQLELMKQLIHIQLIGFIIAAILILIMQIRVKNP<br>LQFELPPKEPKRYIVPWILAGLAIVLIAQIIVNVISVFLLGSNPASENTMRLMKIAKQMPIFILLIAI<br>IGPLLEEFVFRKVLFGELYQLLKGSKSLRFIIASIISSAIFAIAHMDFSHFLAYFIMGIIFSSFYFYT<br>KRLSISIGIHMAQNGLVALVQFMIPEKVVEESLKNAQLIHYFLIFF |
| SC18 | Nucleotide sequence | ATGAATCGAATTCTCGTTTCTGTTCTAACAATCGTTTTATATTTACTTGCTCAATTTGCACCTGCTAT<br>CCTCAATCAATTGGGCTTAATTTCTCATCATCAAAATCAGTTAGAACTTATGAAACAACTTATACATA<br>TTCAATTAATTGGTTTTATTATTGCCGCAATACTTATCTTAATCATGCAAATCCGGGTTAAAAACCCT<br>TTACAATTTGAGCTTCCACCTAAAGAACCTAAACGCTATATTGTTCCTTGGATTCTTGCAGGTCTTGC<br>CATTGTCTTAATCGCTCAGATTATAGTGAATGTGATTAGCGTCTTCTTATTAGGTAGCAATCCCGCAA<br>GCGAAAATACAATGCGCTTAATGAAGATTGCGAAACAAATGCCGATCTTTATTTTACTCATTGCTATA<br>ATTGGCCCGCTACTTGAAGAATTTGTTTTTAGAAAAGTGTTATTTGGTGAATTTTATCAGTTGCTAAA<br>AGGGTCTAAATCATTACGTTTTATCATAGCGAGTATCATCAGTTCAGCTATTTTTGCGATCGCACATA<br>TGGATTTTTCTCATTTTTTAGCTTACTTTATTATGGGAATTATTTTCTCTAGTTTTTATTTTTATACA<br>AAGCGTTTAAGTATTTCAATTGGGATTCATATGGCTCAAAATGGGCTCGTCGCATTGGTGCAGTTCAT<br>GATACCTGAAAAAGTAGTTGAGGAATCTTTAAAAAATGCACAATTGATTCACTATTTCCTTATCTTCT<br>TTTAA |
| | Translated nucleotide sequence | MNRILVSVLTIVLYLLAQFAPAILNQLGLISHHQNQLELMKQLIHIQLIGFIIAAILILIMQIRVKNP<br>LQFELPPKEPKRYIVPWILAGLAIVLIAQIIVNVISVFLLGSNPASENTMRLMKIAKQMPIFILLIAI<br>IGPLLEEFVFRKVLFGEFYQLLKGSKSLRFIIASIISSAIFAIAHMDFSHFLAYFIMGIIFSSFYFYT<br>KRLSISIGIHMAQNGLVALVQFMIPEKVVEESLKNAQLIHYFLIFF |
| SC19 | Nucleotide sequence | ATGAATCGAATTCTCGTTTCTGTTCTAACAATCGTTTTATATTTACTTGCTCAATTTGCACCTGCTAT<br>CCTCAATCAATTGGGCTTAATTTCTCATCATCAAAATCAGTTAGAACTTATGAAACAACTTATACATA<br>TTCAATTAATTGGTTTTATTATTGCCGCAATACTTATCTTAATCATGCAAATCCGGGTTAAAAACCCT<br>TTACAATTTGAGCTTCCACCTAAAGAACCTAAACGCTATATTGTTCCTTGGATTCTTGCAGGTCTTGC<br>CATTGTCTTAATCGCTCAGATTATAGTGAATGTGATTAGCGTCTTCTTATTAGGTAGCAATCCCGCAA<br>GCGAAAATACAATGCGCTTAATGAAGATTGCGAAACAAATGCCGATCTTTATTTTACTCATTGCTATA<br>ATTGGCCCGCTACTTGAAGAATTTGTTTTTAGAAAAGTGTTATTTGGTGAATTATATCAGTTGCTAAA<br>AGGGTCTAAATCATTACGTTTTATCATAGCGAGTATCATCAGTTCAGCTATTTTTGCGATCGCACATA<br>TGGATTTTTCTCATTTTTTAGCTTACTTTATTATGGGAATTATTTTCTCTAGTTTTTATTTTTATACA<br>AAGCGTTTAAGTATTTCAATTGGGATTCATATGGCTCAAAATGGGCTCGTCGCATTGGTGCAGTTCAT<br>GATACCTGAAAAAGTAGTTGAGGAATCTTTAAAAAATGCACAATTGATTCACTATTTCCTTATCTTCT<br>TTTAA |
| | Translated nucleotide sequence | MNRILVSVLTIVLYLLAQFAPAILNQLGLISHHQNQLELMKQLIHIQLIGFIIAAILILIMQIRVKNP<br>LQFELPPKEPKRYIVPWILAGLAIVLIAQIIVNVISVFLLGSNPASENTMRLMKIAKQMPIFILLIAI<br>IGPLLEEFVFRKVLFGELYQLLKGSKSLRFIIASIISSAIFAIAHMDFSHFLAYFIMGIIFSSFYFYT<br>KRLSISIGIHMAQNGLVALVQFMIPEKVVEESLKNAQLIHYFLIFF |
| SC20 | Nucleotide sequence | ATGAATCGAATTCTCGTTTCTGTTCTAACAATCGTTTTATATTTACTTGCTCAATTTGCACCTGCTAT<br>CCTCAATCAATTGGGCTTAATTTCTCATCATCAAAATCAGTTAGAACTTATGAAACAACTTATACATA<br>TTCAATTAATTGGTTTTATTATTGCCGCAATACTTATCTTAATCATGCAAATCCGGGTTAAAAACCCT<br>TTACAATTTGAGCTTCCACCTAAAGAACCTAAACGCTATATTGTTCCTTGGATTCTTGCAGGTCTTGC<br>CATTGTCTTAATCGCTCAGATTATAGTGAATGTGATTAGCGTCTTCTTATTAGGTAGCAATCCCGCAA<br>GCGAAAATACAATGCGCTTAATGAAGATTGCGAAACAAATGCCGATCTTTATTTTACTCATTGCTATA<br>ATTGGCCCGCTACTTGAAGAATTTGTTTTTAGAAAAGTGTTATTTGGTGAATTATATCAGTTGCTAAA<br>AGGGTCTAAATCATTACGTTTTATCATAGCGAGTATCATCAGTTCAGCTATTTTTGCGATCGCACATA<br>TGGATTTTTCTCATTTTTTAGCTTACTTTATTATGGGAATTATTTTCTCTAGTTTTTATTTTTATACA |

| | | |
|---|---|---|
| SC20 | | AAGCGTTTAAGTATTTCAATTGGGATTCATATGGCTCAAAATGGGCTCGTCGCATTGGTGCAGTTCAT<br>GATACCTGAAAAAGTAGTTGAGGAATCTTTAAAAAATGCACAATTGATTCACTATTTCCTTATCTTCT<br>TTTAA |
| | Translated nucleotide sequence | MNRILVSVLTIVLYLLAQFAPAILNQLGLISHHQNQLELMKQLIHIQLIGFIIAAILILIMQIRVKNP<br>LQFELPPKEPKRYIVPWILAGLAIVLIAQIIVNVISVFLLGSNPASENTMRLMKIAKQMPIFILLIAI<br>IGPLLEEFVFRKVLFGELYQLLKGSKSLRFIIASIISSAIFAIAHMDFSHFLAYFIMGIIFSSFYFYT<br>KRLSISIGIHMAQNGLVALVQFMIPEKVVEESLKNAQLIHYFLIFF |
| SC21 | Nucleotide sequence | ATGAATCGAATTCTCGTTTCTGTTCTAACAATCGTTTTATATTTACTTGCTCAATTTGCACCTGCTAT<br>CCTCAATCAATTGGGCTTAATTTCTCATCATCAAAATCAGTTAGAACTTATGAAACAACTTATACATA<br>TTCAATTAATTGGTTTTATTATTGCCGCAATACTTATCTTAATCATGCAAATCCGGGTTAAAAACCCT<br>TTACAATTTGAGCTTCCACCTAAAGAACCTAAACGCTATATTGTTCCTTGGATTCTTGCAGGTCTTGC<br>CATTGTCTTAATCGCTCAGATTATAGTGAATGTGATTAGCGTCTTCTTATTAGGTAGCAATCCCGCAA<br>GCGAAAATACAATGCGCTTAATGAAGATTGCGAAACAAATGCCGATCTTTATTTTACTCATTGCTATA<br>ATTGGCCCGCTACTTGAAGAATTTGTTTTTAGAAAAGTGTTATTTGGTGAATTATATCAGTTGCTAAA<br>AGGGTCTAAATCATTACGTTTTATCATAGCGAGTATCATCAGTTCAGCTATTTTTGCGATCGCACATA<br>TGGATTTTTCTCATTTTTTAGCTTACTTTATTATGGGAATTATTTTCTCTAGTTTTTATTTTTATACA<br>AAGCGTTTAAGTATTTCAATTGGGATTCATATGGCTCAAAATGGGCTCGTCGCATTGGTGCAGTTCAT<br>GATACCTGAAAAAGTAGTTGAGGAATCTTTAAAAAATGCACAATTGATTCACTATTTCCTTATCTTCT<br>TTTAA |
| | Translated nucleotide sequence | MNRILVSVLTIVLYLLAQFAPAILNQLGLISHHQNQLELMKQLIHIQLIGFIIAAILILIMQIRVKNP<br>LQFELPPKEPKRYIVPWILAGLAIVLIAQIIVNVISVFLLGSNPASENTMRLMKIAKQMPIFILLIAI<br>IGPLLEEFVFRKVLFGELYQLLKGSKSLRFIIASIISSAIFAIAHMDFSHFLAYFIMGIIFSSFYFYT<br>KRLSISIGIHMAQNGLVALVQFMIPEKVVEESLKNAQLIHYFLIFF |
| SC22 | Nucleotide sequence | ATGAATCGAATTCTCGTTTCTGTTCTAACAATCGTTTTATATTTACTTGCTCAATTTGCACCTGCTAT<br>CCTTAATCAATTGGGCTTAATTTCTCATCATCAAAATCAGTTAGAACTTATGAAACAACTTATACATA<br>TTCAATTAATTGGTTTTATTATTGCCGCAATACTTATCTTAATCATGCAAATCCGGGTTAAAAACCCT<br>TTACAATTTGAGCTTCCACCTAAAGAACCTAAACGCTATATTGTTCCTTGGATTCTTGCAGGTCTTGC<br>CATTGTCTTAATCGCTCAGATTATAGTGAATGTGATTAGCGTCTTCTTATTAGGTAGCAATCCCGCAA<br>GCGAAAATACAATGCGCTTAATGAAGATTGCGAAACAAATGCCGATCTTTATTTTACTCATTGCTATA<br>ATTGGCCCGCTACTTGAAGAATTTGTTTTTAGAAAAGTGTTATTTGGTGAATTATATCAGTTGCTAAA<br>AGGGTCTAAATCATTACGTTTTATCATAGCGAGTATCATCAGTTCAGCTATTTTTGCGATCGCACATA<br>TGGATTTTTCTCATTTTTTAGCTTACTTTATTATGGGAATTATTTTCTCTAGTTTTTATTTTTATACA<br>AAGCGTTTAAGTATTTCAATTGGGATTCATATGGCTCAAAATGGGCTCGTCGCATTGGTGCAGTTCAT<br>GATACCTGAAAAAGTAGTTGAGGAATCTTTAAAAAATGCACAATTGATTCACTATTTCCTTATCTTCT<br>TTTAA |
| | Translated nucleotide sequence | MNRILVSVLTIVLYLLAQFAPAILNQLGLISHHQNQLELMKQLIHIQLIGFIIAAILILIMQIRVKNP<br>LQFELPPKEPKRYIVPWILAGLAIVLIAQIIVNVISVFLLGSNPASENTMRLMKIAKQMPIFILLIAI<br>IGPLLEEFVFRKVLFGELYQLLKGSKSLRFIIASIISSAIFAIAHMDFSHFLAYFIMGIIFSSFYFYT<br>KRLSISIGIHMAQNGLVALVQFMIPEKVVEESLKNAQLIHYFLIFF |
| SC23 | Nucleotide sequence | ATGAATCGAATTCTCGTTTCTGTTCTAACAATCGTTTTATATTTACTTGCTCAATTTGCACCTGCTAT<br>CCTCAATCAATTGGGCTTAATTTCTCATCATCAAAATCAGTTAGAACTTATGAAACAACTTATACATA<br>TTCAATTAATTGGTTTTATTATTGCCGCAATACTTATCTTAATCATGCAAATCCGGGTTAAAAACCCT<br>TTACAATTTGAGCTTCCACCTAAAGAACCTAAACGCTATATTGTTCCTTGGATTCTTGCAGGTCTTGC<br>CATTGTCTTAATCGCTCAAATTATAGTGAATGTGATTAGCGTCTTCTTATTAGGTAGCAATCCCGCAA<br>GCGAAAATACAATGCGCTTAATGAAGATTGCGAAACAAATGCCGATCTTTATTTTACTCATTGCAATT<br>ATCGGCCCGCTACTTGAAGAATTTGTTTTTAGAAAAGTGTTATTTGGTGAATTATATCAGTTGCTAAA<br>AGGGTCTAAAACATTACGTTTTATCATAGCAAGTATCATCAGTTCAGCTATTTTTGCGATCGCACATA<br>TGGATTTTTCTCATTTTTTAGCTTACTTTATTATGGGAATTATTTTCTCTAGTTTTTATTTTTATACA<br>AAGCGTTTAAGTATTTCAATTGGGATTCATATGGCTCAAAATGGGCTCGTCGCATTGGTGCAGTTCAT<br>GATACCTGAAAAAGTAGTTGAGGAATCTTTAAAAAATGCACAATTGATTCACTATTTCCTTATCTTCT<br>TTTAA |
| | Translated nucleotide sequence | MNRILVSVLTIVLYLLAQFAPAILNQLGLISHHQNQLELMKQLIHIQLIGFIIAAILILIMQIRVKNP<br>LQFELPPKEPKRYIVPWILAGLAIVLIAQIIVNVISVFLLGSNPASENTMRLMKIAKQMPIFILLIAI<br>IGPLLEEFVFRKVLFGELYQLLKGSKTLRFIIASIISSAIFAIAHMDFSHFLAYFIMGIIFSSFYFYT<br>KRLSISIGIHMAQNGLVALVQFMIPEKVVEESLKNAQLIHYFLIFF |
| SC24 | Nucleotide sequence | ATGAATCGAATTCTCGTTTCTGTTCTAACAATCGTTTTATATTTACTTGCTCAATTTGCACCTGCTAT<br>CCTCAATCAATTGGGCTTAATTTCTCATCATCAAAATCAGTTAGAACTTATGAAACAACTTATACATA<br>TCCAATTAATTGGTTTTATTATTGCCGCAATACTTATCTTAATCATGCAAATCCGGGTTAAAAACCCT<br>TTACAATTTGAGCTTCCACCTAAAGAACCTAAACGCTATATTGTTCCTTGGATTCTTGCAGGTCTTGC<br>CATTGTCTTAATCGCTCAGATTATAGTGAATGTGATTAGTGTCTTCTTATTAGGTAGCAATCCCGCAA<br>GCGAAAATACAATGCGCTTAATGAAGATTGCGAAACAAATGCCGATCTTTATTTTACTCATTGCAATA |

| | | |
|---|---|---|
| SC24 | | ATTGGCCCGCTACTTGAAGAATTTGTTTTTAGAAAAGTGTTATTTGGTGAATTATATCAGTTGCTAAA<br>AGGGTCTAAATCATTACGTTTTATCATAGCGAGTATCATCAGTTCAGCTATTTTTGCGATCGCACATA<br>TGGATTTTTCTCATTTTTTAGCTTACTTTATTATGGGAATTATTTTCTCTAGTTTTTATTTTTATACA<br>AAGCGTTTAAGTATTTCAATTGGGATTCATATGGCTCAAAATGGGCTCGTCGCATTGGTGCAGTTCAT<br>GATACCTGAAAAAGTAGTTGAGGAATCTTTAAAAAATGCACAATTGATTCACTATTTTCTTATCTTCT<br>TTTAA |
| | Translated nucleotide sequence | MNRILVSVLTIVLYLLAQFAPAILNQLGLISHHQNQLELMKQLIHIQLIGFIIAAILILIMQIRVKNP<br>LQFELPPKEPKRYIVPWILAGLAIVLIAQIIVNVISVFLLGSNPASENTMRLMKIAKQMPIFILLIAI<br>IGPLLEEFVFRKVLFGELYQLLKGSKSLRFIIASIISSAIFAIAHMDFSHFLAYFIMGIIFSSFYFYT<br>KRLSISIGIHMAQNGLVALVQFMIPEKVVEESLKNAQLIHYFLIFF |
| SC25 | Nucleotide sequence | ATGAATCGAATTCTCGTTTCTGTTCTAACAATCGTTTTATATTTACTTGCTCAATTTGCACCTGCTAT<br>CCTCAATCAATTGGGCTTAATTTCTCATCATCAAAATCAGTTAGAACTTATGAAACAACTTATACATA<br>TTCAATTAATTGGTTTTATTATTGCCGCAATACTTATCTTAATCATGCAAATCCGGGTTAAAAACCCT<br>TTACAATTTGAGCTTCCACCTAAAGAACCTAAACGCTATATTGTTCCTTGGATTCTTGCAGGTCTTGC<br>CATTGTCTTAATCGCTCAGATTATAGTGAATGTGATTAGCGTCTTCTTATTAGGTAGCAATCCCGCAA<br>GCGAAAATACAATGCGCTTAATGAAGATTGCGAAACAAATGCCGATCTTTATTTTACTCATTGCTATA<br>ATTGGCCCGCTACTTGAAGAATTTGTTTTTAGAAAAGTGTTATTTGGTGAATTATATCAGTTGCTAAA<br>AGGGTCTAAATCATTACGTTTTATCATAGCGAGTATCATCAGTTCAGCTATTTTTGCGATCGCACATA<br>TGGATTTTTCTCATTTTTTAGCTTACTTTATTATGGGAATTATTTTCTCTAGTTTTTATTTTTATACA<br>AAGCGTTTAAGTATTTCAATTGGGATTCATATGGCTCAAAATGGGCTCGTCGCATTGGTGCAGTTCAT<br>GATACCTGAAAAAGTAGTTGAGGAATCTTTAAAAAATGCACAATTGATTCACTATTTCCTTATCTTCT<br>TTTAA |
| | Translated nucleotide sequence | MNRILVSVLTIVLYLLAQFAPAILNQLGLISHHQNQLELMKQLIHIQLIGFIIAAILILIMQIRVKNP<br>LQFELPPKEPKRYIVPWILAGLAIVLIAQIIVNVISVFLLGSNPASENTMRLMKIAKQMPIFILLIAI<br>IGPLLEEFVFRKVLFGELYQLLKGSKSLRFIIASIISSAIFAIAHMDFSHFLAYFIMGIIFSSFYFYT<br>KRLSISIGIHMAQNGLVALVQFMIPEKVVEESLKNAQLIHYFLIFF |
| SC26 | Nucleotide sequence | ATGAATCGAATTCTCGTTTCTGTTCTAACAATCGTTTTATATTTACTTGCTCAATTTGCACCTGCTAT<br>CCTCAATCAATTGGGCTTAATTTCTCATCATCAAAATCAGTTAGAACTTATGAAACAACTTATACATA<br>TTCAATTAATTGGTTTTATTATTGCCGCAATACTTATCTTAATCATGCAAATCCGGGTTAAAAACCCT<br>TTACAATTTGAGCTTCCACCTAAAGAACCTAAACGCTATATTGTTCCTTGGATTCTTGCAGGTCTTGC<br>CATTGTCTTAATCGCTCAGATTATAGTGAATGTGATTAGCGTCTTCTTATTAGGTAGCAATCCCGCAA<br>GCGAAAATACAATGCGCTTAATGAAGATTGCGAAACAAATGCCGATCTTTATTTTACTCATTGCTATA<br>ATTGGCCCGCTACTTGAAGAATTTGTTTTTAGAAAAGTGTTATTTGGTGAATTATATCAGTTGCTAAA<br>AGGGTCTAAATCATTACGTTTTATCATAGCGAGTATCATCAGTTCAGCTATTTTTGCGATCGCACATA<br>TGGATTTTTCTCATTTTTTAGCTTACTTTATTATGGGAATTATTTTCTCTAGTTTTTATTTTTATACA<br>AAGCGTTTAAGTATTTCAATTGGGATTCATATGGCTCAAAATGGGCTCGTCGCATTGGTGCAGTTCAT<br>GATACCTGAAAAAGTAGTTGAGGAATCTTTAAAAAATGCACAATTGATTCACTATTTCCTTATCTTCT<br>TTTAA |
| | Translated nucleotide sequence | MNRILVSVLTIVLYLLAQFAPAILNQLGLISHHQNQLELMKQLIHIQLIGFIIAAILILIMQIRVKNP<br>LQFELPPKEPKRYIVPWILAGLAIVLIAQIIVNVISVFLLGSNPASENTMRLMKIAKQMPIFILLIAI<br>IGPLLEEFVFRKVLFGELYQLLKGSKSLRFIIASIISSAIFAIAHMDFSHFLAYFIMGIIFSSFYFYT<br>KRLSISIGIHMAQNGLVALVQFMIPEKVVEESLKNAQLIHYFLIFF |
| SC27 | Nucleotide sequence | ATGAATCGAATTCTCGTTTCTGTTCTAACAATCGTTTTATATTTACTTGCTCAATTTGCACCTGCTAT<br>CCTTAATCAATTGGGCTTAATTTCTCATCATCAAAATCAGTTAGAACTTATGAAACAACTTATACATA<br>TTCAATTAATTGGTTTTATTATTGCCGCAATACTTATCTTAATCATGCAAATCCGGGTTAAAAACCCT<br>TTACAATTTGAGCTTCCACCTAAAGAACCTAAACGCTATATTGTTCCTTGGATTCTTGCAGGTCTTGC<br>CATTGTCTTAATCGCTCAGATTATAGTGAATGTGATTAGCGTCTTCTTATTAGGTAGCAATCCCGCAA<br>GCGAAAATACAATGCGCTTAATGAAGATTGCGAAACAAATGCCGATCTTTATTTTACTCATTGCTATA<br>ATTGGCCCGCTACTTGAAGAATTTGTTTTTAGAAAAGTGTTATTTGGTGAATTATATCAGTTGCTAAA<br>AGGGTCTAAATCATTACGTTTTATCATAGCGAGTATCATCAGTTCAGCTATTTTTGCGATCGCACATA<br>TGGATTTTTCTCATTTTTTAGCTTACTTTATTATGGGAATTATTTTCTCTAGTTTTTATTTTTATACA<br>AAGCGTTTAAGTATTTCAATTGGGATTCATATGGCTCAAAATGGGCTCGTCGCATTGGTGCAGTTCAT<br>GATACCTGAAAAAGTAGTTGAGGAATCTTTAAAAAATGCACAATTGATTCACTATTTCCTTATCTTCT<br>TTTAA |
| | Translated nucleotide sequence | MNRILVSVLTIVLYLLAQFAPAILNQLGLISHHQNQLELMKQLIHIQLIGFIIAAILILIMQIRVKNP<br>LQFELPPKEPKRYIVPWILAGLAIVLIAQIIVNVISVFLLGSNPASENTMRLMKIAKQMPIFILLIAI<br>IGPLLEEFVFRKVLFGELYQLLKGSKSLRFIIASIISSAIFAIAHMDFSHFLAYFIMGIIFSSFYFYT<br>KRLSISIGIHMAQNGLVALVQFMIPEKVVEESLKNAQLIHYFLIFF |
| SC28 | Nucleotide sequence | ATGAATCGAATTCTCGTTTCTGTTCTAACAATCGTTTTATATTTACTTGCTCAATTTGCACCTGCTAT<br>CCTTAATCAATTGGGCTTAATTTCTCATCATCAAAATCAGTTAGAACTTATGAAACAACTTATACATA<br>TTCAATTAATTGGTTTTATTATTGCCGCAATACTTATCTTAATCATGCAAATCCGGGTTAAAAACCCT |

| | | |
|---|---|---|
| SC28 | | TTACAATTTGAGCTTCCACCTAAAGAACCTAAACGCTATATTGTTCCTTGGATTCTTGCAGGTCTTGC<br>CATTGTCTTAATCGCTCAGATTATAGTGAATGTGATTAGCGTCTTCTTATTAGGTAGCAATCCCGCAA<br>GCGAAAATACAATGCGCTTAATGAAGATTGCGAAACAAATGCCGATCTTTATTTTACTCATTGCTATA<br>ATTGGCCCGCTACTTGAAGAATTTGTTTTTAGAAAAGTGTTATTTGGTGAATTATATCAGTTGCTAAA<br>AGGGTCTAAATCATTACGTTTTATCATAGCGAGTATCATCAGTTCAGCTATTTTTGCGATCGCACATA<br>TGGATTTTTCTCATTTTTTAGCTTACTTTATTATGGGAATTATTTTCTCTAGTTTTTATTTTTATACA<br>AAGCGTTTAAGTATTTCAATTGGGATTCATATGGCTCAAAATGGGCTCGTCGCATTGGTGCAGTTCAT<br>GATACCTGAAAAAGTAGTTGAGGAATCTTTAAAAAATGCACAATTGATTCACTATTTCCTTATCTTCT<br>TTTAA |
| | Translated nucleotide sequence | MNRILVSVLTIVLYLLAQFAPAILNQLGLISHHQNQLELMKQLIHIQLIGFIIAAILILIMQIRVKNP<br>LQFELPPKEPKRYIVPWILAGLAIVLIAQIIVNVISVFLLGSNPASENTMRLMKIAKQMPIFILLIAI<br>IGPLLEEFVFRKVLFGELYQLLKGSKSLRFIIASIISSAIFAIAHMDFSHFLAYFIMGIIFSSFYFYT<br>KRLSISIGIHMAQNGLVALVQFMIPEKVVEESLKNAQLIHYFLIFF |
| SC29 | Nucleotide sequence | ATGAATCGAATTCTCGTTTCTGTTCTAACAATCGTTTTATATTTACTTGCTCAATTTGCACCTGCTAT<br>CCTCAATCAATTGGGCTTAATTTCTCATCATCAAAATCAGTTAGAACTTATGAAACAACTTATACATA<br>TTCAATTAATTGGTTTTATTATTGCCGCAATACTTATCTTAATCATGCAAATCCGGGTTAAAAACCCT<br>TTACAATTTGAGCTTCCACCTAAAGAACCTAAACGCTATATTGTTCCTTGGATTCTTGCAGGTCTTGC<br>CATTGTCTTAATCGCTCAGATTATAGTGAATGTGATTAGCGTCTTCTTATTAGGTAGCAATCCCGCAA<br>GCGAAAATACAATGCGCTTAATGAAGATTGCGAAACAAATGCCGATCTTTATTTTACTCATTGCTATA<br>ATTGGCCCGCTACTTGAAGAATTTGTTTTTAGAAAAGTGTTATTTGGTGAATTATATCAGTTGCTAAA<br>AGGGTCTAAATCATTACGTTTTATCATAGCGAGTATCATCAGTTCAGCTATTTTTGCGATCGCACATA<br>TGGATTTTTCTCATTTTTTAGCTTACTTTATTATGGGAATTATTTTCTCTAGTTTTTATTTTTATACA<br>AAGCGTTTAAGTATTTCAATTGGGATTCATATGGCTCAAAATGGGCTCGTCGCATTGGTGCAGTTCAT<br>GATACCTGAAAAAGTAGTTGAGGAATCTTTAAAAAATGCACAATTGATTCACTATTTCCTTATCTTCT<br>TTTAA |
| | Translated nucleotide sequence | MNRILVSVLTIVLYLLAQFAPAILNQLGLISHHQNQLELMKQLIHIQLIGFIIAAILILIMQIRVKNP<br>LQFELPPKEPKRYIVPWILAGLAIVLIAQIIVNVISVFLLGSNPASENTMRLMKIAKQMPIFILLIAI<br>IGPLLEEFVFRKVLFGELYQLLKGSKSLRFIIASIISSAIFAIAHMDFSHFLAYFIMGIIFSSFYFYT<br>KRLSISIGIHMAQNGLVALVQFMIPEKVVEESLKNAQLIHYFLIFF |
| SC30 | Nucleotide sequence | ATGAATCGAATTCTCGTTTCTGTTCTAACGATCGTTTTATATTTACTTGCTCAATTTGCACCTGCTAT<br>TCTCAATCAATTGGGCTTAATTTCTCAACATCAAAATCAGTTAGAACTTATGAAACAACTTATACATA<br>TTCAATTAATTGGTTTTATTATTGCCGCAATACTTATCTTAATGATGCAAATCCGAGTTAAAAACCCT<br>CTAAAATTTGAGCTTCCACCTAAAGAACCTAAACGCTATATTGTCCCTTGGATTCTTGCAGGTCTTGC<br>CATTGTCTTAATCGCTCAGATTATAGTGAATGTGATTAGCGTCTTCTTATTAGGTAGCAATCCCGCAA<br>GCGAAAATACGATGCGCTTAATGAAGATTGCGAAACAAATGCCGATCTTTATTTTACTCATTGCAATA<br>ATTGGCCCGCTACTTGAAGAATTTGTTTTTAGAAAAGTGTTATTTGGTGAATTATATCAGGTGCTAAA<br>AGGGTCTAAAACATTACGTTTTATCATAGCGAGTATCATCAGTTCAGCTATTTTTGCGATTGCACATA<br>TGGATTTTTCTCATTTTTTAGCTTACTTCATTATGGGAATTATTTTCTCTAGTTTTTATTTTTATACA<br>AAGCGTTTAAGTATTTCCATTGGGATTCATATGGCTCAAAATGGGCTCGTCGCATTGGTGCAGTTCAT<br>GATACCTGAAAAAGTAGTTGAGGAATCTTTAAAAAATGCACAATTGATTCACTATTTCCTTATTTTCT<br>TTTAA |
| | Translated nucleotide sequence | MNRILVSVLTIVLYLLAQFAPAILNQLGLISQHQNQLELMKQLIHIQLIGFIIAAILILMMQIRVKNP<br>LKFELPPKEPKRYIVPWILAGLAIVLIAQIIVNVISVFLLGSNPASENTMRLMKIAKQMPIFILLIAI<br>IGPLLEEFVFRKVLFGELYQVLKGSKTLRFIIASIISSAIFAIAHMDFSHFLAYFIMGIIFSSFYFYT<br>KRLSISIGIHMAQNGLVALVQFMIPEKVVEESLKNAQLIHYFLIFF |
| SC31 | Nucleotide sequence | ATGAATCGAATTCTCGTTTCTGTTCTAACAATCGTTTTATATTTACTTGCTCAATTTGCACCTGCTAT<br>CCTCAATCAATTGGGCTTAATTTCTCATCATCAAAATCAGTTAGAACTTATGAAACAACTTATACATA<br>TTCAATTAATTGGTTTTATTATTGCCGCAATACTTATCTTAATCATGCAAATCCGGGTTAAAAACCCT<br>TTACAATTTGAGCTTCCACCTAAAGAACCTAAACGCTATATTGTTCCTTGGATTCTTGCAGGTCTTGC<br>CATTGTCTTAATCGCTCAGATTATAGTGAATGTGATTAGCGTCTTCTTATTAGGTAGCAATCCCGCAA<br>GCGAAAATACAATGCGCTTAATGAAGATTGCGAAACAAATGCCGATCTTTATTTTACTCATTGCTATA<br>ATTGGCCCGCTACTTGAAGAATTTGTTTTTAGAAAAGTGTTATTTGGTGAATTATATCAGTTGCTAAA<br>AGGGTCTAAATCATTACGTTTTATCATAGCGAGTATCATCAGTTCAGCTATTTTTGCGATCGCACATA<br>TGGATTTTTCTCATTTTTTAGCTTACTTTATTATGGGAATTATTTTCTCTAGTTTTTATTTTTATACA<br>AAGCGTTTAAGTATTTCAATTGGGATTCATATGGCTCAAAATGGGCTCGTCGCATTGGTGCAGTTCAT<br>GATACCTGAAAAAGTAGTTGAGGAATCTTTAAAAAATGCACAATTGATTCACTATTTCCTTATCTTCT<br>TTTAA |
| | Translated nucleotide sequence | MNRILVSVLTIVLYLLAQFAPAILNQLGLISHHQNQLELMKQLIHIQLIGFIIAAILILIMQIRVKNP<br>LQFELPPKEPKRYIVPWILAGLAIVLIAQIIVNVISVFLLGSNPASENTMRLMKIAKQMPIFILLIAI<br>IGPLLEEFVFRKVLFGELYQLLKGSKSLRFIIASIISSAIFAIAHMDFSHFLAYFIMGIIFSSFYFYT<br>KRLSISIGIHMAQNGLVALVQFMIPEKVVEESLKNAQLIHYFLIFF |

| | | |
|---|---|---|
| SC32 | Nucleotide sequence | ATGAATCGAATTCTCGTTTCTGTTCTAACAATCGTTTTATATTTACTTGCTCAATTTGCACCTGCTAT<br>CCTCAATCAATTGGGCTTAATTTCTCATCATCAAAATCAGTTAGAACTTATGAAACAACTTATACATA<br>TTCAATTAATTGGTTTTATTATTGCCGCAATACTTATCTTAATCATGCAAATCCGGGTTAAAAACCCT<br>TTACAATTTGAGCTTCCACCTAAAGAACCTAAACGCTATATTGTTCCTTGGATTCTTGCAGGTCTTGC<br>CATTGTCTTAATCGCTCAGATTATAGTGAATGTGATTAGCGTCTTCTTATTAGGTAGCAATCCCGCAA<br>GCGAAAATACAATGCGCTTAATGAAGATTGCGAAACAAATGCCGATCTTTATTTTACTCATTGCTATA<br>ATTGGCCCGCTACTTGAAGAATTTGTTTTTAGAAAAGTGTTATTTGGTGAATTATATCAGTTGCTAAA<br>AGGGTCTAAATCATTACGTTTTATCATAGCGAGTATCATCAGTTCAGCTATTTTTGCGATCGCACATA<br>TGGATTTTTCTCATTTTTTAGCTTACTTTATTATGGGAATTATTTTCTCTAGTTTTTATTTTTATACA<br>AAGCGTTTAAGTATTTCAATTGGGATTCATATGGCTCAAAATGGGCTCGTCGCATTGGTGCAGTTCAT<br>GATACCTGAAAAAGTAGTTGAGGAATCTTTAAAAAATGCACAATTGATTCACTATTTCCTTATCTTCT<br>TTTAA |
| | Translated nucleotide sequence | MNRILVSVLTIVLYLLAQFAPAILNQLGLISHHQNQLELMKQLIHIQLIGFIIAAILILIMQIRVKNP<br>LQFELPPKEPKRYIVPWILAGLAIVLIAQIIVNVISVFLLGSNPASENTMRLMKIAKQMPIFILLIAI<br>IGPLLEEFVFRKVLFGELYQLLKGSKSLRFIIASIISSAIFAIAHMDFSHFLAYFIMGIIFSSFYFYT<br>KRLSISIGIHMAQNGLVALVQFMIPEKVVEESLKNAQLIHYFLIFF |
| SC33 | Nucleotide sequence | ATGAATCGAATTCTCGTTTCTGTTCTAACAATCGTTTTATATTTACTTGCTCAATTTGCACCTGCTAT<br>CCTCAATCAATTGGGCTTAATTTCTCATCATCAAAATCAGTTAGAACTTATGAAACAACTTATACATA<br>TTCAATTAATTGGTTTTATTATTGCCGCAATACTTATCTTAATCATGCAAATCCGGGTTAAAAACCCT<br>TTACAATTTGAGCTTCCACCTAAAGAACCTAAACGCTATATTGTTCCTTGGATTCTTGCAGGTCTTGC<br>CATTGTCTTAATCGCTCAGATTATAGTGAATGTGATTAGCGTCTTCTTATTAGGTAGCAATCCCGCAA<br>GCGAAAATACAATGCGCTTAATGAAGATTGCGAAACAAATGCCGATCTTTATTTTACTCATTGCTATA<br>ATTGGCCCGCTACTTGAAGAATTTGTTTTTAGAAAAGTGTTATTTGGTGAATTATATCAGTTGCTAAA<br>AGGGTCTAAATCATTACGTTTTATCATAGCGAGTATCATCAGTTCAGCTATTTTTGCGATCGCACATA<br>TGGATTTTTCTCATTTTTTAGCTTACTTTATTATGGGAATTATTTTCTCTAGTTTTTATTTTTATACA<br>AAGCGTTTAAGTATTTCAATTGGGATTCATATGGCTCAAAATGGGCTCGTCGCATTGGTGCAGTTCAT<br>GATACCTGAAAAAGTAGTTGAGGAATCTTTAAAAAATGCACAATTGATTCACTATTTCCTTATCTTCT<br>TTTAA |
| | Translated nucleotide sequence | MNRILVSVLTIVLYLLAQFAPAILNQLGLISHHQNQLELMKQLIHIQLIGFIIAAILILIMQIRVKNP<br>LQFELPPKEPKRYIVPWILAGLAIVLIAQIIVNVISVFLLGSNPASENTMRLMKIAKQMPIFILLIAI<br>IGPLLEEFVFRKVLFGELYQLLKGSKSLRFIIASIISSAIFAIAHMDFSHFLAYFIMGIIFSSFYFYT<br>KRLSISIGIHMAQNGLVALVQFMIPEKVVEESLKNAQLIHYFLIFF |
| SC34 | Nucleotide sequence | ATGAATCGAATTCTCGTTTCTGTTCTAACGATCGTTTTATATTTACTTGCTCAATTTGCACCTGCTAT<br>TCTCAATCAATTGGGCTTAATTTCTCAACATCTAAATCAGTTAGAACTTATGAAACAACTTATACATA<br>TTCAATTAATTGGTTTTATTATTGCCGCAATACTTATCTTAATGATGCAAATCCGGGTTAAAAACCCT<br>CTAAAATTTGAGCTTCCACCTAAAGAACCTAAACGCTATATTGTTCCTTGGATTCTTGCAGGTCTTGC<br>TATTGTCTTAATCGCTCAGATTATAGTGAATGTGATTAGCGTCTTCTTGTTAGGTAGCAATCCCGCAA<br>GCGAAAATACGATGCGCTTAATGAAGATTGCGAAACAAATGCCGATTTTTATTTTACTCATTGCAATT<br>ATCGGTCCGCTACTTGAAGAATTTGTTTTTAGAAAAGTGTTATTTGGTGAATTATATCAGGTGCTAAA<br>AGGGTCTAAAACATTACGTTTTATCATAGCGAGTATCATCAGTTCAGCTATTTTTGCGATTGCACATA<br>TGGATTTTTCTCATTTTTTAGCTTACTTCATTATGGGAATTATTTTCTCTAGTTTTTATTTTTATACA<br>AAGCGTTTAAGTATTTCCATTGGGATTCATATGGCTCAAAATGGGCTCGTCGCATTGGTGCAGTTCAT<br>GATACCTGAAAAAGTAGTTGAGGAATCTTTAAAAAATGCACAATTGATTCACTACTTCCTTATTTTCT<br>TTTAA |
| | Translated nucleotide sequence | MNRILVSVLTIVLYLLAQFAPAILNQLGLISQHLNQLELMKQLIHIQLIGFIIAAILILMMQIRVKNP<br>LKFELPPKEPKRYIVPWILAGLAIVLIAQIIVNVISVFLLGSNPASENTMRLMKIAKQMPIFILLIAI<br>IGPLLEEFVFRKVLFGELYQVLKGSKTLRFIIASIISSAIFAIAHMDFSHFLAYFIMGIIFSSFYFYT<br>KRLSISIGIHMAQNGLVALVQFMIPEKVVEESLKNAQLIHYFLIFF |

**Table S6. *S. chromogenes agrC* sequence from whole-genome sequencing of selected isolates**

| Isolate ID | Sequence type | Sequence |
| --- | --- | --- |
| SC08 | Nucleotide sequence | TTGGAAATTCTAAATATTATTTTTATTACCGTTTTCCAAGTTTGTGTCTATTTTGCTGTAATAAATAT<br>TATCATAATCGAAAAAATAAATTACAATCTCAGGGATTATCTTTCTATTATTATAGGAGTGGTAATCC<br>CTAGTACTGTTTTATTCATATTTTTTGGAAGAAATAGTCTAATTGCTTTAGTGGTAGGTTACCTCATT<br>TTCTTTTATTGCAAAAAGAAAGTTATTGGTTTAATTGCTGTTTTATCGAGTGTTTTAATTCTTGTCGT<br>TTGTGACTTTATGGCAACTTGGTTTTACTATTATATCAATGAATTAACGGTACACCCTACTATCTTAT<br>ATTTAATTTATTCATTTGTCTTCACTTTACTAGCATTTATTACTGCTTTAATAGTAAGACTATTAATG<br>ACTAAGTTAAAATATACATGGCTATATGGGAACAAAATATATTTAATGACATTGATGATTTGTTTATT<br>AACATTTTTCGTTGTTCTATTTATATTTCTCCCTACTCAAGTAGAAACAATGGCGGAATATAAAATCA<br>TCGGTATTTTCTACTTCACCTTTGTCGCTATTTTTATCGCAGTATTATTATTAGTCACAATCACAACG<br>TCGCGAGAAATTAATTATCGTAGAAGTCGTCAAGAAGTTGAAGATTATTATAATTACACACTTCGCAT<br>TGAAGAAGTCAATAAGAGAATGCGTAAATTTAGACATGATTATATTAACATTTTGTCTACAATGTCAG<br>AGTATTTGCGTGAGGATGATCTCGAAGGATTGAAAGCTTATTACGACAAGCATATTATCCCACTAAAA<br>GATCATTTTGAAGCAAATACGTTGAAGTTGAACGGTGTTGAAAATCTAAAAGTTAAAGAAATTAAAGG<br>TGTAATAACGACCAAAATTTTACAAGCACAAGAACGTAAAATTGAAATCAGTGTTGAAGTCGCTGATG<br>AAATCAATCAAATTAATATGGAAATGATTGATTTAAGTCGTGTCTTAGGGATCATTATGGATAATGCG<br>ATTGAAGCTTCCATGAATGTCGAAGAACCTATGATTCAAATTGCATTCATTAAAACTGATCAATCCGT<br>GCTCATCATTATTATGAATAAAGCACCCGAAAACCTTCCAAAATTACATACATTGTACCAAGAAGGGT<br>TTTCAACAAAAGGTAAAGATCGAGGTTTAGGTTTATCTACTTTAAAAGAAATTACAGATAGTAAAAGG<br>AATGTATTTTTAGAAACTACGATTGAAAATAACTACTTTATTCAAAAATTAGAAATCATGAATAGTGA<br>TGATTAA |
| | Translated nucleotide sequence | MEILNIIFITVFQVCVYFAVINIIIIEKINYNLRDYLSIIIGVVIPSTVLFIFFGRNSLIALVVGYLI<br>FFYCKKKVIGLIAVLSSVLILVVCDFMATWFYYYINELTVHPTILYLIYSFVFTLLAFITALIVRLLM<br>TKLKYTWLYGNKIYLMTLMICLLTFFVVLFIFLPTQVETMAEYKIIGIFYFTFVAIFIAVLLLVTITT<br>SREINYRRSRQEVEDYYNYTLRIEEVNKRMRKFRHDYINILSTMSEYLREDDLEGLKAYYDKHIIPLK<br>DHFEANTLKLNGVENLKVKEIKGVITTKILQAQERKIEISVEVADEINQINMEMIDLSRVLGIIMDNA<br>IEASMNVEEPMIQIAFIKTDQSVLIIIMNKAPENLPKLHTLYQEGFSTKGKDRGLGLSTLKEITDSKR<br>NVFLETTIENNYFIQKLEIMNSDD |
| SC16 | Nucleotide sequence | TTGGAAATTCTTAACAGCATTTGCCTTGCTATATTTCAAGTAATCGTATTTTTCATAGTAGTAAATGT<br>CATTATAATAGAAAAAATAAAATATAGCCTTTGGGATTACATAGCTCTATTAATTGGAGTAGTAATCC<br>CTTCTGTTGTTTTGTTTGTATTTTTTGAAAGAAAGAGCTTACTATGCTTAGTAATTGGTTTACTAATC<br>TTTTTCTACTATAAGAAAAAGATGATAGGTATTATAGCTGTATTATCAAGCGTATTACTACTTGTTAT<br>TTGCGATTTTTTTGCAACTTGGTTTTATTATTACATTAATGGTTTGACTGTACATCCAACCATACTTT<br>TTATTATTTATTCCTTTGTTTTTGCACTTATTGCTGTTATTACAGCCCTTGTTGTAAGGCTTTTAATG<br>ATTAAACTGAAGTATACATGGCTATACGGAAATAAAGTTTACCTAATGATATTGATGATTTGTCTTTT<br>AATATTTTTCTTAACGATGTTCTTTTTCTTGCCAGATCAAGTCTCTGGCGTAGCAGAATTTAAAATCA<br>TCGGTATTTTCTACTTCACCTTTGTCGCTATTTTTATCGCAATATTATTATTAGTCACAATCACAACG<br>TCACGAGAAATTAATTATCGTAGAAGTCGTCAAGAAGTTGAAGATTATTATAATTACACACTTCGCAT<br>TGAAGAAGTCAATAAGAGAATGCGTAAATTTAGACATGATTATATTAACATTTTGTCTACAATGTCAG<br>AGTATTTGCGTGAGGATGATCTCGAAGGATTGAAAGCTTATTACGACAAGCATATTATCCCACTAAAA<br>GATCATTTTGAAGCAAATACGTTGAAGTTGAACGGTGTTGAAAATCTAAAAGTTAAAGAAATTAAAGG<br>TGTAATAACGACCAAAATTTTACAAGCACAAGAACGTAAAATTGAAATCAGTGTTGAAGTCGCTGATG<br>AAATCAATCAAATTAATATGGAAATGATTGATTTAAGTCGAGTCTTAGGGATCATTATGGATAATGCG<br>ATTGAAGCTTCCATGAATGTCGAAGAACCTATGATTCAAATTGCATTCATTAAAACTGATCAATCCGT<br>GCTCATCATTATTATGAATAAAGCACCCGAAAACCTTCCAAAATTACATACATTGTACCAAGAAGGGT<br>TTTCAACTAAAGGTAAAGATCGAGGTTTAGGTTTATCTACTTTAAAAGAAATTACAGATAGTAAAAGG<br>AATGTATTTTTAGAAACTACGATTGAAAATAACTACTTTATTCAAAAATTAGAAATCATGAATAGTGA<br>TGATTAA |
| | Translated nucleotide sequence | MEILNSICLAIFQVIVFFIVVNVIIIEKIKYSLWDYIALLIGVVIPSVVLFVFFERKSLLCLVIGLLI<br>FFYYKKKMIGIIAVLSSVLLLVICDFFATWFYYYINGLTVHPTILFIIYSFVFALIAVITALVVRLLM<br>IKLKYTWLYGNKVYLMILMICLLIFFLTMFFFLPDQVSGVAEFKIIGIFYFTFVAIFIAILLLVTITT<br>SREINYRRSRQEVEDYYNYTLRIEEVNKRMRKFRHDYINILSTMSEYLREDDLEGLKAYYDKHIIPLK<br>DHFEANTLKLNGVENLKVKEIKGVITTKILQAQERKIEISVEVADEINQINMEMIDLSRVLGIIMDNA<br>IEASMNVEEPMIQIAFIKTDQSVLIIIMNKAPENLPKLHTLYQEGFSTKGKDRGLGLSTLKEITDSKR<br>NVFLETTIENNYFIQKLEIMNSDD |
| SC20 | Nucleotide sequence | TTGGAAATTCTTAACAGCATTTGCCTTGCTATATTTCAAGTAATCGTATTTTTCATAGTAGTAAATGT<br>CATTATAATAGAAAAAATAAAATATAGCCTTTGGGATTACATAGCTCTATTAATTGGAGTAGTAATCC<br>CTTCTGTTGTTTTGTTTGTATTTTTTGAAAGAAAGAGCTTACTATGCTTAGTAATTGGTTTACTAATC<br>TTTTTCTACTATAAGAAAAAGATGATAGGTATTATAGCTGTATTATCAAGCGTATTACTACTTGTTAT<br>TTGCGATTTTTTTGCAACTTGGTTTTATTATTACATTAATGGTTTGACTGTACATCCAACCATACTTT |

| | | |
|---|---|---|
| SC20 | | TTATTATTTATTCCTTTGTTTTTGCACTTATTGCTGTTATTACAGCCCTTGTTGTAAGGCTTTTAATG<br>ATTAAACTGAAGTATACATGGCTATACGGAAATAAAGTTTACCTAATGATATTGATGATTTGTCTTTT<br>AATATTTTTCTTAACGATGTTCTTTTTCTTGCCAGATCAAGTCTCTGGCGTAGCAGAATTTAAAATCA<br>TCGGTATTTTCTACTTCACCTTTGTCGCTATTTTTATCGCAATATTATTATTAGTCACAATCACAACG<br>TCACGAGAAATTAATTATCGTAGAAGTCGTCAAGAAGTTGAAGATTATTATAATTACACACTTCGCAT<br>TGAAGAAGTCAATAAGAGAATGCGTAAATTTAGACATGATTATATTAACATTTTGTCTACAATGTCAG<br>AGTATTTGCGTGAGGATGATCTCGAAGGATTGAAAGCTTATTACGACAAGCATATTATCCCACTAAAA<br>GATCATTTTGAAGCAAATACGTTGAAGTTGAACGGTGTTGAAAATCTAAAAGTTAAAGAAATTAAAGG<br>TGTAATAACGACCAAAATTTTACAAGCACAAGAACGTAAAATTGAAATCAGTGTTGAAGTCGCTGATG<br>AAATCAATCAAATTAATATGGAAATGATTGATTTAAGTCGAGTCTTAGGGATCATTATGGATAATGCG<br>ATTGAAGCTTCCATGAATGTCGAAGAACCTATGATTCAAATTGCATTCATTAAAACTGATCAATCCGT<br>GCTCATCATTATTATGAATAAAGCACCCGAAAACCTTCCAAAATTACATACATTGTACCAAGAAGGGT<br>TTTCAACTAAAGGTAAAGATCGAGGTTTAGGTTTATCTACTTTAAAAGAAATTACAGATAGTAAAAGG<br>AATGTATTTTTAGAAACTACGATTGAAAATAACTACTTTATTCAAAAATTAGAAATCATGAATAGTGA<br>TGATTAA |
| | Translated nucleotide sequence | MEILNSICLAIFQVIVFFIVVNVIIIEKIKYSLWDYIALLIGVVIPSVVLFVFFERKSLLCLVIGLLI<br>FFYYKKKMIGIIAVLSSVLLLVICDFFATWFYYYINGLTVHPTILFIIYSFVFALIAVITALVVRLLM<br>IKLKYTWLYGNKVYLMILMICLLIFFLTMFFFLPDQVSGVAEFKIIGIFYFTFVAIFIAILLLVTITT<br>SREINYRRSRQEVEDYYNYTLRIEEVNKRMRKFRHDYINILSTMSEYLREDDLEGLKAYYDKHIIPLK<br>DHFEANTLKLNGVENLKVKEIKGVITTKILQAQERKIEISVEVADEINQINMEMIDLSRVLGIIMDNA<br>IEASMNVEEPMIQIAFIKTDQSVLIIIMNKAPENLPKLHTLYQEGFSTKGKDRGLGLSTLKEITDSKR<br>NVFLETTIENNYFIQKLEIMNSDD |
| SC30 | Nucleotide sequence | TTGGAAATTCTAAATATTATTTTTATCACCGTTTTCCAAGTTTGTGTCTATTTTGCTATAATAAATAT<br>TATCATAATCGAAAAAATAAATTACAATCTCAGGGATTATCTTTCTATTATTATAGGAGTGGTAATCC<br>CTAGTACTGTTTTATTCATATTTTTTGGAAGAAATAGTCTAATTGCTTTAGTGGTAGGTTACCTCATT<br>TTCTTTTATTACAAAAAGAAAGTTATTGGTTTAATTGCTGTTTTATCGAGTGTTTTAATTCTTGTCGT<br>TTGTGACTTTATGGCAACTTGGTTTTACTATTATATCAATGAATTAACGGTACACCCTACTATCTTAT<br>ATTTAATTTATTCATTTGTCTTCACTTTACTAGCATTTATTACTGCTTTAATAGTAAGACTATTAATG<br>ACTAAGTTAAAATATACATGGCTATATGGGAACAAAATATATTTAATGACATTGATGATTTGTTTATT<br>AACATTTTTCGTTGTTCTATTTATATTTCTCCCTACTCAAGTAGACACAATGGCGGAATATAAAATCA<br>TCGGTATTTTCTACTTCACCTTTGTCGCTATTTTTATCGCAGTATTATTATTAGTCACAATCACAACG<br>TCACGAGAAATTAATTATCGTAGAAGTCGTCAAGAAGTTGAAGATTATTATAATTACACACTTCGCAT<br>TGAAGAAGTCAATAAGAGAATGCGTAAATTTAGACATGATTATATTAACATTTTGTCTACAATGTCAG<br>AGTATTTGCGTGAGGATGATCTCGAAGGATTGAAAGCTTATTACGACAAGCATATTATCCCACTAAAA<br>GATCATTTTGAAGCAAATACGTTGAAGTTGAACGGTGTTGAAAATCTAAAAGTTAAAGAAATTAAAGG<br>TGTAATAACGACCAAAATTTTACAAGCACAAGAACGTAAAATTGAAATCAGTGTGGAAGTCGCTGATG<br>AAATCAATCAAATTAATATGGAAATGATTGATTTAAGTCGTGTCTTAGGCATCATTATGGATAATGCG<br>ATTGAAGCCTCCATGAATGTCGAGGAACCCATGATTCAAATTGCATTCATTAAAACTGACCAATCCGT<br>GCTCATCATTATTATGAATAAAGCACCCGAAAACCTTCCGAAATTACATACATTGTATCAAGAAGGGT<br>TTTCAACAAAAGGTAAAGATCGAGGTTTAGGTTTATCTACTTTAAAAGAAATTACAGATAGTAAAAGG<br>AATGTATTTTTAGAAACTACGATTGAAAATAACTACTTTATTCAAAAATTAGAAATCATGAATAGTGA<br>TGATTAA |
| | Translated nucleotide sequence | MEILNIIFITVFQVCVYFAIINIIIIEKINYNLRDYLSIIIGVVIPSTVLFIFFGRNSLIALVVGYLI<br>FFYYKKKVIGLIAVLSSVLILVVCDFMATWFYYYINELTVHPTILYLIYSFVFTLLAFITALIVRLLM<br>TKLKYTWLYGNKIYLMTLMICLLTFFVVLFIFLPTQVDTMAEYKIIGIFYFTFVAIFIAVLLLVTITT<br>SREINYRRSRQEVEDYYNYTLRIEEVNKRMRKFRHDYINILSTMSEYLREDDLEGLKAYYDKHIIPLK<br>DHFEANTLKLNGVENLKVKEIKGVITTKILQAQERKIEISVEVADEINQINMEMIDLSRVLGIIMDNA<br>IEASMNVEEPMIQIAFIKTDQSVLIIIMNKAPENLPKLHTLYQEGFSTKGKDRGLGLSTLKEITDSKR<br>NVFLETTIENNYFIQKLEIMNSDD |

**Table S7. *S. chromogenes agrA* sequence from whole-genome sequencing of selected isolates**

| Isolate ID | Sequence type | Sequence |
|---|---|---|
| SC08 | Nucleotide sequence | TTGAAAATTTTAATTTGTGAAGATGATCCTAAACAAAGAGAACGAATGGAATCCATCATTCGAAATTA<br>TATTATGATTGAAGAAAAACCTATGGAAATTGAAATTTCGACGAGTGATCCCTATGCTTTGCTCGAAG<br>CTTCTAAAAACATGAATGATATCGGTTGTTATTTTTTAGATATTCAACTCGAGTCTGATATTAATGGG<br>ATTAAGTTAGGAAGCGAAATTAGAAAACATGATCCTGTTGGTAATATTATTTTCGTTACAAGTCATAG<br>TGAATTAACCTATCTAACATTCGTATACAAGTTGGCGGCCATGGATTTTATTTTTAAAGATGACGTCG<br>ATGAGTTACGCACGCGAGTCATTGATTGTCTTGAAACAGCTTTAAAACGTCTTGATTTGCTTACGAAA<br>GATAATACGGTTGAAACAATGGAATTAAAACAAGGGAGCAATTCTGTTTATGTGAATTACGACGATGT<br>TATGTTTTTTGAATCCTCTCCAAAGTCACATCGTCTTATTGCACATTTAGATAATCGTCAAATTGAAT<br>TTTATGGGAATTTAAGAGAATTAGCACAAATCGATGATCGTTTTTTCCGATGTCATAATAGTTTTGTC<br>TTAAATCGCCACAATATCACGCATGTGGATGCAAAAGATCGAATTGTCTATTTTAAAAATGATGAGTT<br>TTGCTATGTCTCTGTAAGAAACATTAAGAAAATCAAAAATTAA |
| | Translated nucleotide sequence | MKILICEDDPKQRERMESIIRNYIMIEEKPMEIEISTSDPYALLEASKNMNDIGCYFLDIQLESDING<br>IKLGSEIRKHDPVGNIIFVTSHSELTYLTFVYKLAAMDFIFKDDVDELRTRVIDCLETALKRLDLLTK<br>DNTVETMELKQGSNSVYVNYDDVMFFESSPKSHRLIAHLDNRQIEFYGNLRELAQIDDRFFRCHNSFV<br>LNRHNITHVDAKDRIVYFKNDEFCYVSVRNIKKIKN |
| SC16 | Nucleotide sequence | TTGAAAATTTTAATTTGTGAAGATGATCCTAAACAAAGAGAACGAATGGAATCCATCATTCGAAATTA<br>TATTATGATTGAAGAAAAACCTATGGAAATTGAAATTTCGACGAGTGATCCCTATGCTTTACTCGAAG<br>CTTCTAAAAACATGAATGATATTGGTTGTTATTTTTTAGATATTCAACTCGAGTCTGATATTAATGGG<br>ATTAAGTTAGGAAGCGAAATTAGAAAACATGATCCTGTTGGTAATATTATTTTCGTTACAAGTCATAG<br>TGAATTAACCTATTTAACATTCGTATACAAATTGGCGGCCATGGATTTTATTTTTAAAGATGATGTCG<br>ATGAGTTACGCACGCGAGTCATTGATTGTCTTGAAACAGCTTTAAAACGTCTTGATTTGCTTACTAAA<br>GATAATACGGTTGAAACAATGGAATTAAAACAAGGGAGCAATTCTGTTTATGTGAATTACGACGATGT<br>TATGTTTTTTGAATCCTCTCCAAAATCACATCGTCTTATTGCACATTTAGATAATCGTCAAATTGAAT<br>TTTATGGGAATTTAAGAGAATTAGCACAAATCGATGATCGTTTTTTCCGTTGTCATAATAGTTTTGTC<br>TTAAATCGCCACAATATCACGCATGTGGATGCAAAAGATAGAATTGTCTATTTTAAAAATGATGAGTT<br>TTGCTATGTCTCTGTAAGAAACATTAAGAAAATCAAAAATTAA |
| | Translated nucleotide sequence | MKILICEDDPKQRERMESIIRNYIMIEEKPMEIEISTSDPYALLEASKNMNDIGCYFLDIQLESDING<br>IKLGSEIRKHDPVGNIIFVTSHSELTYLTFVYKLAAMDFIFKDDVDELRTRVIDCLETALKRLDLLTK<br>DNTVETMELKQGSNSVYVNYDDVMFFESSPKSHRLIAHLDNRQIEFYGNLRELAQIDDRFFRCHNSFV<br>LNRHNITHVDAKDRIVYFKNDEFCYVSVRNIKKIKN |
| SC20 | Nucleotide sequence | TTGAAAATTTTAATTTGTGAAGATGATCCTAAACAAAGAGAACGAATGGAATCCATCATTCGAAATTA<br>TATTATGATTGAAGAAAAACCTATGGAAATTGAAATTTCGACGAGTGATCCCTATGCTTTACTCGAAG<br>CTTCTAAAAACATGAATGATATTGGTTGTTATTTTTTAGATATTCAACTCGAGTCTGATATTAATGGG<br>ATTAAGTTAGGAAGCGAAATTAGAAAACATGATCCTGTTGGTAATATTATTTTCGTTACAAGTCATAG<br>TGAATTAACCTATTTAACATTCGTATACAAATTGGCGGCCATGGATTTTATTTTTAAAGATGATGTCG<br>ATGAGTTACGCACGCGAGTCATTGATTGTCTTGAAACAGCTTTAAAACGTCTTGATTTGCTTACTAAA<br>GATAATACGGTTGAAACAATGGAATTAAAACAAGGGAGCAATTCTGTTTATGTGAATTACGACGATGT<br>TATGTTTTTTGAATCCTCTCCAAAATCACATCGTCTTATTGCACATTTAGATAATCGTCAAATTGAAT<br>TTTATGGGAATTTAAGAGAATTAGCACAAATCGATGATCGTTTTTTCCGTTGTCATAATAGTTTTGTC<br>TTAAATCGCCACAATATCACGCATGTGGATGCAAAAGATAGAATTGTCTATTTTAAAAATGATGAGTT<br>TTGCTATGTCTCTGTAAGAAACATTAAGAAAATCAAAAATTAA |
| | Translated nucleotide sequence | MKILICEDDPKQRERMESIIRNYIMIEEKPMEIEISTSDPYALLEASKNMNDIGCYFLDIQLESDING<br>IKLGSEIRKHDPVGNIIFVTSHSELTYLTFVYKLAAMDFIFKDDVDELRTRVIDCLETALKRLDLLTK<br>DNTVETMELKQGSNSVYVNYDDVMFFESSPKSHRLIAHLDNRQIEFYGNLRELAQIDDRFFRCHNSFV<br>LNRHNITHVDAKDRIVYFKNDEFCYVSVRNIKKIKN |
| SC30 | Nucleotide sequence | TTGAAAATTTTAATTTGTGAAGATGATCCTAAACAAAGAGAACGAATGGAATCCATCATTCGAAATTA<br>TATTATGATTGAAGAAAAACCTATGGAAATTGAAATTTCGACGAGTGATCCCTATGCTTTACTCGAAG<br>CTTCTAAAAACATGAATGATATCGGTTGTTATTTTTTAGATATTCAACTCGAGTCTGATATTAATGGG<br>ATTAAGTTAGGAAGCGAAATTAGAAAACATGATCCTGTTGGTAATATTATTTTCGTTACAAGTCATAG<br>TGAATTAACCTATTTAACATTCGTATACAAATTGGCGGCCATGGATTTTATTTTTAAAGATGATGTCG<br>ATGAGTTACGCACGCGCGTCATTGATTGTCTTGAAACAGCTTTAAAACGTCTTGATTTGCTTACTAAA<br>GATAATACGGTTGAAACAATGGAATTAAAACAAGGGAGCAATTCTGTTTATGTGAATTACGACGATGT<br>TATGTTTTTTGAATCCTCTCCAAAATCACATCGTCTTATTGCACACTTAGATAATCGTCAAATTGAGT<br>TTTATGGGAATTTAAGAGAATTAGCACAAATCGATGATCGTTTTTTCCGTTGTCATAATAGTTTTGTC<br>TTAAATCGCCACAATATCACGCATGTGGATGCAAAAGATCGAATTGTCTATTTTAAAAATGATGAGTT<br>TTGCTATGTCTCTGTAAGAAACATTAAGAAAATCAAAAATTAA |
| | Translated nucleotide sequence | MKILICEDDPKQRERMESIIRNYIMIEEKPMEIEISTSDPYALLEASKNMNDIGCYFLDIQLESDING<br>IKLGSEIRKHDPVGNIIFVTSHSELTYLTFVYKLAAMDFIFKDDVDELRTRVIDCLETALKRLDLLTK |

| | | |
|---|---|---|
| SC30 | | DNTVETMELKQGSNSVYVNYDDVMFFESSPKSHRLIAHLDNRQIEFYGNLRELAQIDDRFFRCHNSFV<br>LNRHNITHVDAKDRIVYFKNDEFCYVSVRNIKKIKN |

#### High-resolution mass spectrometry detection of intact *S. chromogenes* AIPs

**Table S8. FT-ICR-MS data from samples of supernatant from *S. chromogenes* isolates SC08 and SC16.**

| Isolate | AIP | Isotope | Theoretical $m/z$ $[M+H]^+$ | Observed $m/z$ $[M+H]^+$ | Mass error (ppm) | Resolving power | S/N |
|---|---|---|---|---|---|---|---|
| SC08 | $S_{ch}$AIP-$II_{11}$ | | 1188.4853 | 1188.4839 | -1.16 | 160154 | 89.5 |
| | | $+^{13}C_1$ | 1189.4882 | 1189.4875 | -0.56 | 159938 | 57.1 |
| | $S_{ch}$AIP-$II_{10}$ | | 1041.4159 | 1041.4170 | 0.17 | 193101 | 116.5 |
| | | $+^{13}C_1$ | 1042.4197 | 1042.4204 | 0.59 | 201184 | 54.1 |
| | $S_{ch}$AIP-$II_9$ | | 970.3793 | 970.3795 | -0.29 | 193041 | 576.6 |
| | | $+^{13}C_1$ | 971.3826 | 971.3825 | -0.10 | 193312 | 263.1 |
| | $S_{ch}$AIP-$II_8$ | | 899.3426 | 899.3424 | -0.25 | 300086 | 37.5 |
| | | $+^{13}C_1$ | 900.3455 | 900.3460 | 0.57 | 205017 | 13.6 |
| | $S_{ch}$AIP-$II_7$ | | 768.3021 | 768.3020 | -0.23 | 245498 | 44.8 |
| | | $+^{13}C_1$ | 769.3051 | 769.3055 | 0.48 | 237897 | 15.6 |
| SC16 | $S_{ch}$AIP-$III_9$ | | 981.4499 | 981.4498 | -0.07 | 176277 | 782.6 |
| | | $+^{13}C_1$ | 982.4528 | 982.4535 | 0.73 | 150610 | 310.4 |
| | $S_{ch}$AIP-$III_8$ | | 894.4178 | 894.4166 | -1.39 | 105718 | 77.7 |
| | | $+^{13}C_1$ | 895.4208 | 895.4193 | -1.61 | 106350 | 37.5 |
| | $S_{ch}$AIP-$III_7$ | | 781.3338 | 781.3325 | -1.64 | 169750 | 207.2 |
| | | $+^{13}C_1$ | 782.3367 | 782.3376 | 1.12 | 158612 | 68.2 |

**Table S9. FT-ICR-MS Acquisition parameters used for detection of *S. chromogenes* AIPs**

| | |
| --- | --- |
| **Source Gas Tune** | |
| Nebulizer | 0.5 Bar |
| Dry Gas | 4.0 L/min |
| Dry Temp. | 200 °C |
| **API Source** | |
| Capillary | 3500.0 V |
| End Plate Offset | -500.0 V |
| Laser Power (MALDI Lock-mass) | 6.0 lp |
| **Mode** | |
| TD (Acquisition) | 4M |
| *m/z* range | 150.5–4000.0 |
| Avg scans (SC08/SC16) | 434 / 512 |
| **Ion Transfer** | |
| Time of flight | 1.0 ms |
| Funnel RF Amplitude | 150.0 Vpp |
| Octopole Frequency | 1.0 MHz |
| Octopole RF Amplitude | 350.0 Vpp |
| Quadrupole Mass | 600.0 *m/z* |
| Collision Cell (Hexapole) DC Extract | 0.8 V |
| Coll. Cell RF Frequency | 1.0 MHz |
| Coll. Cell RF Amplitude | 1100.0 Vpp |
| **Analyzer** | |
| Front Trap Plate | 1.5 V |
| Back Trap Plate | 1.5 V |
| Sweep Excitation Power | 8.8 dB |

### Assessment of *agr*-regulated genes in AIP-treated *S. chromogenes*

**Table S10. Differential gene expression analysis of SC08 treated with $S_{ch}$AIP-$II_9$ (3) compared to untreated**

| locus_tag | $\log_2$ Fold-Change | $p\text{-value}_{adj}$ | product |
| --- | --- | --- | --- |
| SCHR_RS11590 | 8.457232001 | 8.64E-143 | beta-class phenol-soluble modulin |
| SCHR_RS12290 | 7.516077909 | 4.20E-10 | alpha-1/alpha-2 family phenol-soluble modulin |
| SCHR_RS11595 | 7.139222406 | 1.11E-111 | beta-class phenol-soluble modulin |
| SCHR_RS11600 | 5.847104904 | 3.11E-10 | beta-class phenol-soluble modulin |
| SCHR_RS08605 | 3.476762897 | 2.13E-179 | YSIRK-targeted triacylglycerol lipase |
| SCHR_RS07875 | 3.44636747 | 6.15E-248 | accessory gene regulator AgrB |
| SCHR_RS08445 | 2.215087038 | 1.33E-141 | YSIRK-targeted triacylglycerol lipase |
| SCHR_RS11625 | 2.089287572 | 3.42E-40 | cyclic lactone autoinducer peptide AgrD |
| SCHR_RS01590 | 1.966888435 | 4.17E-84 | M4 family metallopeptidase |
| SCHR_RS07870 | 1.63516349 | 1.33E-46 | quorum-sensing sensor histidine kinase AgrC |
| SCHR_RS11315 | 1.603002329 | 6.70E-12 | CapA family protein |
| SCHR_RS03350 | 1.506534402 | 1.36E-13 | M30 family zinc metallopeptidase |
| SCHR_RS11320 | 1.415869612 | 1.13E-05 | poly-gamma-glutamate biosynthesis protein PgsC |
| SCHR_RS11305 | 1.382821022 | 1.13E-09 | gamma-glutamyltransferase |
| SCHR_RS02200 | 1.37876204 | 1.90E-28 | ABC transporter ATP-binding protein |
| SCHR_RS11325 | 1.36359008 | 1.93E-05 | poly-gamma-glutamate synthase PgsB |
| SCHR_RS07865 | 1.357645566 | 4.07E-23 | quorum-sensing response regulator AgrA |
| SCHR_RS05615 | 1.172674594 | 2.58E-29 | PrsW family glutamic-type intramembrane protease |
| SCHR_RS01140 | 1.162740751 | 2.48E-13 | glycerophosphodiester phosphodiesterase |
| SCHR_RS02215 | 1.15232782 | 3.17E-33 | teichoic acid glycerol-phosphate primase TarB |
| SCHR_RS11640 | 1.129207632 | 0.01155745 | teichoic acid D-Ala incorporation-associated protein DltX |
| SCHR_RS02020 | 1.103966189 | 3.22E-07 | DoxX family protein |
| SCHR_RS11295 | 1.101975471 | 3.88E-18 | poly-gamma-glutamate hydrolase family protein |
| SCHR_RS07940 | 1.054320274 | 5.68E-24 | phenol-soluble modulin export ABC transporter ATP-binding protein PmtC |

| | | | |
|---|---|---|---|
| SCHR_RS01610 | 1.040784557 | 5.59E-05 | N-acetylmuramoyl-L-alanine amidase |
| SCHR_RS09845 | -1.000528633 | 1.71E-13 | Nramp family divalent metal transporter |
| SCHR_RS08235 | -1.024438728 | 7.01E-16 | monofunctional peptidoglycan glycosyltransferase SgtB |
| SCHR_RS07970 | -1.024712355 | 2.96E-08 | thioredoxin family protein |
| SCHR_RS09980 | -1.030298793 | 2.87E-05 | osmoprotectant ABC transporter substrate-binding protein |
| SCHR_RS07555 | -1.031767421 | 5.38E-06 | coagulase domain-containing protein |
| SCHR_RS04670 | -1.034313562 | 2.53E-25 | nucleotide exchange factor GrpE |
| SCHR_RS06450 | -1.03607581 | 2.51E-07 | bile acid:sodium symporter family protein |
| SCHR_RS09910 | -1.039081802 | 6.65E-09 | amino acid permease |
| SCHR_RS09990 | -1.044312956 | 9.72E-08 | betaine/proline/choline family ABC transporter ATP-binding protein |
| SCHR_RS07750 | -1.051163354 | 9.17E-14 | glutamate synthase subunit beta |
| SCHR_RS07295 | -1.067441702 | 1.47E-11 | carbon starvation protein A |
| SCHR_RS09985 | -1.085086419 | 6.00E-05 | ABC transporter permease |
| SCHR_RS04675 | -1.088022605 | 2.15E-23 | heat-inducible transcriptional repressor HrcA |
| SCHR_RS07805 | -1.090168372 | 7.58E-08 | biosynthetic-type acetolactate synthase large subunit |
| SCHR_RS08165 | -1.090496945 | 0.000284976 | hypothetical protein |
| SCHR_RS06895 | -1.096186852 | 1.56E-05 | L-serine ammonia-lyase, iron-sulfur-dependent, subunit alpha |
| SCHR_RS07880 | -1.098917862 | 9.68E-07 | carbon-nitrogen family hydrolase |
| SCHR_RS06965 | -1.104431557 | 1.26E-19 | MFS transporter |
| SCHR_RS07795 | -1.124320414 | 7.05E-08 | ketol-acid reductoisomerase |
| SCHR_RS08370 | -1.166153556 | 5.48E-25 | Ig-like domain-containing protein |
| SCHR_RS05325 | -1.233110056 | 6.00E-05 | acetoin utilization protein AcuC |
| SCHR_RS02750 | -1.255161834 | 3.27E-13 | CtsR family transcriptional regulator |
| SCHR_RS11160 | -1.289032981 | 1.34E-14 | BlaZ family penicillin-hydrolyzing class A beta-lactamase PC1 |
| SCHR_RS07810 | -1.319523954 | 7.79E-17 | dihydroxy-acid dehydratase |
| SCHR_RS02745 | -1.351871021 | 1.80E-32 | UvrB/UvrC motif-containing protein |
| SCHR_RS06890 | -1.370286248 | 0.00066864 | L-serine ammonia-lyase, iron-sulfur-dependent subunit beta |
| SCHR_RS02735 | -1.384120561 | 2.47E-51 | ATP-dependent Clp protease ATP-binding subunit |

| | | | |
|---|---|---|---|
| SCHR_RS07800 | -1.403674814 | 1.46E-05 | acetolactate synthase small subunit |
| SCHR_RS01120 | -1.408496215 | 1.38E-10 | signal peptidase I |
| SCHR_RS09030 | -1.422914212 | 2.10E-12 | sugar ABC transporter ATP-binding protein |
| SCHR_RS05320 | -1.461159448 | 0.021844591 | GNAT family N-acetyltransferase |
| SCHR_RS02740 | -1.504886466 | 6.07E-33 | protein arginine kinase |
| SCHR_RS08375 | -1.790079379 | 1.13E-09 | hypothetical protein |
| SCHR_RS06885 | -1.804860545 | 1.09E-18 | PTS sugar transporter subunit IIC |
| SCHR_RS09850 | -1.82614318 | 4.55E-16 | Hsp20/alpha crystallin family protein |
| SCHR_RS05315 | -1.939776492 | 1.10E-30 | acetate--CoA ligase |
| SCHR_RS06935 | -2.001845102 | 0.000104747 | pyruvate formate-lyase-activating protein |
| SCHR_RS11870 | -2.057273849 | 5.32E-61 | thrombospondin type 3 repeat-containing protein |
| SCHR_RS12235 | -2.063493092 | 1.91E-43 | YSIRK-type signal peptide-containing protein |
| SCHR_RS09025 | -2.089538593 | 5.20E-19 | ABC transporter permease subunit |
| SCHR_RS01075 | -2.189230947 | 5.12E-93 | ATP-dependent chaperone ClpB |
| SCHR_RS09095 | -2.285910198 | 1.78E-18 | malonate decarboxylase subunit alpha |
| SCHR_RS09020 | -2.450228635 | 5.19E-28 | D-ribose ABC transporter substrate-binding protein |
| SCHR_RS10290 | -2.921986603 | 9.91E-07 | NA |
| SCHR_RS11380 | -3.141114411 | 4.21E-05 | NA |
| SCHR_RS08310 | -3.18904224 | 0.000942772 | NA |
| SCHR_RS11400 | -3.343901053 | 0.000157334 | NA |
| SCHR_RS07760 | -3.474044605 | 8.22E-09 | NA |
| SCHR_RS05820 | -3.586926305 | 1.47E-06 | NA |
| SCHR_RS11090 | -3.862275075 | 6.88E-08 | NA |
| SCHR_RS11335 | -3.865392634 | 5.71E-23 | NA |
| SCHR_RS12005 | -3.882294414 | 1.62E-06 | NA |
| SCHR_RS10700 | -4.158860939 | 0.042312766 | NA |
| SCHR_RS09485 | -4.500316332 | 2.46E-09 | NA |

**Table S11. Differential gene expression analysis of SC16 treated with $S_{ch}$AIP-III$_9$ (6) compared to untreated**

| locus_tag | $\log_2$ Fold-Change | $p$-value$_{adj}$ | product |
| --- | --- | --- | --- |
| SCHR_RS01590 | 5.202535877 | 9.83E-99 | M4 family metallopeptidase |
| SCHR_RS11595 | 4.2116154 | 1.62E-53 | beta-class phenol-soluble modulin |
| SCHR_RS03350 | 4.001888796 | 1.06E-38 | M30 family zinc metallopeptidase |
| SCHR_RS12290 | 3.887286886 | 3.23E-20 | alpha-1/alpha-2 family phenol-soluble modulin |
| SCHR_RS11590 | 3.74183807 | 9.18E-29 | beta-class phenol-soluble modulin |
| SCHR_RS11600 | 3.230187287 | 2.50E-19 | beta-class phenol-soluble modulin |
| SCHR_RS08690 | 2.732058405 | 4.93E-31 | glucosaminidase domain-containing protein |
| SCHR_RS11305 | 2.638482561 | 2.83E-21 | gamma-glutamyltransferase |
| SCHR_RS11325 | 2.564210139 | 5.11E-06 | poly-gamma-glutamate synthase PgsB |
| SCHR_RS11320 | 2.532605548 | 1.46E-05 | poly-gamma-glutamate biosynthesis protein PgsC |
| SCHR_RS11315 | 2.526273337 | 1.45E-06 | CapA family protein |
| SCHR_RS11310 | 2.468364903 | 1.80E-10 | hypothetical protein |
| SCHR_RS01610 | 2.339424866 | 2.57E-09 | N-acetylmuramoyl-L-alanine amidase |
| SCHR_RS11555 | 2.105836989 | 0.000323633 | YSIRK signal domain/LPXTG anchor domain surface protein |
| SCHR_RS07585 | 1.856551189 | 2.73E-13 | staphylopine-dependent metal ABC transporter substrate-binding lipoprotein |
| SCHR_RS07580 | 1.851070298 | 6.62E-08 | opine metallophore biosynthesis dehydrogenase |
| SCHR_RS07570 | 1.845403746 | 2.96E-11 | histidine racemase CntK |
| SCHR_RS07575 | 1.744692062 | 9.74E-08 | staphylopine biosynthesis enzyme CntL |
| SCHR_RS10010 | 1.701333621 | 0.015363682 | FAD/NAD(P)-binding oxidoreductase |
| SCHR_RS07290 | 1.699993089 | 0.023283325 | YceI family protein |
| SCHR_RS09305 | 1.683033412 | 0.03720784 | pyridoxamine 5'-phosphate oxidase family protein |
| SCHR_RS07590 | 1.62811425 | 1.31E-10 | nickel/cobalt ABC transporter permease |
| SCHR_RS07595 | 1.535284131 | 2.94E-12 | staphylopine uptake ABC transporter permease subunit CntC |
| SCHR_RS07605 | 1.533612223 | 1.47E-17 | ABC transporter ATP-binding protein |
| SCHR_RS02200 | 1.529900789 | 4.91E-07 | ABC transporter ATP-binding protein |

| | | | |
|---|---|---|---|
| SCHR_RS07600 | 1.503735816 | 6.36E-17 | staphylopine uptake ABC transporter ATP-binding protein CntD |
| SCHR_RS08445 | 1.47203431 | 1.12E-23 | YSIRK-targeted triacylglycerol lipase |
| SCHR_RS07720 | 1.439955759 | 2.65E-19 | immunodominant staphylococcal antigen IsaB family protein |
| SCHR_RS02115 | 1.389085878 | 7.69E-05 | CHAP domain-containing protein |
| SCHR_RS07610 | 1.378911054 | 5.74E-11 | staphylopine family metallophore export MFS transporter CntE |
| SCHR_RS07370 | 1.372107475 | 9.24E-08 | NAD(P)-dependent oxidoreductase |
| SCHR_RS07445 | 1.360377013 | 1.21E-08 | hypothetical protein |
| SCHR_RS08555 | 1.31847469 | 0.001865521 | hypothetical protein |
| SCHR_RS08365 | 1.288681119 | 0.037361311 | SDR family oxidoreductase |
| SCHR_RS06545 | 1.274016972 | 3.39E-07 | DUF805 domain-containing protein |
| SCHR_RS06285 | 1.255801894 | 9.15E-05 | transcriptional regulator, SarA/Rot family |
| SCHR_RS09390 | 1.186157943 | 0.008406452 | hypothetical protein |
| SCHR_RS09445 | 1.156859287 | 8.11E-05 | hypothetical protein |
| SCHR_RS06190 | 1.1347561 | 1.39E-09 | endonuclease/exonuclease/phosphatase family protein |
| SCHR_RS11290 | 1.121964246 | 9.21E-08 | hypothetical protein |
| SCHR_RS00465 | 1.118885465 | 0.011761433 | hypothetical protein |
| SCHR_RS01995 | 1.116489423 | 2.00E-08 | MarR family winged helix-turn-helix transcriptional regulator |
| SCHR_RS06670 | 1.110257678 | 2.36E-05 | hypothetical protein |
| SCHR_RS01140 | 1.098712351 | 8.60E-11 | glycerophosphodiester phosphodiesterase |
| SCHR_RS07280 | 1.094447263 | 0.013713456 | hypothetical protein |
| SCHR_RS08605 | 1.090048678 | 7.68E-10 | YSIRK-targeted triacylglycerol lipase |
| SCHR_RS05615 | 1.068502242 | 8.38E-13 | PrsW family glutamic-type intramembrane protease |
| SCHR_RS07555 | 1.018873785 | 0.045070524 | coagulase domain-containing protein |
| SCHR_RS07875 | 1.001819711 | 6.99E-03 | accessory gene regulator AgrB |
| SCHR_RS07435 | -1.024497525 | 1.19E-08 | biotin synthase BioB |
| SCHR_RS06960 | -1.038756863 | 0.002154981 | class A sortase SrtA |

| | | | |
|---|---|---|---|
| SCHR_RS09825 | -1.039023752 | 0.008552247 | 6-carboxyhexanoate--CoA ligase |
| SCHR_RS11565 | -1.042173567 | 1.60E-08 | Rib/alpha-like domain-containing protein |
| SCHR_RS01620 | -1.072174096 | 2.62E-13 | ATP-dependent Clp endopeptidase proteolytic subunit ClpP |
| SCHR_RS07750 | -1.074112405 | 3.16E-07 | glutamate synthase subunit beta |
| SCHR_RS09845 | -1.08557043 | 2.06E-08 | Nramp family divalent metal transporter |
| SCHR_RS04665 | -1.108748718 | 5.70E-15 | molecular chaperone DnaK |
| SCHR_RS06450 | -1.11789101 | 0.000428884 | bile acid:sodium symporter family protein |
| SCHR_RS04670 | -1.119536237 | 1.39E-12 | nucleotide exchange factor GrpE |
| SCHR_RS04675 | -1.134203771 | 1.37E-14 | heat-inducible transcriptional repressor HrcA |
| SCHR_RS09095 | -1.158189168 | 0.023283325 | malonate decarboxylase subunit alpha |
| SCHR_RS02735 | -1.185085981 | 2.48E-16 | ATP-dependent Clp protease ATP-binding subunit |
| SCHR_RS03505 | -1.185761757 | 1.29E-12 | tRNA (adenosine(37)-N6)-dimethylallyltransferase MiaA |
| SCHR_RS02205 | -1.199265858 | 8.11E-12 | penicillin-binding protein PBP4 |
| SCHR_RS07625 | -1.223258971 | 0.015221838 | hypothetical protein |
| SCHR_RS08960 | -1.223405535 | 0.014910874 | O-acetylhomoserine aminocarboxypropyltransferase/cysteine synthase family protein |
| SCHR_RS02800 | -1.223839492 | 1.31E-10 | aminoacyltransferase |
| SCHR_RS02335 | -1.233296139 | 0.000238052 | alpha/beta fold hydrolase |
| SCHR_RS09835 | -1.244207796 | 0.000826161 | adenosylmethionine--8-amino-7-oxononanoate transaminase |
| SCHR_RS12215 | -1.265719163 | 1.33E-05 | phage tail tape measure protein |

| | | | |
|---|---|---|---|
| SCHR_RS02745 | -1.436209341 | 4.70E-23 | UvrB/UvrC motif-containing protein |
| SCHR_RS01130 | -1.436678763 | 0.031621054 | argininosuccinate synthase |
| SCHR_RS06610 | -1.436977802 | 2.57E-05 | TetR/AcrR family transcriptional regulator |
| SCHR_RS02750 | -1.442995683 | 6.94E-14 | CtsR family transcriptional regulator |
| SCHR_RS11560 | -1.448152075 | 0.001851057 | YSIRK-type signal peptide-containing protein |
| SCHR_RS09105 | -1.467971673 | 1.08E-19 | PhzF family phenazine biosynthesis protein |
| SCHR_RS02740 | -1.481858432 | 8.11E-25 | protein arginine kinase |
| SCHR_RS01075 | -1.532187737 | 0.000103586 | ATP-dependent chaperone ClpB |
| SCHR_RS00590 | -1.553650319 | 0.002424929 | phage holin |
| SCHR_RS07440 | -1.708805328 | 4.32E-15 | DUF1002 domain-containing protein |
| SCHR_RS00670 | -1.767721443 | 1.36E-10 | terminase large subunit |
| SCHR_RS07565 | -1.810545521 | 6.34E-16 | hypothetical protein |
| SCHR_RS00655 | -1.907975169 | 4.99E-05 | HK97 family phage prohead protease |
| SCHR_RS00665 | -1.930712664 | 0.000278279 | hypothetical protein |
| SCHR_RS09110 | -1.949618557 | 7.64E-24 | accessory Sec system glycosylation chaperone GtfB |
| SCHR_RS00595 | -1.982894609 | 0.000946898 | DUF2951 family protein |
| SCHR_RS09115 | -1.986036792 | 7.71E-08 | accessory Sec system glycosyltransferase GtfA |
| SCHR_RS00635 | -1.998857541 | 1.03E-12 | HK97-gp10 family putative phage morphogenesis protein |

| | | | |
|---|---|---|---|
| SCHR_RS03510 | -2.035094489 | 8.23E-16 | RNA chaperone Hfq |
| SCHR_RS11935 | -2.110966688 | 4.44E-08 | hypothetical protein |
| SCHR_RS11450 | -2.116365606 | 9.32E-11 | Ig-like domain-containing protein |
| SCHR_RS09850 | -2.118899527 | 9.56E-20 | Hsp20/alpha crystallin family protein |
| SCHR_RS00625 | -2.154745873 | 2.56E-10 | major tail protein |
| SCHR_RS12220 | -2.175296141 | 0.001570312 | HNH endonuclease |
| SCHR_RS05800 | -2.213402267 | 0.002154981 | LPXTG cell wall anchor domain-containing protein |
| SCHR_RS11405 | -2.218404618 | 9.90E-28 | Ig-like domain-containing protein |
| SCHR_RS00630 | -2.240511019 | 3.32E-09 | DUF806 family protein |
| SCHR_RS10060 | -2.254558623 | 3.07E-33 | YSIRK-type signal peptide-containing protein |
| SCHR_RS07065 | -2.267068869 | 7.80E-18 | Ig-like domain-containing protein |
| SCHR_RS00640 | -2.282702964 | 0.000400333 | head-tail adaptor protein |
| SCHR_RS00660 | -2.374348003 | 2.86E-17 | phage portal protein |
| SCHR_RS08375 | -2.410599719 | 1.37E-06 | hypothetical protein |
| SCHR_RS09480 | -2.496261574 | 1.38E-53 | LPXTG cell wall anchor domain-containing protein |
| SCHR_RS00645 | -2.510927283 | 9.36E-22 | head-tail connector protein |
| SCHR_RS00685 | -2.534155428 | 0.00504746 | hypothetical protein |
| SCHR_RS11905 | -2.550998622 | 6.70E-54 | hypothetical protein |

| | | | |
|---|---|---|---|
| SCHR_RS11205 | -2.610064284 | 4.70E-44 | Ig-like domain-containing protein |
| SCHR_RS00650 | -2.795440552 | 2.10E-29 | phage major capsid protein |
| SCHR_RS09120 | -3.395400789 | 1.23E-58 | accessory Sec system translocase SecA2 |
| SCHR_RS09125 | -3.85554865 | 5.97E-81 | accessory Sec system protein Asp3 |
| SCHR_RS09130 | -4.013625959 | 5.16E-63 | accessory Sec system protein Asp2 |
| SCHR_RS09135 | -4.443948109 | 5.20E-73 | accessory Sec system protein Asp1 |
| SCHR_RS09140 | -4.797830777 | 2.71E-63 | accessory Sec system protein translocase subunit SecY2 |
| SCHR_RS11870 | -4.894509521 | 5.19E-36 | thrombospondin type 3 repeat-containing protein |
| SCHR_RS12235 | -4.976864796 | 8.34E-104 | YSIRK-type signal peptide-containing protein |
| SCHR_RS12355 | -5.755290903 | 1.48E-71 | NA |
| SCHR_RS09815 | -5.786756903 | 1.03E-54 | KxYKxGKxW signal peptide domain-containing protein |
| SCHR_RS12320 | -5.820949037 | 1.55E-101 | LPXTG cell wall anchor domain-containing protein |

### Supplementary Materials and Methods

#### General information

##### Ultra-performance liquid chromatography (UPLC) mass spectrometry (MS)

UPLC-MS analyses were performed on a Phenomenex Kinetex column (1.7 μm, 100 Å, 50 × 2.10 mm) using a Waters Acquity UPLC system. A gradient with eluent A (0.1% HCOOH in water) and eluent B (0.1% HCOOH in MeCN) rising linearly from 5 to 100% of B over 2.90 min at a flow rate of 0.6 mL $min^{-1}$ was applied to monitor reactions mixtures and to confirm compound identities.

##### Analytical UPLC

Analytical UPLC analyses were performed on a C18 Agilent InfinityLab Poroshell 120 column (2.7 μm, 100 × 3.0 mm) using an Agilent 1260 Infinity II series system equipped with a diode array UV detector. Various gradients with eluent C (water–MeCN–TFA, 95:5:0.1, v/v/v) and eluent D (0.1% TFA in MeCN) were applied at a flow rate of 1.2 mL $min^{-1}$ to monitor reactions or to determine the purity of synthesized compounds ($\lambda$ = 215 nm).

##### Preparative high-performance liquid chromatography (HPLC)

Preparative HPLC purifications were performed on a C18 Phenomenex Luna column (5 μm, 100 Å, 250 × 21.2 mm) using an Agilent 1260 LC system equipped with a diode array UV detector and an evaporative light-scattering detector (ELSD). A gradient with eluent C (water–MeCN–TFA, 95:5:0.1, v/v/v) and eluent D (0.1% TFA in MeCN) rising linearly from 10 to 40% of D over 40 min at a flow rate of 20 mL $min^{-1}$ were applied for purification of all peptides. Fractions containing the purified target compound were identified using UPLC-MS and assessed for purities >95% using analytical UPLC. Selected fractions were pooled and lyophilized.

##### Nuclear magnetic resonance (NMR) spectroscopy

NMR spectra were recorded at 298 K using a Bruker Avance III HD ($^{1}H$ NMR and $^{13}C$ NMR recorded at 600 and 150 MHz, respectively). Chemical shifts are reported in parts per million (ppm) relative to the deuterated solvent peak of DMSO-$d_6$ ($\delta_H$ = 2.50 ppm; $\delta_C$ = 39.52 ppm) as internal standard.

##### Plate reader

For fluorescence-based reporter strain assays, endpoint fluorescence (for YFP: excitation 500 nm and emission 541 nm; for sGFP: excitation 479 nm and emission 520 nm; automatic gain adjustment) was measured along with optical density at $\lambda$ = 600 nm ($OD_{600}$) using a BioTek Synergy H1 microplate reader with Gen5™ software

### Peptide synthesis

#### General procedure for automated solid-phase peptide synthesis (SPPS)

Fmoc-protected amino acids with acid-labile side chain protecting groups (Fmoc-AA-OH) used in the automated synthesis of peptides: Fmoc-Ile-OH, Fmoc-Asn(Trt)-OH Fmoc-Ala-OH, Fmoc-Met-OH, Fmoc-Phe-OH, Fmoc-Gly-OH, Fmoc-Thr(*t*-Bu)-OH, Fmoc-Cys(Trt)-OH, Fmoc-Pro-OH, Fmoc-Ser(*t*-Bu)-OH, Fmoc-Asp(*t*-Bu)-OH.

Boc-protected amino acids with acid-labile side chain protecting groups (Boc-AA-OH) used in the automated synthesis of peptides: Boc-Ser(*t*-Bu)-OH, Boc-Ile-OH, Boc-Asn(Trt)-OH, Boc-Phe-OH, Boc-Ala-OH, Boc-Met-OH, and Boc-Asp(*t*-Bu)-OH.

Automated peptide synthesis was carried out on 0.02 mmol or 0.04 mmol scale on a Biotage SyroWave™ synthesizer using iterative coupling and deprotection steps on 3-4-amino-(methylamino)benzoic acid (MeDbz)-Gly-ChemMatrix resin (0.5 mmol/g):

*Loading of an amino acid residue to MeDbz-resin*. The coupling reaction was performed for 90 min at room temperature with short vortexing intervals (10 s) using stock solutions of Fmoc-AA-OH in DMF (5.00 equiv to the resin loading, 0.5 M), HATU in DMF (4.90 equiv, 0.5 M) and $i\text{-}Pr_2NEt$ in NMP (10.0 equiv, 2.0 M) at a final concentration of 0.2 M for Fmoc-AA-OH. The coupling was followed by washing of the resin with DMF (5 × 1 min) and the procedure was repeated to achieve a double coupling.

*Standard coupling of an amino acid residue*. The coupling reaction was performed for 40 min at room temperature with short vortexing intervals (10 s) using stock solutions of Fmoc-AA-OH (Boc-AA-OH for N-terminal residue) in DMF (5.00 equiv to the resin loading, 0.5 M), HBTU in DMF (4.90 equiv, 0.5 M) and $i\text{-}Pr_2NEt$ in NMP (10.0 equiv, 2.0 M) at a final concentration of 0.2 M for Fmoc-AA-OH (Boc-AA-OH for N-terminal residue). The coupling reaction was followed by washing of the resin with DMF (5 × 1 min) and the procedure was repeated to achieve a double coupling.

*Fmoc removal*. Fmoc removal was performed in two stages: 1) piperidine in DMF (2:3, v/v) for 3 min and 2) piperidine in DMF (1:4, v/v) for 12 min with short vortexing intervals (10 s). The deprotection was followed by washing of the resin with DMF (3 × 1 min), $CH_2Cl_2$ (1 × 1 min) and DMF (3 × 1 min).

#### General procedure for manual coupling step of $^{15}N_2$-labeled Fmoc-Phe-OH

For synthesis of $^{15}N_2$-labeled peptides ($\mathbf{^{15}N_2}$**-9** and $\mathbf{^{15}N_2}$**-10**), Fmoc-($^{15}NH$)-Phe-OH was coupled twice to 0.1 mmol of MeDbz-resin, prior to automated SPPS of the remaining peptide sequence. MeDbz-resin was weighed out into a polypropylene syringe equipped with a fritted disk using, swelled for 15 min and washed with DMF (5 × 1 min). The coupling reaction was performed using Fmoc-($^{15}NH$)-Phe-OH (1.50 equiv to the resin loading, final concentration = 0.08 M), HATU (1.40 equiv), and $i\text{-}Pr_2NEt$ (2.00 equiv) in DMF at room temperature under slight shaking. After 18 hours, the coupling mixture was removed by suction and the resin was deprotected with piperidine in DMF (1:4, v/v, 2 mL) (1 × 2 min and 1 × 20 min) and washed with DMF (3 × 1 min). The coupling reaction and deprotection was repeated before washing with DMF (3 × 1 min) and $CH_2Cl_2$ (3 × 1 min) and subsequent transfer to the automated peptide synthesizer for further peptide elongation.

#### General procedure for the synthesis of thiolactone peptides

*N-acyl-benzimidazolinone (Nbz) formation:* After completed peptide elongation on 20.0 μmol MeDbz-Gly-ChemMatrix resin, the peptidyl-MeDbz resin (1.00 equiv) was washed with $CH_2Cl_2$ (5 × 1 min). A solution of 4-nitrophenyl-chloroformate (5.00 equiv) in $CH_2Cl_2$ (conc: 0.1 M) was added to the resin and the suspension was agitated for 30 min. The resin was then washed with $CH_2Cl_2$ (2 × 1 min) and the procedure was repeated. The resin was then washed with $CH_2Cl_2$ (3 × 1 min) and DMF (3 × 1 min) and a solution of $i\text{-}Pr_2NEt$ (25.0 equiv) in DMF (conc: 0.5 M) was added to the resin. After 15 min, the resin was washed with DMF (3 × 1 min) and the procedure was repeated. The peptidyl-MeNbz-resin was then washed with DMF (3 × 1 min), $i\text{-}Pr_2NEt$ in DMF (5%, v/v) (3 × 1 min), DMF (3 × 1 min), MeOH (3 × 1 min), and $CH_2Cl_2$ (3 × 1 min) and dried under high vacuum.

*On-resin cleavage-inducing cyclization:* The dried peptidyl-MeNbz-Gly-ChemMatrix resin (20.0 μmol, 1.00 equiv) was treated with a deprotection cocktail (2.0 mL, TFA–$i\text{-}Pr_3SiH$–water, 94:2.5:2.5, v/v/v) for 1 h and the TFA cocktail was subsequently removed from the resin. The resin was washed with $CH_2Cl_2$ (3 × 1 min), DMF (3 × 1 min), and $CH_2Cl_2$ (3 × 1 min) and dried under suction for several minutes. Cyclization buffer (5.0 mL, phosphate buffer (0.2 M, pH 6.8)–MeCN, 1:1, v/v) was added to the resin (final concentration = 4.0 mM) and the suspension was agitated at 50 °C. After 2 h, the solution was collected, and the resin was rinsed with fresh cyclization buffer. The combined peptide-containing washings were pooled and purified by preparative HPLC (10–40% D over 40 min) to afford the *N,N*-dimethyl-thiolactone peptides **1–10** after lyophilization.

#### Synthetic peptides

##### $S_{ch}$AIP-II$_{11}$ (1)

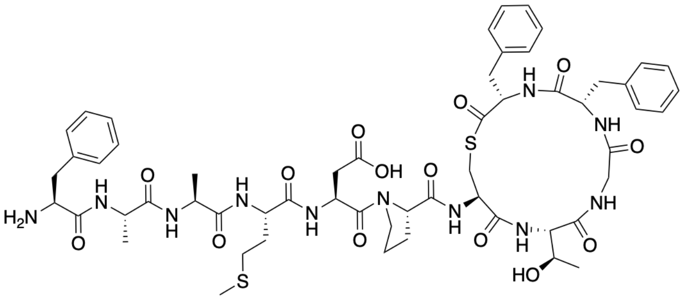

$C_{56}H_{73}N_{11}O_{14}S_2$
MW: 1188.38

**$^1H$ NMR** (600 MHz, DMSO-$d_6$) δ = 12.42 (s, 1H), 8.66 (d, *J* = 7.6 Hz, 1H), 8.57 (d, *J* = 7.9 Hz, 1H), 8.37 (dd, *J* = 7.4, 4.1 Hz, 1H), 8.32 (d, *J* = 7.5 Hz, 1H), 8.22 (d, *J* = 7.9 Hz, 1H), 8.19 – 8.14 (m, 2H), 8.10 – 8.04 (m, 3H), 7.92 (d, *J* = 8.1 Hz, 1H), 7.55 (d, *J* = 9.1 Hz, 1H), 7.35 – 7.16 (m, 13H), 7.15 – 7.08 (m, 2H), 4.85 (s, 1H), 4.78 (td, *J* = 7.6, 5.8 Hz, 1H), 4.69 (ddd, *J* = 11.0, 9.4, 3.9 Hz, 1H), 4.44 – 4.36 (m, 2H), 4.38 – 4.32 (m, 1H), 4.34 – 4.27 (m, 2H), 4.27 – 4.21 (m, 1H), 4.21 (dd, *J* = 9.1, 4.1 Hz, 1H), 4.08 – 4.03 (m, 1H), 4.00 – 3.95 (m, 1H), 3.70 – 3.57 (m, 3H), 3.40 – 3.35 (m, 1H), 3.16 (dd, *J* = 13.0, 4.5 Hz, 1H), 3.10 (dd, *J* = 14.1, 5.2 Hz, 1H), 2.94 – 2.82 (m, 2H), 2.79 – 2.67 (m, 3H), 2.48 – 2.36 (m, 5H), 2.02 (s, 3H), 2.03 – 1.94 (m, 1H), 1.94 – 1.82 (m, 3H), 1.81 – 1.71 (m, 2H), 1.27 – 1.19 (m, 6H), 1.02 (d, *J* = 6.4 Hz, 3H). **HRMS** (MALDI-TOF) *m/z* calcd for $[M+H]^+$ : 1188.4852, found 1188.4857.

##### ***$S_{ch}$*AIP-II$_{10}$ (2)**

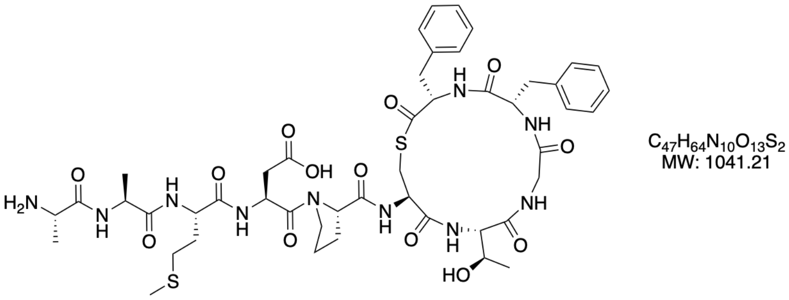


**$^1$H NMR** (600 MHz, DMSO-$d_6$) δ = 12.44 (s, 1H), 8.60 (d, *J* = 8.0 Hz, 1H), 8.54 (d, *J* = 7.4 Hz, 1H), 8.43 – 8.33 (m, 1H), 8.32 (d, *J* = 7.5 Hz, 1H), 8.22 (d, *J* = 7.9 Hz, 1H), 8.18 (d, *J* = 9.5 Hz, 1H), 8.09 – 8.00 (m, 4H), 7.56 (d, *J* = 9.0 Hz, 1H), 7.41 – 7.16 (m, 8H), 7.15 – 7.08 (m, 2H), 4.87 (s, 1H), 4.78 (td, *J* = 7.6, 5.6 Hz, 1H), 4.69 (ddd, *J* = 11.1, 9.5, 4.0 Hz, 1H), 4.44 – 4.29 (m, 4H), 4.28 – 4.23 (m, 1H), 4.21 (dd, *J* = 9.0, 4.1 Hz, 1H), 4.03 – 3.95 (m, 1H), 3.88 – 3.82 (m, 1H), 3.71 – 3.56 (m, 4H), 3.41 – 3.35 (m, 1H), 3.16 (dd, *J* = 12.9, 4.5 Hz, 1H), 2.85 (dd, *J* = 14.1, 11.0 Hz, 1H), 2.80 – 2.68 (m, 3H), 2.49 – 2.35 (m, 4H), 2.03 (s, 3H), 2.01 – 1.95 (m, 1H), 1.94 – 1.82 (m, 3H), 1.81 – 1.72 (m, 2H), 1.33 (d, *J* = 7.0 Hz, 3H), 1.24 (d, *J* = 7.0 Hz, 3H), 1.02 (d, *J* = 6.3 Hz, 3H). **HRMS** (MALDI-TOF) *m/z* calcd for $[M+H]^+$ : 1041.4167, found 1041.4176.

##### ***$S_{ch}$*AIP-II$_9$ (3)**

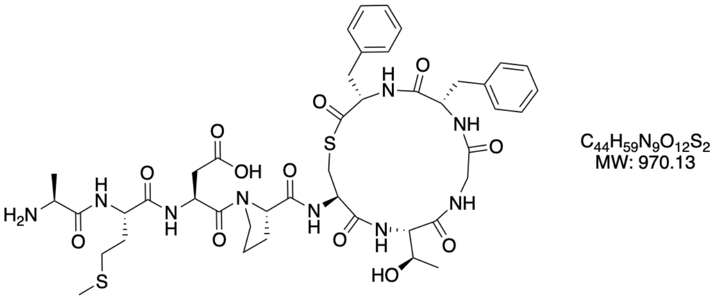


**$^1$H NMR** (600 MHz, DMSO-$d_6$) δ = 12.47 (s, 1H), 8.60 (d, *J* = 8.0 Hz, 1H), 8.51 (d, *J* = 8.1 Hz, 1H), 8.44 (d, *J* = 7.4 Hz, 1H), 8.36 (dd, *J* = 7.3, 4.2 Hz, 1H), 8.23 (d, *J* = 7.9 Hz, 1H), 8.17 (d, *J* = 9.5 Hz, 1H), 8.10 – 8.01 (m, 3H), 7.56 (d, *J* = 9.1 Hz, 1H), 7.33 – 7.16 (m, 8H), 7.14 – 7.08 (m, 2H), 4.86 (br s, 1H), 4.82 – 4.75 (m, 1H), 4.73 – 4.66 (m, 1H), 4.43 – 4.33 (m, 3H), 4.28 – 4.22 (m, 1H), 4.21 (dd, *J* = 9.1, 4.1 Hz, 1H), 4.01 – 3.94 (m, 1H), 3.91 – 3.85 (m, 1H), 3.67 – 3.58 (m, 4H), 3.38 (dd, *J* = 14.1, 3.9 Hz, 1H), 3.16 (dd, *J* = 12.9, 4.5 Hz, 1H), 2.85 (dd, *J* = 14.2, 11.0 Hz, 1H), 2.79 – 2.67 (m, 3H), 2.49 – 2.38 (m, 4H), 2.05 (s, 3H), 2.02 – 1.94 (m, 1H), 1.96 – 1.82 (m, 3H), 1.82 – 1.73 (m, 2H), 1.33 (d, *J* = 7.0 Hz, 3H), 1.02 (d, *J* = 6.2 Hz, 3H). **HRMS** (MALDI-TOF) *m/z* calcd for $[M+H]^+$ : 970.3796, found 970.3805.

##### ***$S_{ch}$*AIP-II$_8$ (4)**

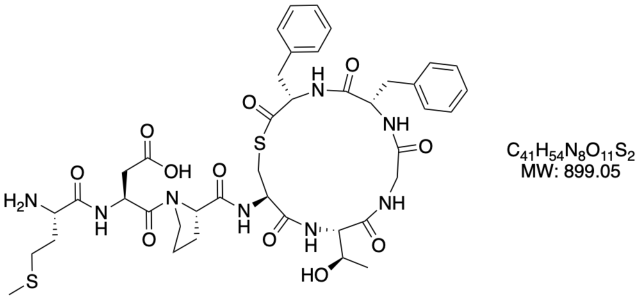


**$^1$H NMR** (600 MHz, DMSO-$d_6$) δ = 12.57 (s, 1H), 8.90 (d, *J* = 7.1 Hz, 1H), 8.58 (d, *J* = 7.8 Hz, 1H), 8.38 (dd, *J* = 7.5, 3.9 Hz, 1H), 8.24 (d, *J* = 7.9 Hz, 1H), 8.19 – 8.13 (m, 4H), 7.56 (d, *J* = 9.1 Hz, 1H), 7.43 – 7.16 (m, 8H), 7.11 (dd, *J* = 7.0, 1.6 Hz, 2H), 4.95 – 4.80 (m, 2H), 4.69 (ddd, *J* = 11.0, 9.4, 3.9 Hz, 1H), 4.41 (ddd, *J* = 11.2, 8.0, 4.6 Hz, 1H), 4.37 (dd, *J* = 8.3, 3.9 Hz, 1H), 4.25 (ddd, *J* = 11.4, 7.8, 3.8 Hz, 1H), 4.21 (dd, *J* = 9.1, 4.1 Hz, 1H), 4.02 – 3.92 (m, 1H), 3.89 – 3.80 (m, 1H), 3.71 – 3.57 (m, 4H), 3.49 – 3.35 (m, 1H), 3.17 (dd, *J* = 12.9, 4.5 Hz, 1H), 2.85 (dd, *J* = 14.2, 11.0 Hz, 1H), 2.81 – 2.68 (m, 3H), 2.62 – 2.40 (m, 4H), 2.06 (s, 3H), 2.04 – 1.83 (m, 5H), 1.81 – 1.74 (m, 1H), 1.02 (d, *J* = 6.3 Hz, 3H). **HRMS** (MALDI-TOF) *m/z* calcd for $[M+H]^+$ : 899.3425, found 899.3432.

##### ***$S_{ch}$*AIP-II$_7$ (5)**

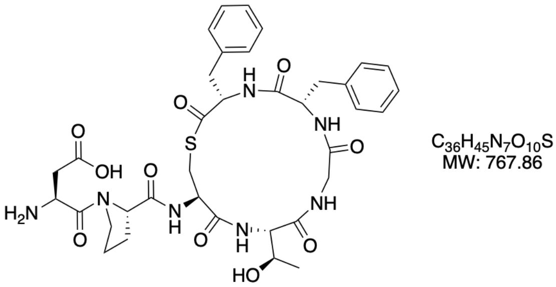


**$^1$H NMR** (600 MHz, DMSO-$d_6$) δ = 8.59 (d, *J* = 7.9 Hz, 1H), 8.43 (d, *J* = 8.0 Hz, 1H), 8.39 (dd, *J* = 7.6, 3.9 Hz, 1H), 8.18 (d, *J* = 9.4 Hz, 1H), 7.62 (d, *J* = 9.0 Hz, 1H), 7.38 – 7.16 (m, 8H), 7.15 – 7.08 (m, 2H), 4.88 (s, 1H), 4.79 – 4.65 (m, 1H), 4.48 – 4.40 (m, 2H), 4.36 (dd, *J* = 9.1, 3.5 Hz, 1H), 4.31 – 4.19 (m, 2H), 4.01 – 3.95 (m, 1H), 3.69 – 3.59 (m, 3H), 3.57 – 3.48 (m, 1H), 3.40 – 3.35 (m, 1H), 3.18 (dd, *J* = 12.9, 4.5 Hz, 1H), 2.90 – 2.70 (m, 4H), 2.60 – 2.53 (m, 1H), 2.47 – 2.38 (m, 1H), 2.13 – 2.05 (m, 1H), 1.98 – 1.78 (m, 2H), 1.77 – 1.70 (m, 1H), 1.02 (d, *J* = 6.2 Hz, 3H). **HRMS** (MALDI-TOF) *m/z* calcd for $[M+H]^+$ : 768.3021, found 768.3025.

##### ***$S_{ch}$*AIP-III$_9$ (6)**

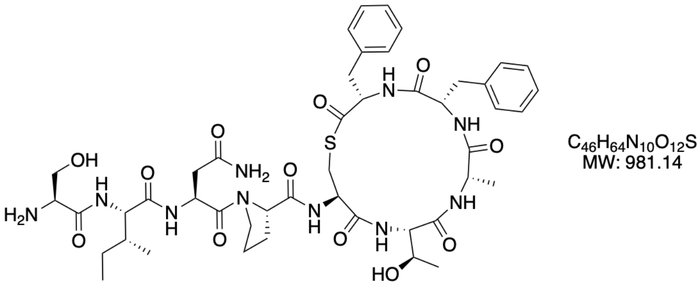


**$^1$H NMR** (600 MHz, DMSO-$d_6$) δ = 8.80 (d, *J* = 8.3 Hz, 1H), 8.44 – 8.37 (m, 2H), 8.34 (d, *J* = 7.3 Hz, 1H), 8.26 (d, *J* = 7.7 Hz, 1H), 8.17 – 8.03 (m, 3H), 7.84 (d, *J* = 9.0 Hz, 1H), 7.67 (d, *J* = 8.6 Hz, 1H), 7.48 (s, 1H), 7.29 – 7.15 (m, 6H), 7.12 – 7.02 (m, 4H), 6.95 (s, 1H), 5.51 (s, 1H), 5.06 (s, 1H), 4.79 (q, *J* = 7.0 Hz, 1H), 4.42 (ddd, *J* = 11.9, 7.9, 3.9 Hz, 1H), 4.37 – 4.30 (m, 2H), 4.30 – 4.25 (m, 1H), 4.23 (dd, *J* = 8.9, 7.0 Hz, 1H), 4.17 (q, *J* = 7.6 Hz, 1H), 4.06 – 3.99 (m, 1H), 3.99 – 3.90 (m, 2H), 3.79 – 3.71 (m, 2H), 3.69 – 3.60 (m, 2H), 3.32 (dd, *J* = 14.1, 4.0 Hz, 1H), 3.15 (dd, *J* = 12.7, 3.7 Hz, 1H), 2.98 (t, *J* = 12.3 Hz, 1H), 2.89 (dd, *J* = 13.5, 8.0 Hz, 1H), 2.82 (dd, *J* = 14.0, 10.3 Hz, 1H), 2.75 (dd, *J* = 13.4, 6.8 Hz, 1H), 2.60 (dd, *J* = 15.6, 7.0 Hz, 1H), 2.40 (dd, *J* = 15.6, 6.8 Hz, 1H), 2.05 – 1.95 (m, 1H), 1.94 – 1.84 (m, 2H), 1.85 – 1.77 (m, 1H), 1.76 – 1.66 (m, 1H), 1.45 – 1.35 (m, 1H), 1.18 (d, *J* = 7.0 Hz, 3H), 1.11 – 1.02 (m, 1H), 1.01 (d, *J* = 6.3 Hz, 3H), 0.90 – 0.74 (m, 6H). **HRMS** (MALDI-TOF) *m/z* calcd for $[M+H]^+$ : 981.4498, found 981.4507.

##### ***$S_{ch}$*AIP-III$_8$ (7)**

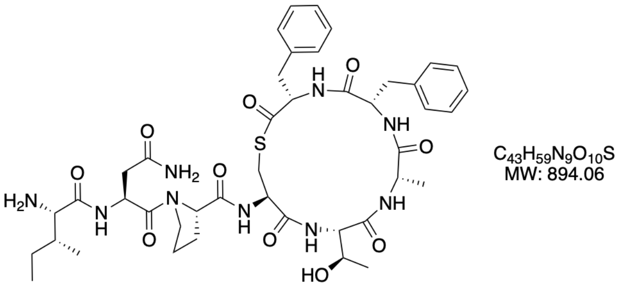


**$^1$H NMR** (600 MHz, DMSO-$d_6$) δ = 8.80 (d, *J* = 8.3 Hz, 1H), 8.71 (d, *J* = 7.2 Hz, 1H), 8.42 (d, *J* = 8.0 Hz, 1H), 8.24 (d, *J* = 7.7 Hz, 1H), 8.12 – 7.98 (m, 3H), 7.84 (d, *J* = 8.9 Hz, 1H), 7.67 (d, *J* = 8.7 Hz, 1H), 7.52 (s, 1H), 7.31 – 7.14 (m, 6H), 7.12 – 7.03 (m, 4H), 7.00 (s, 1H), 5.06 (d, *J* = 4.5 Hz, 1H), 4.89 (q, *J* = 7.0 Hz, 1H), 4.43 (ddd, *J* = 11.9, 8.0, 3.8 Hz, 1H), 4.37 – 4.28 (m, 2H), 4.22 (dq, *J* = 8.9, 7.0 Hz, 1H), 4.16 (q, *J* = 7.5 Hz, 1H), 4.06 – 3.98 (m, 1H), 3.96 (dd, *J* = 8.8, 2.9 Hz, 1H), 3.77 – 3.65 (m, 2H), 3.60 (d, *J* = 5.7 Hz, 1H), 3.32 – 3.28 (m, 2H), 3.15 (dd, *J* = 12.7, 3.7 Hz, 1H), 2.97 (t, *J* = 12.3 Hz, 1H), 2.89 (dd, *J* = 13.4, 7.9 Hz, 1H), 2.82 (dd, *J* = 14.0, 10.3 Hz, 1H), 2.75 (dd, *J* = 13.4, 6.9 Hz, 1H), 2.63 (dd, *J* = 15.9, 6.5 Hz, 1H), 2.45 (dd, *J* = 15.8, 7.0 Hz, 1H), 2.04 – 1.97 (m, 1H), 1.95 – 1.85 (m, 2H), 1.84 – 1.72 (m, 2H), 1.50 – 1.41 (m, 1H), 1.17 (d, *J* = 7.0 Hz, 3H), 1.15 – 1.06 (m, 1H), 1.00 (d, *J* = 6.3 Hz, 3H), 0.88 (d, *J* = 6.9 Hz, 3H), 0.84 (t, *J* = 7.4 Hz, 3H). **HRMS** (MALDI-TOF) *m/z* calcd for $[M+H]^+$ : 894.4178, found 894.4178.

##### ***$S_{ch}$*AIP-III$_7$ (8)**

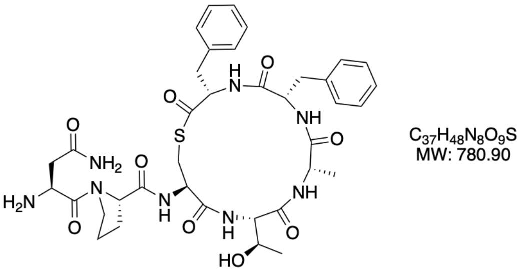


**$^1$H NMR** (600 MHz, DMSO-$d_6$) δ = 8.80 (d, *J* = 8.3 Hz, 1H), 8.66 (d, *J* = 8.1 Hz, 1H), 8.24 (d, *J* = 7.8 Hz, 1H), 8.15 – 7.99 (m, 3H), 7.84 (d, *J* = 8.8 Hz, 1H), 7.78 – 7.67 (m, 2H), 7.30 (s, 1H), 7.28 – 7.15 (m, 6H), 7.12 – 7.00 (m, 4H), 5.08 (d, *J* = 4.6 Hz, 1H), 4.45 (ddd, *J* = 12.0, 8.1, 3.9 Hz, 1H), 4.43 – 4.37 (m, 2H), 4.37 – 4.30 (m, 1H), 4.24 – 4.17 (m, 1H), 4.14 (q, *J* = 7.6 Hz, 1H), 4.08 – 3.97 (m, 2H), 3.70 – 3.62 (m, 1H), 3.59 – 3.49 (m, 1H), 3.32 – 3.28 (m, 1H), 3.17 (dd, *J* = 12.6, 3.9 Hz, 1H), 2.97 – 2.87 (m, 2H), 2.81 (dd, *J* = 14.0, 10.4 Hz, 1H), 2.78 – 2.67 (m, 2H), 2.55 – 2.50 (m, 1H), 2.12 – 2.07 (m, 1H), 2.01 – 1.84 (m, 2H), 1.80 – 1.69 (m, 1H), 1.18 (d, *J* = 7.0 Hz, 3H), 0.99 (d, *J* = 6.1 Hz, 3H). **HRMS** (MALDI-TOF) *m/z* calcd for $[M+H]^+$ : 781.3337, found 781.3338.

##### **$^{15N}S_{ch}$AIP-II$_{12}$ ($^{15}N_2$-9)**

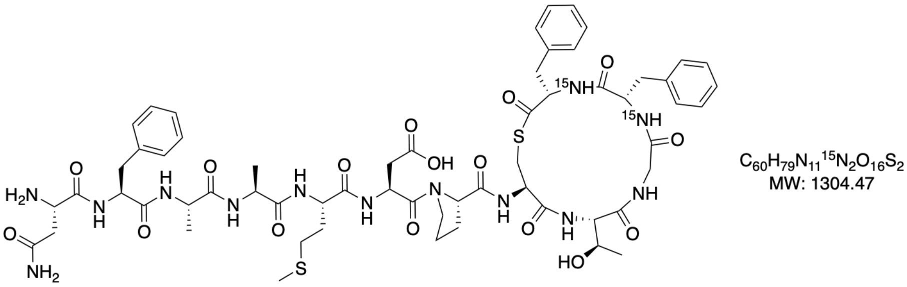


**$^1$H NMR** (600 MHz, DMSO-$d_6$) δ = 12.43 (s, 1H), 8.60 (d, *J* = 7.9 Hz, 1H), 8.58 (dd, $^1J_{HN}$ = 92 Hz *J* = 7.9 Hz, 1H), 8.40 – 8.28 (m, 3H), 8.22 (d, *J* = 7.9 Hz, 1H), 8.17 (dd, $^1J_{HN}$ = 92 Hz *J* = 7.9 Hz, 1H, signal overlapping with 8.22 duplet), 8.02 – 7.94 (m, 4H), 7.91 (d, *J* = 8.0 Hz, 1H), 7.68 (s, 1H), 7.55 (d, *J* = 9.1 Hz, 1H), 7.36 – 7.17 (m, 14H), 7.15 – 7.06 (m, 2H), 4.90 – 4.84 (m, 1H), 4.78 (td, *J* = 7.6, 5.8 Hz, 1H), 4.75 – 4.66 (m, 1H), 4.55 (ddd, *J* = 10.2, 7.9, 3.8 Hz, 1H), 4.39 (ddd, *J* = 12.0, 7.9, 4.6 Hz, 1H), 4.37 – 4.23 (m, 5H), 4.21 (dd, *J* = 9.1, 4.1 Hz, 1H), 4.05 – 3.92 (m, 2H), 3.69 – 3.56 (m, 4H), 3.39 (m, 1H, signal hidden under HDO signal) 3.16 (dd, *J* = 12.9, 4.4 Hz, 1H), 3.08 (dd, *J* = 14.2, 3.7 Hz, 1H), 2.89 – 2.82 (m, 1H), 2.80 – 2.68 (m, 5H), 2.58 – 2.51 (m, 1H), 2.49 – 2.36 (m, 4H), 2.02 (s, 3H), 2.01 – 1.94 (m, 1H), 1.93 – 1.81 (m, 3H), 1.80 – 1.70 (m, 2H), 1.26 – 1.17 (m, 6H), 1.02 (d, *J* = 6.3 Hz, 3H). **HRMS** (MALDI-TOF) *m/z* calcd for $[M+H]^+$ : 1304.5221, found 1304.5199.

##### **$^{15N}S_{ch}$AIP-III$_{12}$ ($^{15}N_2$-10)**

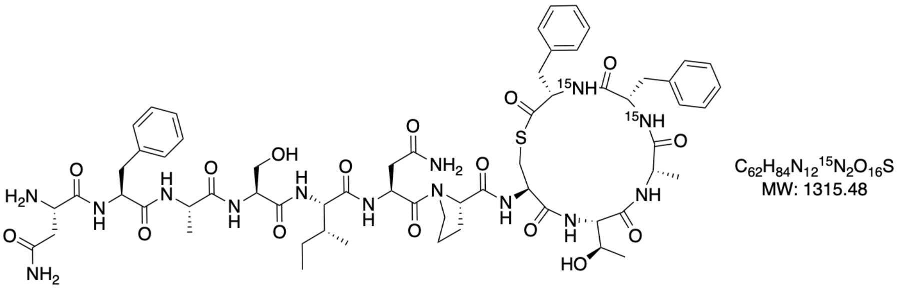


**$^1$H NMR** (600 MHz, DMSO-$d_6$) δ = 8.79 (dd, $^1J_{HN}$ = 93 Hz, *J* = 8.3 Hz, 1H), 8.59 (d, *J* = 7.9 Hz, 1H), 8.42 – 8.34 (m, 2H), 8.25 (d, *J* = 7.4 Hz, 1H), 8.24 (dd, $^1J_{HN}$ = 92 Hz, *J* = 7.7 Hz, 1H), 8.02 – 7.92 (m, 4H), 7.84 (d, *J* = 8.9 Hz, 1H), 7.74 – 7.59 (m, 3H), 7.45 (s, 1H), 7.35 – 7.13 (m, 12H), 7.10 – 7.02 (m, 4H), 6.94 (s, 1H), 5.08 – 5.01 (m, 1H), 5.01 – 4.92 (m, 1H), 4.78 (q, *J* = 7.1 Hz, 1H), 4.56 (ddd, *J* = 11.2, 8.0, 3.6 Hz, 1H), 4.42 (ddd, *J* = 11.9, 8.0, 3.9 Hz, 1H), 4.38 – 4.28 (m, 4H), 4.26 – 4.18 (m, 2H), 4.16 (q, *J* = 7.5 Hz, 1H), 4.07 – 3.93 (m, 3H), 3.71 (q, *J* = 8.2 Hz, 1H), 3.67 – 3.52 (m, 3H), 3.33 (m, 1H), 3.14 (dd, *J* = 12.7, 3.7 Hz, 1H), 3.09 (dd, *J* = 14.2, 3.6 Hz, 1H), 3.02 – 2.94 (m, 1H), 2.89 (dd, *J* = 13.4, 7.9 Hz, 1H), 2.82 (dd, *J* = 14.0, 10.4 Hz, 1H), 2.78 – 2.69 (m, 3H), 2.63 – 2.52 (m, 2H), 2.41 – 2.34 (m, 1H), 2.05 – 1.95 (m, 1H), 1.93 – 1.77 (m, 3H), 1.73 – 1.65 (m, 1H), 1.42 – 1.32 (m, 1H), 1.25 (d, *J* = 7.1 Hz, 3H), 1.17 (d, *J* = 7.0 Hz, 3H), 1.11 – 1.02 (m, 1H), 1.00 (d, *J* = 6.3 Hz, 3H), 0.85 – 0.77 (m, 6H). **HRMS** (MALDI-TOF) *m/z* calcd for $[M+H]^+$ : 1315.5923, found 1315.5902.

### Copies of UPLC traces of synthesized peptides

**$S_{ch}$AIP-$II_{11}$ (1), Gradient: 5-50% eluent D over 10 min**
**purity: 99 % ($\lambda$ = 215 nm)**

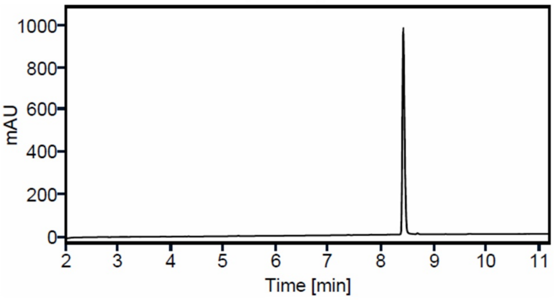


**$S_{ch}$AIP-$II_{10}$ (2), 5-95% eluent D over 10 min**
**purity: 95 % ($\lambda$ = 215 nm)**

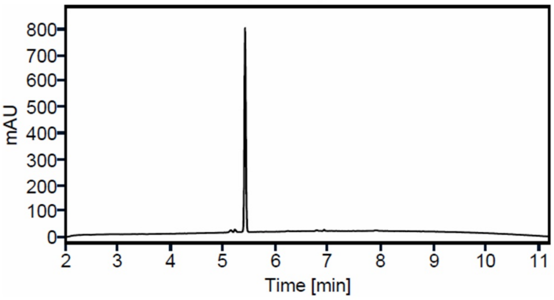


**$S_{ch}$AIP-$II_9$ (3), Gradient: 5-50% eluent D over 10 min**
**purity: 98 % ($\lambda$ = 215 nm)**

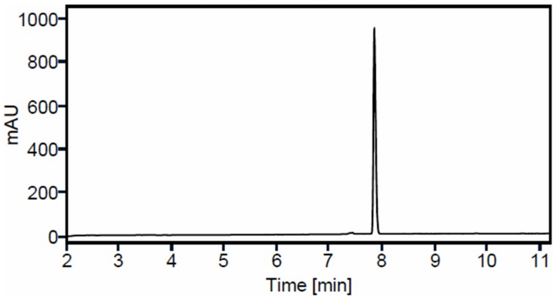


**$S_{ch}$AIP-$II_8$ (4), Gradient: 5-95% eluent D over 10 min**
**purity: 95 % ($\lambda$ = 215 nm)**

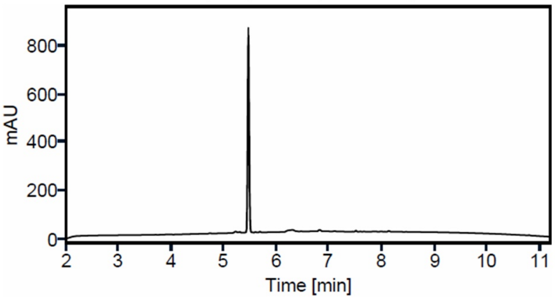


**$S_{ch}$AIP-$II_7$ (5), Gradient: 5-50% eluent D over 10 min**
**purity: 96 % ($\lambda$ = 215 nm)**

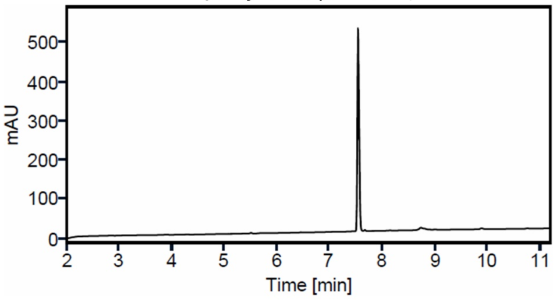


**$S_{ch}$AIP-$III_9$ (6), Gradient: 5-50% eluent D over 10 min**
**purity: 99 % ($\lambda$ = 215 nm)**

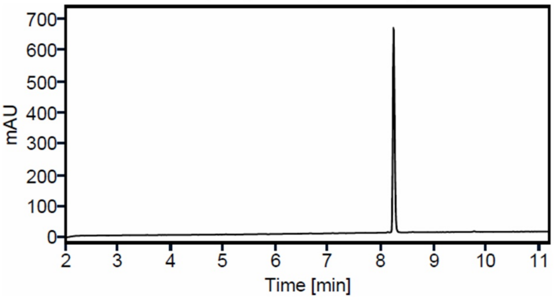

**$S_{ch}$AIP-III$_8$ (7), Gradient: 5-50% eluent D over 10 min**
**purity: 99 % ($\lambda$ = 215 nm)**

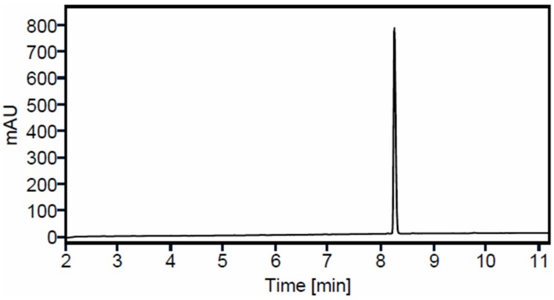


**$S_{ch}$AIP-III$_7$ (8), Gradient: 5-50% eluent D over 10 min**
**purity: 97 % ($\lambda$ = 215 nm)**

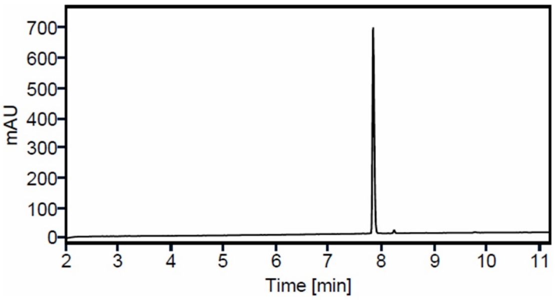


**$^{15N}S_{ch}$AIP-II$_{12}$ (9), Gradient: 5-50% eluent D over 10 min**
**purity: 98 % ($\lambda$ = 215 nm)**

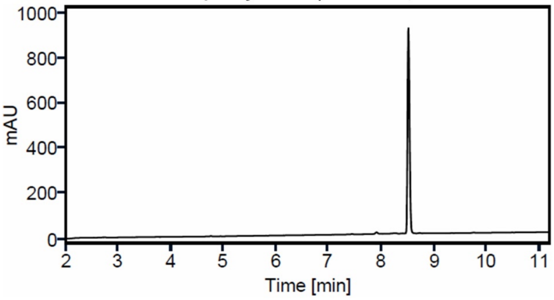


**$^{15N}S_{ch}$AIP-III$_{12}$ (10), Gradient: 5-50% eluent D over 10 min**
**purity: 97 % ($\lambda$ = 215 nm)**

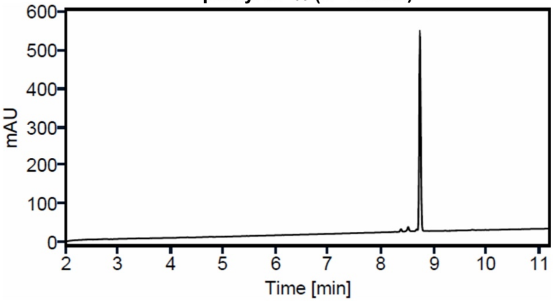

### Copies of NMR spectra

#### $S_{ch}$AIP-II$_{11}$ (1)

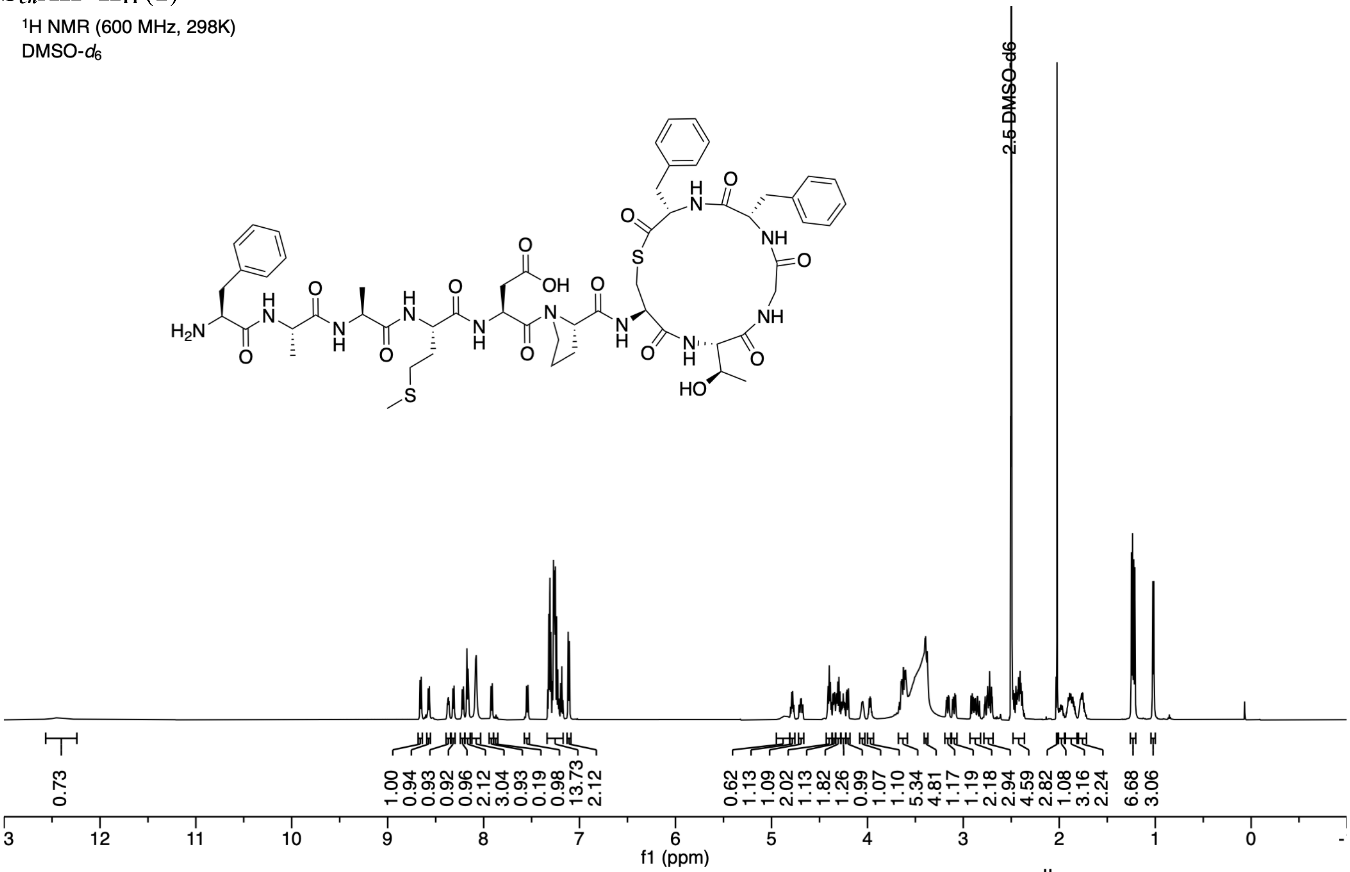


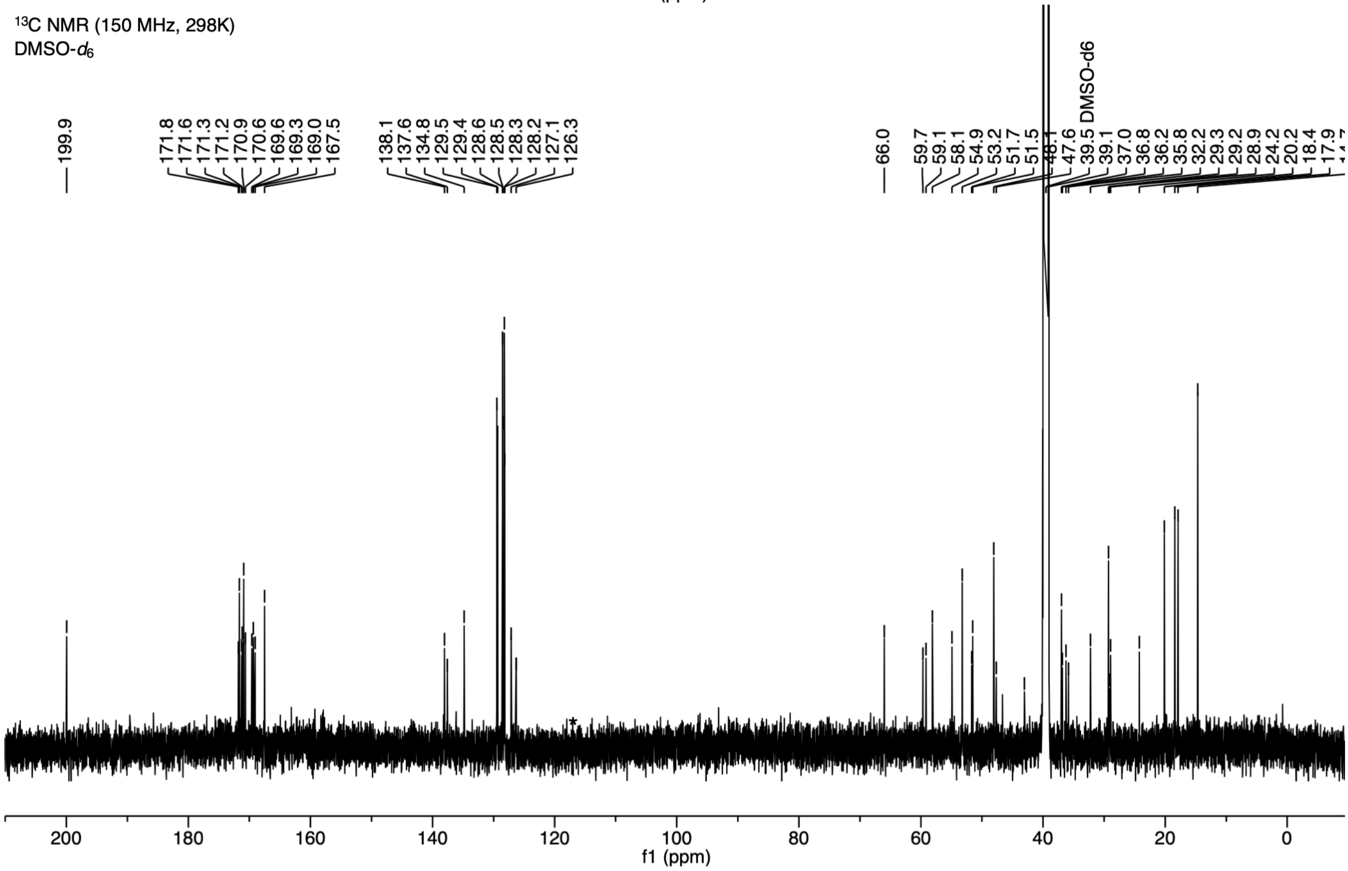

#### $S_{ch}$AIP-II$_{10}$ (2)

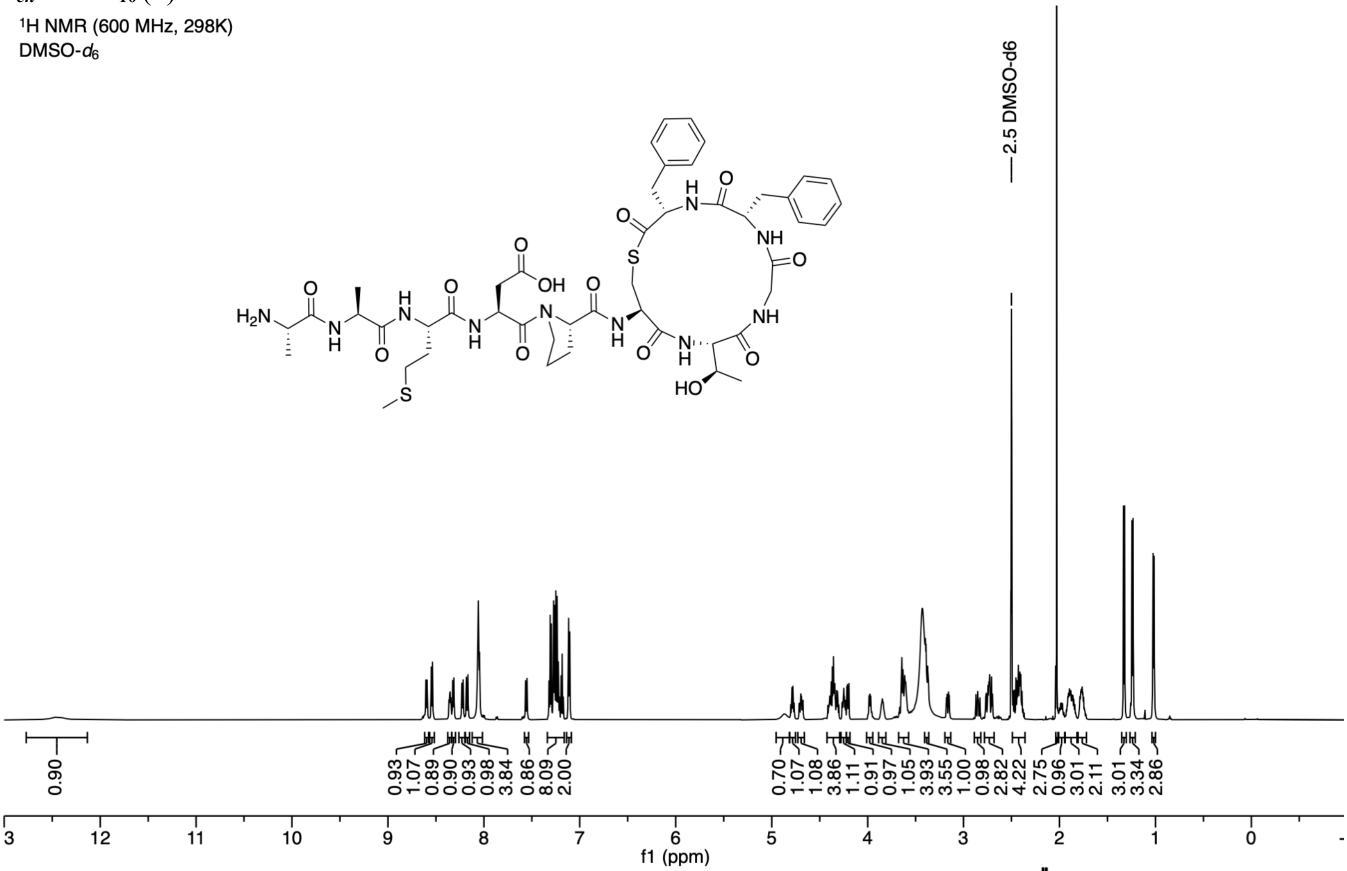


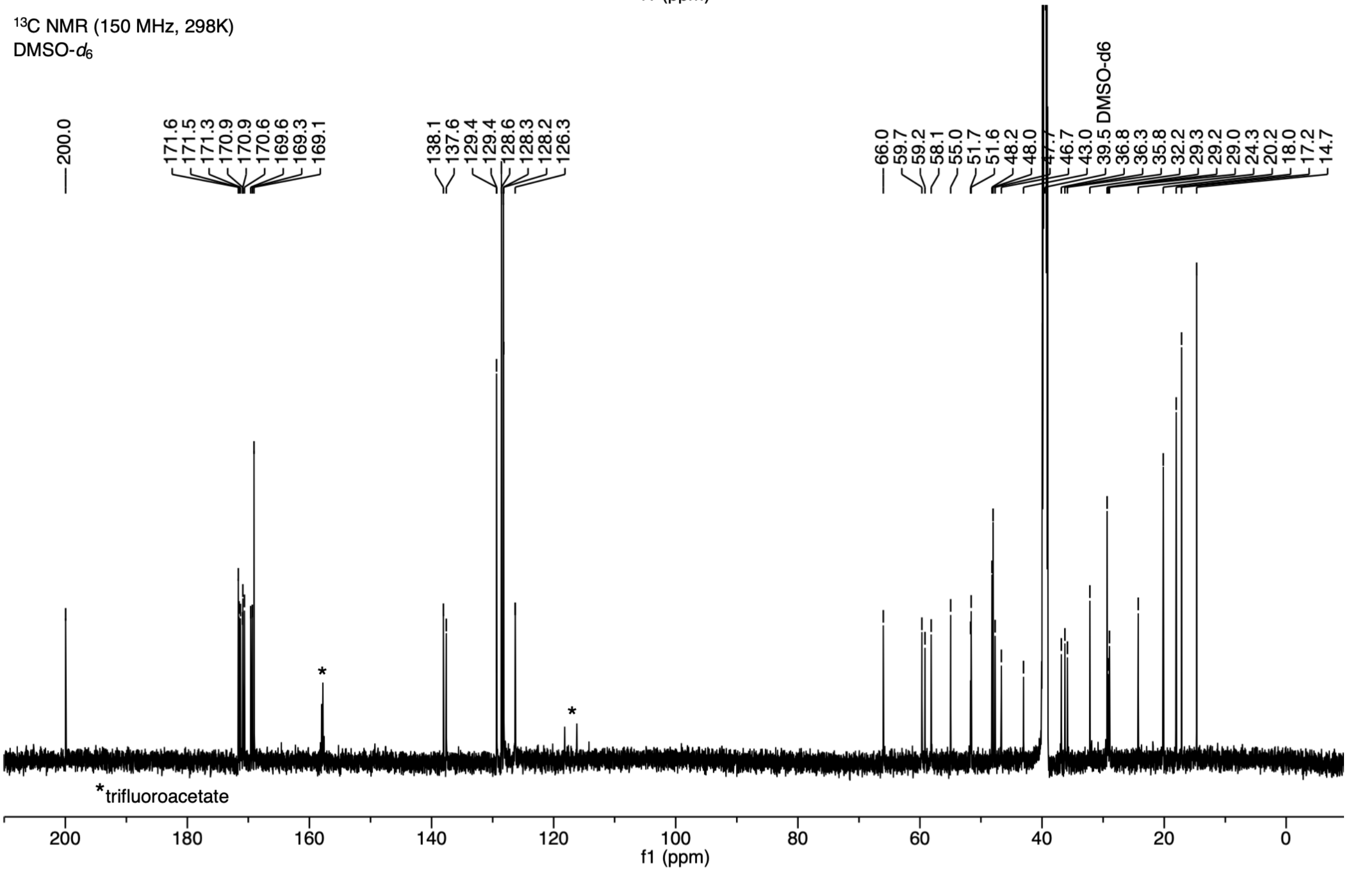

#### $S_{ch}$AIP-II$_9$ (3)

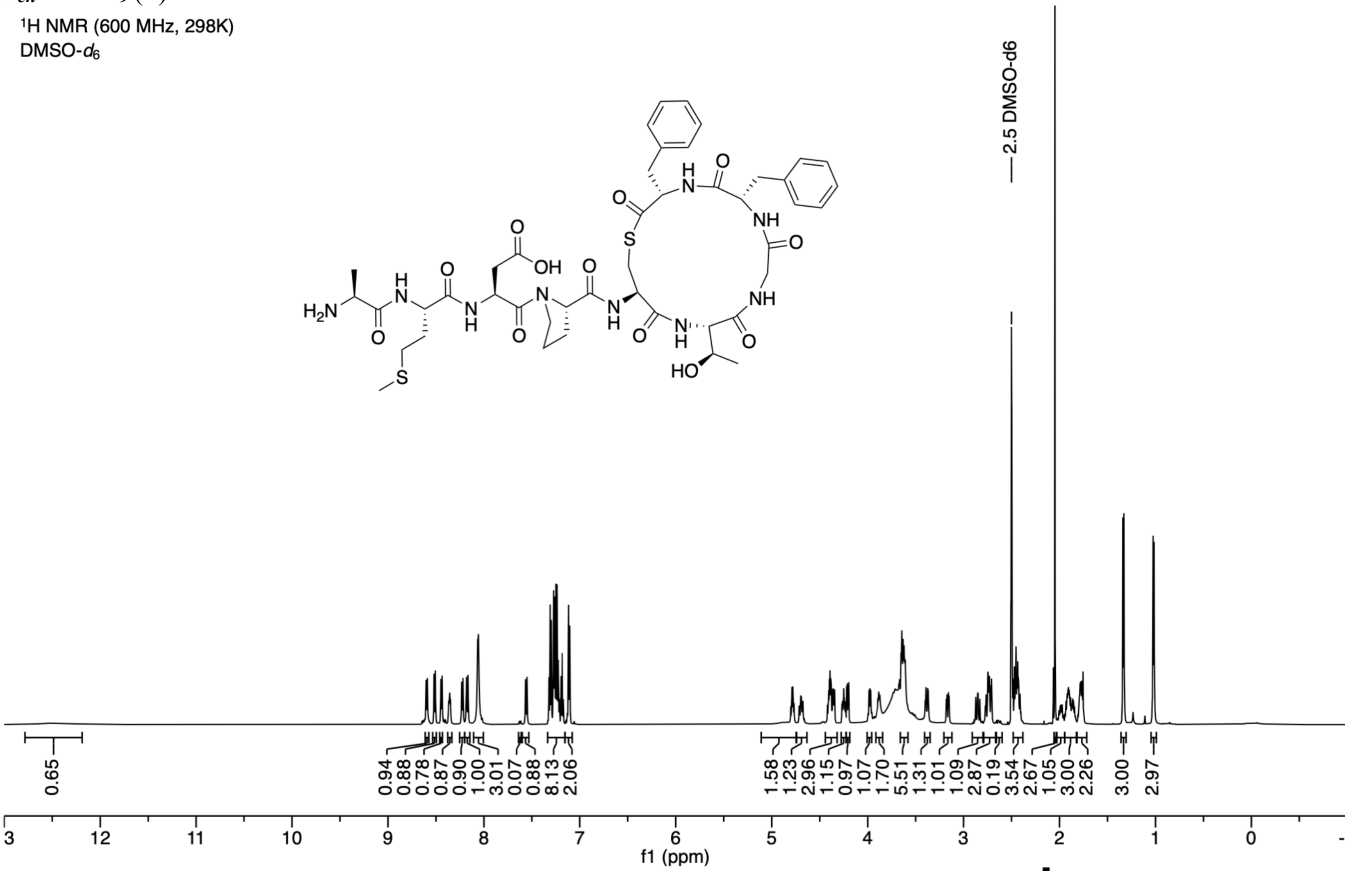

$^1H$ NMR (600 MHz, 298K)
DMSO-$d_6$
2.5 DMSO-d6
$H_2N$
O
H
N
S
O
N
H
O
OH
O
N
O
N
H
S
O
H
N
O
NH
O
NH
O
N
H
O
HO
0.65
0.94
0.88
0.78
0.87
0.90
1.00
3.01
0.07
0.88
8.13
2.06
1.58
1.23
2.96
1.15
0.97
1.07
1.70
5.51
1.31
1.01
1.09
2.87
0.19
3.54
2.67
1.05
3.00
2.26
3.00
2.97
3 12 11 10 9 8 7 6 5 4 3 2 1 0 -
f1 (ppm)


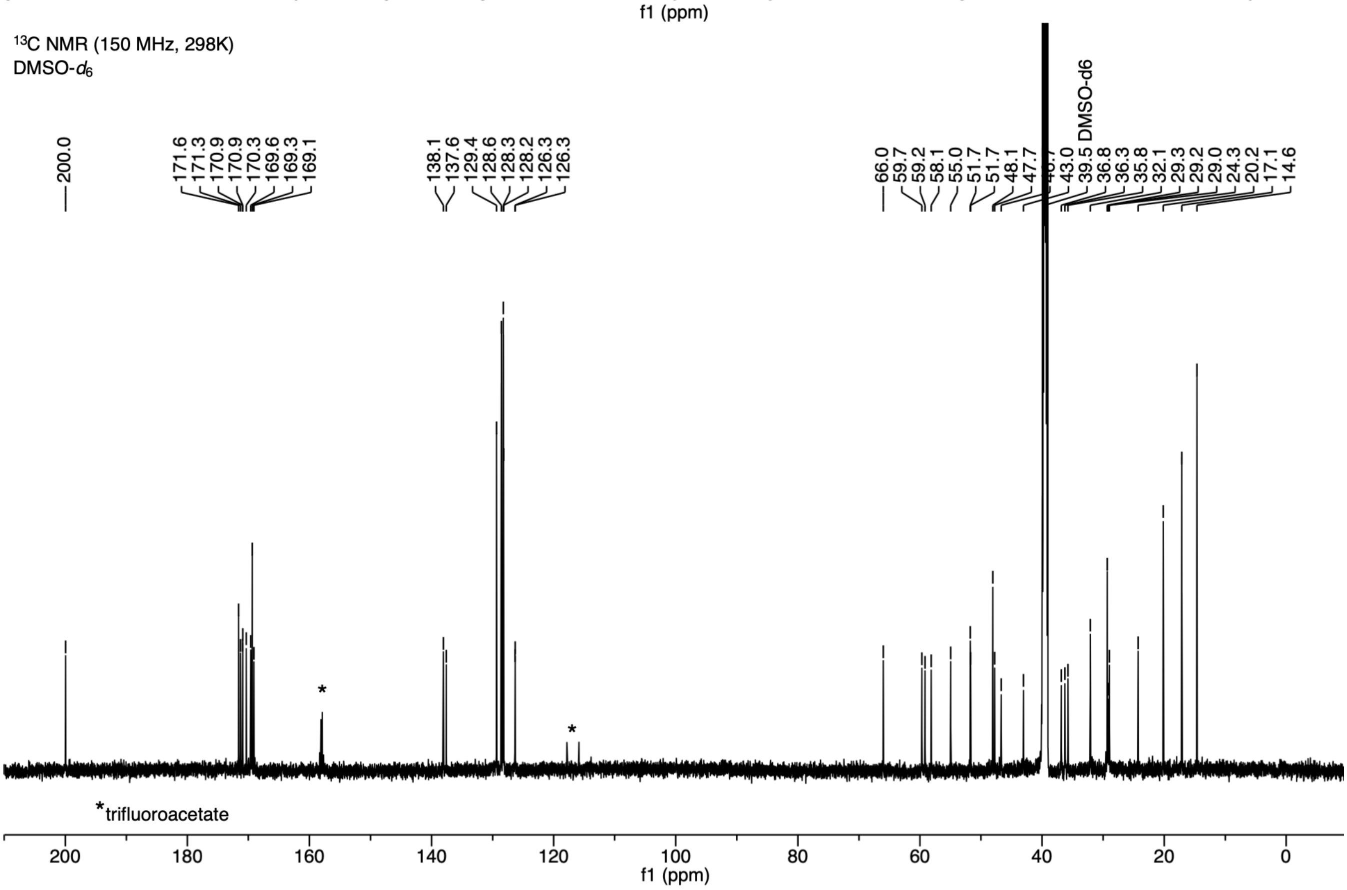

$^{13}C$ NMR (150 MHz, 298K)
DMSO-$d_6$
200.0
171.6
171.3
170.9
170.9
170.3
169.6
169.3
169.1
138.1
137.6
129.4
128.6
128.3
128.2
126.3
126.3
66.0
59.7
59.2
58.1
55.0
51.7
51.7
48.1
47.7
43.0
39.5 DMSO-d6
36.8
36.3
35.8
32.1
29.3
29.2
29.0
24.3
20.2
17.1
14.6
*
*
*trifluoroacetate
200 180 160 140 120 100 80 60 40 20 0
f1 (ppm)

#### ***$S_{ch}$*AIP-II$_8$ (4)**

$^1H$ NMR (600 MHz, 298K)
DMSO-$d_6$

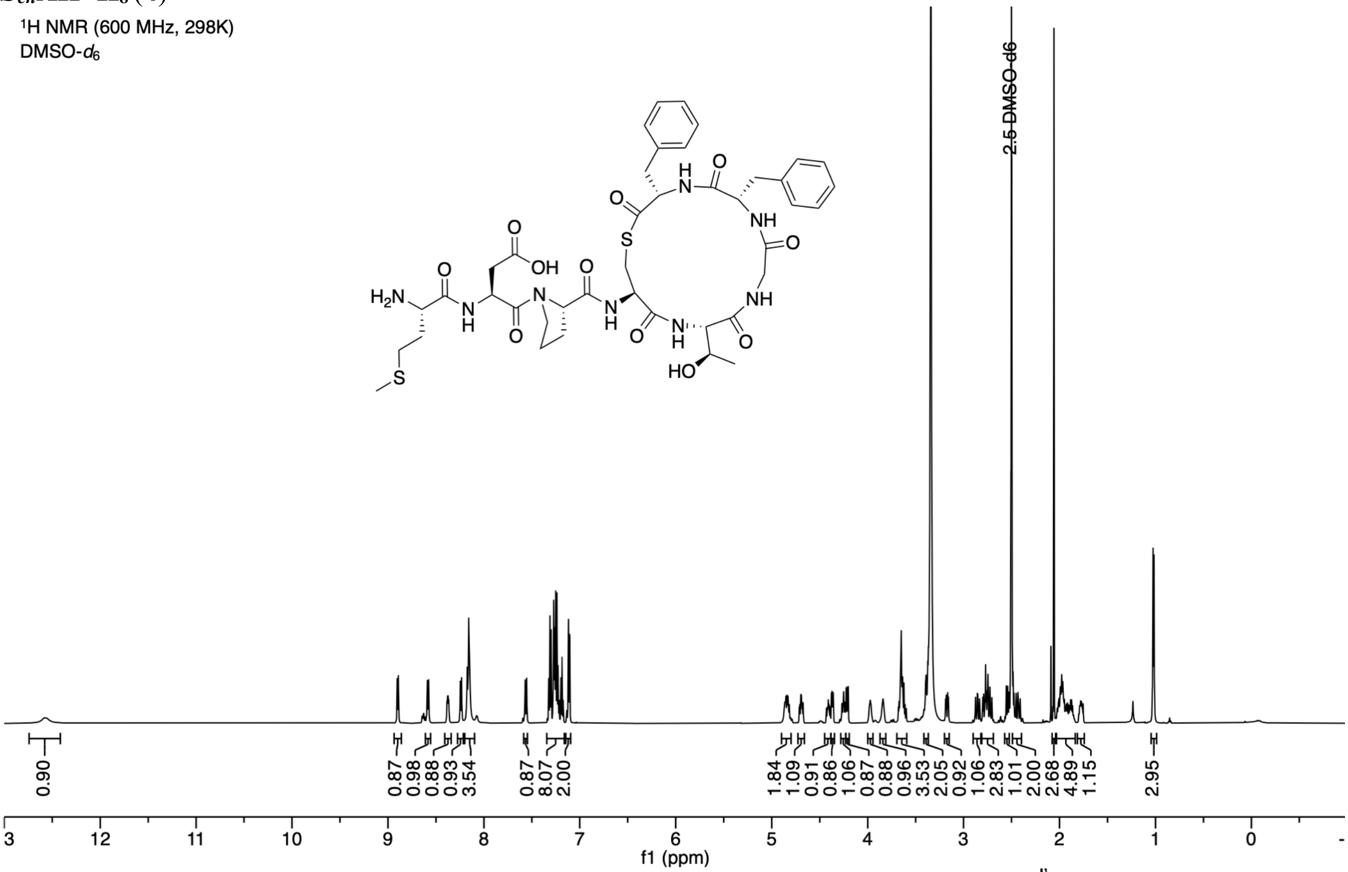


$^{13}C$ NMR (150 MHz, 298K)
DMSO-$d_6$

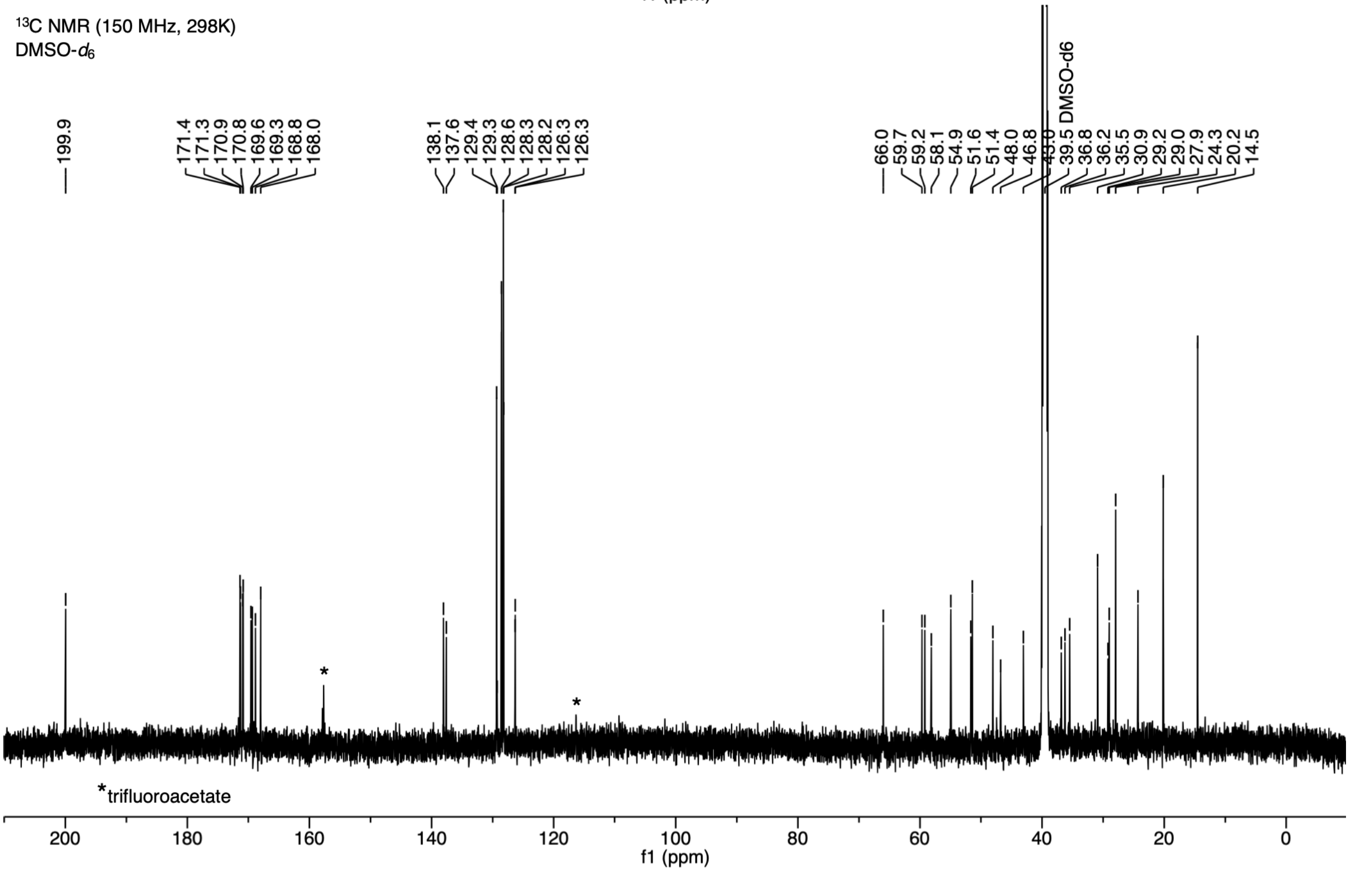

#### ***$S_{ch}$*AIP-$II_7$ (5)**

$^{1}H$ NMR (600 MHz, 298K)
DMSO-$d_6$

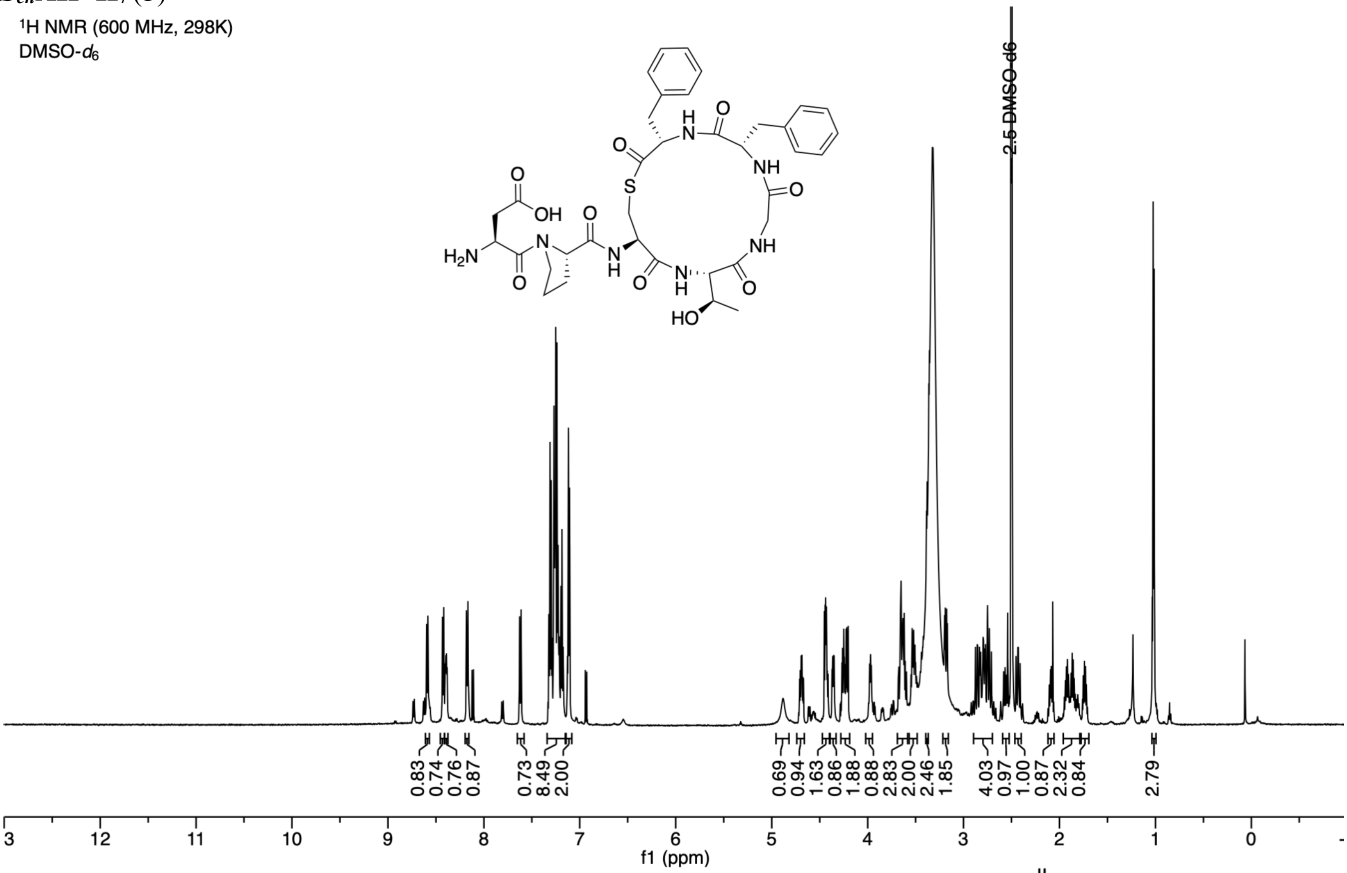


$^{13}C$ NMR (150 MHz, 298K)
DMSO-$d_6$

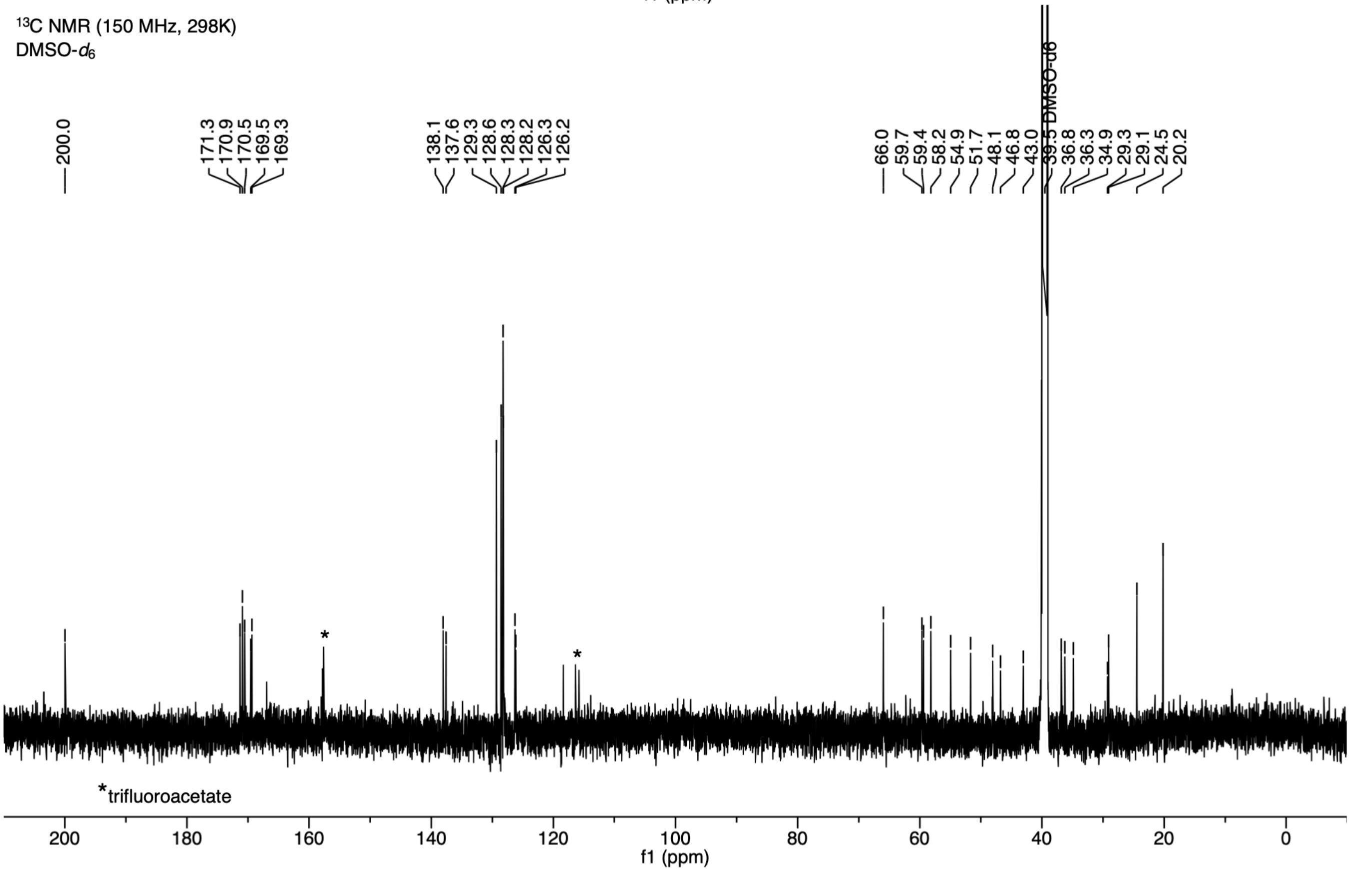

#### ***$S_{ch}$*AIP-III$_9$ (6)**

$^1H$ NMR (600 MHz, 298K)
DMSO-$d_6$

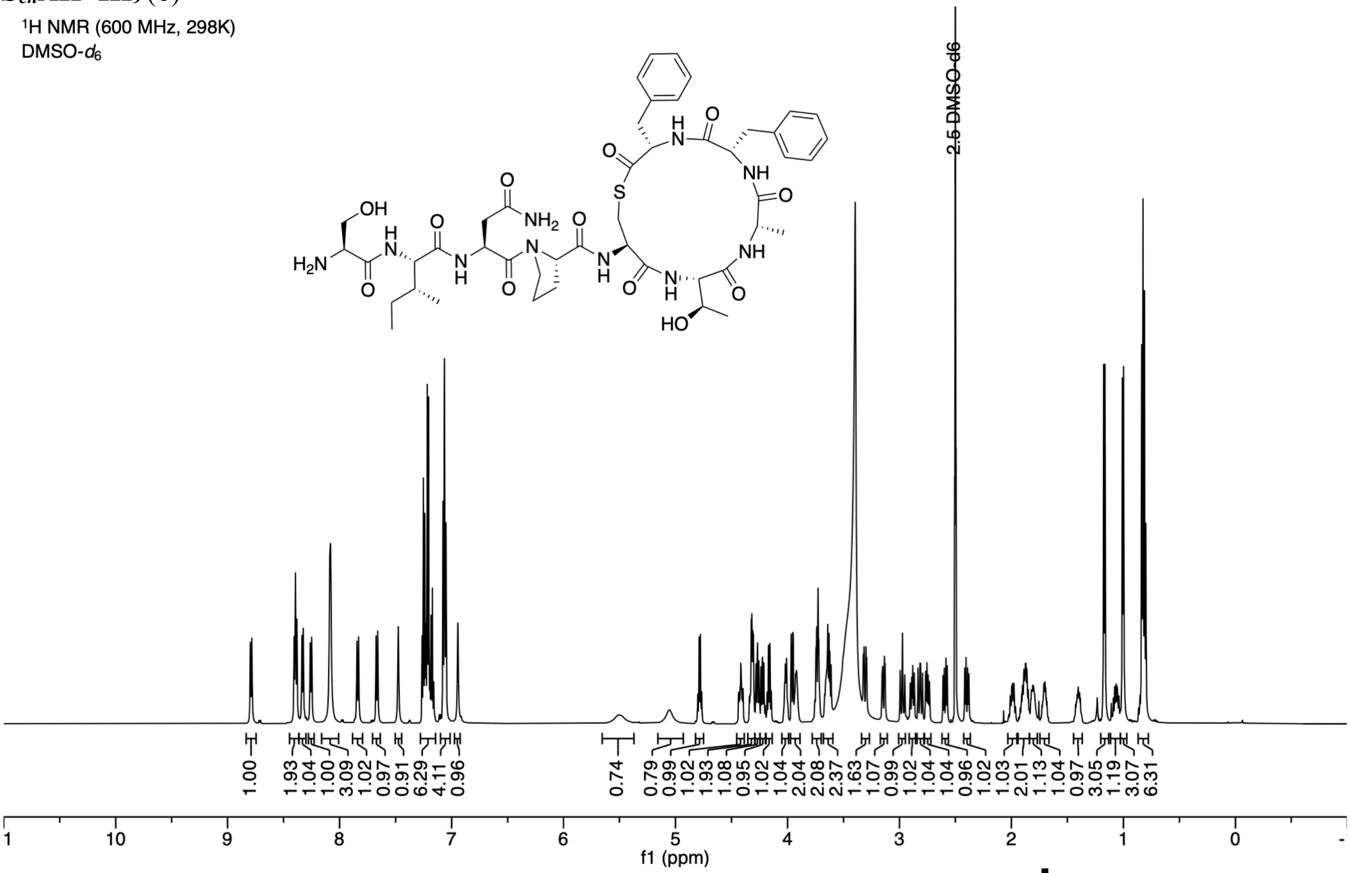


$^{13}C$ NMR (150 MHz, 298K)
DMSO-$d_6$

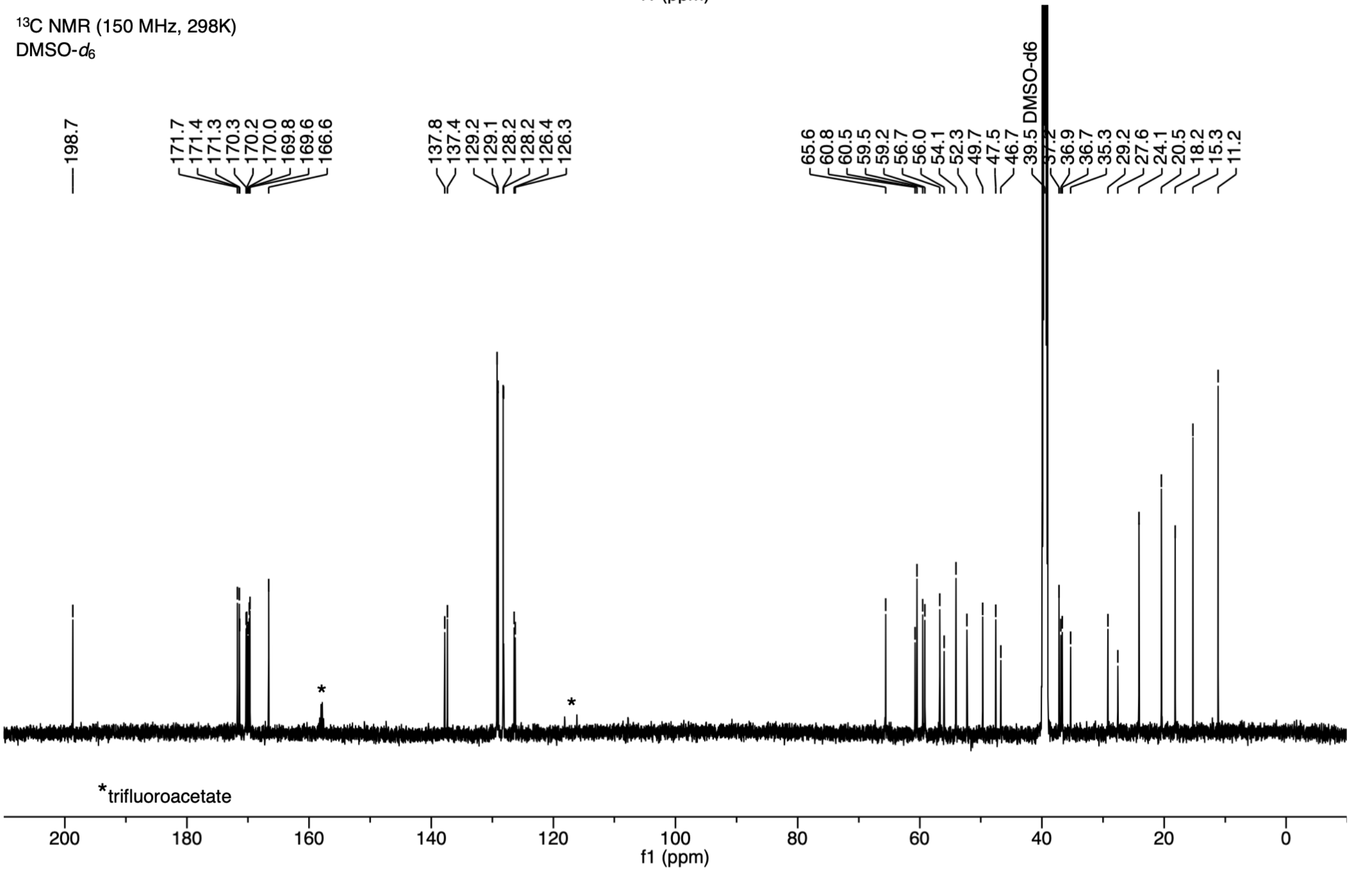

#### $S_{ch}$AIP-III$_8$ (7)

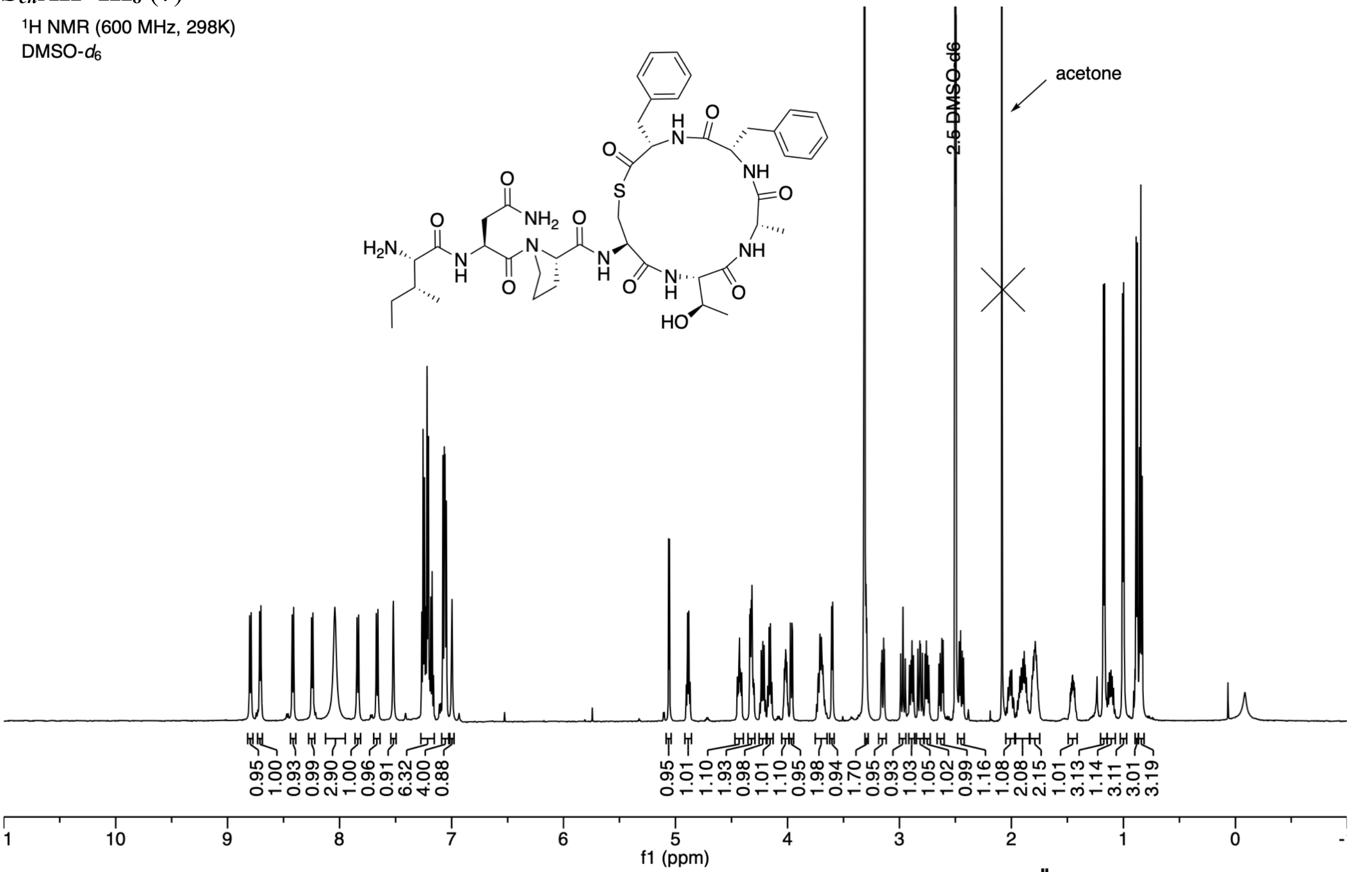


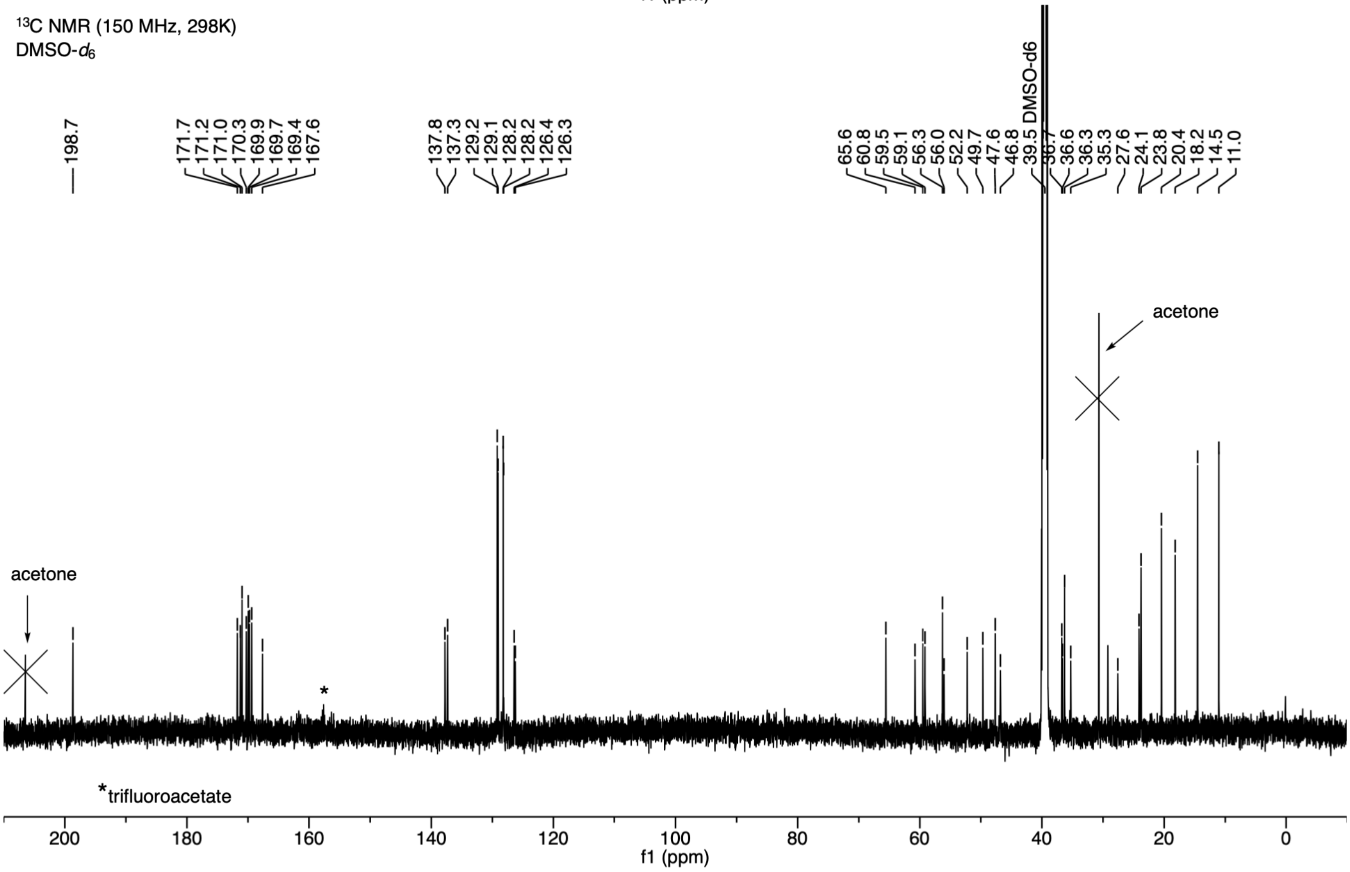

#### ***$S_{ch}$*AIP-III$_7$ (8)**

$^1H$ NMR (600 MHz, 298K)
DMSO-$d_6$

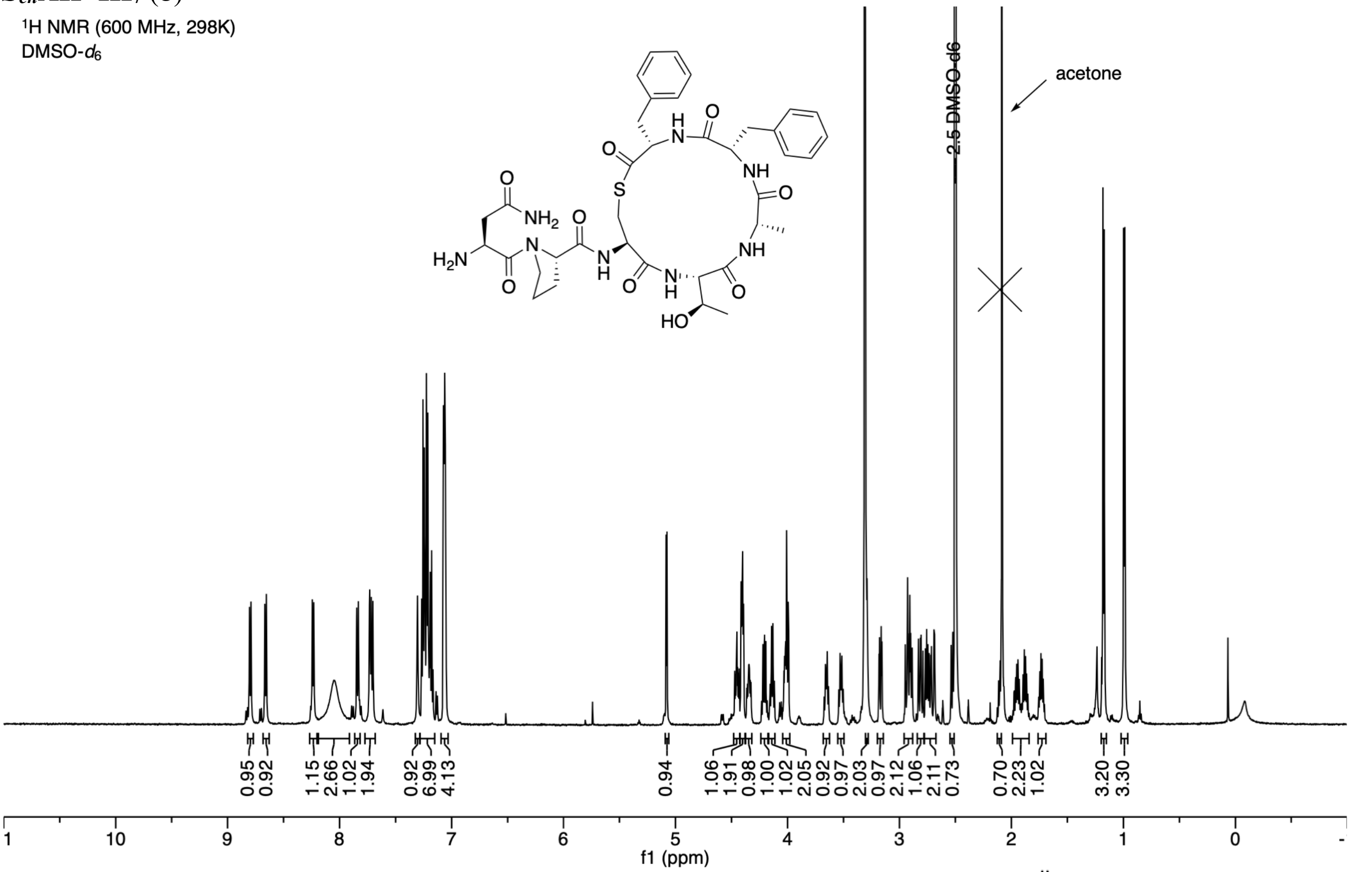


$^{13}C$ NMR (150 MHz, 298K)
DMSO-$d_6$

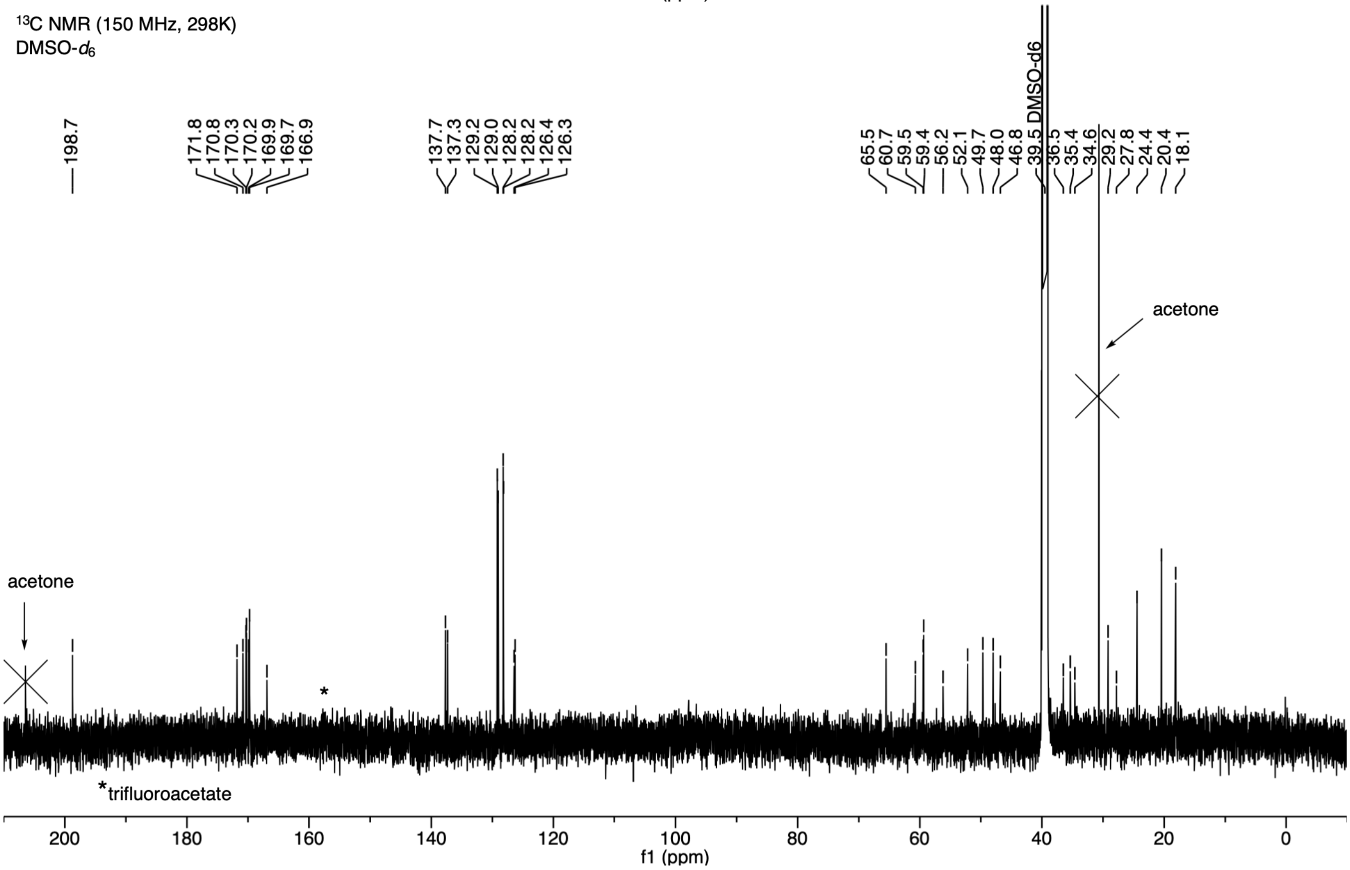

#### $^{15N}S_{ch}$AIP-II$_{12}$ ($^{15}N_2$-9)

$^1H$ NMR (600 MHz, 298K)
DMSO-$d_6$

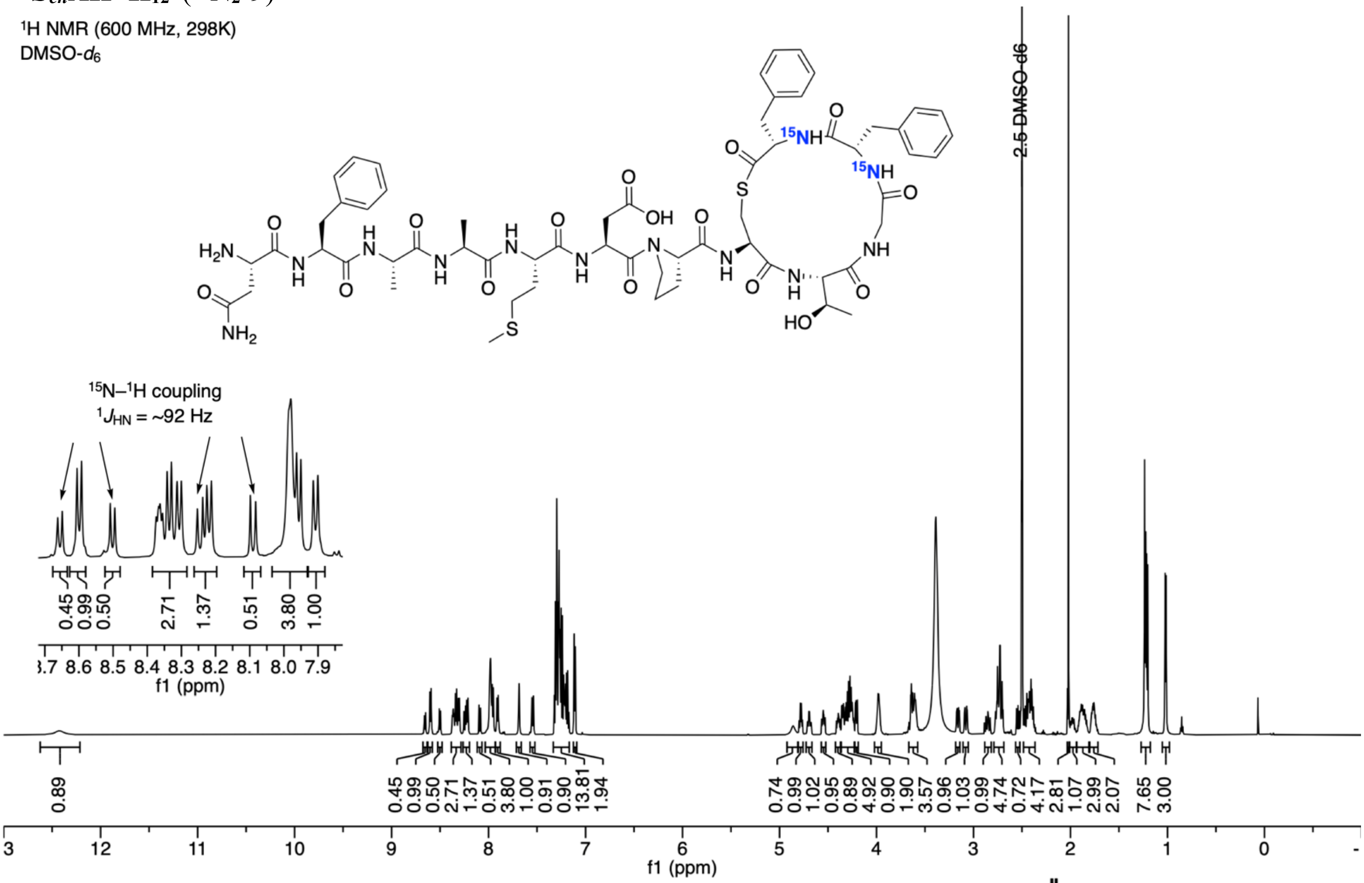


$^{13}C$ NMR (150 MHz, 298K)
DMSO-$d_6$

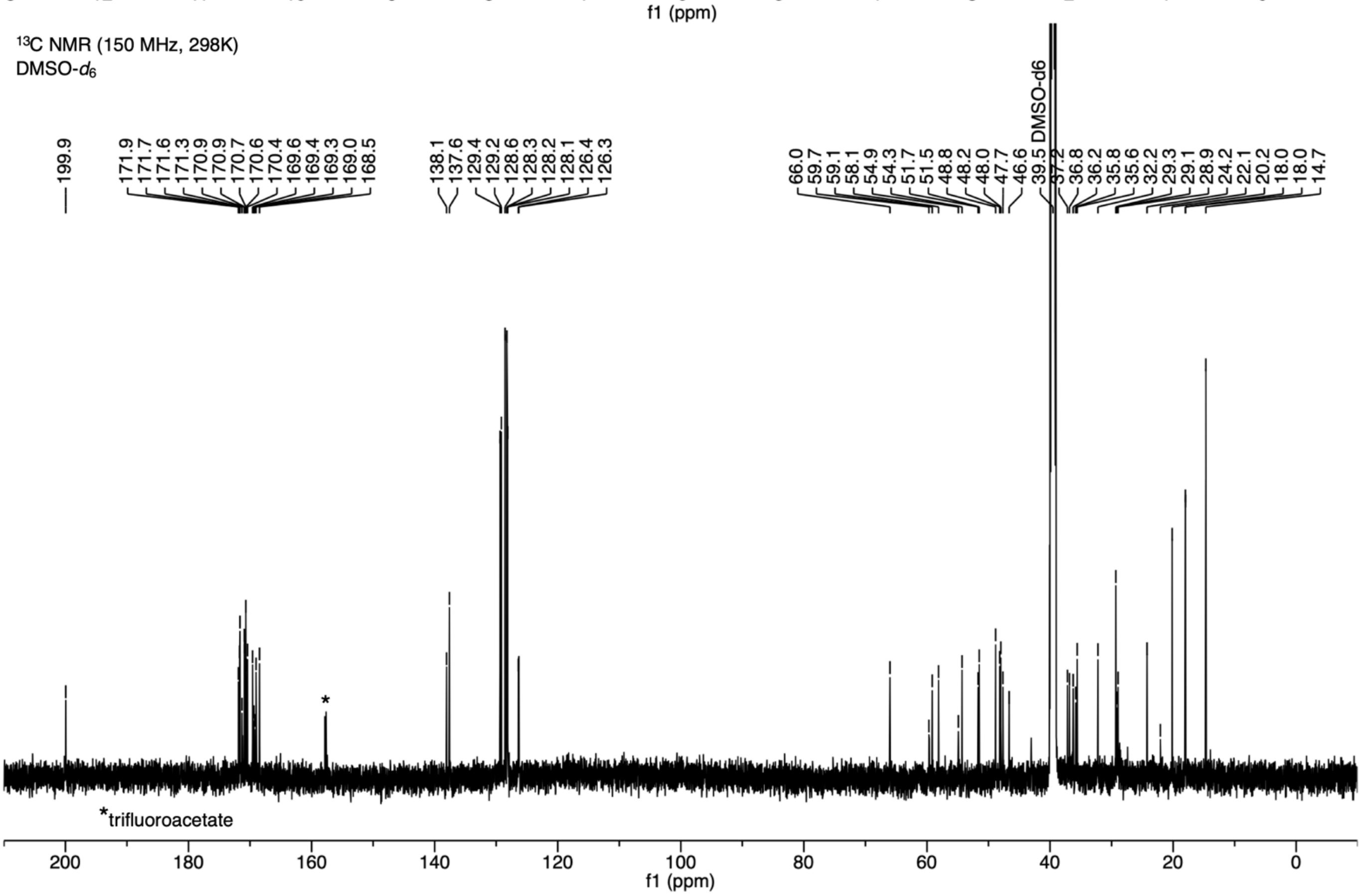

#### $^{15N}S_{ch}$AIP-III$_{12}$ ($^{15}N_2$-10)

$^1H$ NMR (600 MHz, 298K)
DMSO-$d_6$

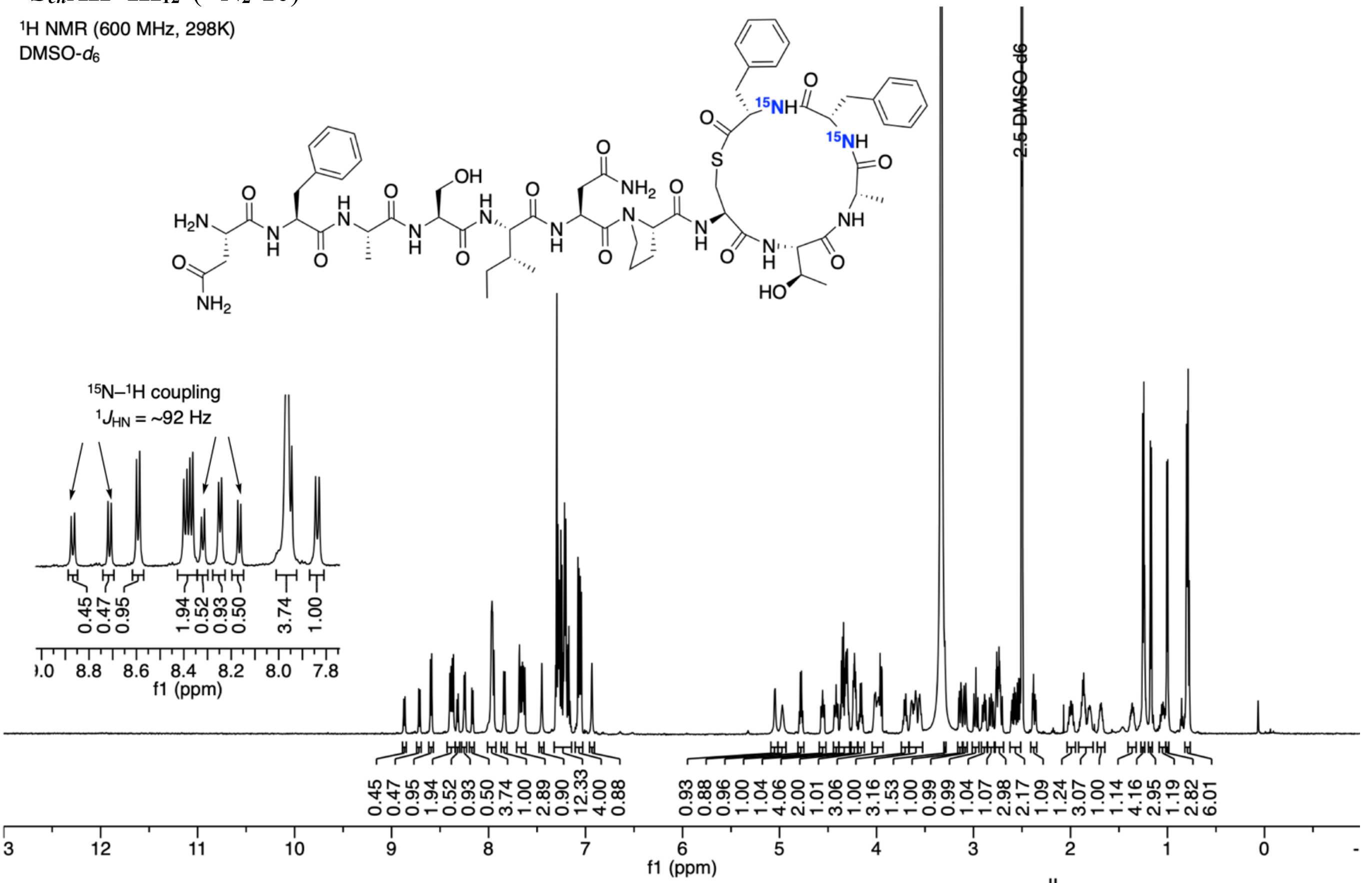


$^{13}C$ NMR (150 MHz, 298K)
DMSO-$d_6$

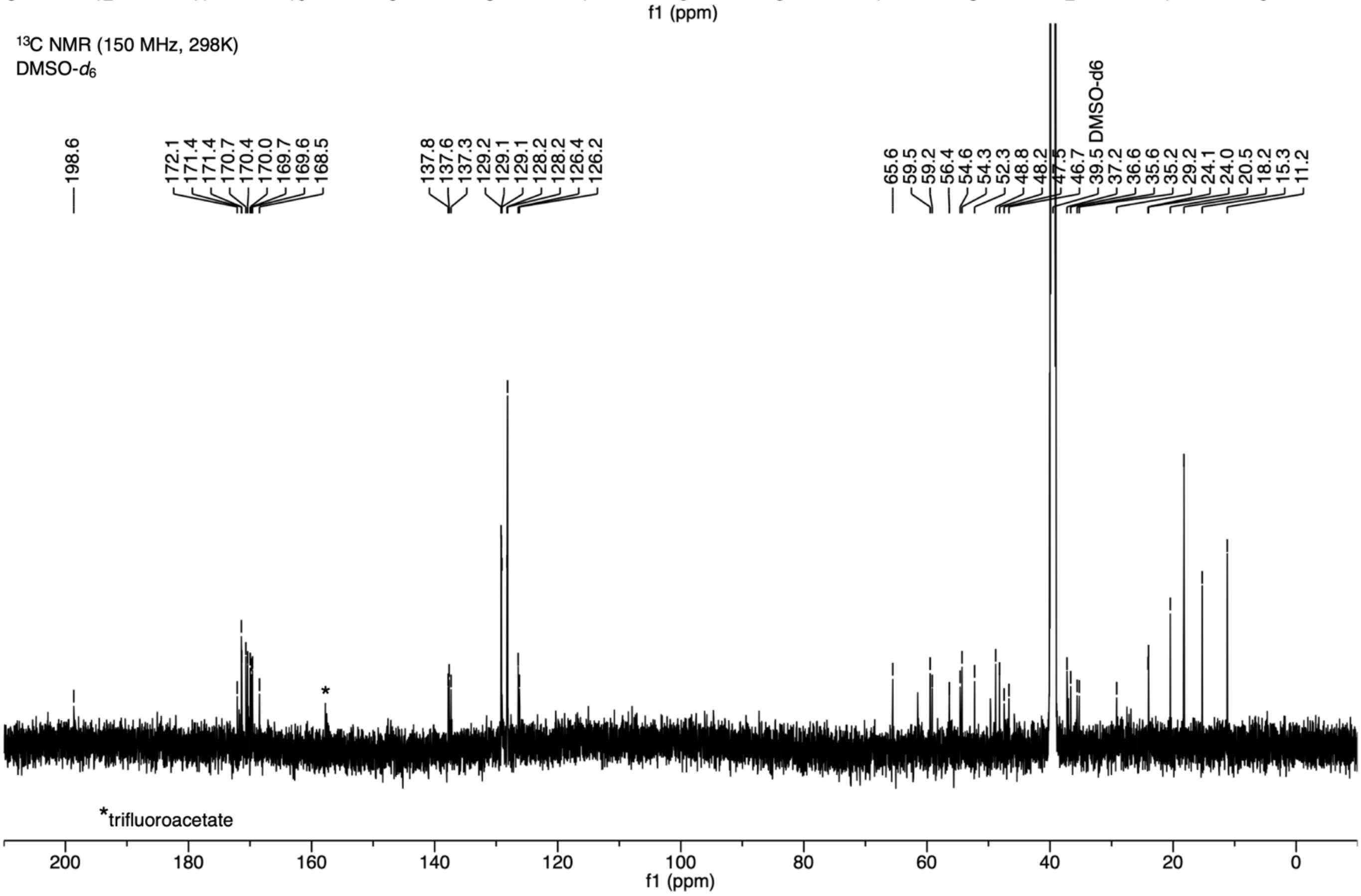
